# A recently evolved peptide motif in the yeast Gcn4 transcriptional regulator adds a new function while preserving its ancestral role

**DOI:** 10.64898/2026.12.28.777227

**Authors:** Megan E. Garber, Matthew B. Lohse, Jenny Y. Zhang, Haley Gause, Kai Savage, Carol A. Gross, Alexander D. Johnson

## Abstract

We describe a computational pipeline to identify short, recently evolved, peptide motifs in intrinsically disordered regions (IDRs) of transcriptional regulators from the fungal lineage. Using examples from the literature, we validated the pipeline and applied it to the Gcn4 protein, a deeply conserved bZIP protein that regulates the response to amino acid starvation in fungi. We identified a 9-amino acid peptide motif in the IDR of Gcn4 that had become fixed in the *Candida* clade but was absent outside it. Using a combination of genetic, biochemical, and bioinformatic approaches, we determined that the peptide motif in Gcn4 endows it with a new function, namely attenuating expression of a specific set of genes, without disrupting its ancestral function. This case study exemplifies how deeply conserved transcription regulators can acquire new functions with little or no pleiotropy.

## Introduction

Sequence-specific DNA binding proteins that regulate transcription (herein referred to as transcription regulators (TRs)) typically contain folded protein domains that recognize specific DNA sequences. The structures of these DNA binding domains (e.g. homeodomains, bZip, and MADS domains) are typically conserved over large evolutionary distances (e.g. between plants and animals). In some cases, a given DNA binding domain’s specificity can remain unchanged despite hundreds of million years of evolution. Most TRs also contain intrinsically disordered regions (IDRs) which are typically poorly conserved between even closely related species. Many IDRs contain short peptide motifs, recently denoted <u>S</u>hort <u>Li</u>near <u>M</u>otifs (SLiMs), that perform a variety of functions (for reviews, see (*1*, *2*)). There are several well-studied cases from *Saccharomyces cerevisiae* where a SLiM in an IDR mediates interactions between two different proteins resulting in cooperative binding to DNA. In these cases, the SLiM does not have a defined structure in the absence of its protein partner but assumes a defined structure upon binding its partner (see, for example (*3*, *4*)). The energic contributions of these IDR-mediated protein-protein interactions are typically much lower than that of the DNA-protein interactions; nonetheless, they are crucial for proper gene expression.

Several characteristics of SLiMs make them a major source of evolutionary changes in gene expression. Specifically, these sequences are (1) short, (2) lie in regions of the TR that do not compromise DNA binding, and (3) modular, in the sense that they can be artificially moved to other proteins and retain their function (for examples, (*3*, *5*)). Consistent with these ideas, gains and/or losses of SLiMs within TRs over evolutionary timescales have been documented in insects (*6–9*), vertebrates (*10*, *11*), and fungi (*12–14*). In each case, the SLiM became fixed much more recently than the associated DNA binding domain. Acquisition of the SLiM resulted in the ancient DNA binding domain gaining a new function, typically an interaction with either another TR or some other type of transcriptionally associated protein, resulting in changes in the transcription of one or more genes. In one well-established example from yeast, a SLiM evolved in the IDR of MATα2 but only in a limited fungal lineage that includes *S. cerevisiae,* resulting in a new interaction with a second transcriptional regulator, Mcm1 (*14*, *15*). Evolution of this motif did not affect MATα2’s ancestral role in regulating a different set of genes in combination with the Mat**a**1 protein. In other words, the SLiM created a new transcription circuit without compromising the preexisting, more ancient circuit.

Functional SLiMs that lie within IDRs are often challenging to identify from their primary sequences alone because most IDRs are not under strong selective pressure. In addition, their functional effects are often subtle, making them difficult to discover using standard genetic and biochemical approaches. In this paper, we describe a bioinformatics strategy capable of identifying SLiMs in IDRs that are not broadly conserved but, instead, are present only in a limited clade of species. This strategy detects recent (in evolutionary terms) fixation of a SLiM in a small number of closely related species. We apply this strategy to the fungal lineage, where a large repository of high-quality genome sequences is available. We first validate this strategy using three established case studies, involving the MATα2, Met4, and Pho4 proteins. We then use this strategy to identify a previously unstudied SLiM in the Gcn4 protein that was recently acquired in a restricted clade of species. Gcn4 is a member of the broad bZip class of proteins and is highly conserved in fungi, where it controls the response to amino acid starvation. Gcn4 has been studied extensively in both *S. cerevisiae* (*16*, *17*) and *Candida albicans* (*18*, *19*). The SLiM identified in the Gcn4 IDR is present in the *Candida* clade, but is absent in all other analyzed clades, including the *Saccharomycetaceae* (also known as *Saccharomycetales)* clade, which includes *S. cerevisiae*.

We then used a combination of functional comparisons between the *S. cerevisiae* and *C. albicans* Gcn4 proteins, deletion analysis of the SLiM, RNA-seq, ChIP-seq, and *cis-*recognition element analysis to identify a role of this recently acquired SLiM. We found that the presence of the SLiM attenuates transcription of a specific set of genes. This analysis shows that fixation of a SLiM in the Gcn4 IDR endows the protein with a new function, restricted to a specific clade, while leaving its ancestral function intact. Based on a deletion analysis of the upstream region of a gene whose expression is attenuated by the SLiM, we propose that the recently acquired SLiM attenuates expression by coupling the *Candida* Gcn4 protein to a second protein.

## Results

### Identifying clade-restricted motifs in IDRs using phylogenetically informed protein alignment

We developed a sequence analysis pipeline designed to identify clade-specific conserved SLiMs of transcriptional regulators. In brief, this analysis pipeline searches the sequences of TRs for SLiMs that are fixed only in a restricted evolutionary time frame. We first compiled a searchable database of 332 publicly available budding yeast genomes, their associated gene annotation and ortholog files, and a phylogenetic tree for these species (*20*) (see Fig. S1 and Materials and Methods for details). Next, we used this database to capture all orthologs related to a protein of interest. We then passed the peptide sequences of the group of orthologs through a newly constructed algorithm to handle alignment of highly variable sequences such as those found in the IDRs of TRs (*21*). In contrast to traditional alignment methods that infer the genetic relationship from the sequences of the genes themselves, this algorithm bases its alignment on the species relationships in the given phylogenetic tree. Briefly, the algorithm divides the alignment into two stages. First, it locates and aligns single representative species from sub-clades defined by an evolutionary time cutoff, preserving the clade-specific motifs in a reference alignment. Next, it aligns the remaining species to the reference, allowing proper alignment of the clade-specific sequences to the preserved motifs. The resulting alignment is then visualized in a user-readable format that uses the phylogenetic tree to highlight the evolutionary distances between the represented species, enabling the user to manually identify species-specific motifs that evolved in a specific window of evolutionary time (Fig. 1, S1). With user-defined positional and time boundaries, the motif is collapsed from the set of conserved sequences into a position weight matrix (PWM), defining the motif at a specific node in the phylogenetic tree. The resulting PWM is then used to determine whether the motif is present anywhere else in the full-length protein across all of the species in our database by scanning the full unaligned set of protein sequences with the generated PWM. Finally, the algorithm determines the timing of the evolution of the motif with an origin test based on whether the motif is enriched within the lineage defined by the phylogenetic tree. Enrichment is based on binomial and Fisher’s exact probabilities as described in Materials and Methods.

**Figure 1:**
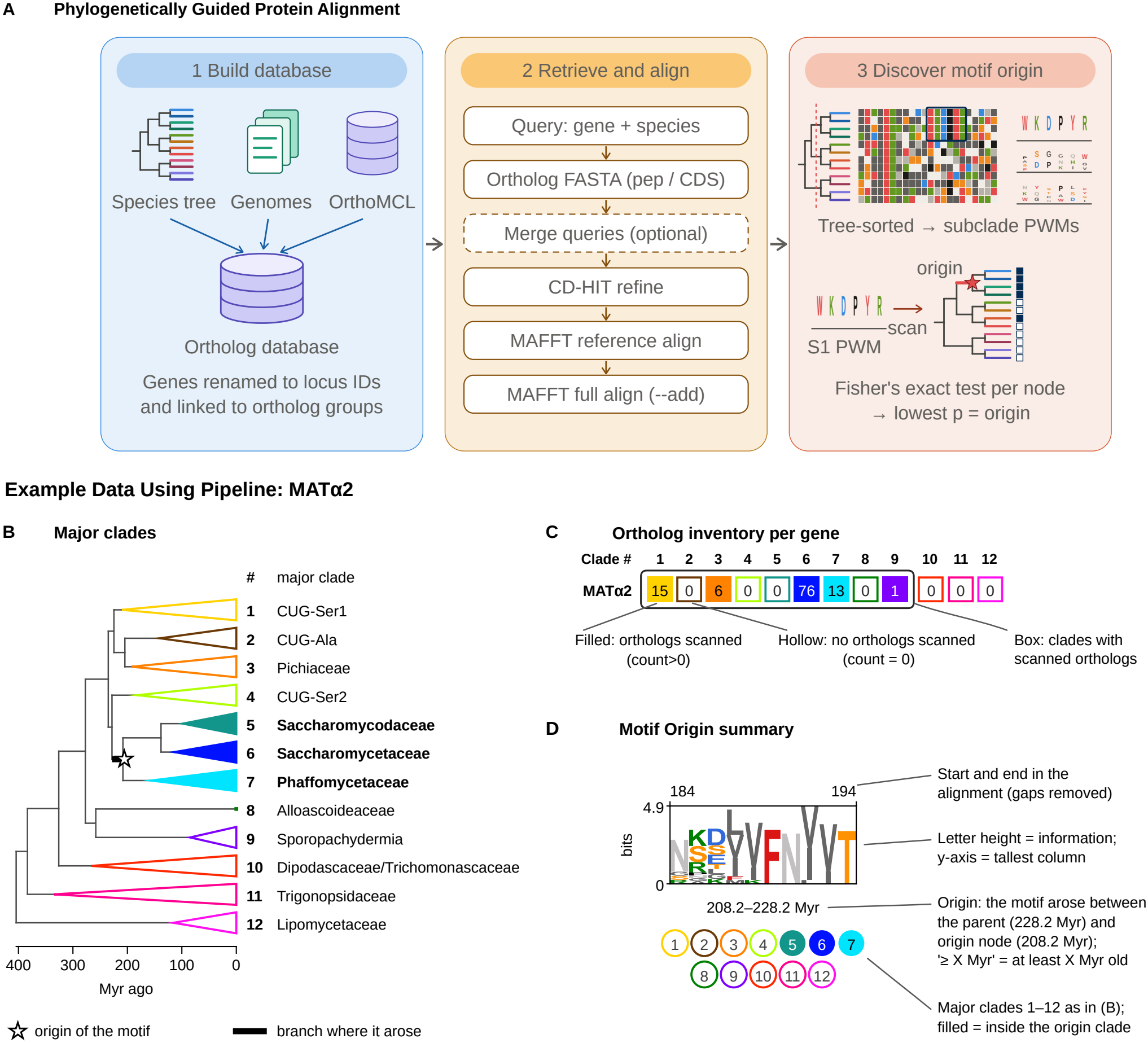
Overview of analysis pipeline for detecting peptide motifs (SLiMs). **(A)** Overview of method for building a database, retrieving orthologs, and discovering regions of clade-restricted conservation (see Materials and Methods for details). **(B-D)** How to read a SLiM call using a motif from Matα2 as an example. **(B)** The phylogenetic tree is displayed with the tips collapsed into triangles representing 12 major clades. The calculated origin of the MATα2 SLiM is indicated with a star. Major clades enriched for the MATα2 SLiM are represented with filled in collapsed tips. **(C)** A guide to how many orthologs were tested for each major clade. **(D)** A guide to reading the origin summary. (Figure panel (A) generated with Claude, panels B-D generated with Claude Science *Beta*).

We validated this approach by searching for SLiMs in three yeast proteins (MATα2 (*14*, *15*), Met4 (*12*), and Pho4 (*13*, *22*)) with previously established clade-specific motifs in IDRs that are known to facilitate interactions with a second protein (MATα2 with Mcm1 (*3*); Met4 with Met31/Met32 (*23*); and Pho4 with Pho2 (*22*)). In these cases, the SLiM had been first identified largely through genetic and biochemical studies and without knowing whether it was clade specific. Only one structure showing details of these interactions, that of Matα2 with its partner Mcm1 (*24*), is available. The predicted SLiMs of these three test cases, locations of the peptide motifs, and windows of conservation are summarized in Table 1.

**Table 1:**
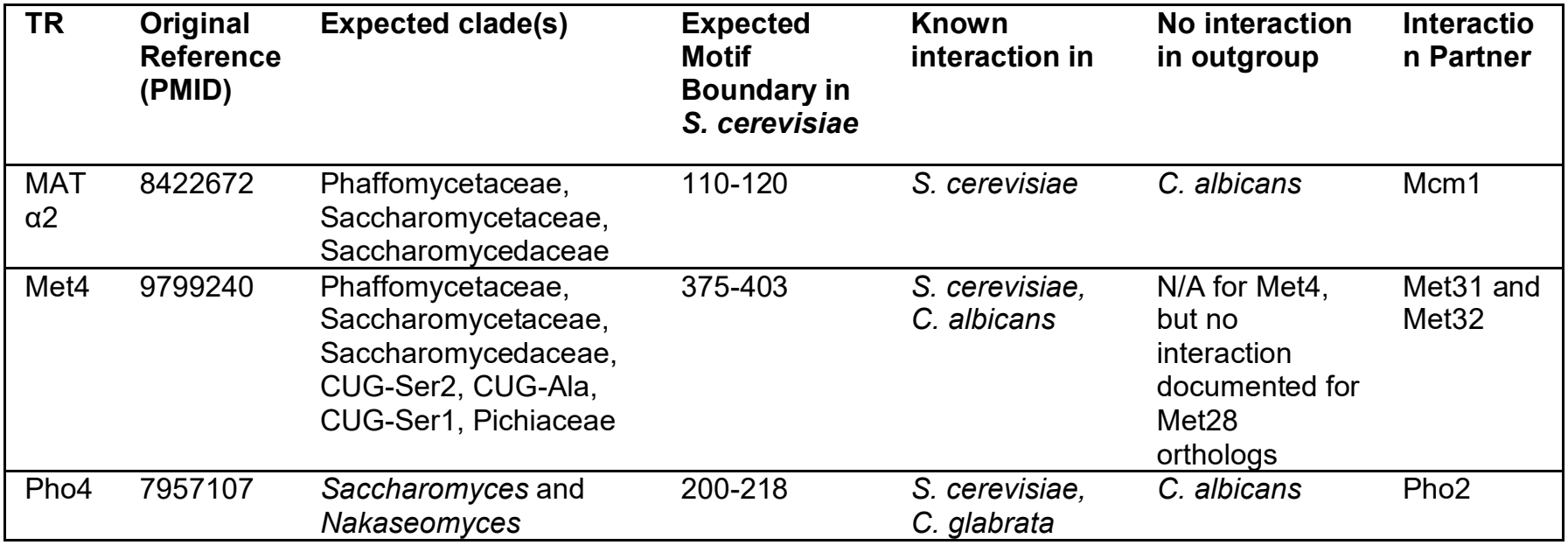
Predicted motifs for the three test cases, Matα2, Met4, Pho4. Summary of the boundaries of the SLiMs, the clades expected to have the motif in the protein, species with documented interactions, and the interaction partners based on previous reports.

| **TR** | **Original Reference (PMID)** | **Expected clade(s)** | **Expected Motif Boundary in *S. cerevisiae*** | **Known interaction in** | **No interaction in outgroup** | **Interaction Partner** |
|---|---|---|---|---|---|---|
| MATα2 | 8422672 | Phaffomycetaceae, Saccharomycetaceae, Saccharomycedaceae | 110-120 | *S. cerevisiae* | *C. albicans* | Mcm1 |
| Met4 | 9799240 | Phaffomycetaceae, Saccharomycetaceae, Saccharomycedaceae, CUG-Ser2, CUG-Ala, CUG-Ser1, Pichiaceae | 375-403 | *S. cerevisiae, C. albicans* | N/A for Met4, but no interaction documented for Met28 orthologs | Met31 and Met32 |
| Pho4 | 7957107 | *Saccharomyces* and *Nakaseomyces* | 200-218 | *S. cerevisiae, C. glabrata* | *C. albicans* | Pho2 |

By applying the analysis pipeline as described above to the MATα2, Met4, and Pho4 test cases, we recovered the previously identified motifs and their respective conservation windows (Table 1) by first mapping the motif to its expected location in *S. cerevisiae* and then determining whether it was conserved over some defined window of evolutionary time (Fig. S2-7). The algorithm successfully placed the origin of MATα2 and Met4 SLiMs at the expected time. In the case of Pho4, the algorithm correctly identified the SLiM but placed the node where it arose in the *Saccharomyces, “sensu stricto”* clade, even though based on (*13*, *25*), it may have arisen 60 million years earlier in the node that also includes *Candida glabrata* (also known as *Nakaseomyces glabrata).* An independent test for gains and losses using a maximum likelihood ancestral reconstruction verified these results for each motif (Fig. S8). Taken together, the independent identification of SLiMs in previously characterized examples highlights the reliability of this approach in detecting short, conserved motifs across restricted evolutionary clades.

### Identifying a new case of a clade-restricted motif in the transcriptional regulator Gcn4

Having validated the algorithm, we next used the sequence analysis pipeline described above to search for clade-specific SLiMs in the Gcn4 protein across 332 fungal genome sequences. We chose Gcn4 because its role has been extensively studied in both *S. cerevisiae* (*16*, *17*) and *C. albicans* (*18*, *19*). Consistent with strong purifying selection, the Gcn4 DNA binding domain did not accumulate amino acid substitutions over the approximately 400 million years of evolution represented (Fig. 2, S9). Similarly, some stretches within the unstructured region of Gcn4 are also broadly conserved, including the previously characterized acidic activation domains that have been shown to interact with the Mediator complex (MxxYxxL(*26*, *27*) and WxxLF(*28–30*) motifs) (Fig. 2 motifs 1 and 2). Overall, however, most IDRs in Gcn4 did not appear to be under strong purifying selection as evidenced by the accumulation of many amino acid substitutions across the genome sequences we examined.

**Figure 2:**
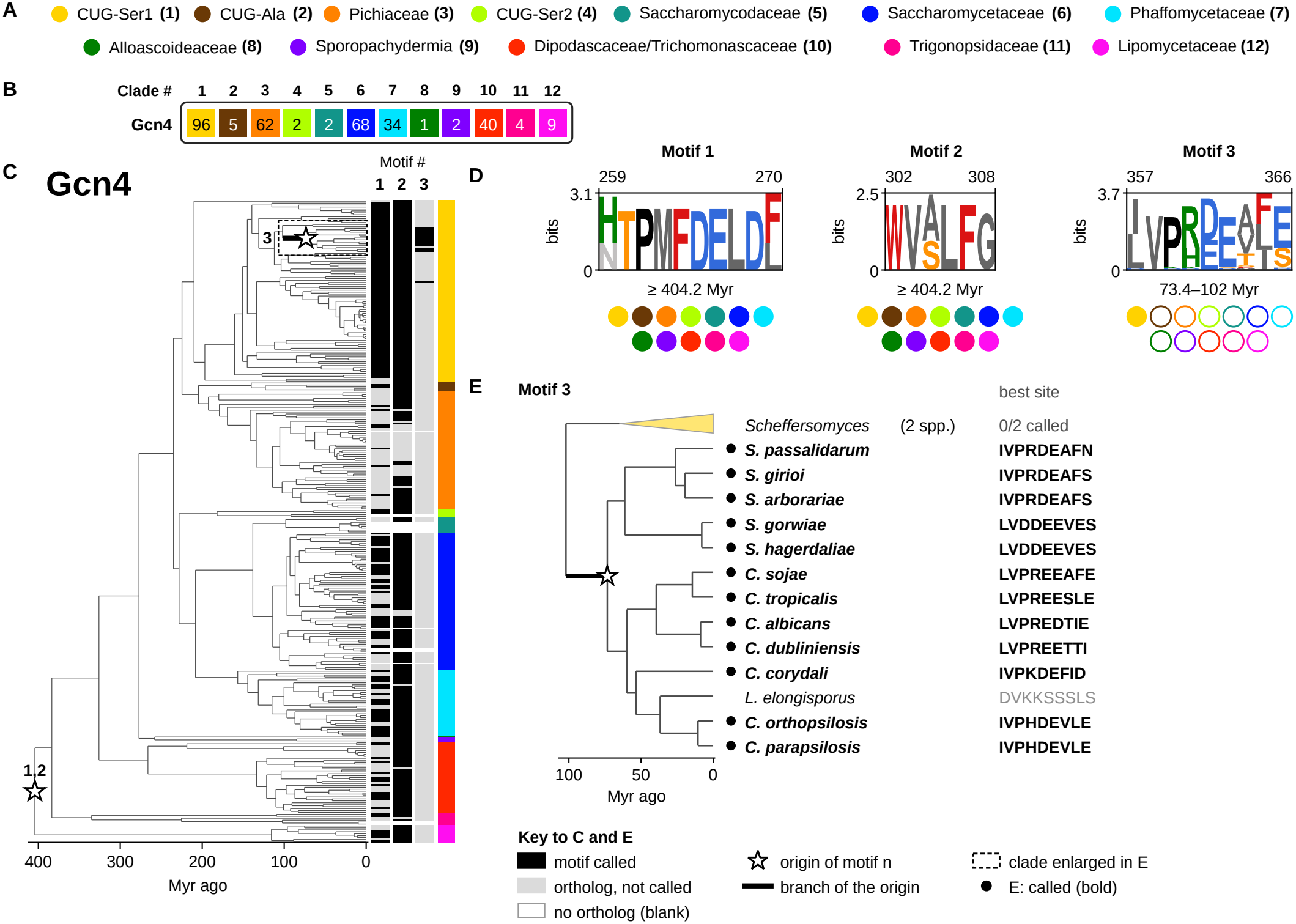
Identifying a previously unstudied clade-restricted SLiM in Gcn4 orthologs. **(A)** A key for the 12 major clades. **(B)** Ortholog summary indicating how many Gcn4 orthologs were tested within each major clade **(C)** A phylogenetic tree indicating the presence or absence of motifs 1, 2, or 3 in each species. The calculated origin of each SLiM is indicated with a star. **(D)** Position weight matrices for motifs 1, 2, and 3, derived from phylogenetically guided alignment, extracted from node 436 (*Candida* and *Spathasora*) on the phylogenetic tree. The coordinates of each motif in the Gcn4 alignment are displayed as the positional boundaries of the motif. Below the motif, the origin time interval is displayed in million years (Myr). Each colored circle represents a major clade. If the motif’s origin was found to be above or nested within a major clade, the circle representing that major clade is filled. **(E)** A zoomed subset of the phylogenetic tree focusing on the species that lie within and just outside the origin of motif 3, which is indicated with a star. The species name and the sequence of the best site match are indicated for each protein. (Figure panels (A-E) generated with Claude Science *Beta*).

We then searched the Gcn4 IDRs specifically for sequences that were highly conserved only within a restricted clade of fungal species but were highly variable outside of this restricted clade. This approach identified a 9-amino acid sequence (LVPREDTIE) corresponding to positions 154-162 within Gcn4 in *C. albicans*. This sequence was present for species that lie in the *Candida* clade (Fig. S9, node 436) but appeared to be absent outside the clade (Fig. 2, motif 3). Using the PWM-based and Fisher’s exact test method described above, we verified the absence of the SLiM outside the *Candida* clade and confirmed that the motif is enriched only within the restricted *Candida* clade (12/13 species). An independent maximum likelihood ancestral reconstruction verified that the motif was gained at the node of the restricted *Candida* clade (Fig. S8).

### Does the newly evolved SLiM in the Candida Gcn4 affect its ancestral function?

In *S. cerevisiae, C. albicans*, and other yeast species, Gcn4 is a TR that regulates expression of a large group of genes (including those coding for amino acid biosynthetic enzymes) in response to amino acid starvation (*19*, *31–33*). As a result, a strain deleted for Gcn4 has a severe growth defect when it is starved for amino acids. We constructed a *de novo C. albicans gcn4* knockout (*Δ/Δ gcn4*) (Fig. 3A) and found, as expected, that it has a severe growth defect upon amino acid starvation. Specifically, its doubling time was 8 hours compared to the 1-2 hours for the parental strain or for a deletion strain that was complimented with an intact *GCN4* gene (reconstituted WT (hereafter referred to as “rWT”)) (Fig. 3A-B).

**Figure 3:**
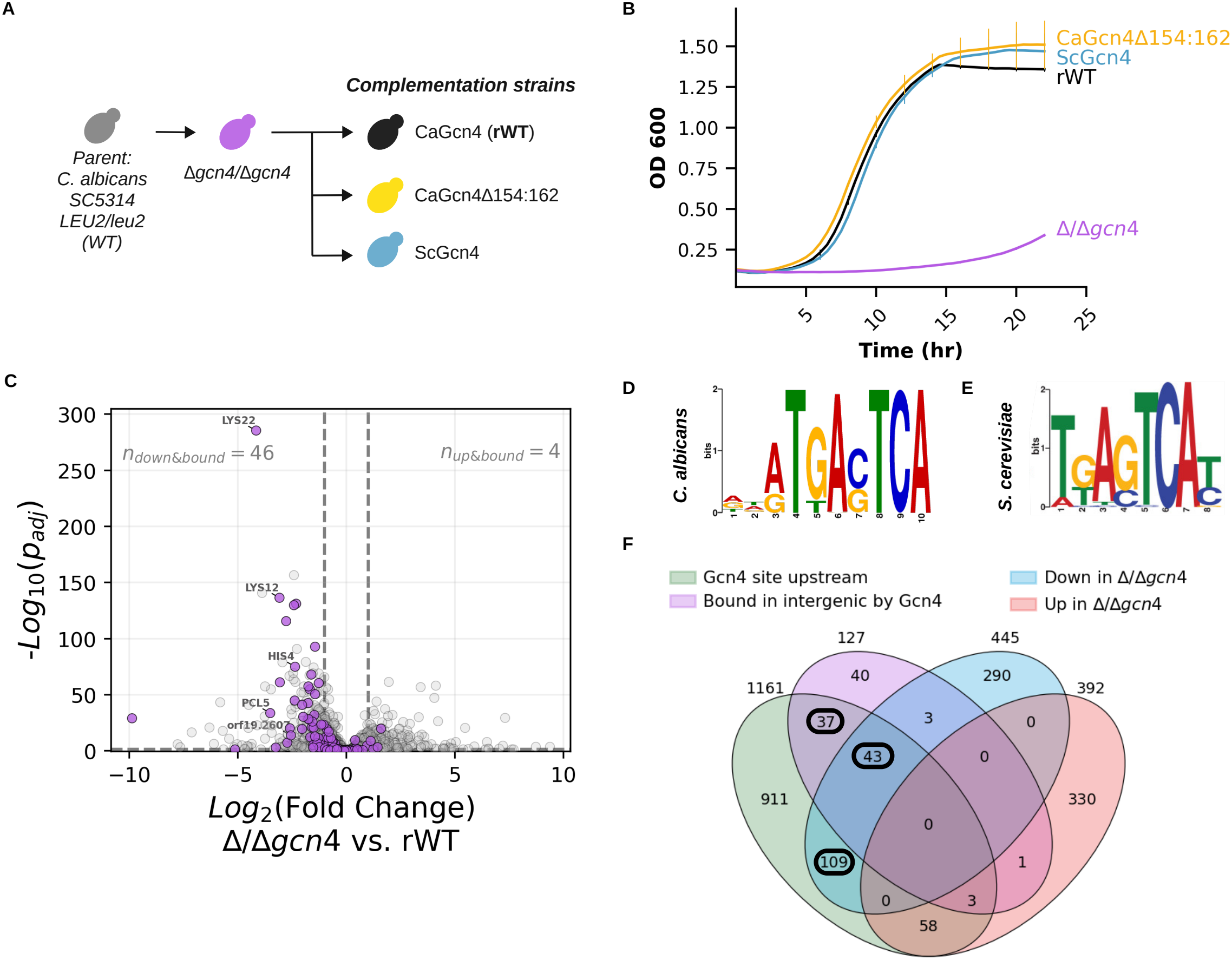
Mapping the Gcn4 regulon in C. albicans. **(A)** Lineage of the strains used in this study. **(B)** Growth curves for *Δ/Δ gcn4* (purple) and the complementation strains rWT (strain complimented with Gcn4 from *C. albicans,* indicated as reconstituted WT (rWT) in text and subsequent figures) (black), ScGcn4 (blue), and CaGcn4Δ154:162 (yellow) grown in SD without amino acids, measuring OD600 every 30 minutes for 24 hours. Error bars indicating the standard deviation are shown for every fourth time point (n=3). **(C)** Volcano plot for RNAseq of the *Δ/Δ gcn4* strain compared with rWT grown in SD without amino acids. Genes that are also bound upstream by Gcn4-myc in a ChIPseq experiment are highlighted in purple. 46 genes are both bound upstream by Gcn4-myc and down in *Δ/Δ gcn4* relative to rWT using a log_2_ fold change cutoff of -1 (n_bound&down_). 4 genes are both bound upstream by Gcn4-myc and up in *Δ/Δ gcn4* relative to rWT using a log_2_ fold change cutoff of 1 (n_bound&up_). Selected genes with known Gcn4 or Gcn4 associated functions (*LYS22*, *LYS12*, *HIS4*, and *PCL5*) and genes discussed in the text (orf19.2607) are annotated. **(D)** *C. albicans* Gcn4 motif identified in this study by applying MEME to regions centered around the Gcn4-myc ChIP-seq peaks (+/-100 bp). **(E)** *S. cerevisiae* Gcn4 motif from ChIP-seq experiment reprinted from Figure 2D of Srinivasan *et al.* (2020). **(F)** Venn diagram of genes with a Gcn4 binding motif within 500bp of the start codon (Gcn4 site upstream), genes that were bound by Gcn4 in the intergenic region in our ChiP-seq experiment (Bound in intergenic by Gcn4), genes with expression down by less than log_2_ fold change of -1 (Down in Δ/Δ gcn4), and genes with expression up by more than log_2_ fold change of 1 (Up in Δ/Δ gcn4). The black ovals over the Venn diagram indicate the high confidence set of 189 Gcn4-regulated genes.

To confirm that the *S. cerevisiae* and *C. albicans* Gcn4 carried out equivalent roles in increasing growth under amino acid starvation conditions, we replaced the *C. albicans* Gcn4 with the *S. cerevisiae* ortholog (hereafter, “ScGcn4”). *S. cerevisiae* Gcn4 restored growth of the *C. albicans gcn4* deletion strain as we observed no difference in growth between rWT and ScGcn4 in media lacking amino acids (Fig. 3B). This result shows that differences between *S. cerevisiae’s* and *C. albicans’* Gcn4 (including the newly evolved SLiM) did not fundamentally change the ancestral role of Gcn4 that was present long before *S. cerevisiae* and *C. albicans* diverged from a common ancestor. Consistent with this idea, deletion of the newly evolved SLiM from the *C. albicans* Gcn4 (hereafter, “CaGcn4Δ154:162”) did not affect the growth rate under amino acid starvations conditions (Fig. 3B).

### Mapping the Gcn4 Regulon in C. albicans

As a first step in determining the function of the newly evolved SLiM in *C. albicans’* Gcn4, we determined the Gcn4 regulon in *C. albicans* using a combination of RNA-seq, ChIP-seq, and bioinformatic searches for *cis*-regulatory elements in gene promoter regions. We determined by RNA-seq which genes depend on Gcn4 for proper expression in *C. albicans*. Specifically, we compared the transcript levels in the *Δ/Δ gcn4* strain to transcript levels in rWT during early log phase (OD ∼0.4) four hours after a shift to amino acid starvation. (As described in Fig. S10, we ensured that suppressor mutations did not accumulate during this time.) The expression of over 800 genes was dependent on Gcn4 under these conditions (log_2_ fold change cutoff of 1). 445 genes had significantly lower expression in the *Δ/Δ gcn4* strain relative to rWT and 392 genes had significantly higher expression relative to rWT (Fig. 3C, S11).

To determine genes directly bound by Gcn4 in *C. albicans*, we performed chromatin immunoprecipitation (ChIP-seq) using a myc-tagged Gcn4, which fully complemented the growth defect in amino acid starvation conditions. We found Gcn4 is present (with fold-change >1.5 relative to the untagged control in two replicates) in the intergenic region of 127 genes (Fig. S13, File S1). Using a motif detection tool (*34*) on these 127 intergenic regions, we identified Gcn4’s canonical conserved 2-fold symmetric T[G/T]A[G/C]TCA *cis*-recognition element (Fig. 3D), which matched the published motif for *S. cerevisiae’s* Gcn4 (Fig. 3E) (*31*). From these results we can conclude that the DNA sequence recognized by Gcn4 has been maintained since *S. cerevisiae* and *C. albicans* diverged from a common ancestor, consistent with the fact that the DNA binding domain itself is highly conserved over this timescale. This result is also consistent with the previously described observation that *S. cerevisiae* Gcn4 compliments the *C. albicans* Gcn4 in growth in amino acid starvation.

Using the *cis*-recognition element from the ChIP-seq experiment, we searched the 500 bp upstream regions of all 6640 genes in the *C. albicans* genome for the presence of the Gcn4 recognition element. We found that approximately 1161 genes have a Gcn4 recognition element in their upstream regions. We then determined that the 445 genes with decreased expression in the absence of Gcn4 (log_2_ fold change cutoff of less than -1) are enriched for the Gcn4 *cis-*recognition element (152 genes, 1.9-fold the number expected by chance, hypergeometric p-value 1.5x10^-17^) (Fig. 3F). The 392 genes with increased expression in the absence of Gcn4 were not enriched for the Gcn4 site (61 genes, 0.8-fold the number expected by chance, hypergeometric p-value 0.9), indicating that Gcn4 in *C. albicans* acts primarily as an activator of gene expression, and that genes with increased expression in a *Δ/Δ gcn4* strain are likely indirect responses. The 127 genes identified by ChIP-seq are also enriched for the Gcn4 *cis-*recognition element (3.6-fold the number expected by chance, hypergeometric p-value 9x10^-33^). From here we define high-confidence Gcn4-regulated genes as genes that have a Gcn4-recognition element in the 500 bp upstream region and are (1) bound by Gcn4 (by ChIP-seq) or (2) exhibit reduced gene expression in *Δ/Δ gcn4* relative to rWT or (3) both. We found that 189 genes meet these criteria.

Pathway enrichment analysis using the KEGG database (*35–37*) showed that the 189 Gcn4-regulated genes are enriched for a broad range of metabolic pathways including amino acid synthesis and vitamin synthesis (Fig. S12). A comparison of these results with published RNA-seq studies in *S. cerevisiae* (*31*, *32*), shows that Gcn4 regulates expression of similar pathways in both species.

### Testing the role of the newly evolved SLiM in the C. albicans Gcn4

Given the similarities between the *S. cerevisiae* and *C. albicans* Gcn4 proteins, what might be the role of the newly evolved SLiM in the *C. albicans* Gcn4? To answer this question, we deleted the SLiM from the *C. albicans* Gcn4 (CaGcn4Δ154:162) and monitored the effect by RNA-seq under the amino acid starvation condition. Specifically, we compared the RNA-seq profiles of the CaGcn4Δ154:162 strain to the control strain, rWT. As expected, expression of most of the Gcn4-regulated genes were not affected by the CaGcn4Δ154:162 deletion, but four Gcn4-regulated genes ((orf19.2607, orf19.2633.1, orf19.4653, orf19.7279.1) showed a significant increase in gene expression (log_2_ cutoff of 1) (Fig. 4C, S14). Consistent with this result, the *S. cerevisiae* Gcn4 (which naturally lacks the SLiM) also showed elevated levels of these four genes (Fig. 4, S14-15). Taken together, these results indicate that the newly evolved SLiM acts to attenuate the expression of a small set of genes in *C. albicans*.

**Figure 4:**
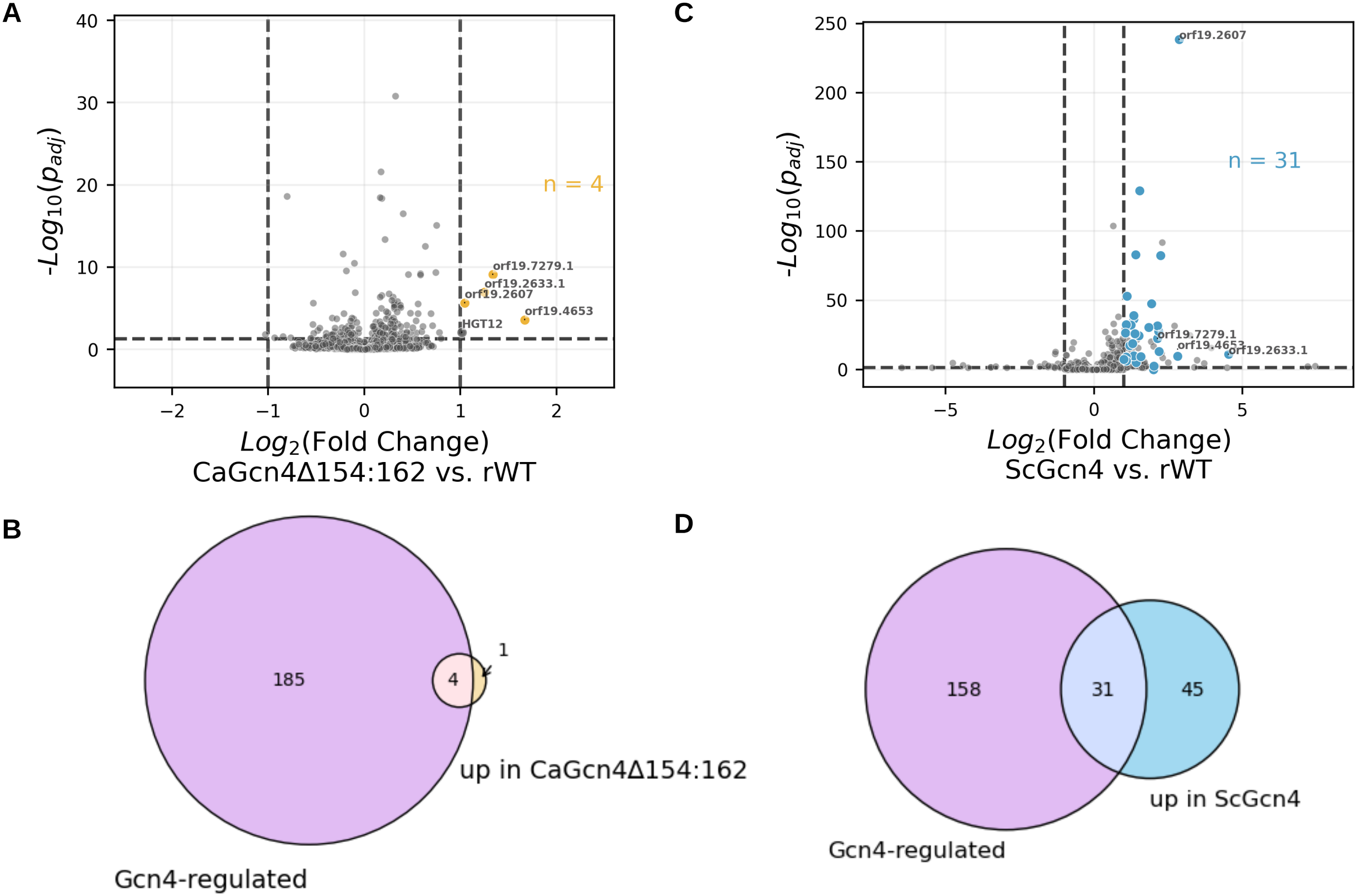
Testing the role of the newly evolved SLiM in the C. albicans Gcn4 protein. **(A)** Volcano plot for RNAseq with CaGcn4Δ154:162 compared with rWT grown in SD without amino acids. Genes highlighted in yellow are also Gcn4 regulated (as per the criteria defined in the text). Selected genes discussed in the text (*orf19.2607*, *orf19.2663.1*, *orf19.4653*, *orf19.7279.1*, *HGT12*) are annotated. This plot focuses on genes with Log_10_(p_adj_) values below 40, a plot without this limit is included in the extended data as Fig. S14A. **(B)** Venn diagram of Gcn4-regulated genes (Gcn4-regulated, purple) compared to genes with expression up by more than log_2_ fold change of 1 in (A) (Up in CaGcn4Δ154:162, yellow). **(C)** Volcano plot for RNAseq with ScGcn4 compared with rWT grown in SD without amino acids. Genes highlighted in blue are also Gcn4-regulated (as per the criteria defined in the text). Selected genes discussed in the text (*orf19.2607*, *orf19.2663.1*, *orf19.4653*, and *orf19.7279.1*) are annotated. **(D)** Venn diagram of Gcn4-regulated genes (Gcn4-regulated, purple) compared to genes with expression up by more than log_2_ fold change of 1 in (C) (Up in ScGcn4, blue).

### Analyzing expression of a C. albicans gene affected by the Gcn4 SLiM deletion

To understand the role of the SLiM in Gcn4 in more detail, we constructed a GFP reporter (p2607-GFP) in which the 500 bp region immediately upstream of orf19.2607, one of the genes whose expression was attenuated by the SLiM and also meets all criteria to be considered a Gcn4-regulated gene, drives GFP expression (Fig. 5A). After four hours of amino acid starvation, expression of the reporter was elevated in the SLiM deletion strain (CaGcn4Δ154:162) relative to rWT, mirroring our RNA-seq results (Fig. 5B). (Additional controls are provided in Fig. S17).

**Figure 5:**
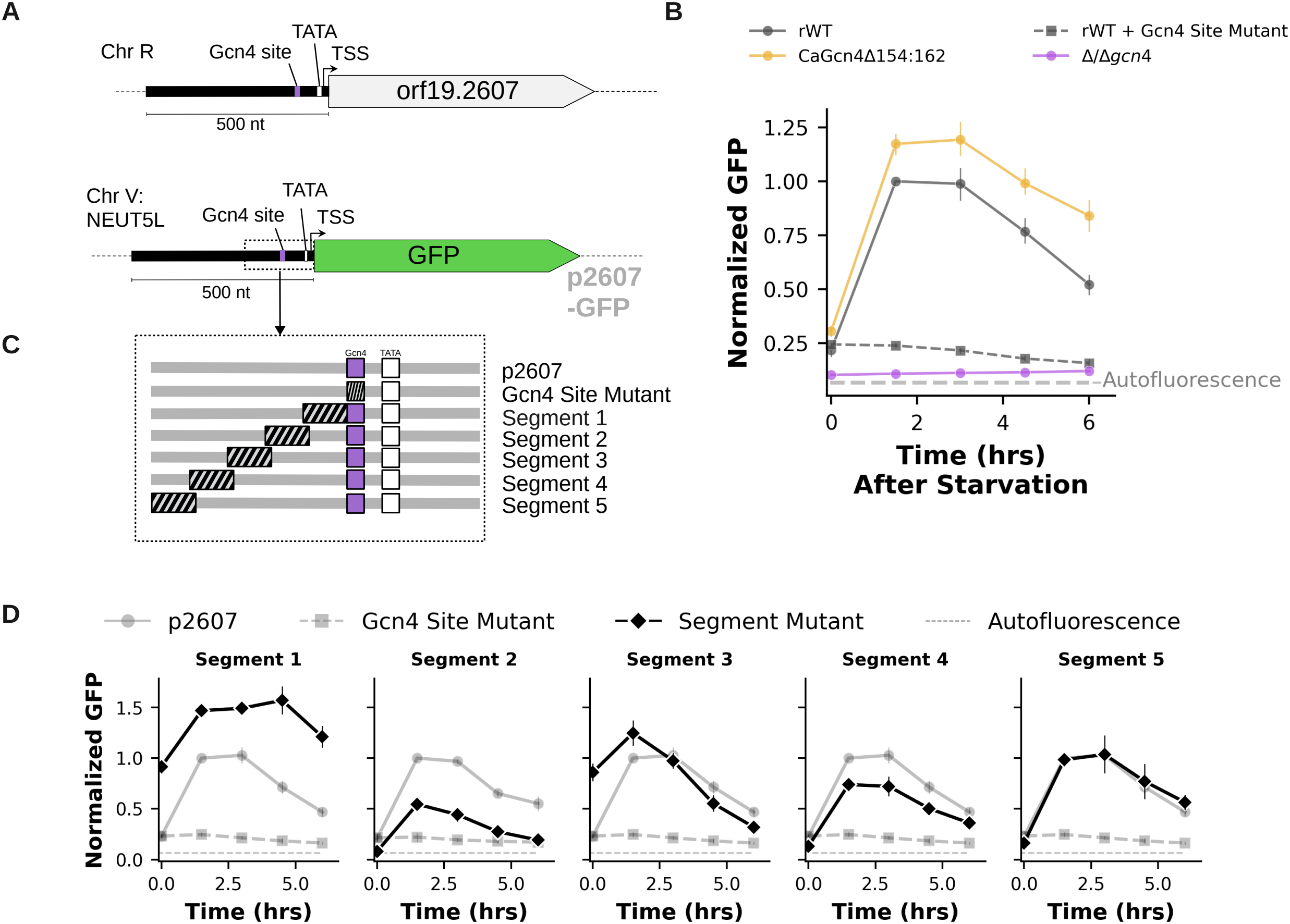
Analyzing the expression of a C. albicans gene affected by the Gcn4 SLiM deletion. **(A)** Genetic locus of *C. albicans* gene *orf19.2607* (top panel), and genetic locus of the reporter construct (p2607) which consists of 500bp upstream of the gene orf19.2607 cloned upstream of GFP in the *NEUT5L* locus (bottom panel). Chromosome number, Gcn4 site (purple), TATA box (white), and transcription start site (TSS) are indicated. **(B)** GFP expression curves for p2607 reporter strains (*Δ/Δ gcn4* (purple), rWT (black), and CaGcn4Δ154:162 (yellow) grown in SD without amino acids. Marker shapes indicate the WT p2607-GFP reporter (circles) or the p2607-GFP reporter with a randomly mutated Gcn4 site (squares). GFP levels are reported as normalized GFP, which is the median FITC-Area of the doublet population normalized to that of rWT at 1.5 hours. GFP levels are reported every 1.5 hours for 6 hours. Error bars represent the standard deviation at each time point (n=3). The grey hashed line indicates autofluorescence from strains without the integrated reporter that were grown and measured under the same conditions. **(C)** Zoomed in portion of panel A displaying the arrangement of the segment mutants (Gcn4 Site Mutant and segments 1-5) with the location of random mutations depicted as hashed rectangles. **(D)** GFP expression curves for segment mutants 1-5 (black diamonds) as indicated at the top of each subplot, curves are also shown for the p2607 (grey circles) and Gcn4 site mutant (grey squares) internal controls from the same experiment. GFP levels are reported as normalized GFP, which is the median FITC-Area of the doublet population normalized to that of p2607-GFP at 1.5 hours. GFP levels are reported every 1.5 hours for 6 hours. Error bars represent the standard deviation at each time point (n=3). The grey hashed line indicates autofluorescence from strains without the integrated reporter that were grown and measured under the same conditions.

To map the DNA sequences necessary for the SLiM-dependent attenuation, we generated reporter strains in the rWT strain background carrying random mutations (“scrambles”) in eight 25 bp segments spanning the region surrounding the Gcn4 binding site (Fig. 3C, S18A). Only one of the eight scrambled segments (Fig. 3D, (Segment 1)) mirrored the effect of the SLiM deletion, that is the attenuation was relieved. Specifically, the “scrambled” Segment 1 remained elevated after the initial induction by Gcn4, rather than attenuating over time as in the intact reporter. As Segment 1 was located immediately upstream of the putative Gcn4 binding site, we propose that it is recognized by a protein that acts (directly or indirectly) with Gcn4 to attenuate transcription. The remaining seven “scrambles” had other effects but did not compromise the attenuation ((Fig. 3D (Segments 2-5), S18B (Segments 6-8)).

## Discussion

Compared to other proteins in the eukaryotic cell, transcriptional regulators are enriched for long stretches of amino acids that are poorly conserved and are typically annotated as IDRs (*38–40*). Despite their poor conservation, IDRs have been shown to have crucial roles in the regulation of transcription (for examples see (*6–14*)).

Several explanations, not mutually exclusive, have been offered for the poor conservation of IDRs at the primary sequence level (*1*, *2*). First, large stretches of IDRs could be maintained neutrally with little or no selection for function, other than preventing interference with other processes. Second, even if portions of IDRs are functional, constraints on 3-dimensional folding are relaxed. Third, selection on IDRs may act on overall amino acid composition (e.g. net charge) rather than primary sequence. Fourth, even if there is selective pressure to maintain functional SLiMs in larger IDRs, evolutionary “movement” of these low information content sequences within IDRs can mask their conservation.

In this paper, we explore the idea that short, functional SLiMs within the IDRs of TRs could be identified by searching for short sequences that have become fixed only in strictly defined lineages rather than being more broadly conserved. In other words, we were interested in highlighting recently evolved SLiMs.

We developed a sequence analysis pipeline, based on phylogenetically informed protein alignment, to identify SLiMs in IDRs of transcription regulators that appeared only recently across evolutionary time scales. Due to the high quality and large number of genome sequences available, we carried out this analysis across the fungal lineage, encompassing approximately 400 million years of evolutionary time (*20*). Using three test cases, we established that the algorithm could identify recently evolved SLiMs that had been previously discovered through extensive biochemical and genetic experiments (*3*, *22*, *23*).

After validating the underlying approach, we used this pipeline to identify a recently evolved 9-amino acid SLiM in the IDR of the Gcn4 protein that emerged approximately 100 million years ago and is specific for the *Candida* clade of fungi. This SLiM is present in 12 species in this clade and is absent outside the clade. In particular, the motif is absent in the *Saccharomycetaceae*, which includes *S. cerevisiae*, an important outgroup for our analysis.

We then determined, using a variety of experimental approaches, whether the emergence of this SLiM provided Gcn4 with a new function restricted to the clade in which the motif arose. We showed that acquisition of the SLiM did not compromise the ancestral function of Gcn4 (regulating the response to amino acid starvation) but is needed to properly regulate a set of four Gcn4-regulated genes in *C. albicans*. Specifically, the SLiM is required to attenuate the expression of these genes. This conclusion was reached by deleting the SLiM from *Candida* Gcn4 and examining the consequences by RNA-seq. In addition, we showed that the *S. cerevisiae* Gcn4 protein, when expressed in *C. albicans,* does not carry out this “extra” function of the *Candida* Gcn4. These results indicate that there is not a “compensatory” change (either in a different location or with an altered sequence) in the *S. cerevisiae* Gcn4 that allows it to carry out the same function in the absence of the *Candida*-specific SLiM. Finally, by scrambling the DNA within the control region of an attenuated gene and analyzing the effect on expression of a GFP reporter gene, we determined that the attenuating function is dependent on a specific *cis*-regulatory sequence that lies upstream of the attenuated gene. Taken together, our results suggest that the recently evolved SLiM couples Gcn4 to a second regulator. Although acquisition of the SLiM conveys only a subtle change in transcriptional regulation by Gcn4, the SLiM is highly conserved in the *Candida* clade and therefore appears to be under stabilizing selection in that clade. Consistent with its relatively recent appearance, the *Candida*-specific Gcn4 SLiM serves as an example of evolutionary fine-tuning rather than a drastic rewiring of the transcription circuitry.

Our results support the view (*1*) that SLiMs in IDRs share important principles with *cis*-regulatory sequences, the DNA sequences bound by transcription regulators: (1) they are short and often information-poor; (2) they are modular in the sense that they can be experimentally “mixed and matched;” (3) their gains and losses do not compromise the ancestral function of the TR and (4) they can arise from “random” sequences through relatively few mutations. Regarding this last point, the positions of both SLiMs within IDRs and *cis*-regulatory sequences within stretches of DNA are relatively unconstrained. Therefore, within any long stretch of amino acids or DNA, there are likely to be multiple “near-miss” sequences that can be converted to functional sequences by a few mutational steps.

It is well-established that changes in gene regulation are a major source of evolutionary novelty. *Cis*-regulatory changes have been emphasized as a mechanistic explanation, in part because such changes can produce novelty with minimal pleiotropy. A more comprehensive view holds that changes in TRs themselves, particularly those that do not cause pleiotropy (as in the example studied here) are equally important. Taken together, both types of changes may be sufficient to explain, at least in principle, the mechanisms through which evolutionary changes in gene expression bypass fitness barriers and produce biological novelty.

## Materials and Methods

### Compiling a 332 yeast genomes database

To compile the databases (Fig. S1, row 1), genome assemblies with their corresponding annotation, protein-coding, and DNA-coding files and a time-calibrated phylogenetic tree were downloaded from Figshare: 10.6084/m9.figshare.5854692 (*20*). The companion ortholog dataset, which used OrthoMCL (*41*) across all proteomes to group genes into orthologous groups (OGs) as described in (*20*), was also downloaded from Figshare: 10.6084/m9.figshare.5854692 (*20*).

The gene names from the aforementioned downloaded dataset maintained the default output format from the MAKER genome pipeline (e.g. -processed-gene-0.2-mRNA-1_1) and required updating to allow for simple gene calling by gene name (Fig. S1, row 2). All gene names across every file in the dataset, except for *S. cerevisiae* and *C. albicans,* were modified to a unique gene identifier made up of a unique species identifier (the first two letters of the genus followed by the first 8 letters of the species name and the first three letters of the strain name if relevant) and a unique gene number (based on order of the genes in the genome’s annotation file) (e.g. the first gene in the *Candida glabrata* record (augustus_masked-CR380947-processed-gene-0.46-mRNA-1_1) was renamed to CaGlabrata_000001). As the original dataset separated the *S. cerevisiae* reference genome’s data (assembly (gtf), peptide sequence (fasta) and coding sequence (fasta) files) from all other species’ data, these *S. cerevisiae* files were relocated into the file directory containing the respective data from the other species. The original master metadata file from Figshare: 10.6084/m9.figshare.5854692 (*20*) was then modified to indicate the file directory for each datatype (assembly, protein-coding, DNA-coding) for each species.

To link genes to their orthologs (Fig. S1, row 2), we mapped the ortholog index (OGidx) for each gene to each species annotation file. The OGidx (defined by the OrthoMCL output) is a unique identifier for a gene within a species. It is defined by a species number (1–332) that identifies a given species genome followed by a gene number corresponding to a gene in the genome. In the OrthoMCL output, every row has a unique orthologous group (OG) that contains a list of genes in the OGidx format. To find a given gene’s orthologs, we found rows that contained the OGidx and returned the list of genes (represented by their OGidx) in that row. Because some genes were found within more than one row, or mapped to multiple OGs, we returned the row that contained the greatest number of genes. Each gene in the row’s list could then be mapped back to its source species by the Species # in its OGidx, and the gene itself could be retrieved by its OGidx.

### Finding Gcn4, Matα2, Met4, and Pho4 orthologs

Orthologs were found by providing the database with a table of queries for genes of interest (Fig. S1, row 3). Each row of the query contained a gene ID and its source species. Each query gene’s orthologs were retrieved by finding its OGidx in the source species updated annotation file, and linking it to its orthologs, as described above. Each ortholog was then traced back to its source genome by its OGidx. Each ortholog was recorded to a new table containing all of the query gene’s orthologs. This table was then used as the input for building ortholog sequence files (Fig. S1, row 4).

Ortholog tables were generated for the genes, *GCN4*, *MATα2*, *MET4*, and *PHO4*: the specific queries are detailed in Table S1. For genes that appeared to diverge over the yeast lineage as determined by distinct OGs, *MET4* and *PHO4*, we queried the database using both the *S. cerevisiae* gene and the *C. albicans* gene. In the case of *PHO4*, we also queried the database using the *C. glabrata* gene. We note that *MATα2* was only present in genome assemblies that contained the α locus (83 species).

### Generating *GCN4*, *MAT*α2, *MET4*, and *PHO4* ortholog peptide fasta files

Ortholog peptide fasta files for the four genes of interest were written by generating ortholog tables for *GCN4*, *MAT*α2, *MET4*, and *PHO4* as described above. Each ortholog table was used to retrieve and record the peptide sequences of each of the orthologs in a new fasta file.

### Identifying clade-restricted motifs utilizing phylogenetically guided protein alignment

Phylogenetically guided protein alignment was performed for a gene of interest utilizing a custom Python script (available at https://github.com/mgarber21/PhyAlign332Y.git. The alignment first ran two refinement steps with (1) cd-hit-2d and (2) cd-hit (*42–44*) to (1) remove length outliers based on the query size and (2) drop duplicates based on percent similarity to the query. The fasta entries for sequences that passed these initial refinement steps were written as a new fasta file which was then passed to the next analysis step. The alignment was then performed in two steps (1) reference alignment and (2) full alignment. Subclades of the time calibrated tree were defined by a specified time cutoff parameter (Table S1). Single representative species from each subclade were then selected and the selected representative protein sequences from the representative species were written to a new fasta file that was passed to MAFFT (*45*) (with the --auto parameter selected) to generate a reference alignment. This reference alignment and the refined fasta file were then passed to MAFFT (*45*) to generate a full sequence alignment (with the --6merpair, --reorder, --keeplength, --addfragments parameters selected). All input sequence files, refinement files, reference alignments, and full alignments, are available at https://github.com/mgarber21/PhyAlign332Y/tree/main/protein_alignment/database_files.

The resulting alignments were then visualized as follows. The entries were sorted by the order in which they are found in the time calibrated phylogenetic tree. The amino acids were grouped and colored based on their shared chemical properties. A background color corresponding to each major clade was applied and visible behind the amino acids. Lines denoting the boundaries of each subclade defined by a specified time cutoff were displayed as lines above and below the group of species and their respective aligned sequences. The alignment was then manually inspected for conserved motifs in unstructured regions of the protein that lie within the specified clade boundaries. Interactive alignment visualizations are available at https://github.com/mgarber21/PhyAlign332Y/tree/main/protein_alignment as “.html” files.

The specific inputs used to generate alignments for each query reported here, as well as the clade restricted-feature positional and time boundaries in the resultant alignment are indicated in Table S1. Alignment stretches of interest (typically denoting a motif) were then collapsed into position weight matrices (PWMs) using the clade restricted-feature’s positional and time boundaries from the resultant alignment. PWM files are available at https://github.com/mgarber21/PhyAlign332Y/tree/main/protein_alignment as “.csv” files.

### Scanning full length protein sequences against position weight matrices

To determine whether the motif we developed was overlooked in any of the other orthologs outside the restricted clade, an orthogonal motif scanning strategy was employed. Taking the motif, we independently scored the entire set of unaligned protein sequences in the ortholog fasta file for the motif with FIMO (*46*).

To create a complete ortholog record for the protein Met4, which we noted was missing representation from several ancestral major clades due to a duplication event, the entries from the Met28 (its duplicate) ortholog fasta file from the missing species were appended. This appended record was used to scan Met4 orthologs for its motifs and subsequent analyses.

### Calculating the origin of the motif

To calculate the origin of the motif, the output from the scanner was then passed through a *motif carrier test* (Fig. M1). Briefly, a species was considered to have the motif if the species contains a protein with a motif q-value < 0.1 (Benjamini-Hochberg correction). A species is considered a carrier when the motif was present (Fig. M2). To prevent closely related species from adding more weight than their evolution suggests, species represented were converted to votes. Species that split less than 5 million years ago were first merged into one species vote, such that if the motif was present in any of these closely related species, they were counted as a single carrier and single vote. All other species are considered as a single vote, with the potential to be a single carrier. Species that were not represented in the scanner output did not get a vote.

To determine the inside/outside probability of carrying the motif, binomial and/or Fisher’s exact tests were performed (Fig. M2). The Binomial Test indicated whether the number of carriers compared to the number of votes was represented above the expectation by chance in the inside or outside groups. The Fisher’s exact test indicates whether the motif was enriched for carriers among votes in the inside group versus the outside group.

To determine whether the motif was present across the tree, we performed a *deep origin test* (Fig. M3). The tree was split 5 times along the tree’s backbone starting from the root. At each split the inside and outside probabilities, as determined by binomial tests were calculated. The deep origin test passed when both outside and inside probabilities were ≤ 0.01. The oldest passing split was reported as the origin. The origin time was reported as ≥ passing clade’s age.

If the deep origin test failed, a *carrier walk test* to determine an earlier origin was performed (Fig. M1). Tests were performed as a series of steps along the lineage of the phylogenetic tree toward the root, starting from species that contain the motif. As the starting species, the first carrier, “walked” along its lineage, it added carriers and votes based on the above criteria. As the carrier “walked” up the tree, it added every carrier and vote from the sister lineage under the new node to the inside group and removes them from the outside group. A group passed if (1) there were at least 2 votes in the inside group, (2) the Binomial Test probability in the inside group was ≤ 0.05, (3) the Fisher’s exact test probability was ≤ 0.05, and (4) the Binomial Test probability in the outside group was greater than 0.05 (outside not above chance). The test stopped when two consecutive steps along the walk failed to add new carriers, and the origin was reported as the passing group with the smallest Fisher probability. The origin time was reported as the interval from the passing clade’s age to its parent’s age.

The origin of the motif was determined by considering the results from multiple “walks” arising from distinct carriers. When multiple walks converged on a single origin, the results were pooled into one candidate origin. When distinct walks result in nested origins, the origin with the smallest Fisher probability was reported. If multiple distinct origins were found, the code reported each origin to indicate that the motif may be enriched in more than one clade.

Code synthesis for the scanner and the origin calculator was assisted by Claude Science. Code and additional data are available at https://github.com/mgarber21/protein_motif_origin.git.

### Reconstructing ancestral states to determine gains and losses of each motif

As an independent test of the time at which the Matα2, Met4, Pho4, and Gcn4 motifs were gained or lost, ancestral states were reconstructed based on presence of the respective motifs with PastML v. 1.9.53 using the time-calibrated 332 species tree. Motif presence was determined as above, present if q>0.1, otherwise absent, or missing if there was no ortholog. Each motif was analyzed independently under the F81 model and the joint prediction method.

### Plasmid and strain construction

The plasmids and primers used in strain construction are detailed in File S2.

#### Gene deletion and complementation of GCN4

Gene deletion mutants in *C. albicans* were constructed using the Leucine auxotrophy CRISPR-Cas9 method detailed in (*47*).

To generate pMG5 (the repair template for GCN4 complementation of the *Δ/Δ gcn4* strain and the design template for constructing the mutant *GCN4* repair template plasmids) the region from 384 bp upstream to 419 bp downstream of *GCN4* was PCR amplified from purified *C. albicans* DNA adding 25 bp homology to both ends of pUC19. The primers also introduced sites for the restriction enzyme Esp3I (Fischer Scientific, FERFD0454) flanking the upstream and downstream regions of *GCN4* (pUC19-Esp3I-GCN4 region-Esp3I-pUC19). The resultant PCR product was subcloned into the pUC19 plasmid by Gibson Assembly (NEB, E2611L) followed by transformation into *E. coli* Dh5alpha cells (NEB, C2987H) with selection on Luria Broth (LB) plates supplemented with 100 µg/mL Carbenicillin (LB+Carb). The add-tag repair template for deleting *GCN4*, pMG6, was generated by PCR amplification from pMG5 with primers directly flanking the start and stop codons of *GCN4* that contained overhangs to generate the add-tag sequence. This plasmid was designed to contain a unique add-tag sequence, tgtcgagcactcggatcg, to allow for subsequent rounds of genome manipulation. Repair templates for the introduction of *GCN4* mutants were generated by site-directed mutagenesis (NEB, E0554S) of pMG5 utilizing primers directly flanking nucleotides 459-486 (corresponding to amino acid residues 154:162) of the *GCN4* gene (pMG9). The ScGcn4 repair template was generated by amplifying *GCN4* from purified *S. cerevisiae* DNA in 2 parts, 0-447 bp and 600-847 bp with homology to the upstream and downstream regions of *C. albicans GCN4*. The remaining portion of the *S. cerevisiae GCN4* sequence, spanning 424-622 bp, contained 4 CTG (Leucine) codons. To avoid problems related to the use of CTG to code for Serine in C. *albicans*, this sequence was codon optimized to utilize other Leucine codons, and the resulting sequence was then ordered from IDT. The 3 ScGcn4 parts and the pMG5 backbone, which excluded the *C. albicans GCN4* coding sequence, were assembled by Gibson Assembly (NEB, E2611L) followed by transformation into *E. coli* Dh5alpha (NEB, C2987H) with selection on LB+Carb plates to give plasmid pMG10. The CaGcn4-myc plasmid (pMG47) was generated by using site directed mutagenesis (NEB, E0554S) to replace the GFP coding sequence from pMG31 (a plasmid with GFP fused to the c-terminus of *GCN4* by the GSAGSAAGSGEF linker (*48*)) with a *C. albicans* codon optimized sequence for a single myc-tag (EQKLISEEDL) downstream of the aforementioned linker. Subsequent versions of CaGcn4-myc for various *GCN4* mutants were generated by site-directed mutagenesis as described above. All plasmids were sequence verified by either sanger and/or Plasmidsaurus whole plasmid sequencing. Positive strains were stored as freezer stocks at -80 °C.

*GCN4* deletion mutants in *C. albicans* were constructed by transforming a *C. albicans* strain heterozygous for the gene *LEU2* (*C. albicans* SC5314 *LEU2/lue2)* with pMG6, the Esp3I (Fischer Scientific, FERFD0454) linearized add-tag repair template described above, and with a guide RNA targeting *GCN4* following the method detailed in (*47*). Deletion of *GCN4* was verified by colony PCR and further validated by a pronounced growth defect, relative to the WT strain, on media that was not supplemented with free amino acids (SD media). *GCN4* complementation strains were constructed by transforming this *Δ/Δ gcn4*::add-tag strain (*Δ/Δ gcn4*) with Esp3I (Fischer Scientific, FERFD0454) linearized versions of the repair templates described above and guide RNA targeting the add-tag sequence tgtcgagcactcggatcg following the method detailed in (*47*). *GCN4* complementation was first verified by colony PCR and further verified by a restoration of the ability to grow comparable to the WT strain on media that was not supplemented with free amino acids (SD media).

#### Reporter Strains for gene orf19.2607 (p2607-GFP)

The previously reported plasmid for constitutively expressed GFP integrated at the *NEUT5L* genomic locus (pHG2) (*49*) was used as a template for PCR amplification (using primers oMG178 and oMG179) to serve as a universal backbone for construction of GFP reporter plasmids. Gene fragments consisting of the 500 bp directly upstream of the start codon of orf19.2607, or scrambled version of this region, were ordered from TWIST biosciences. The scrambled versions were designed by randomly replacing all A or T nucleotides with either G or C nucleotides and replacing all G and C nucleotides with either A or T nucleotides within the boundary of the segment. These gene fragments were designed to include 25 bp homology to the 5’ and 3’ ends of the aforementioned universal backbone. The universal backbone and gene fragments were assembled by Gibson Assembly (NEB, E2611L) followed by transformation into *E. coli* Dh5alpha (NEB, C2987H) cells followed with selection on LB+Carb plates. Colonies were sequence verified by Plasmidsaurus whole plasmid sequencing and strains with the correct plasmid sequence were stored as freezer stocks at -80 °C. These correspond to plasmids pMG70, and pMG72 through pMG80.

The fluorescent reporter plasmids were linearized with SphI and AatII and transformed into MGY46, MGY47, MGY58 and MGY61. Integration of the GFP expression cassette at the *NEUT5L* genomic locus was verified by colony PCR. The *SAT1* integration cassette was then recycled by overnight growth in YEP media supplemented with 2% maltose, after which cells were plated on YPD plus 25 μg/mL nourseothricin for 24 hours to identify small colonies which had lost the *SAT1* marker. These colonies were then replated on YPD with or without 400 μg/mL nourseothricin to verify loss of the *SAT1* marker. Colonies that failed to grow on YPD with 400 μg/mL nourseothricin were stored as freezer stocks at -80 °C.

### Media and growth conditions

*C. albicans* cells were allowed to recover for 3-4 days at 25 °C from glycerol freezer stocks on SD-Leu (yeast nitrogen base without Leucine with 2% dextrose) agar plates. Cells were then inoculated into yeast peptone dextrose (YPD) and grown overnight (∼16 hours) to stationary phase. The following day, 1 mL of the overnight culture was washed by three successive rounds of centrifugation (1503 X g) and resuspension with 1 mL phosphate buffer saline (PBS) (VWR International, VWR-0119-1000). Washed cells were then sub-cultured into a specified volume of yeast nitrogen base without amino acids with 2% dextrose (SD) at a specified OD. All cultures were grown at 30 °C with shaking (200 rpm floor shaker for 250 mL or 500 mL flasks), or on a roller drum (for 24mL culture tubes).

### Growth in 250mL flasks

Cells prepared as described above in *Media and Growth Conditions* were sub-cultured into 25 mL SD media within 250 mL flasks at an initial OD of 0.1. Growth was monitored over the course of the experiment by sampling 1 mL of culture into 1 mL cuvettes (Fisher, 14-955-127) and measuring absorbance at 600 nm (OD 600) with a WPA CO8000 Cell Density meter.

### Adaptive Growth Curves (250mL flasks)

*C. albicans Δ/Δ gcn4* strains were prepared, grown and monitored as described above in *Growth in 250mL flasks*. After 30 hours incubation in SD, cells were sub-cultured into 10 mL YPD in 24 mL culture tubes and were grown for a further 16 hours at 30 °C in a roller drum. The passaged cells were then washed as described above in *Media and Growth Conditions* and sub-cultured into 25 mL SD media (in 250 mL flasks) at an initial OD of 0.1. Growth of the resultant cultures were then monitored over the course of the experiment by sampling 1 mL of culture into 1 mL cuvettes (Fisher, 14-955-127) and measuring absorbance at 600 nm (OD 600) with a WPA CO8000 Cell Density meter.

### Growth in 96-well plate

Cells prepared as described above in *Media and Growth Conditions* were sub-cultured into 115 µL SD media at an initial OD of 0.01 or 0.1 in a 96-well plate (Fischer Scientific, 877253). Cells were incubated at 30 °C with double orbital shaking for 22 hours in a Tecan Spark 10 M with the OD 600 measured every 30 minutes to monitor growth.

### RNAseq growth conditions

*C. albicans* cells prepared as described above in *Media and Growth Conditions* were sub-cultured into 10 mL SD in 24mL culture tubes or 25mL SD in 250mL flasks at an initial OD of 0.1. Cultures were grown until early mid-log (OD ∼0.4) and then harvested by centrifugation (3282 X g for 5 minutes). The media was then aspirated and the pellets flash frozen in liquid nitrogen and stored at -80°C until subsequent RNA extraction and preparation. There are slight variations in the experimental setups for the RNAseq experiments presented here, the specifics of the setup for each experiment are detailed in File S2 under the “NGS Datasets” tab. Briefly, the experiment characterizing genes dependent on *GCN4* was carried out with 1 biological replicate seeded into 3 overnight culture per replicate. The experiment comparing the *C. albicans* strain bearing the Gcn4 from *S. cerevisiae* copy of Gcn4 (ScGcn4: MGY60, MGY61) to the *C. albicans* strain bearing the native copy of Gcn4 (MGY47) or Gcn4-myc (MGY155) (combined data for rWT) was carried out with 2 biological replicates seeded into 2 overnight cultures per replicate. The experiment comparing the *C. albicans* strain bearing the SLiM mutant (CaGcn4Δ154:162: MGY192) to the rWT (MGY183) strain both bearing a reporter for the gene orf19.2067 in the *NEUT5* locus (see details above) was carried out with 1 biological replicate seeded into 3 overnight cultures.

### RNA Extraction, Library Preparation, and Sequencing

RNA was extracted from *C. albicans* cell pellets using the Ambion RiboPure™ Yeast Kit (Invitrogen AM1926) following the manufacturer’s protocol including a DNase I treatment step. RNA concentration was measured using a Nanodrop 2000C (Thermo Scientific).

Libraries were prepared from 125 ng of input RNA using the Lexogen Quant-Seq FWD Kit (Lexogen, 191.96) with the following modifications to the manufacturer’s protocol. Libraries were amplified with indexing primers using the fluorescent amplification of next generation sequencing libraries technique (*50*). Briefly, the 2.5xSYBR solution provided with the Lexogen PCR Add-on and Reamplification Kit V2 (Lexogen, 208.96) was added to the endpoint PCR mix provided with the Lexogen Quant-Seq FWD Kit at a concentration of 0.035% (vol/vol). Additionally, the reaction volumes were reduced by half relative to the recommended volumes to accommodate fluorescence detection in a 384-plate format. Amplification was monitored by fluorescence detection using the CFX384 Touch Real-Time PCR System (Biorad). Pooling volumes were calculated by normalizing the end-point values to a maximum volume of 2000 nL and samples were pooled using an Echo 525 High Volume Transfer Liquid Handler (Beckman) as described in (*50*). Following pooling, the final library was purified using the protocol for purification following end-point PCR from the Lexogen Quant-Seq FWD Kit. The resulting pooled library was quantified using a Qubit 2.0 Fluorometer (Invitrogen) via the Qubit dsDNA (HS) High Sensitivity Assay Kit (ThermoFischer, Q32851) and assessed for quality with a TapeStation 4200 (Agilent) using the TapeStation High Sensitivity DNA kit (Agilent, 5067-5585, 5067-5587, 5067-5584). Finally, the libraries were diluted to a concentration between 5-10 nM and sequenced (100 bp, single end reads) on a NovaSeq X Plus (Illumina) at the University of California, San Francisco’s Center for Advanced Technology. Each sample yielded ∼15 million reads.

Several specific details in the RNA extraction, library preparation, and sequencing for the experiment comparing the *C. albicans* strain bearing the peptide motif mutant to rWT differed from the experiments described above. First, RNA was prepared using a protocol modified from (*51*) as follows: (1) an additional phenol-chloroform extraction was performed prior to isopropanol precipitation; (2) for all RNA samples from this experiment, the concentration of total RNA was determined using a Nanodrop and RNA integrity was analyzed using the Tapestation High-Sensitivity RNA kit (Agilent 5067-5579); and (3) libraries for these samples were prepared and sequenced with Plasmidsaurus RNA-seq services.

The raw RNA-seq data from the experiments reported here are available at the NCBI sequence read archive (SRA) with Bioproject numbers: PRJNA1575904, PRJNA1575908, and PRJNA1575918.

### RNA-Seq Data Processing

RNA-seq data were analyzed following the protocol outlined in (*52*). Briefly, fastq files were filtered for quality and trimmed of Illumina sequencing adapters and poly(A) tails using Fastp (0.20.1) (*53*). FastQC (0.11.9) was used to perform quality checks of data (*54*). Reads were mapped using STAR (2.7.9a) (*55*) to the *C. albicans* SC5314 Assembly 22 chromosomes file (version A22-s07-m01-r105) from *Candida* Genome Database (CGD) (*56*, *57*), modified to contain only A allele chromosomes. To generate a gene annotation file from reverse transcript data derived from poly(A) priming technique, bam files were converted into forward and reverse strand bedgraph files with a binsize of 20 basepairs using Deeptools (3.5.3) (*58*) and were analyzed for 3’ peaks using Peakstream with default parameters (*59*). Read counts were extracted from each bam file using FeatureCounts from the Subread package (2.0.1) (*60*) with the annotation file (GTF format) generated by Peakstream and the gene annotation for *C. albicans* SC5314 Assembly 22 (version A22-s07-m01-r105) from CGD (*56*, *57*) modified to contain nTAR fragment annotation (*61*). Genes with fewer than 10 reads across all samples were excluded from further analysis. PyDESeq2 (version 0.4.11) was used for differential expression analysis in Python. Normalization of raw counts was performed using the default size factor method in PyDESeq2 (*62*) and was performed within the same experiment and library unless otherwise specified. Differential expression for all relevant comparisons was modeled using the PyDESeq2 implementation of the DESeq2 statistical methods (*63*). The normalized counts for all strains and conditions for each experiment are available at https://doi.org/10.5061/dryad.5qfttdzqp.

### RNA-Seq Gene Exclusion Criteria

To control for variation between the 3 genotypically distinct WT samples (SC5314, SC5314 *LEU2/leu2* (Parent), and rWT-myc (CaGcn4-myc reconstituted in the *Δ/Δ gcn4* strain)) and rWT (CaGcn4 reconstituted in the *Δ/Δ gcn4* strain) expression changes were determined for SC5314 and SC5314 *LEU2/leu2* relative to the rWT strain. Genes that were differentially expressed by at least 2-fold in the other WT strains relative to the rWT strain were excluded from further analysis in all RNAseq experiments (Fig. M4-6).

### KEGG

KEGG Pathway analysis was conducted using a custom Python script (available at https://doi.org/10.5061/dryad.5qfttdzqp) built around a list of the subset of 5,998 *C*. *albicans* genes with a valid KEGG identity that were associated with each of 121 KEGG pathways downloaded from the KEGG website on 13 January 2023 (*Candida albicans* SC5314, Organism T00189, (https://www.genome.jp/kegg-bin/show_organism?org=T00189) (*35–37*). In brief, the notebook compares how many genes from a query gene set map to each KEGG pathway relative to how many of the genes from the 5998 gene set map to the same KEGG pathways and then uses the hypergeometric distribution function in the Python SciPy library to determine the probability of having at most the number of genes that map to the pathway and the probability of having at least one more than the number of genes that mapped to the pathway.

### ChIP-seq

Gcn4-1xmyc (MGY101 and MGY102) and untagged Gcn4 (MGY47 and MGY48) strains were prepared as described above in *Media and Growth Conditions* and then sub-cultured into 200 mL SD in 500 mL flasks at an initial OD of 0.1. We note that Gcn4-myc in MG101 and MG102 retained Gcn4 function as determined by complementation tests. When cultures reached OD 0.4, cells were fixed with 5.5 mL fresh formaldehyde (Sigma, 252549) for 15 minutes at room temperature with intermittent manual shaking. Cells were then quenched with 10.8 mL of 2.5% Glycine solution (made fresh in double distilled water) for 5 minutes at room temperature with intermittent manual shaking. Cells were collected by centrifugation at 3283 X g for 10 minutes at 4°C. Pellets were then washed one time with 5 mL ice cold Tris Buffer Saline (TBS), pelleted, and then washed with 1 mL ice cold TBS. Cells were then split between two tubes, pelleted, and stored at -80 °C for further processing. Only one of the pellets derived from each culture was processed in subsequent steps.

ChIP and library preparation for the tagged (MGY101 and MGY102, n=2) and untagged (MGY47 and MGY48, n=2) samples were performed as described previously (*64*) using anti-c-Myc (Invitrogen, AHO0062) to bind protein and Dynabeads for Protein G (Thermo Fisher Scientific, 0015D) to enrich for Myc-tagged proteins. 50 µL were collected from the tagged (MGY101, n=1) and untagged (MGY47, n=1) samples before immunoprecipitation to use as input DNA control samples. Input DNA control samples were diluted 2-fold and processed as described previously (*64*) without immunoprecipitation. Libraries of the enriched and input control samples were prepared with the NEBNext Ultra II DNA kit (NEB, E7103S) following the manufacturer’s instructions. The resulting pooled library was quantified using a Qubit 2.0 Fluorometer (Invitrogen) via the Qubit dsDNA (HS) High Sensitivity Assay Kit (ThermoFischer, Q32851) and assessed for quality with a TapeStation 4200 (Agilent) using the TapeStation High Sensitivity DNA kit (Agilent, 5067-5585, 5067-5587, 5067-5584). Finally, the pooled libraries were diluted to a concentration between 5-10 nM and sequenced (150 bp, pair end reads) on a NovaSeq X Plus (Illumina) at the University of California, San Francisco’s Center for Advanced Technology. Only the Read 1 (R1) sequences were considered in downstream data processing. The raw ChIP-seq data from this experiment are available at NCBI SRA with Bioproject number: PRJNA1575917.

### Data Processing for ChIP-seq

#### Peak Calling

ChIP-seq data were analyzed as described above in Data Processing for RNAseq to generate Bam files using only R1 reads. Bam files were converted into bedgraph files with a binsize of 20 basepairs using Deeptools (3.5.3) (*58*) and were analyzed for peaks using a custom Python script (available at https://doi.org/10.5061/dryad.5qfttdzqp). Briefly, all possible peaks in all samples were called by analyzing the first derivative of the alignment traces generated with Deeptools as described in (*58*). Peaks that were identified in both control (untagged, input) and test samples (tagged) (Fig. M7) or that were identified in only one of the two test samples were excluded from further consideration. Fold Change, which was used to quantify peak intensity, is calculated as the score (peak height) of each test sample divided by the average of the scores of the untagged samples at the peak’s chromosomal location. We note that the sequence depth was comparable between the test and control samples, allowing us to perform the previous calculation without introducing significant scaling artifacts. All peaks were then verified by visual inspection (see File S1) A Fold Change cutoff of 1.5 was used to discriminate against false positives unless otherwise specified.

### De novo motif discovery

A custom Python script (available at https://doi.org/10.5061/dryad.5qfttdzqp) was used to extract the DNA sequences 100 bp upstream and downstream of all peak locations with fold change over 1 into a fasta file. The Gcn4 motif was identified using MEME (*34*) with default parameters.

### Search for Gcn4 binding sites in *C. albicans genes*

A custom Python script was used to extract the DNA sequences 500 bp upstream of the start codon for all 6468 genes in the *C. albicans* genome. Each sequence was then scanned for an exact word match of the Gcn4 site taken from the de novo motif discovery, described above (TGAGTCA, TGACTCA, TTAGTCA, TTACTCA, TGAGTAA, or TGACTAA). Genes found to have one (or more) of the aforementioned sequences anywhere in their 500 bp upstream regions were reported as having a Gcn4 site upstream.

### Monitoring GFP expression in reporter strains

#### Measuring GFP expression over time

Cells prepared as described above in *Media and Growth Conditions* were sub-cultured into 25 mL SD within 250 mL flasks at an initial OD of 0.1. Fluorescence was monitored every 90 minutes over the course of 6 hours by removing 150 µL of the culture and diluting with PBS to achieve a cell density of approximately 1000-3000 cells per µL. Fluorescence was measured using the FL1-A (FITC) channel of an Accuri^TM^ C6 Plus Flow Cytometer (BD Biosciences, 488 nm laser, 533/30 bandpass filter). Where indicated, growth was also monitored over time by sampling 1 mL of the culture into 1 mL cuvettes (Fisher, 14-955-127) and measuring OD 600 with a WPA CO8000 Cell Density meter.

#### Gating Strategy

The flow cytometry data was analyzed using a custom Python script that utilized the Python library, FlowCytometryTools. The population of yeast cells were initially gated by comparing FCS-A and SSC-A in a log_10_ x-y plane and calculating the region that represents 80% density of the population. Cells that did not fall into this region were excluded. The resultant population was then further gated by comparing FCS-A and FCS-H in a linear x-y plane. Single cells that fell outside of a region defined by a polygon (Fig. M8A) that represent yeast doublets were excluded. Summary statistics (median and mean green fluorescence measured by the FITC-A (FL1-A) channel, post-gating population size) were then aggregated over for all samples for downstream data processing. The population size was used as quality control to ensure each datapoint represented a comparable number of cells. Quality control indicating that a normal distribution of fluorescence is a function of singlet, doublet, or triplet yeasts are shown in (Fig. M8B).

## Study Limitations

The algorithm that was used in this study to scan amino acid sequences to determine the presence or absence of SLiMs does not consider (1) insertions or deletions of residues (2) neutral amino acids substitution (e.g. F for Y) and could miss whether the motif was present in an ortholog that had diverged by insertion, deletion, or substitution. The test for SLiM enrichment in a clade used binomial and Fisher’s exact probabilities, a methodology that assumes all events are independent; however, the shared ancestry between the species implies dependence. Understanding this is a limitation of the approach, we provide data from independent ancestral reconstruction tests that take species dependence into account. Experiments that mapped the Gcn4 regulon were performed in an amino acid starvation growth condition; we acknowledge that another set of genes could be regulated by Gcn4 in other growth conditions.

## Author Contributions

M.E.G.: conceptualization, investigation, data curation, formal analysis, software, writing (original draft, reviewing and editing). M.B.L.: investigation, writing (reviewing and editing). J.Z.: investigation, writing (reviewing and editing). H.G.: investigation. K.S.: investigation. C.A.G.: supervision, funding acquisition. A.D.J.: conceptualization, writing (original draft, reviewing and editing), supervision, funding acquisition.

## Acknowledgements

We thank Ananda Mendoza for providing technical support for this project. We thank Kyle Fowler, Manjari Shrivastava, Francesca Del Frate, Horia Todor, Sukrit Silas, Lili Kim, and Deepto Muzumder for thoughtful discussion and advice. We thank the University of California, San Francisco’s Center for Advanced Technology, which is supported by UCSF PBBR, RRP IMIA, and 1S10OD028511-01 grants.

This work was supported by NIH grant 1R35GM156460-01 (to A.D.J.) and NIH grant R35GM118061 (to C.A.G.). The content is the sole responsibility of the authors and does not represent the views of the NIH or other funding agencies. Neither the NIH nor other funding agencies had any role in the design of the study, in the collection, analyses, or interpretation of data, in the writing of the manuscript, or in the decision to publish the results.

We acknowledge the use of generative AI for code development and generating plots and schematics. If AI was used to generate code or a figure it was explicitly indicated in the manuscript. Anything generated by AI was reviewed and verified by a real human.

## Data Availability

The raw RNA-seq data are available at the NCBI Sequence Read Archive (SRA) with Bioproject numbers: PRJNA1575904, PRJNA1575908, and PRJNA1575918. The ChIP-seq data (fastq files that were filtered and trimmed with Fastp (*53*)) are available at NCBI Sequence Read Archive (SRA) with Bioproject number: PRJNA1575917. The normalized read counts and transformed RNA-seq data and corresponding analysis notebooks are available at https://doi.org/10.5061/dryad.5qfttdzqp. The counts per million (CPM) normalized bedgraph files for relevant Gcn4 ChIP-seq data and corresponding analysis notebooks are also available at https://doi.org/10.5061/dryad.5qfttdzqp. Data and code for evolutionary analyses are available at https://github.com/mgarber21/PhyAlign332Y.git. And https://github.com/mgarber21/protein_motif_origin.git.

***Supplementary Materials.*** File that includes Figs. S1 to S18, Table S1 and Figs. M1 to M8.

***File S1.*** Visualizations of Gcn4-myc tagged and untagged sequence traces (2 replicates each) within the genomic regions centered (approximately) around genes associated with a Gcn4 bound peak. Plots are arranged by their calculated fold change (highest to lowest). Divergent genes associated with the peak are indicated at the top of each plot. The y-axis represents the trace’s score for each respective replicate, with the y-axis maximum set to a value slightly greater than the in-frame peak’s score. The file contains additional traces for peaks with fold change below 1.5 that were excluded from the 127 Gcn4 bound peaks.

***File S2.*** Oligonucleotides, plasmids, and strains used in this study.

