## Supplementary material for "A recently evolved peptide motif in the yeast Gcn4 transcriptional regulator adds a new function while preserving its ancestral role": File S1

Fold Change: 29.2 LYS22-ntar 368 Ca22chr2A C albicans SC5314:926947-938197

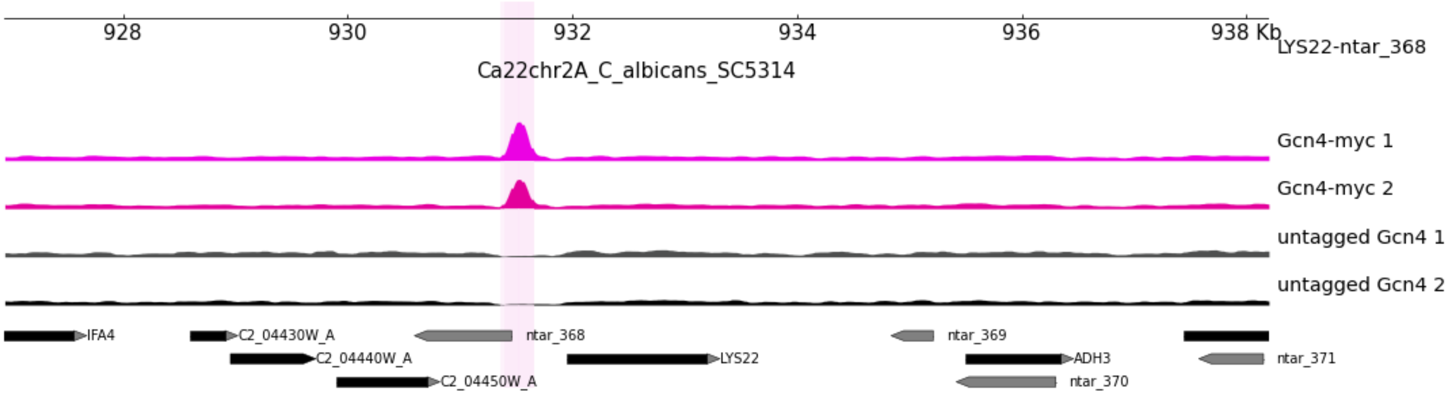


Fold Change: 25.6 ntar 1331 Ca22chrRA C albicans SC5314:1524364-1534982

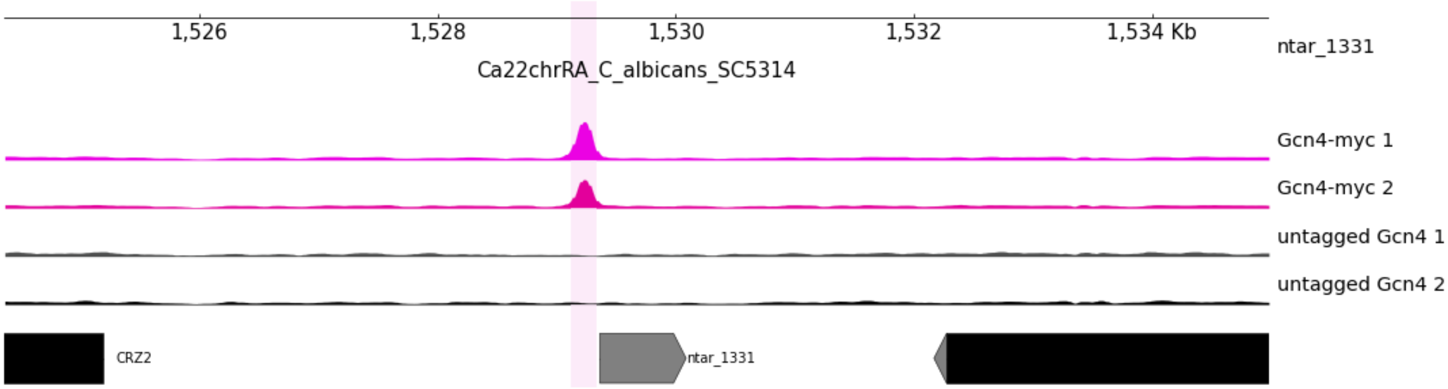


Fold Change: 16.2 PGA56-orf19.1105.3 Ca22chr5A C albicans SC5314:851564-861815

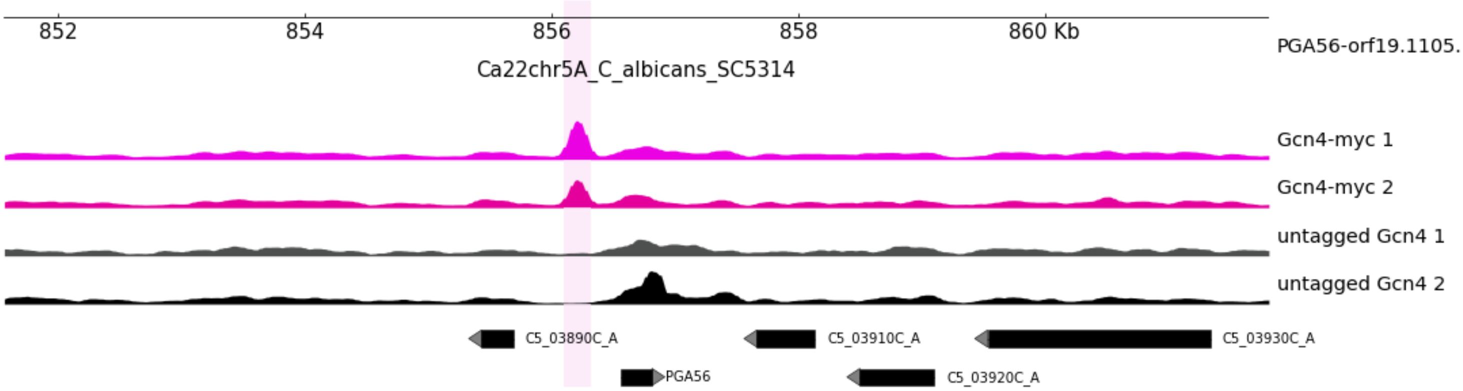


Fold Change: 13.5 orf19.4513 Ca22chr2A C albicans SC5314:915773-926960

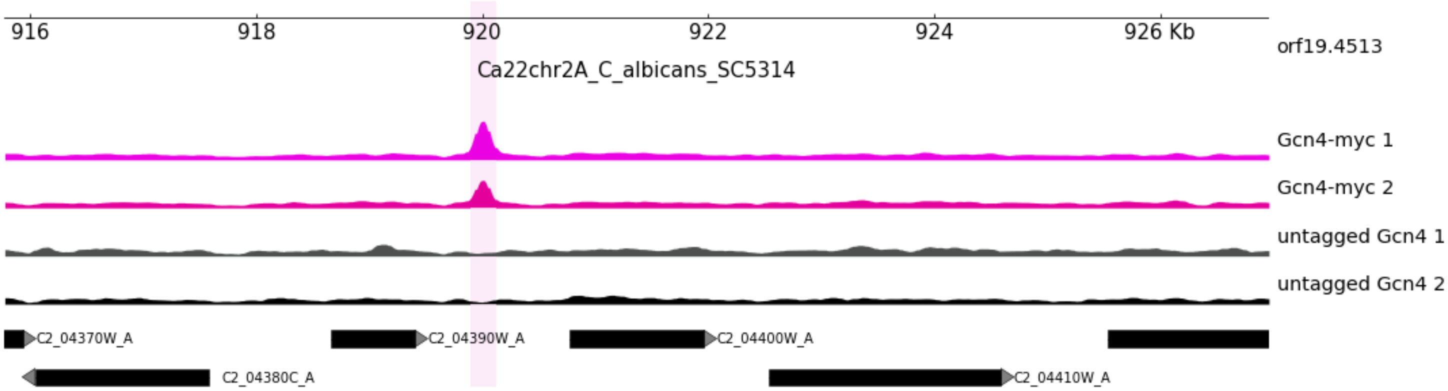

Fold Change: 12.7 orf19.7370-ntar 646 Ca22chr3A C albicans SC5314:1318692-1329684

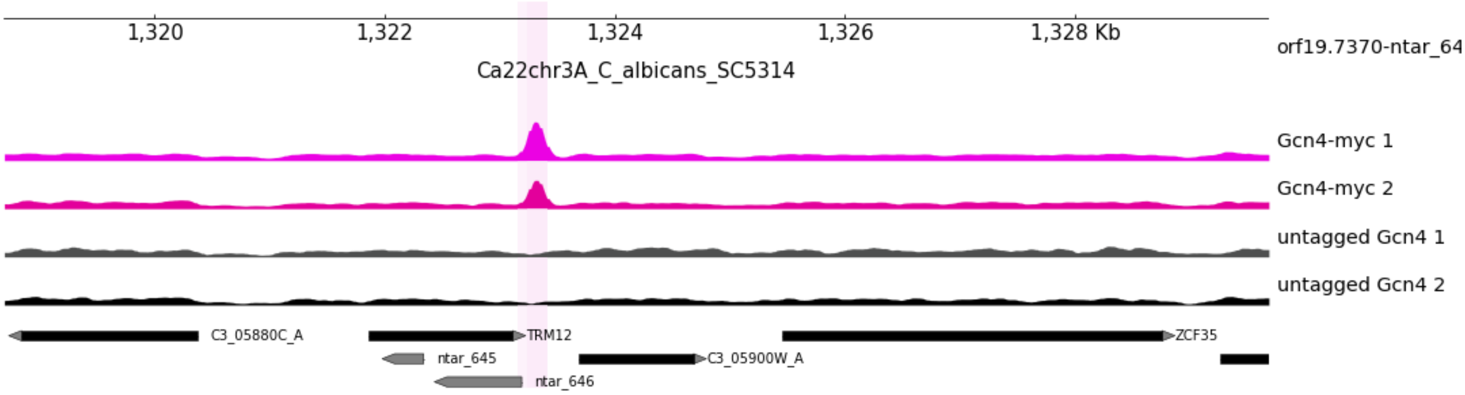


Fold Change: 11.7 LYS2-ntar 61 Ca22chr1A C albicans SC5314:583902-598113

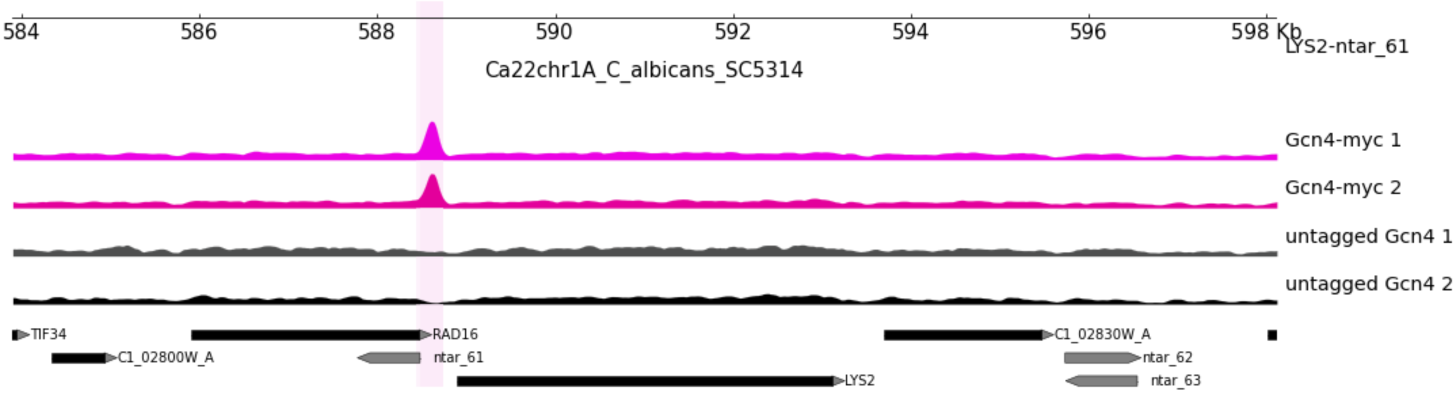


Fold Change: 11.2 ntar 507 Ca22chr2A C albicans SC5314:2101495-2111815

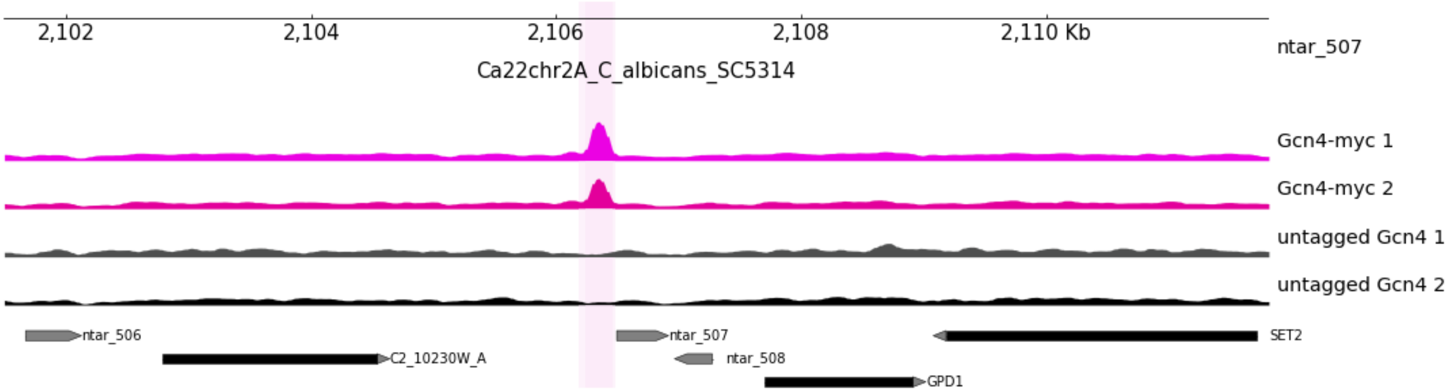


Fold Change: 11.1 GOR1 Ca22chr1A C albicans SC5314:615103-626128

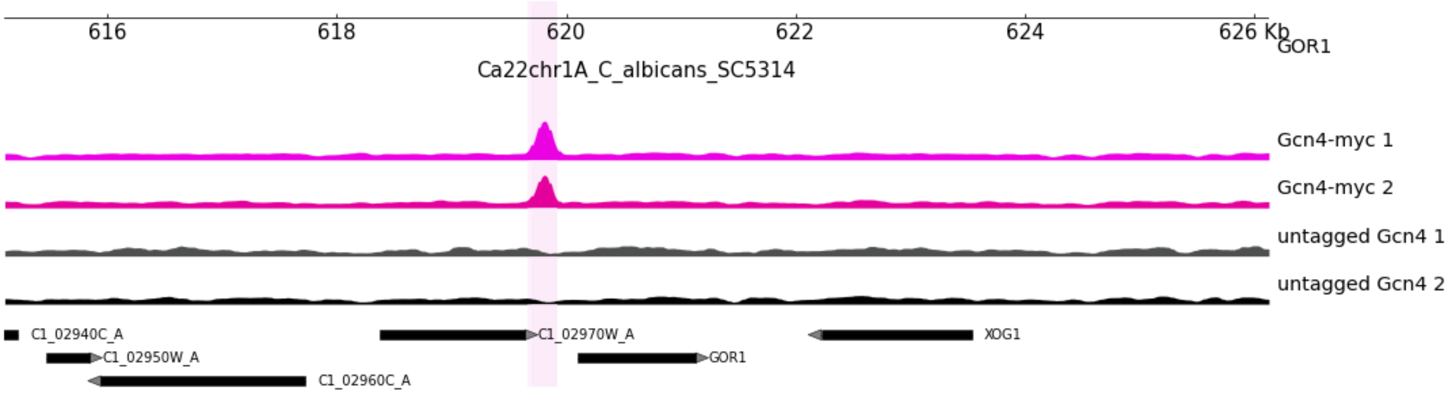

Fold Change: 11.1 orf19.7279.1 Ca22chrRA C albicans SC5314:1893484-1903744

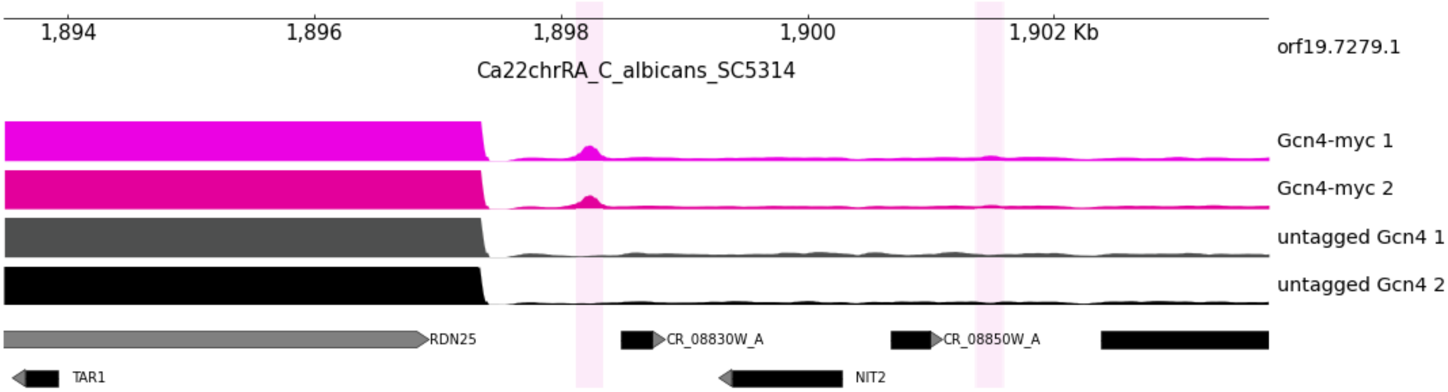


Fold Change: 10.3 ARG5,6 Ca22chr1A C albicans SC5314:2036215-2048785

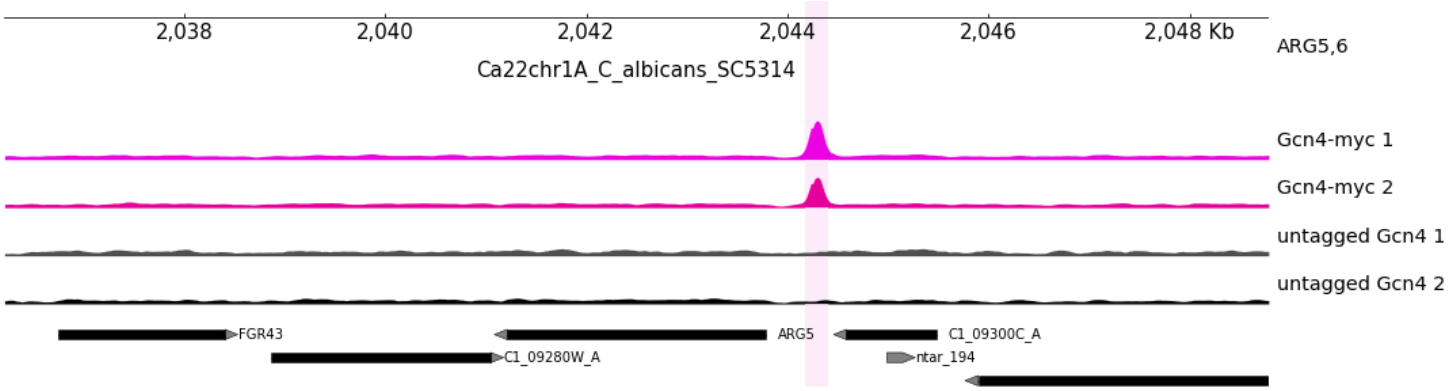


Fold Change: 9.9 LYS12 Ca22chrRA C albicans SC5314:327022-338149

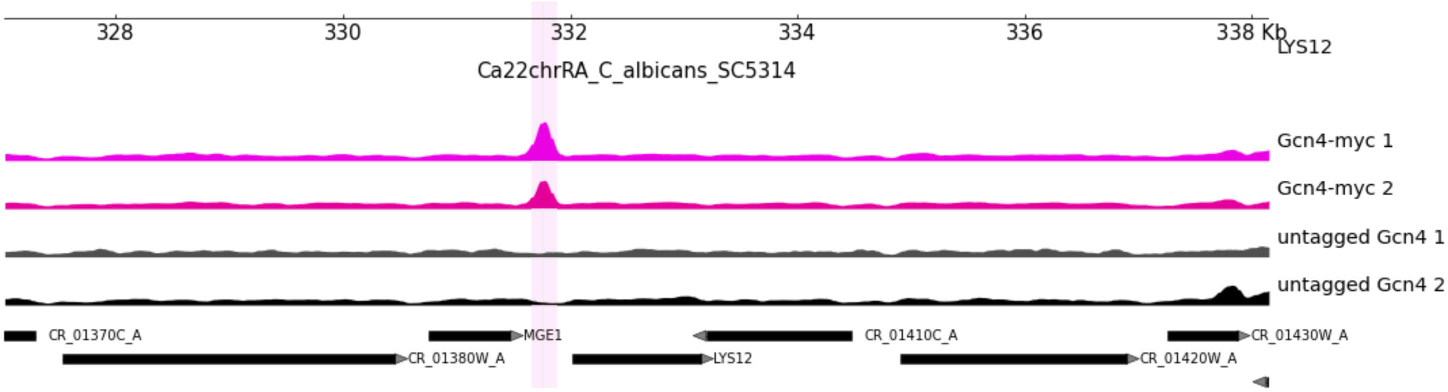


Fold Change: 9.0 FGR3-LYS4 Ca22chr4A C albicans SC5314:942592-954112

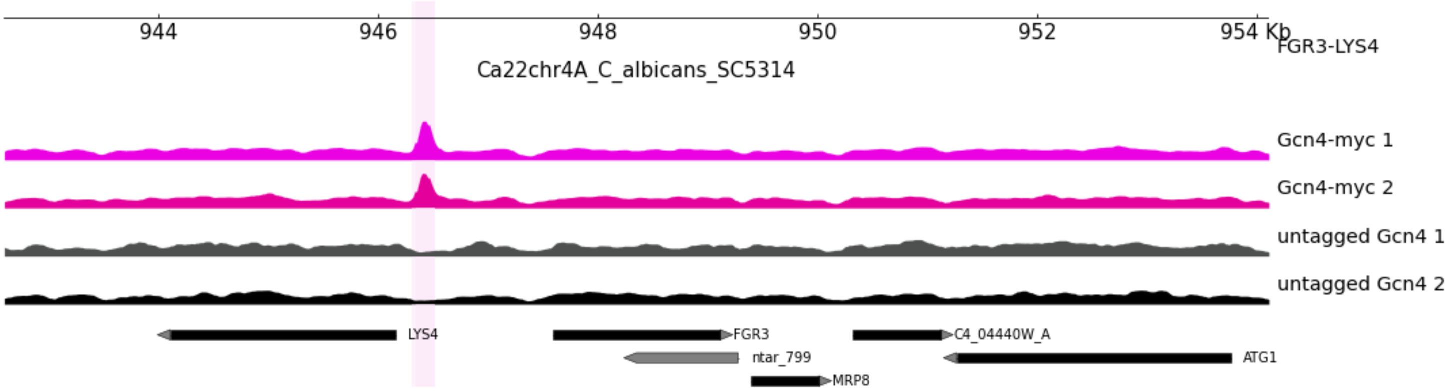

Fold Change: 8.7 ntar 100-RPM2 Ca22chr1A C albicans SC5314:1023274-1037458

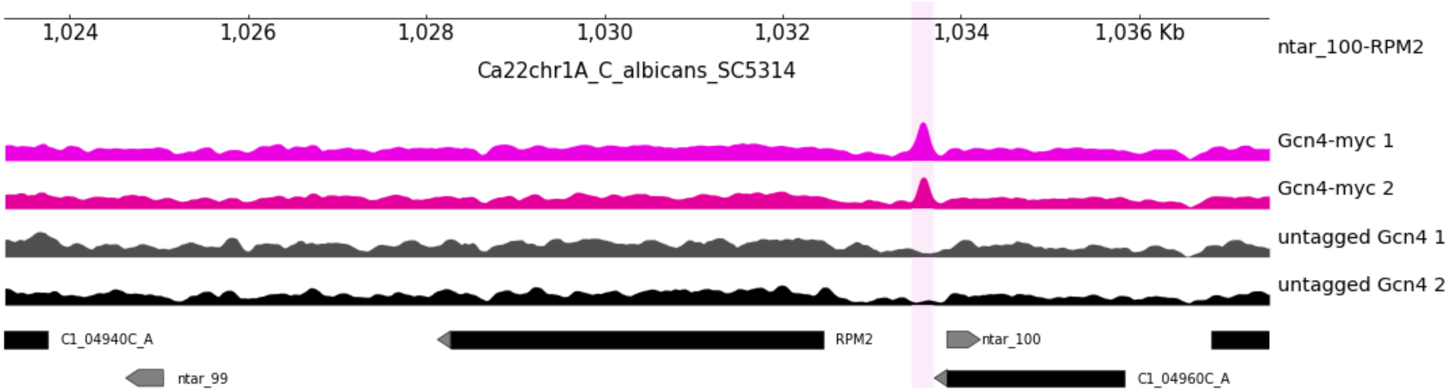


Fold Change: 8.1 ACS2 Ca22chr1A C albicans SC5314:881013-893039

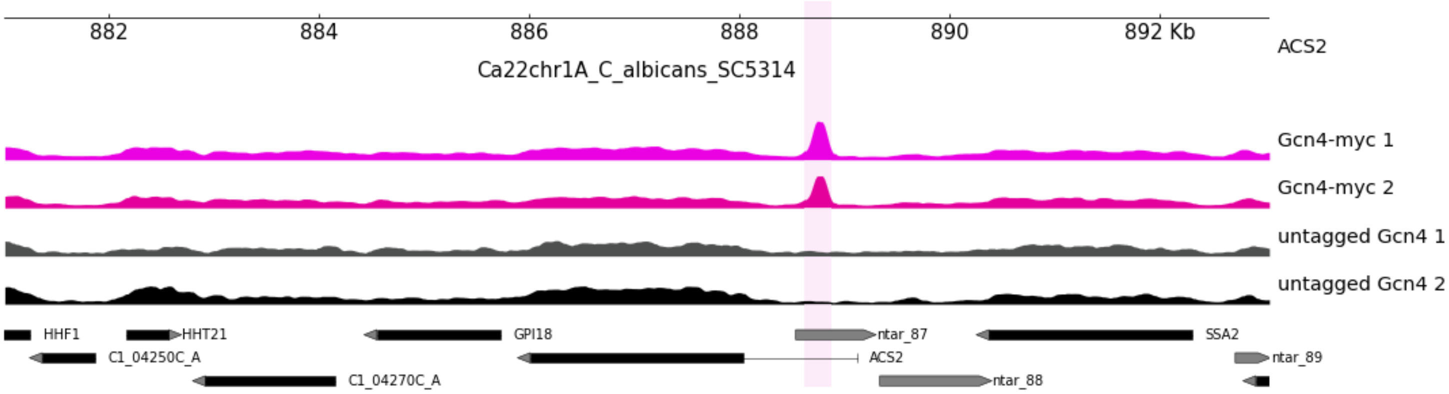


Fold Change: 7.9 ntar 1189-orf19.2529.1 Ca22chrRA C albicans SC5314:333125-343310

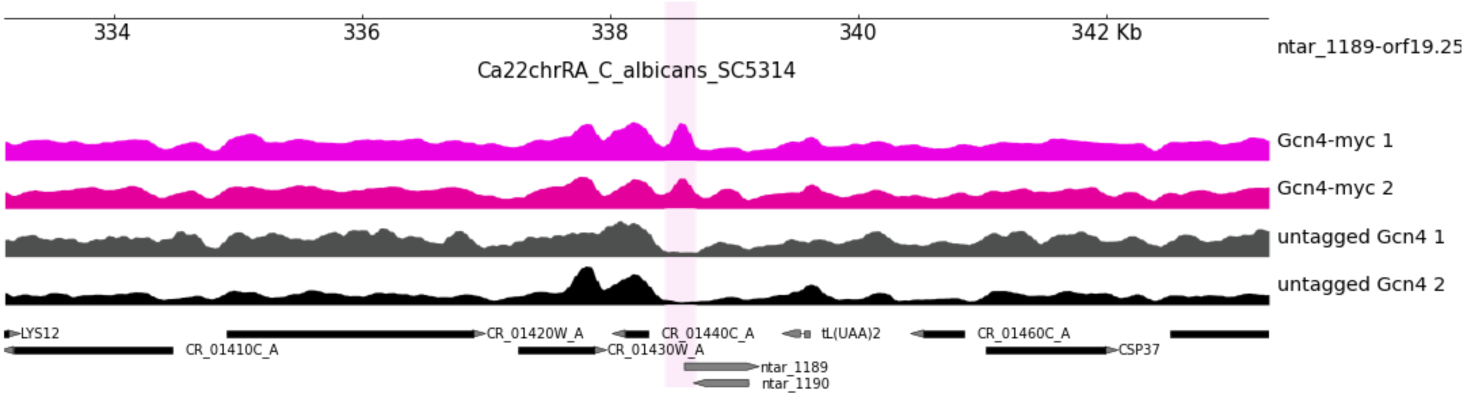


Fold Change: 7.6 MET2-ntar 1202 Ca22chrRA C albicans SC5314:470602-481828

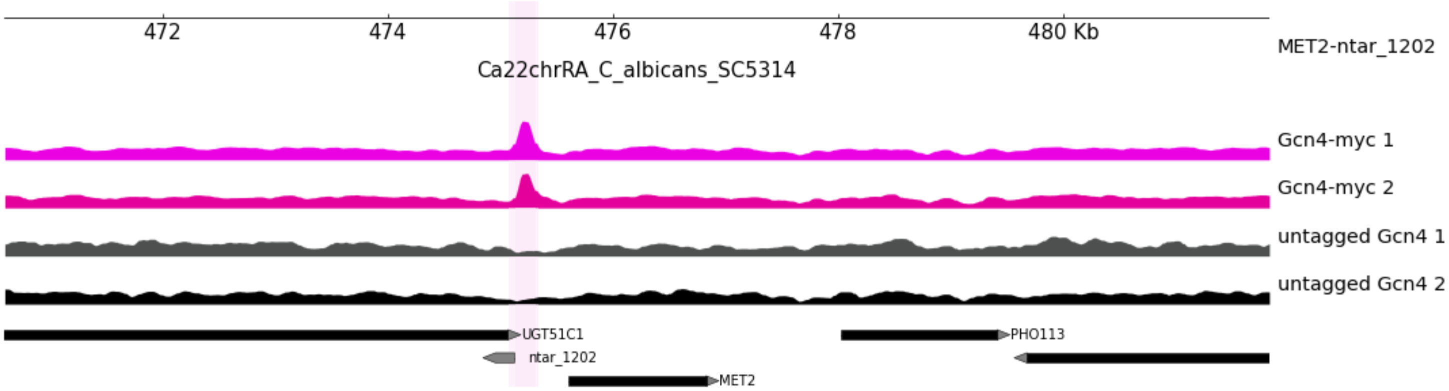

Fold Change: 7.4 ntar 814-GAP5 Ca22chr4A C albicans SC5314:1179113-1190966

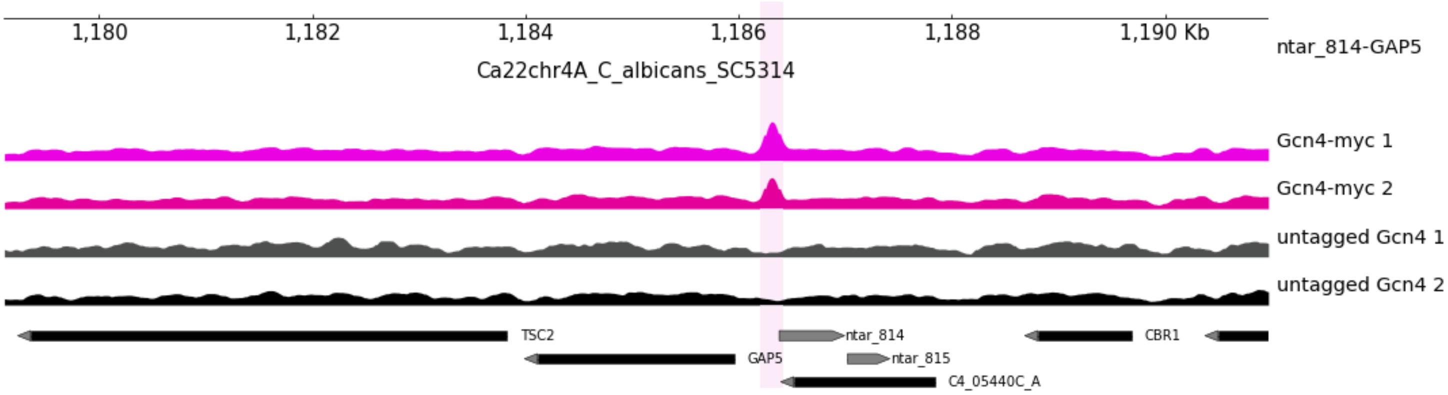


Fold Change: 6.7 MET28 Ca22chr7A C albicans SC5314:130510-141028

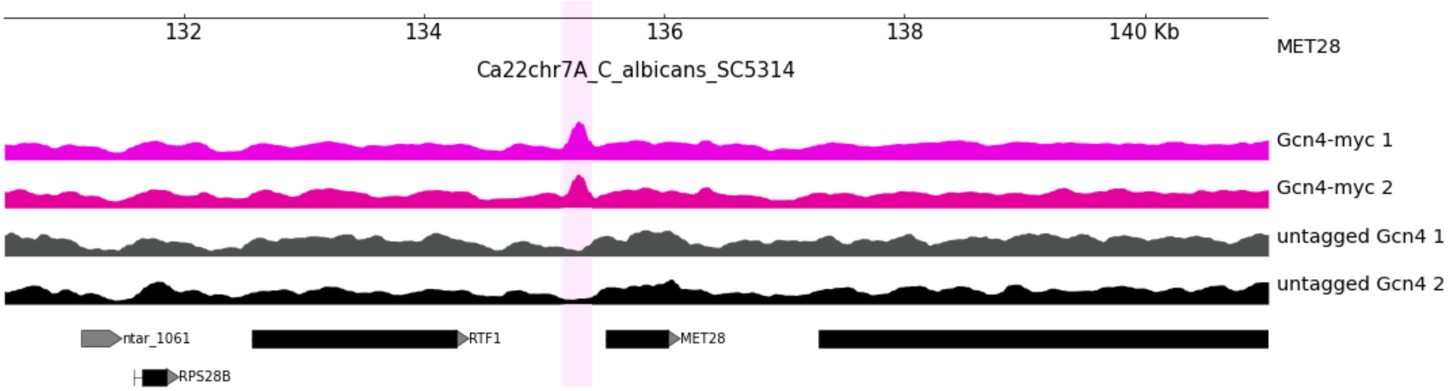


Fold Change: 6.6 ASN1 Ca22chr2A C albicans SC5314:1846752-1858470

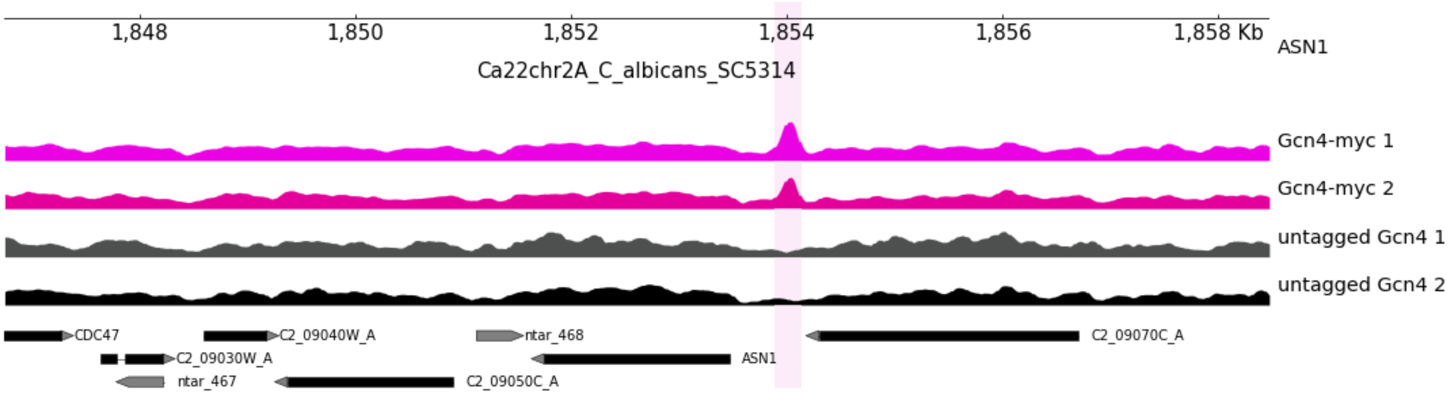


Fold Change: 6.6 ntar 42 Ca22chr1A C albicans SC5314:441653-452250

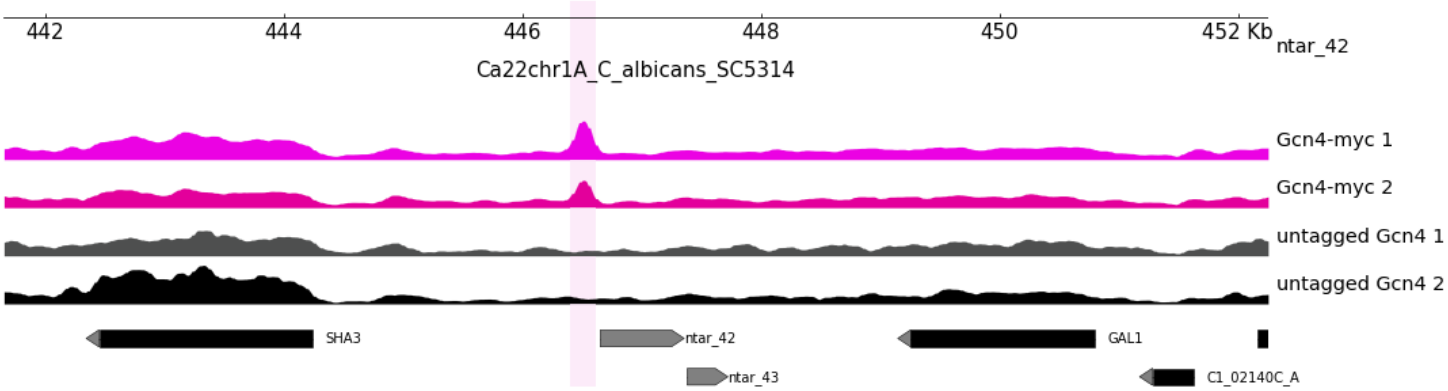

Fold Change: 6.5 ntar 788-PYC2 Ca22chr4A C albicans SC5314:832704-846234

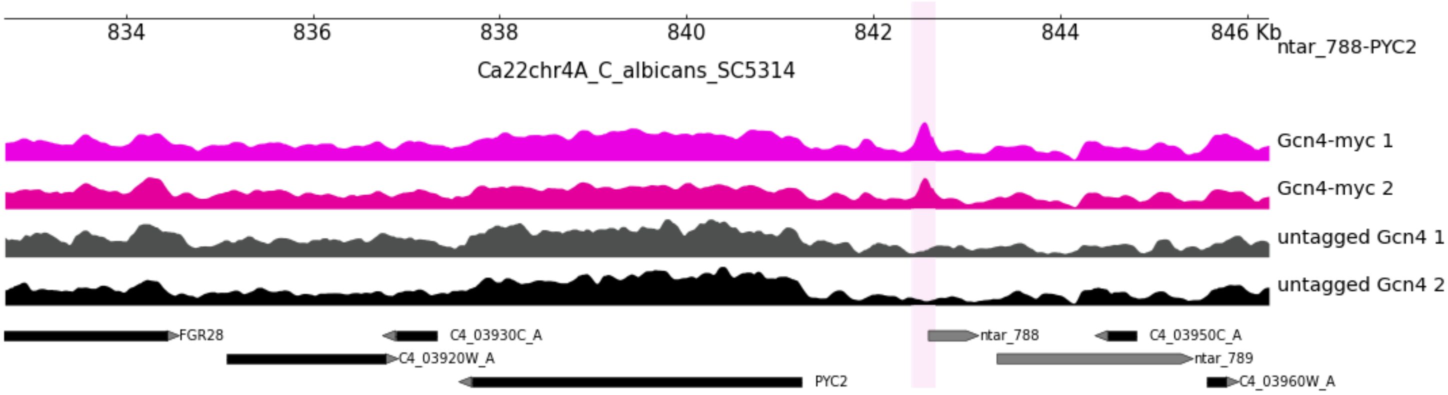


Fold Change: 6.3 ATF1 Ca22chr3A C albicans SC5314:896780-908255

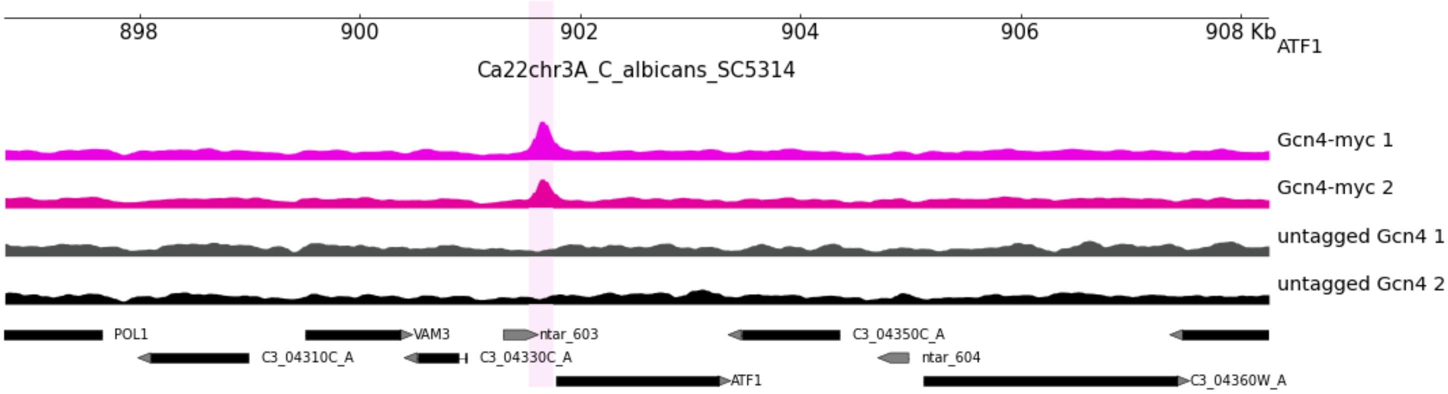


Fold Change: 6.2 ACO2 Ca22chrRA C albicans SC5314:1220931-1233303

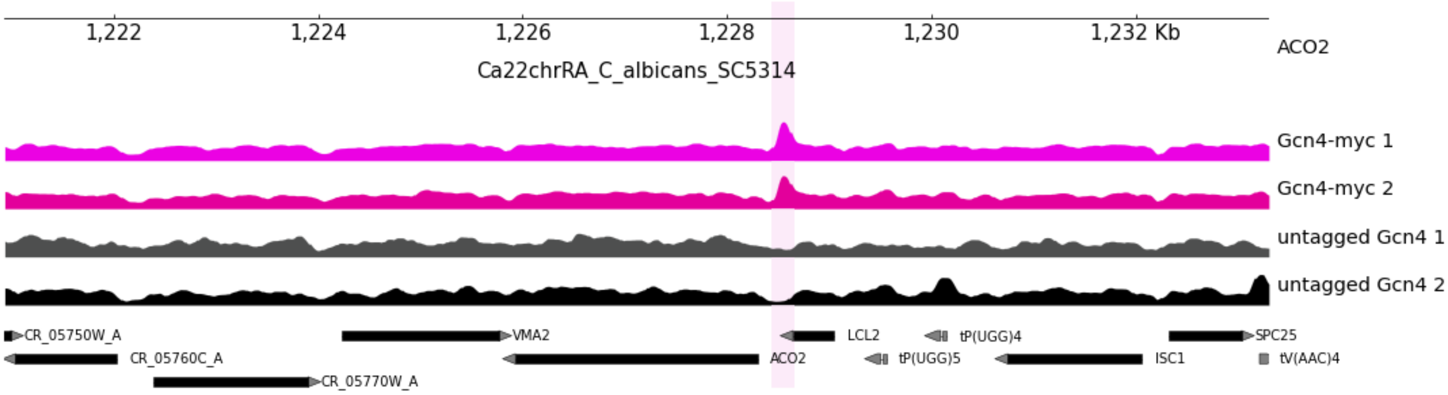


Fold Change: 6.2 LYS9 Ca22chr3A C albicans SC5314:1499006-1510337

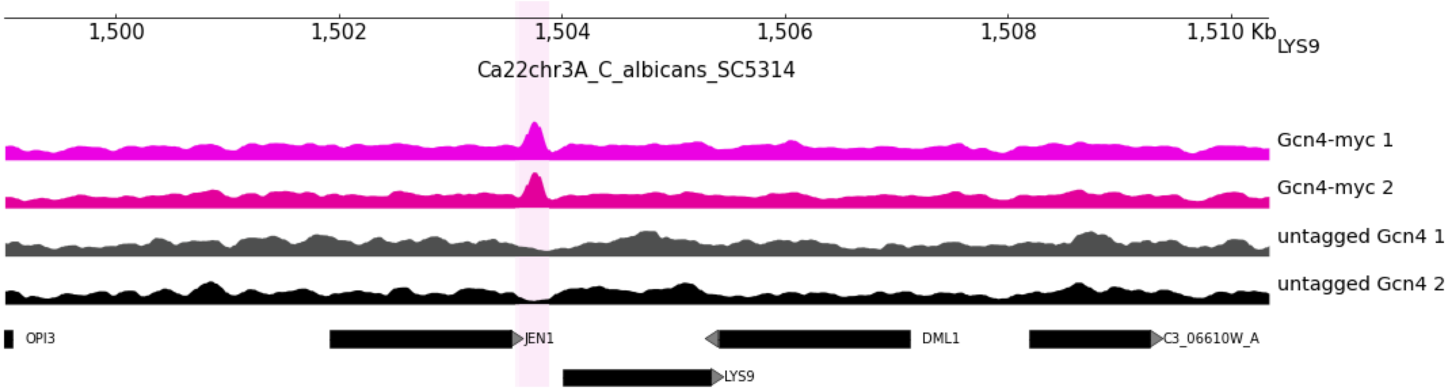

Fold Change: 5.9 orf19.1440.2 Ca22chr4A C albicans SC5314:685182-695361

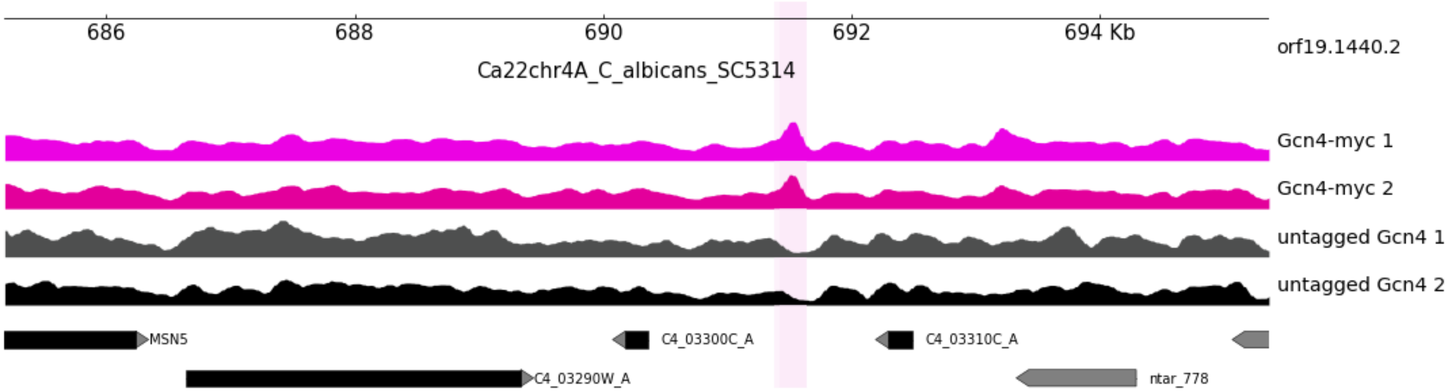


Fold Change: 5.9 ARO3-ntar 322 Ca22chr2A C albicans SC5314:387597-397651

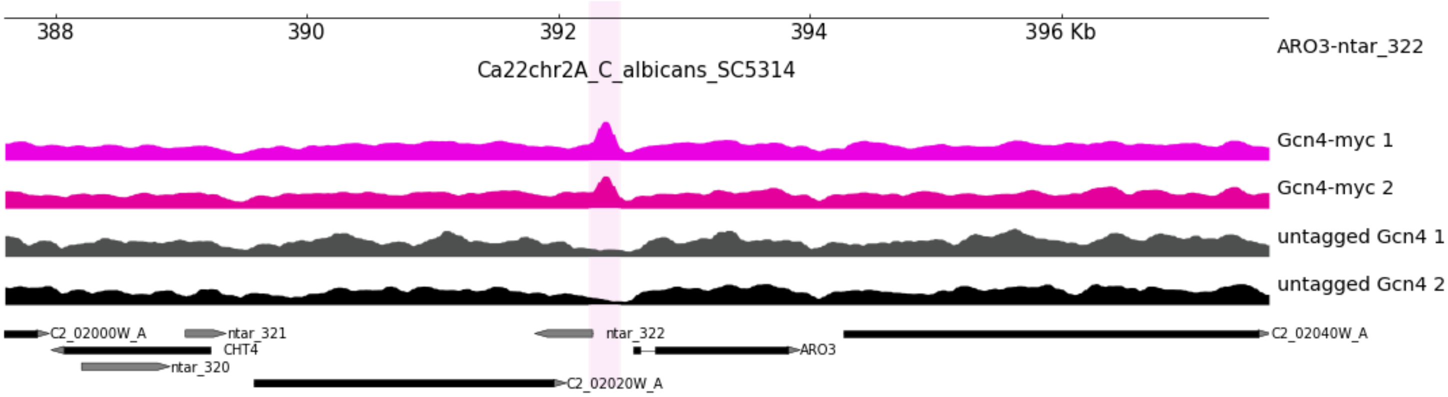


Fold Change: 5.9 orf19.2607-HDA1 Ca22chrRA C albicans SC5314:447957-458877

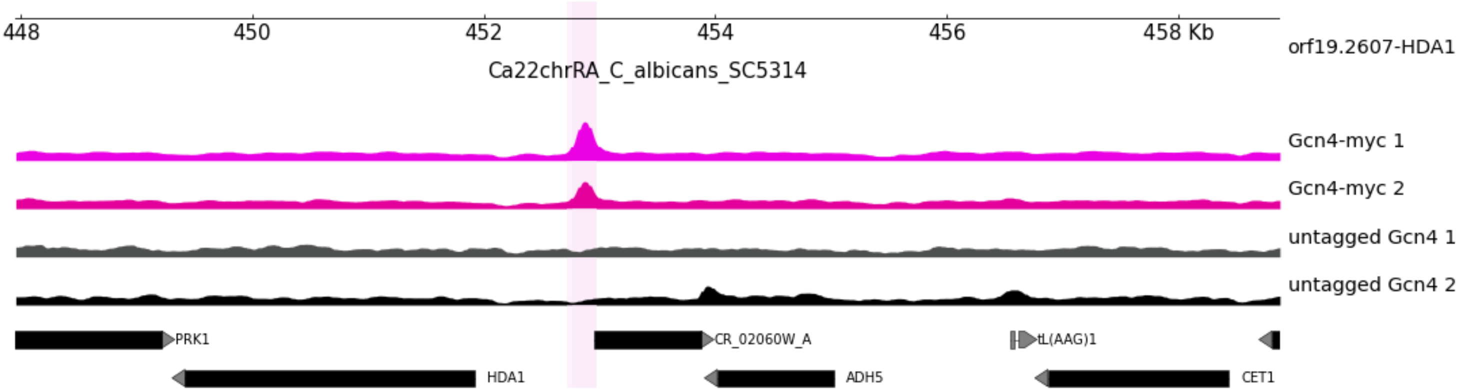


Fold Change: 5.9 CPA1 Ca22chr4A C albicans SC5314:315146-326435

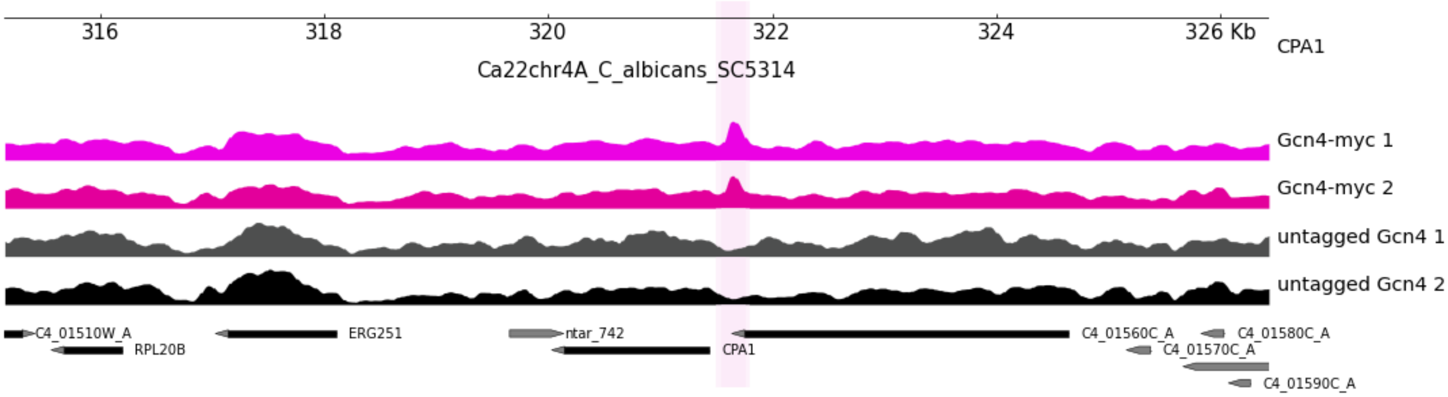

Fold Change: 5.8 THR4-PTH1 Ca22chr5A C albicans SC5314:498291-509820

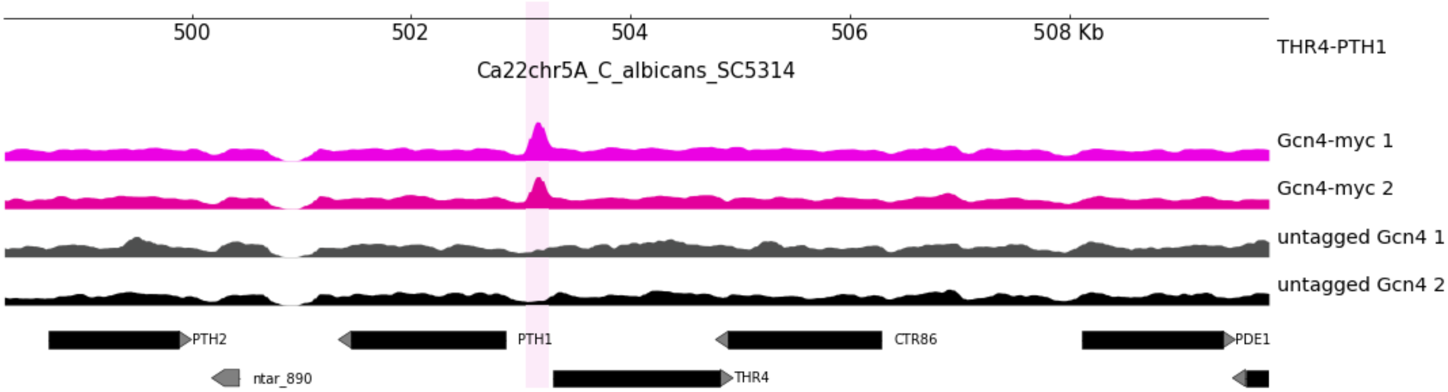


Fold Change: 5.7 PCL5 Ca22chr5A C albicans SC5314:1134258-1145169

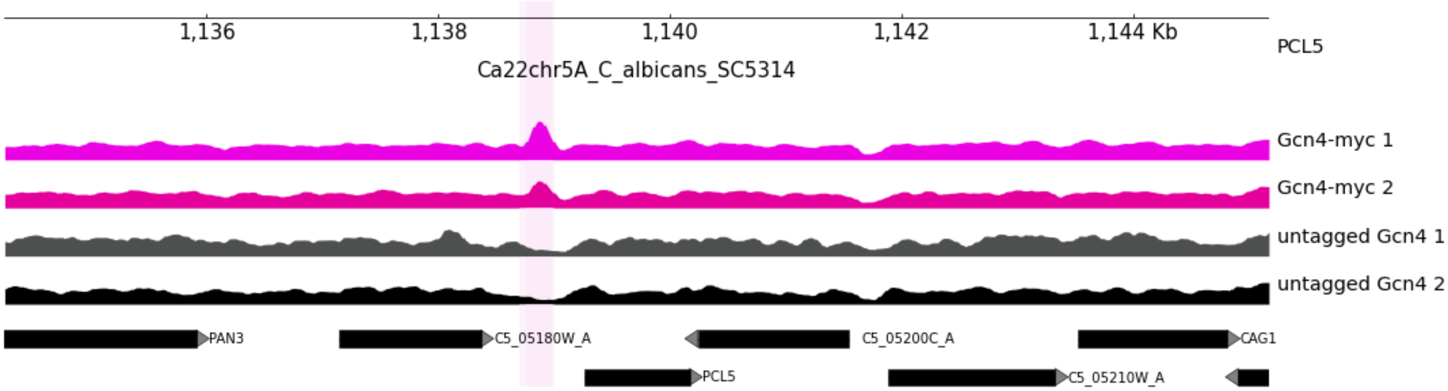


Fold Change: 5.7 orf19.3432 Ca22chr6A C albicans SC5314:301695-313332

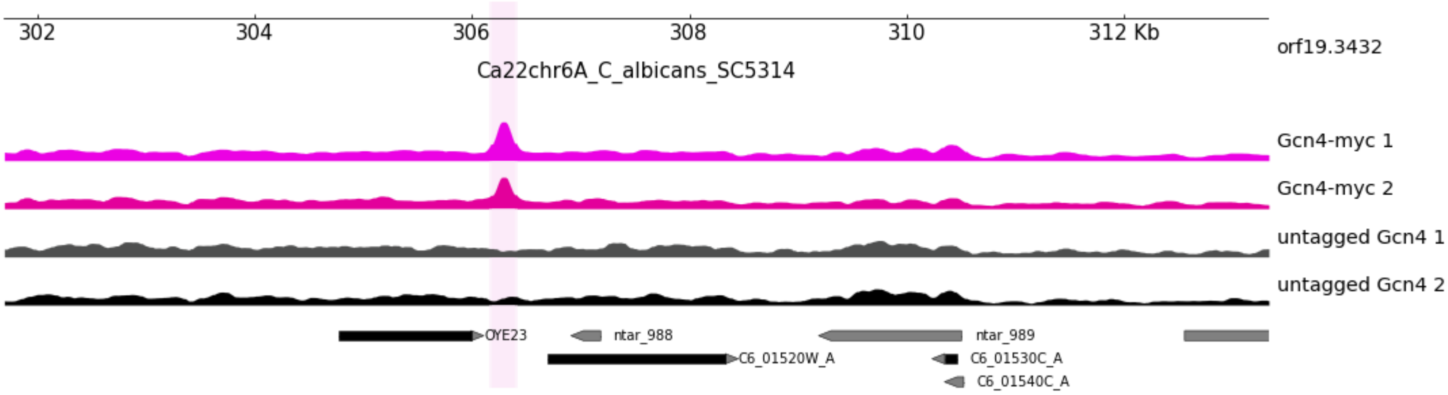


Fold Change: 5.7 LYS1 Ca22chr4A C albicans SC5314:1153925-1165070

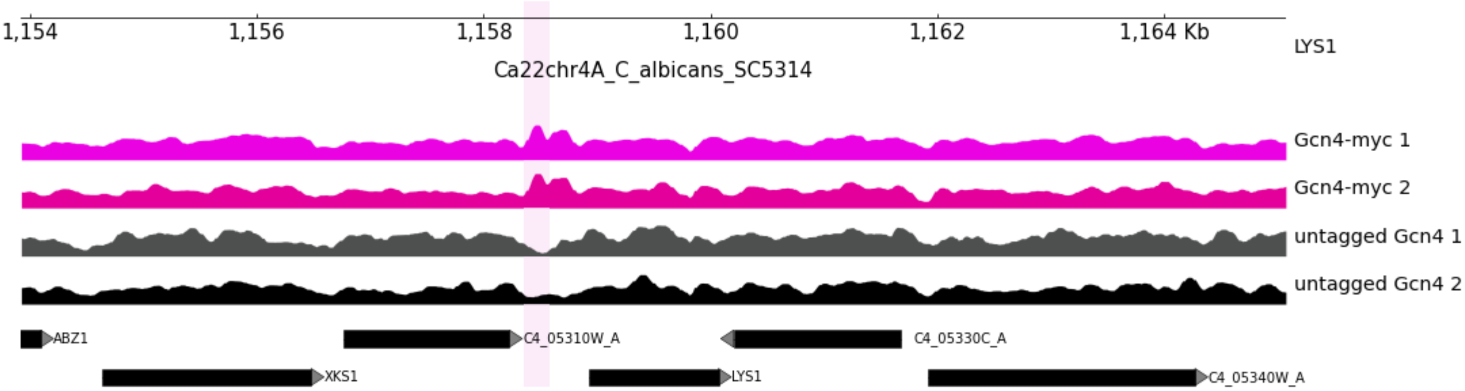

Fold Change: 5.5 RGS2 Ca22chrRA C albicans SC5314:1404038-1415333

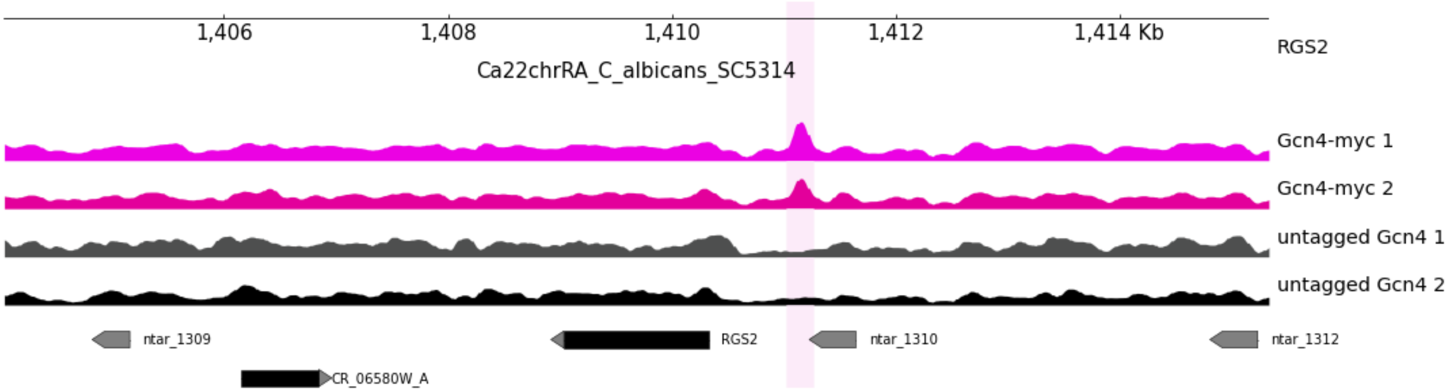


Fold Change: 5.2 ntar 403 Ca22chr2A C albicans SC5314:1328586-1338920

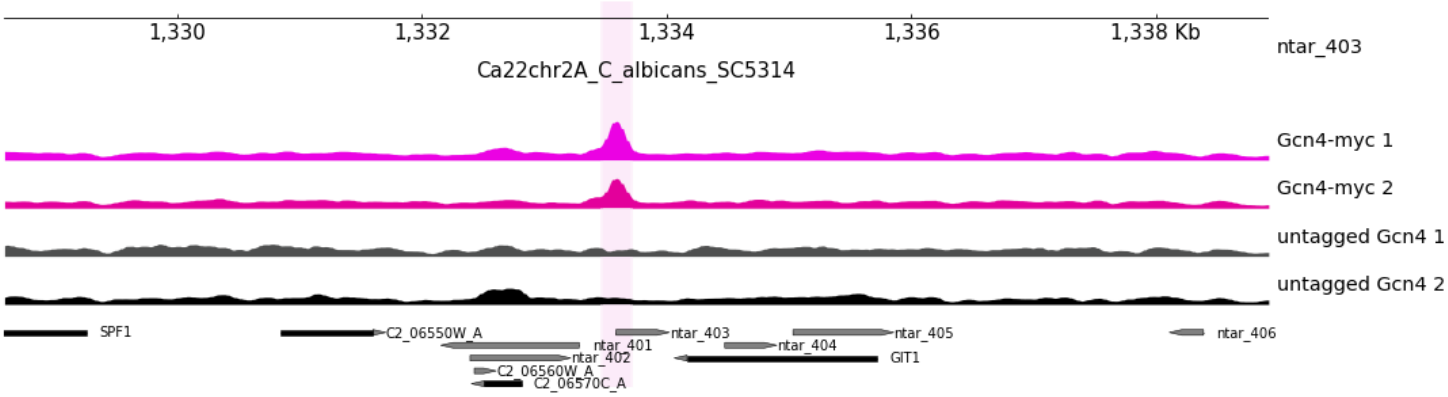


Fold Change: 5.2 ntar 647 Ca22chr3A C albicans SC5314:1328213-1338511

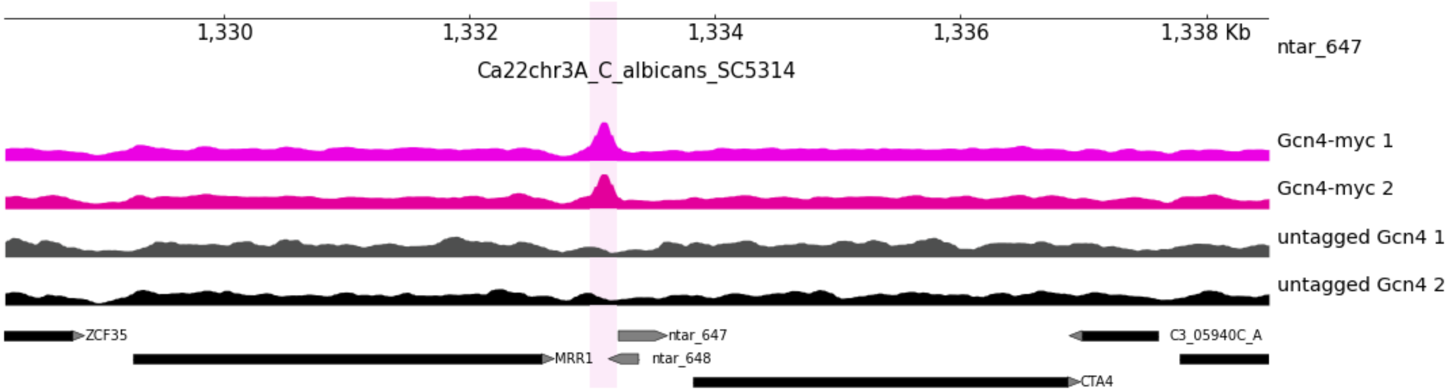


Fold Change: 5.2 orf19.334-ntar 583 Ca22chr3A C albicans SC5314:703493-714062

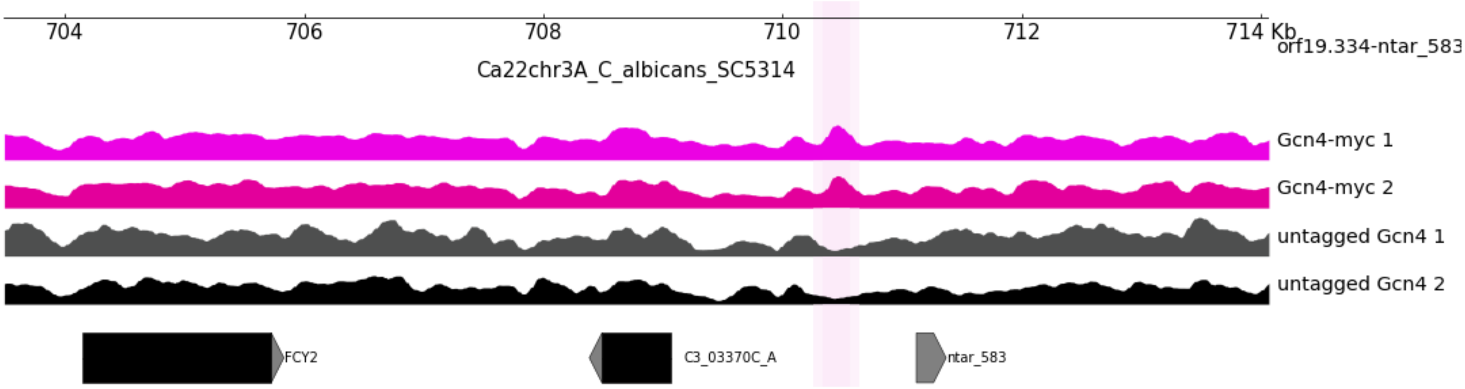

Fold Change: 5.1 AGC1 Ca22chr1A C albicans SC5314:2914988-2927180

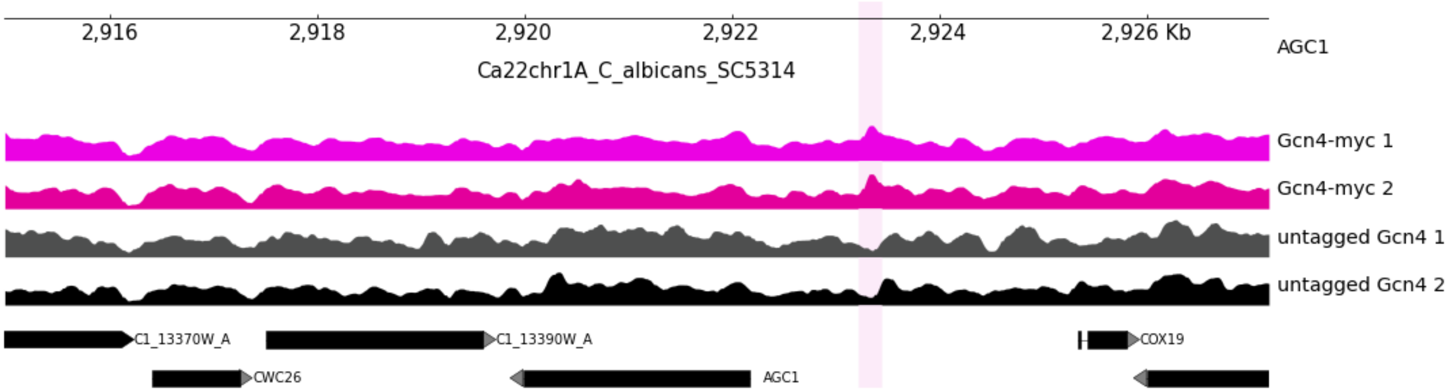


Fold Change: 5.1 HIS7 Ca22chr7A C albicans SC5314:822991-834871

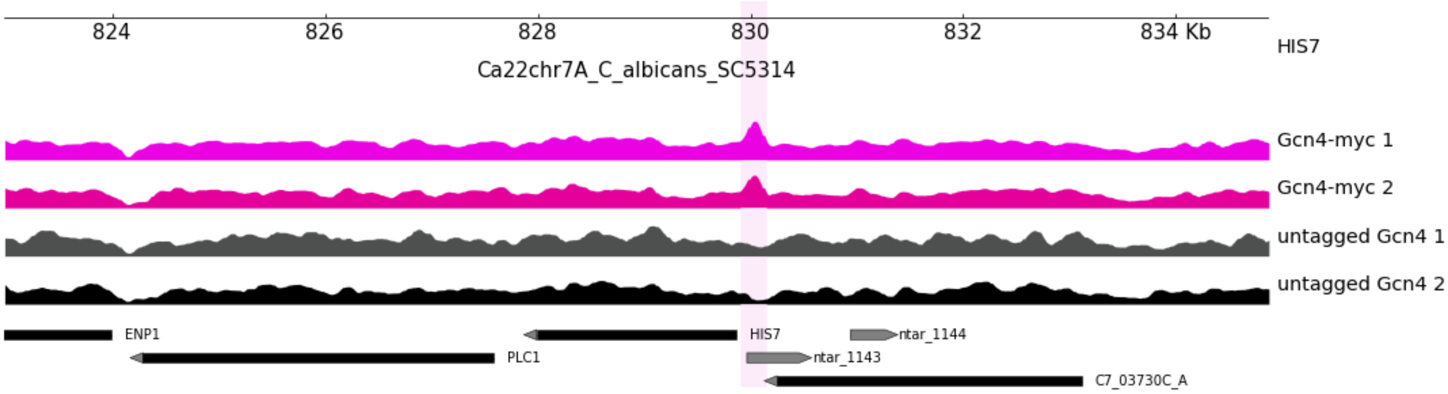


Fold Change: 5.1 HOM3 Ca22chr4A C albicans SC5314:1205137-1216768

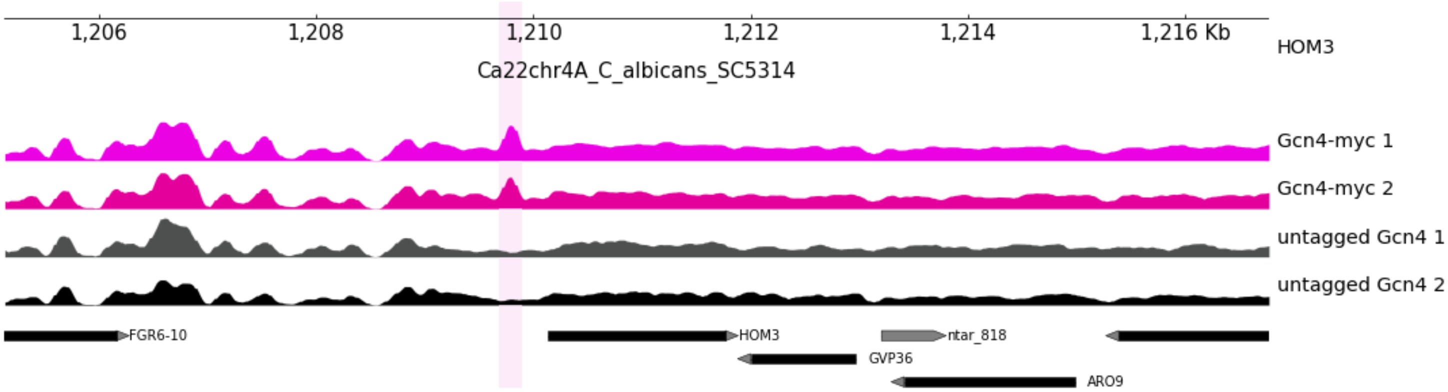


Fold Change: 4.8 STF2-SOD6 Ca22chr2A C albicans SC5314:28340-38606

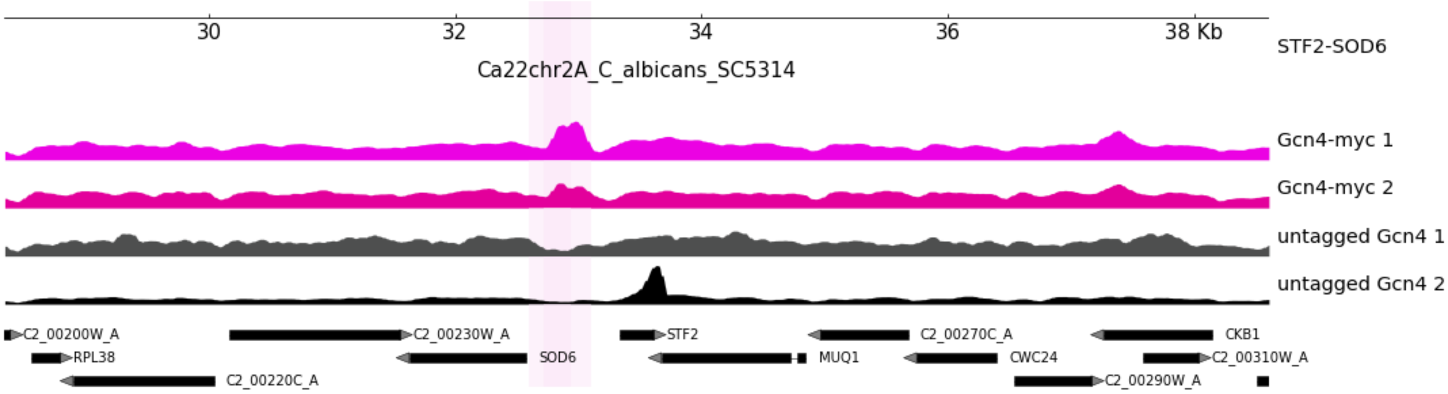

Fold Change: 4.8 orf19.3114-orf19.3115 Ca22chr4A C albicans SC5314:1538701-1549444

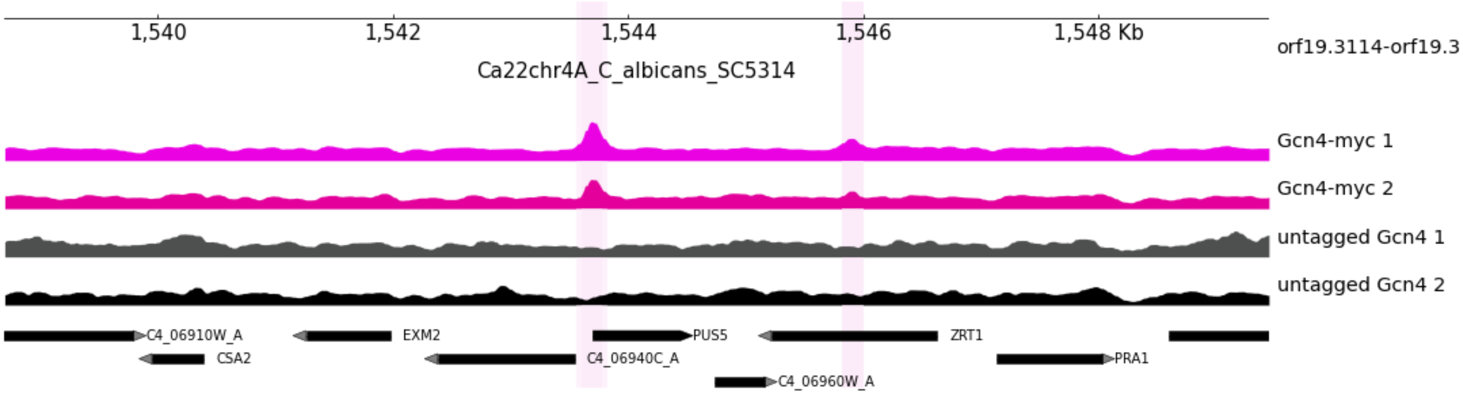


Fold Change: 4.8 LEU4-orf19.6090 Ca22chr1A C albicans SC5314:24804-36540

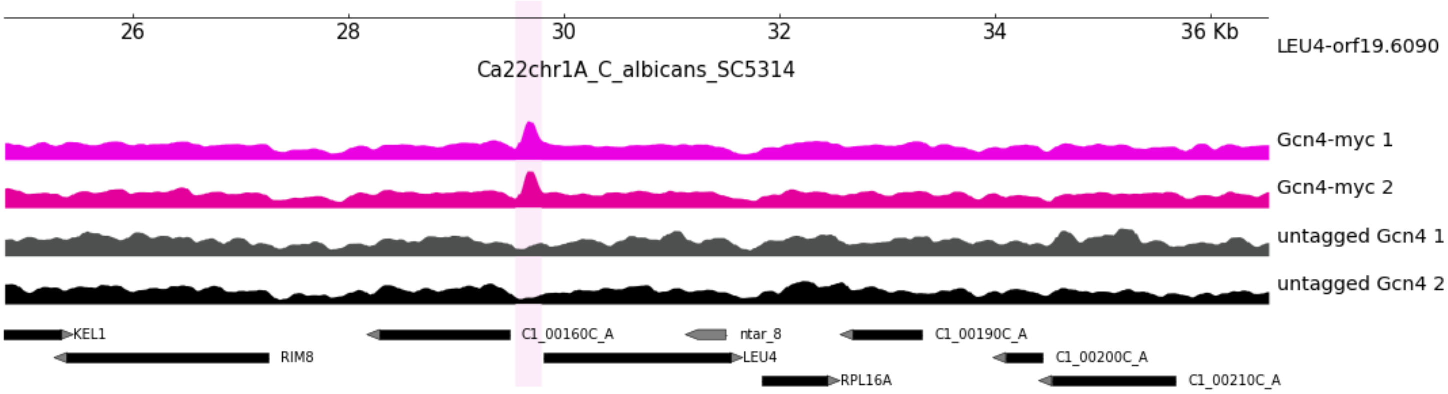


Fold Change: 4.7 orf19.5293 Ca22chr4A C albicans SC5314:883267-894787

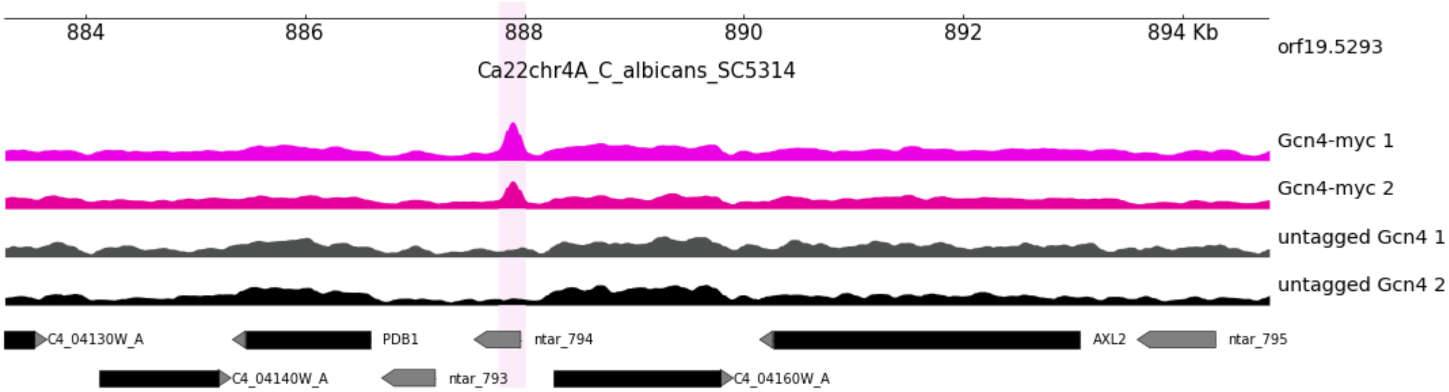


Fold Change: 4.6 DLD2 Ca22chr3A C albicans SC5314:1686219-1697817

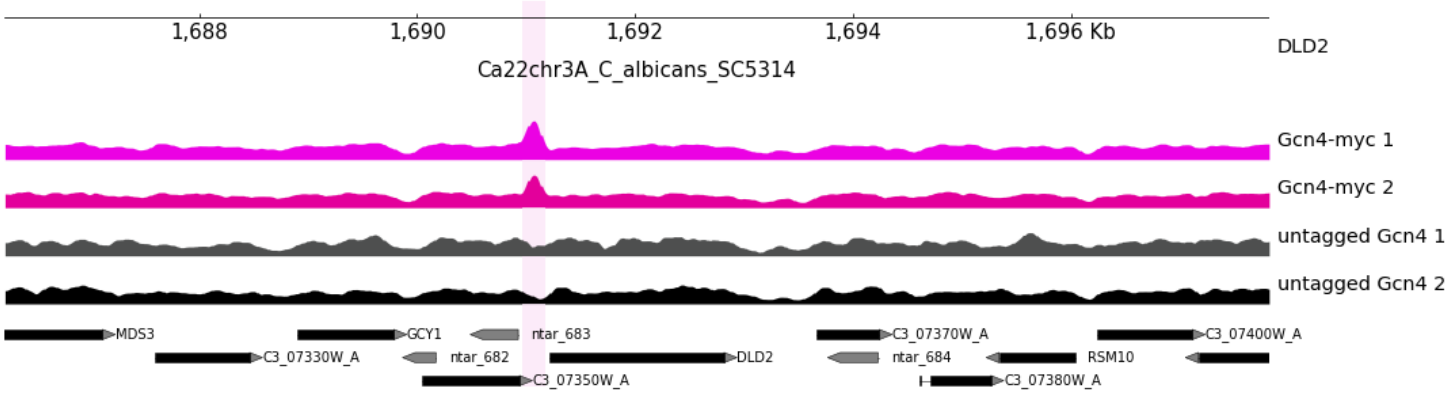

Fold Change: 4.5 EFG1 Ca22chrRA C albicans SC5314:1718489-1730146

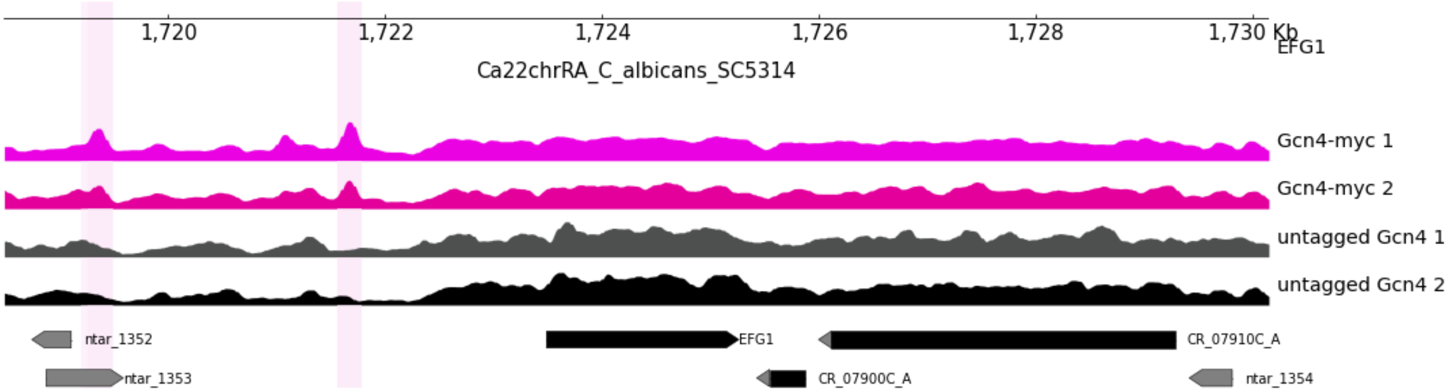


Fold Change: 4.4 ARG2 Ca22chr1A C albicans SC5314:1046997-1058736

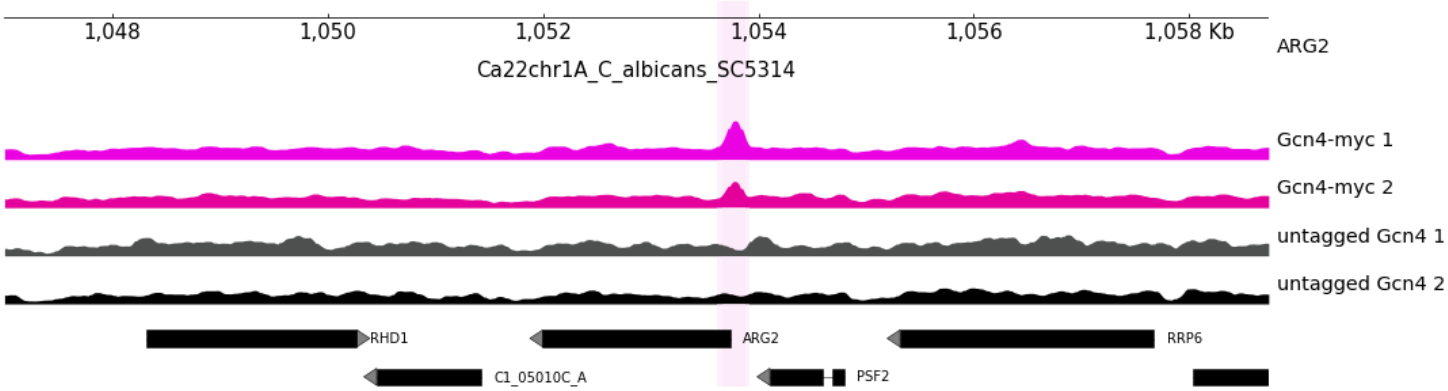


Fold Change: 4.3 CAP1-orf19.1624 Ca22chr3A C albicans SC5314:473901-485397

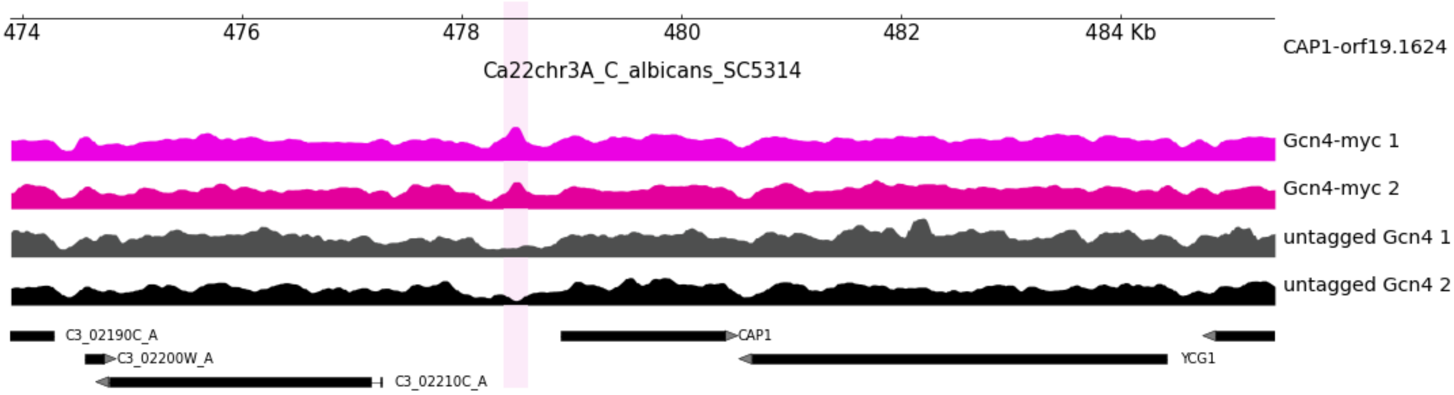


Fold Change: 4.2 ntar 170-BUL1 Ca22chr1A C albicans SC5314:1775651-1787873

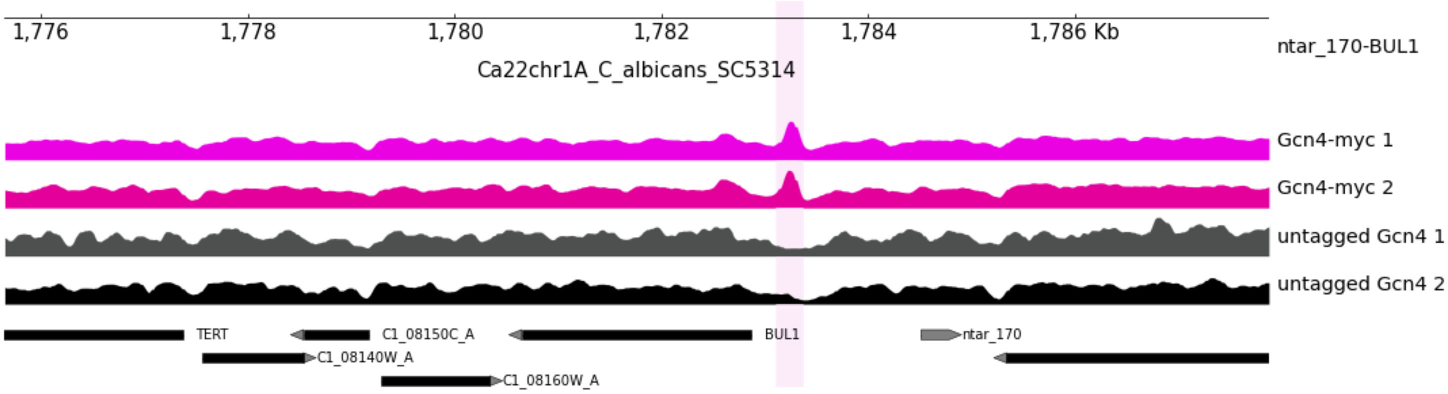

Fold Change: 4.2 orf19.2308-ntar 229 Ca22chr1A C albicans SC5314:2436889-2447971

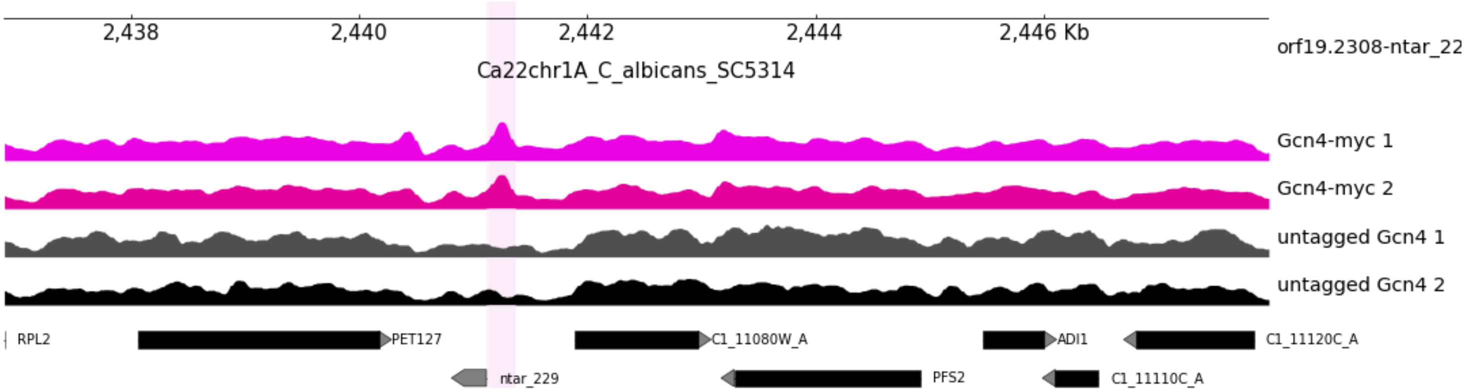


Fold Change: 4.1 orf19.1722 Ca22chr3A C albicans SC5314:270345-280758

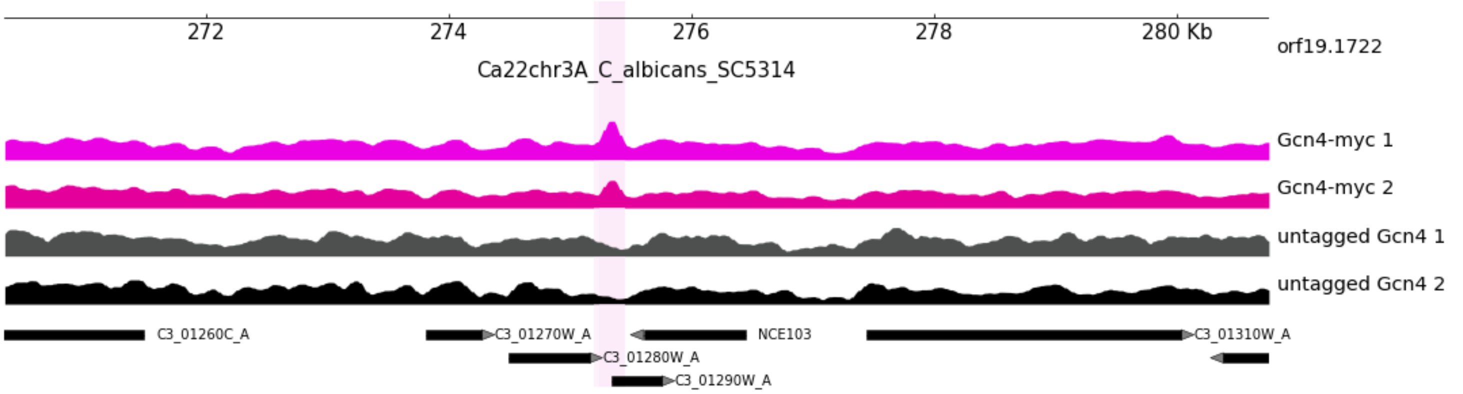


Fold Change: 4.1 orf19.6259-GLT1 Ca22chr1A C albicans SC5314:1390031-1401152

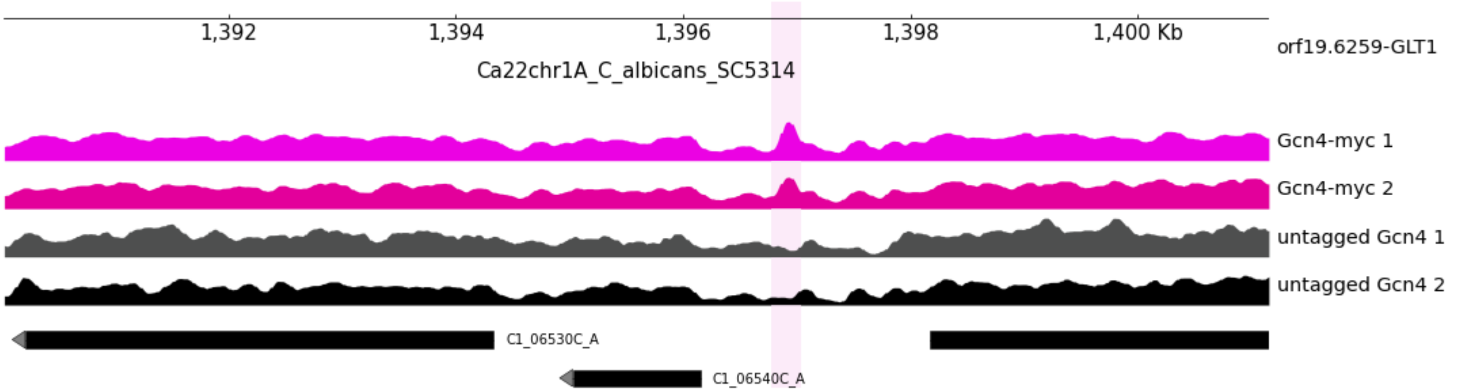


Fold Change: 4.1 CR 05600C A-ntar 1289 Ca22chrRA C albicans SC5314:1185939-1196036

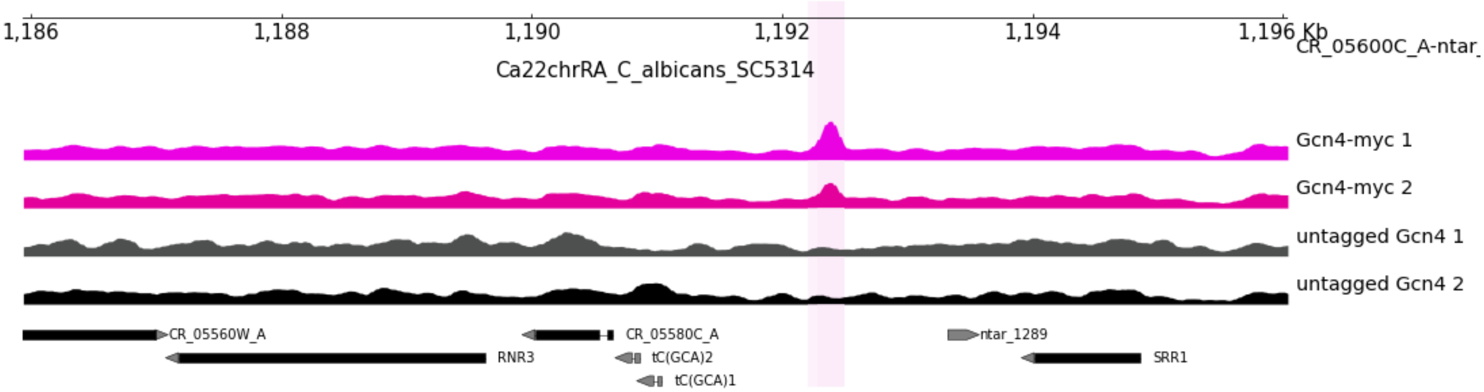

Fold Change: 3.9 orf19.1189 Ca22chr6A C albicans SC5314:34723-46774

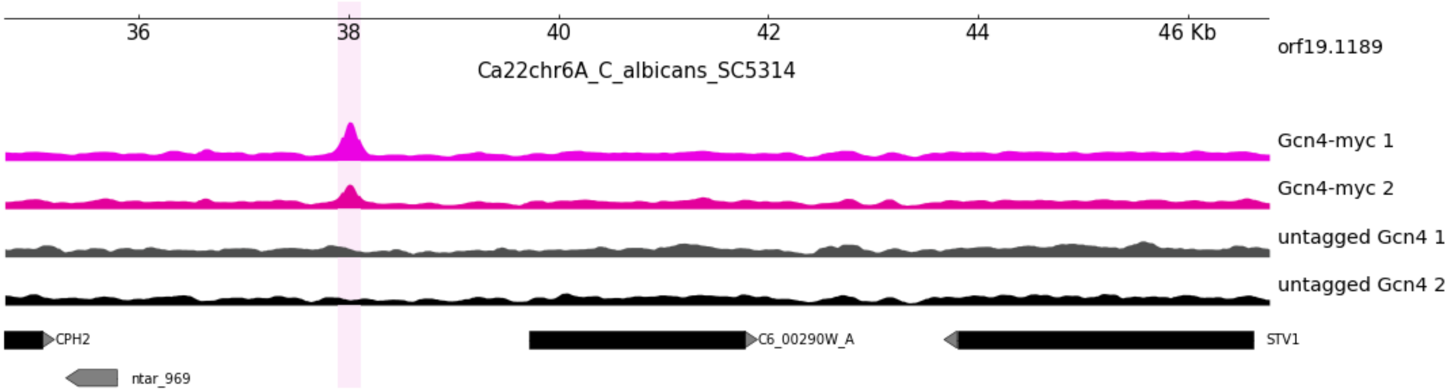


Fold Change: 3.9 orf19.2284-DQD1 Ca22chr2A C albicans SC5314:1476388-1487404

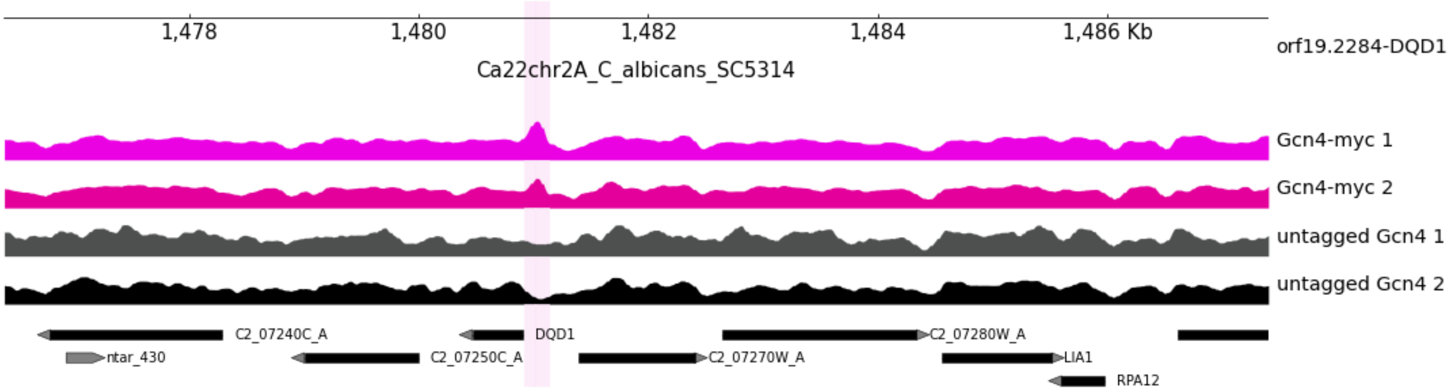


Fold Change: 3.9 QDR1 Ca22chrRA C albicans SC5314:936152-947678

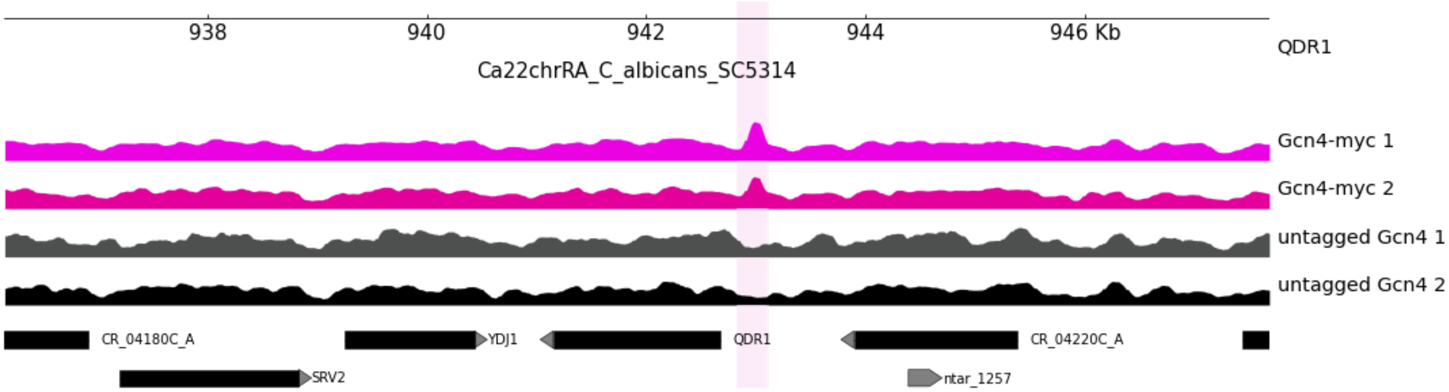


Fold Change: 3.8 orf19.1611 Ca22chr3A C albicans SC5314:504672-515601

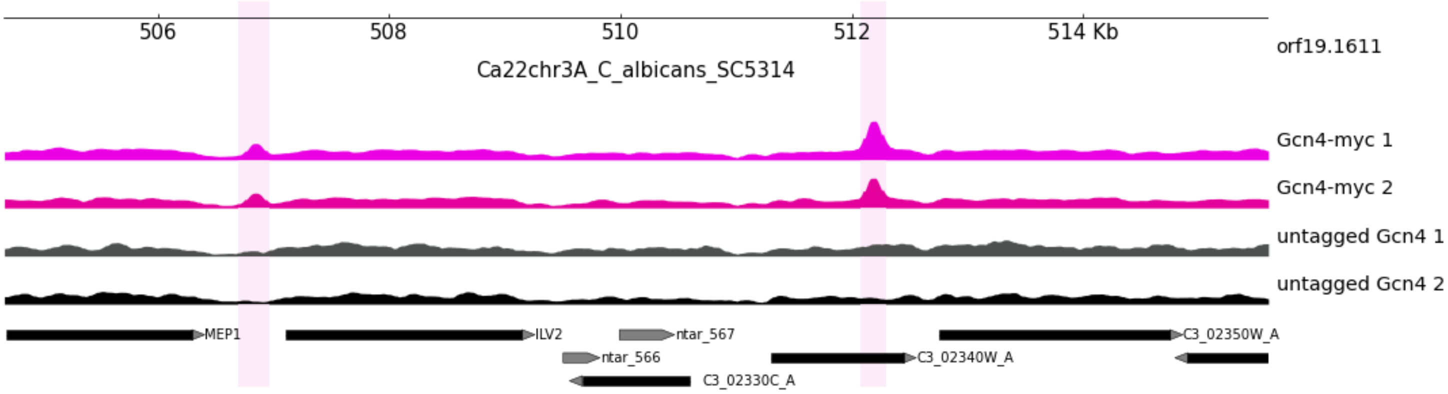

Fold Change: 3.7 ILV2 Ca22chr3A C albicans SC5314:502101-514149

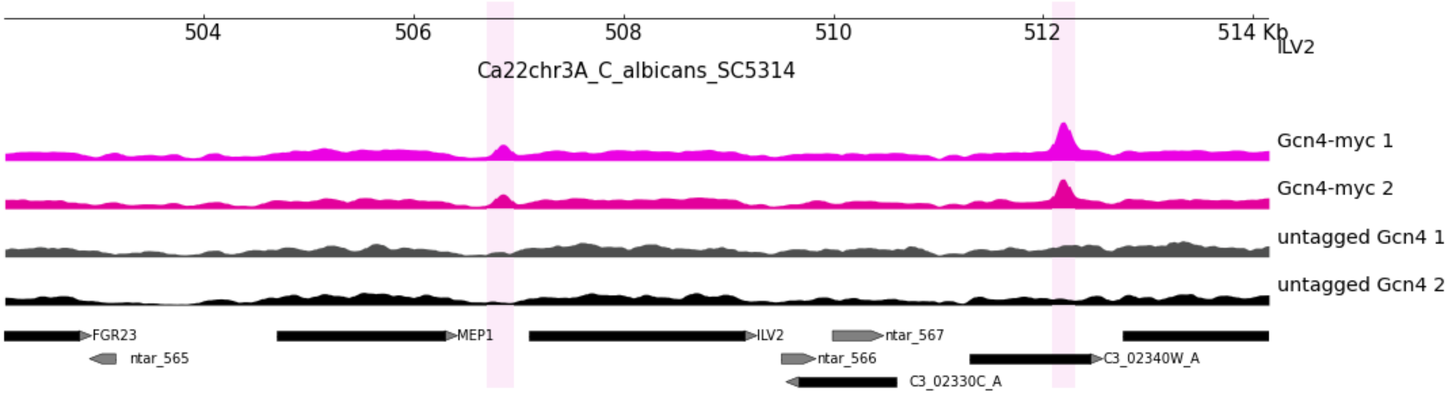


Fold Change: 3.7 ADE12 Ca22chr1A C albicans SC5314:2117166-2128449

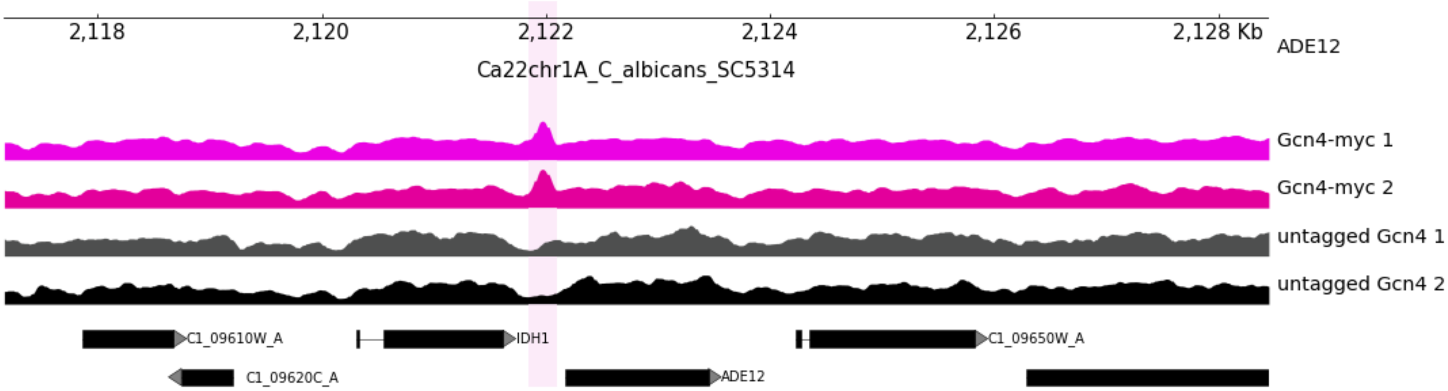


Fold Change: 3.7 ABC1 Ca22chr1A C albicans SC5314:277437-289134

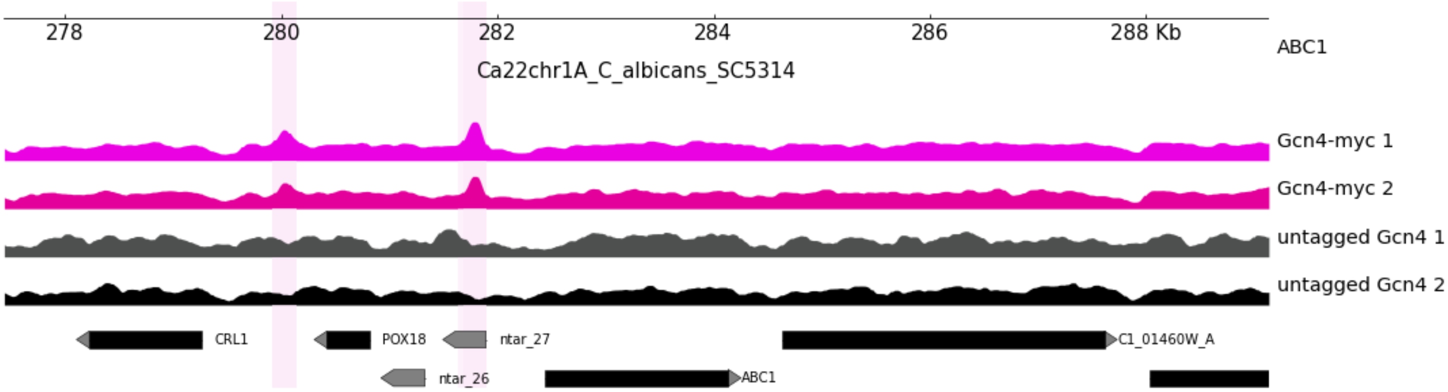


Fold Change: 3.6 TRP5-GDH3 Ca22chr4A C albicans SC5314:1352950-1365055

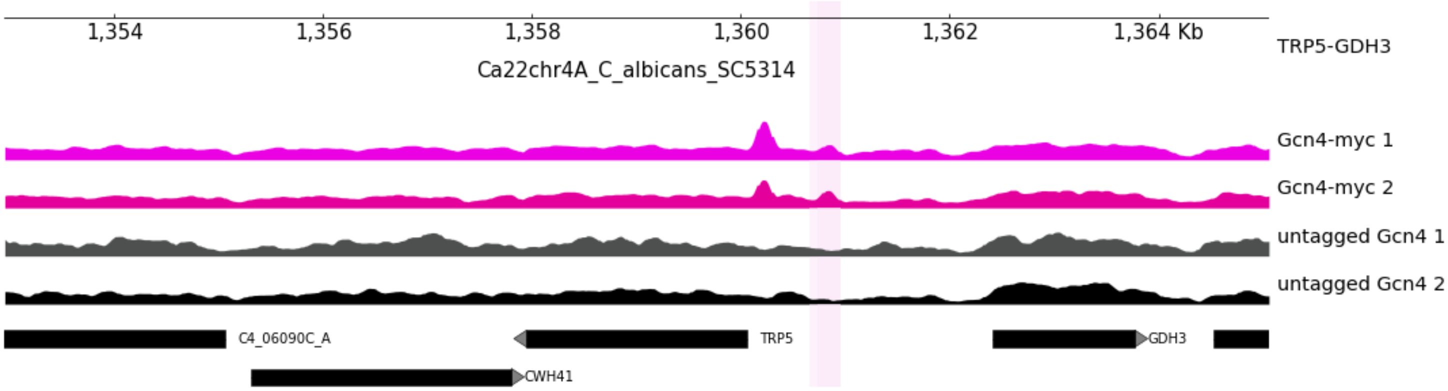

Fold Change: 3.6 ntar 1084 Ca22chr7A C albicans SC5314:288942-299509

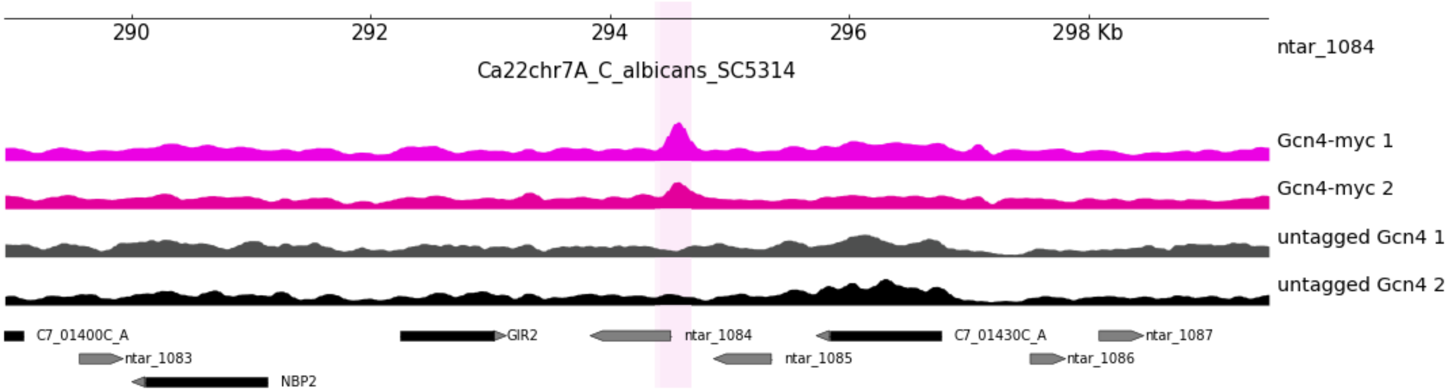


Fold Change: 3.6 MUP1 Ca22chr1A C albicans SC5314:2595115-2606773

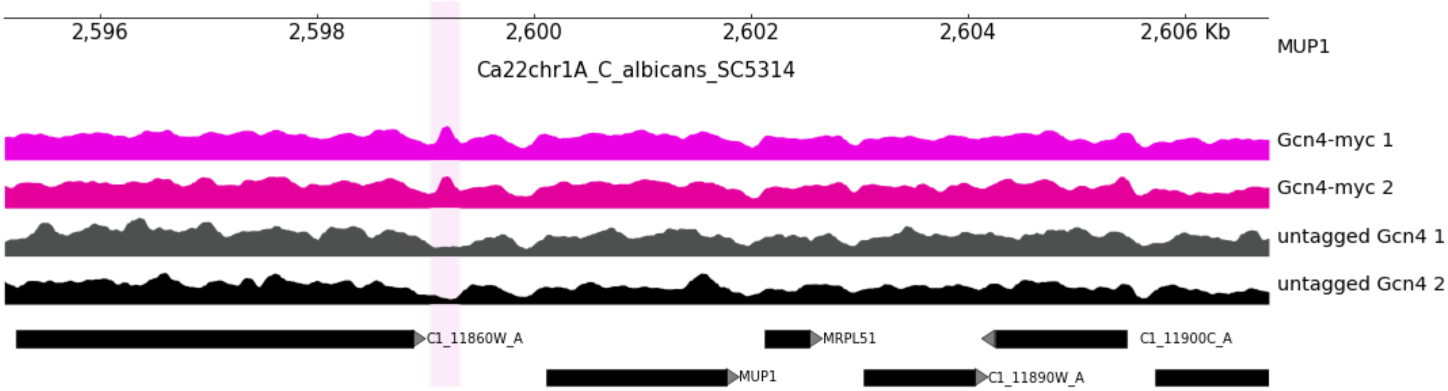


Fold Change: 3.5 orf19.7042-orf19.7043 Ca22chr7A C albicans SC5314:140917-151816

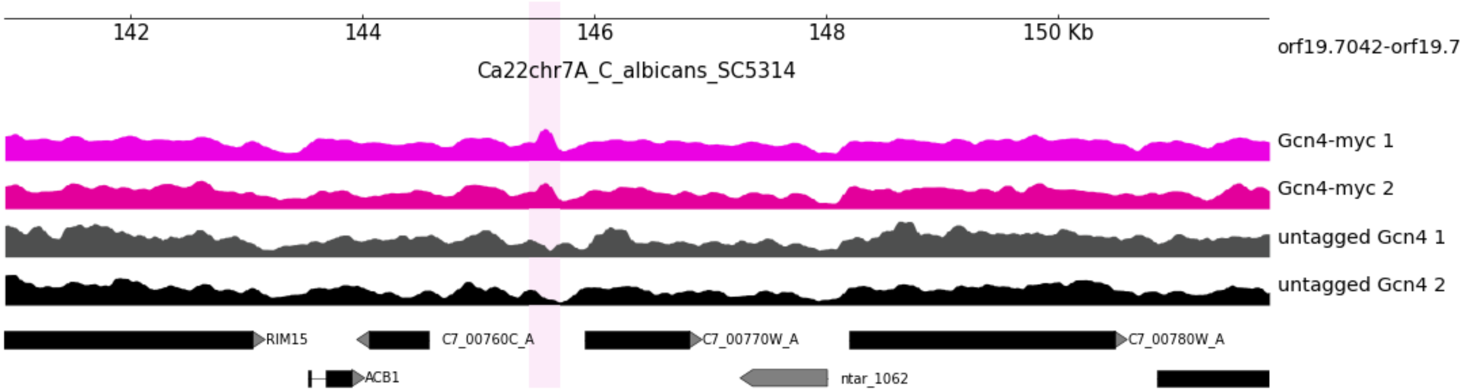


Fold Change: 3.5 ntar 390-AAT1 Ca22chr2A C albicans SC5314:1072703-1084013

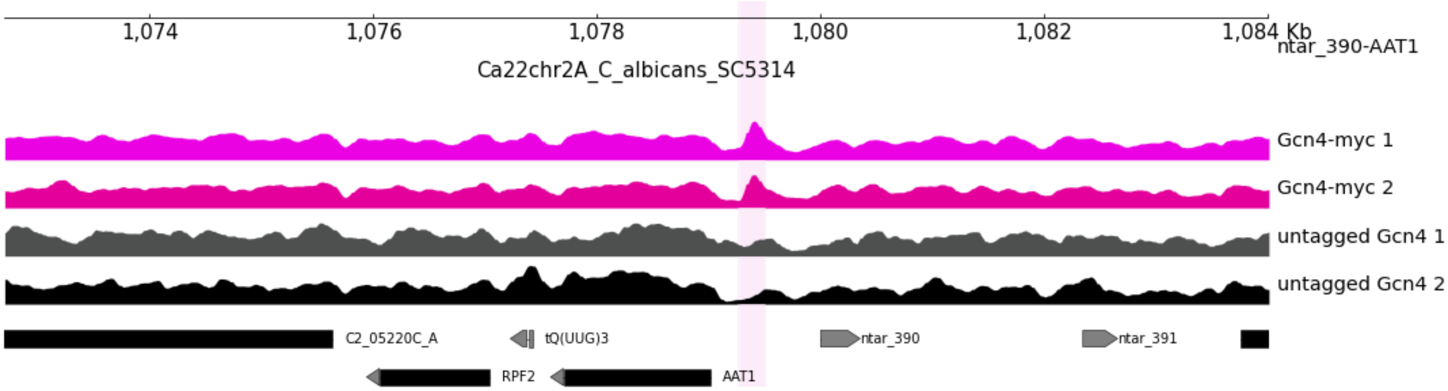

Fold Change: 3.4 ARO2-ntar 1345 Ca22chrRA C albicans SC5314:1667493-1678731

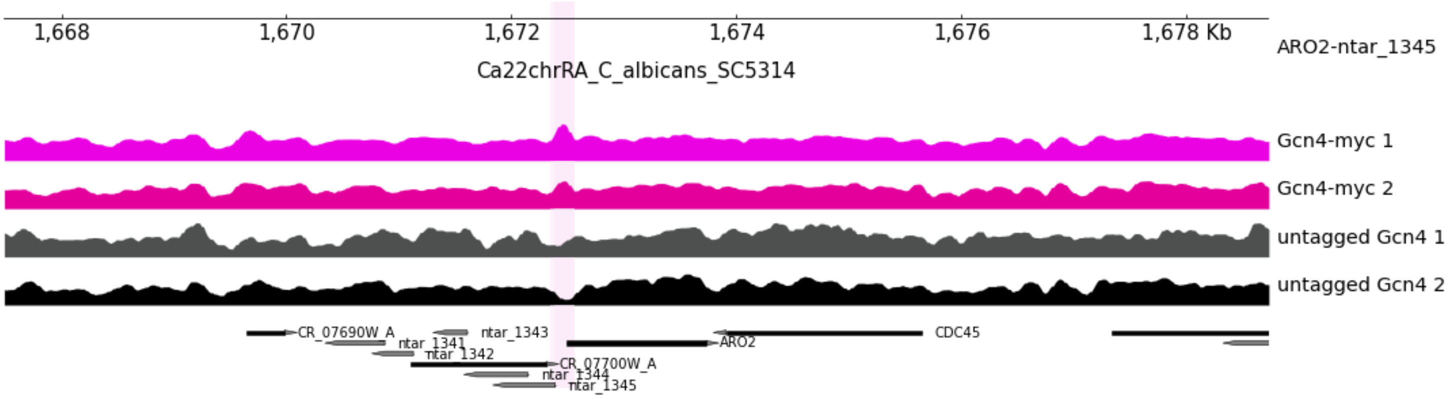


Fold Change: 3.4 BDF1 Ca22chr5A C albicans SC5314:25723-37849

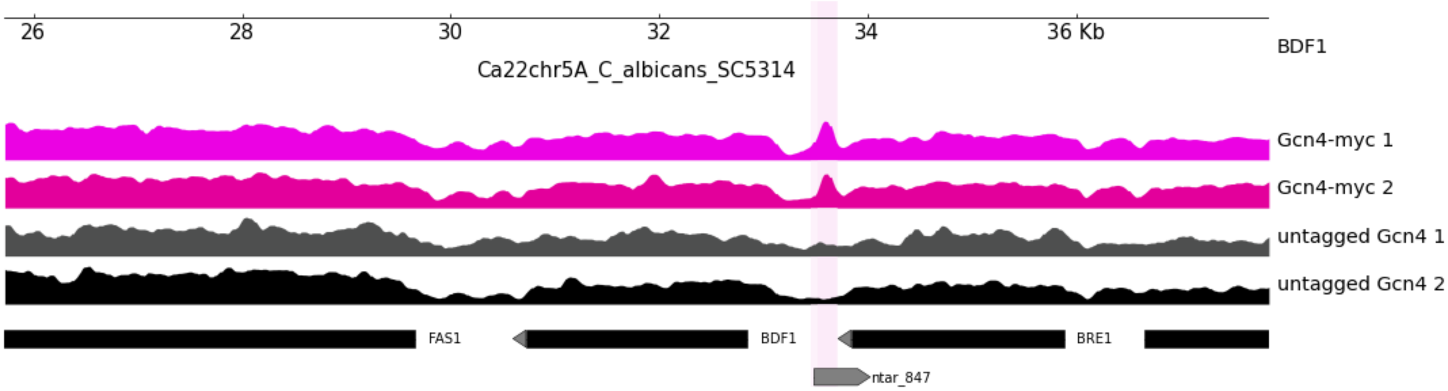


Fold Change: 3.3 orf19.3142-ntar 836 Ca22chr4A C albicans SC5314:1484544-1495740

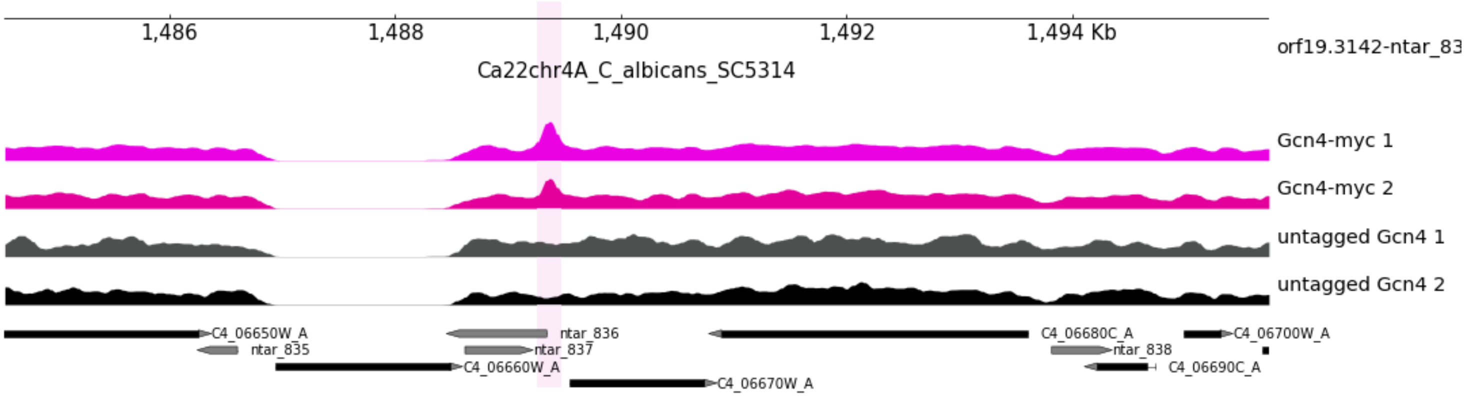


Fold Change: 3.3 ntar 446-ntar 450 Ca22chr2A C albicans SC5314:1736239-1746861

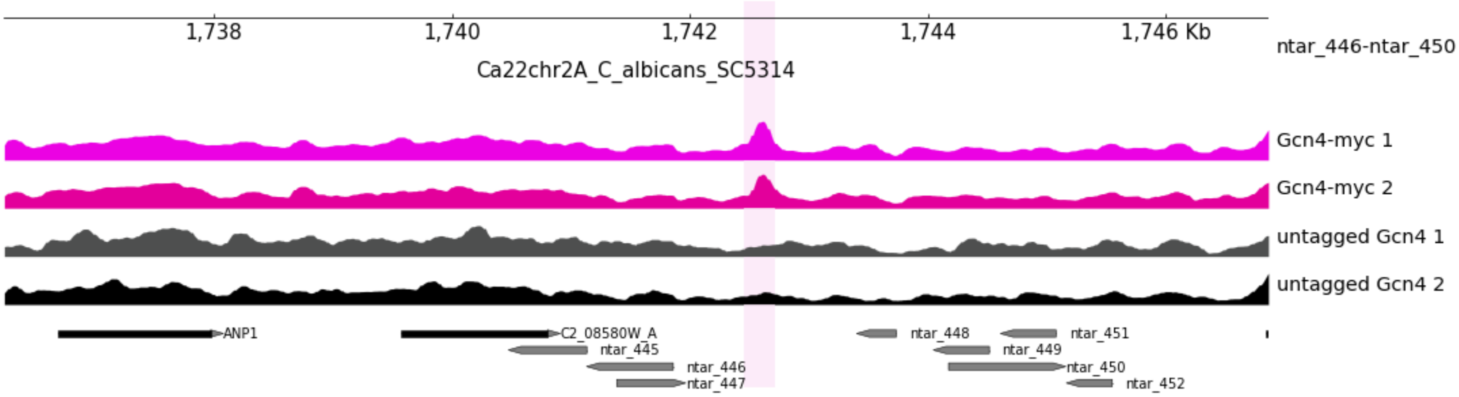

Fold Change: 3.3 orf19.1486 Ca22chr2A C albicans SC5314:309649-320143

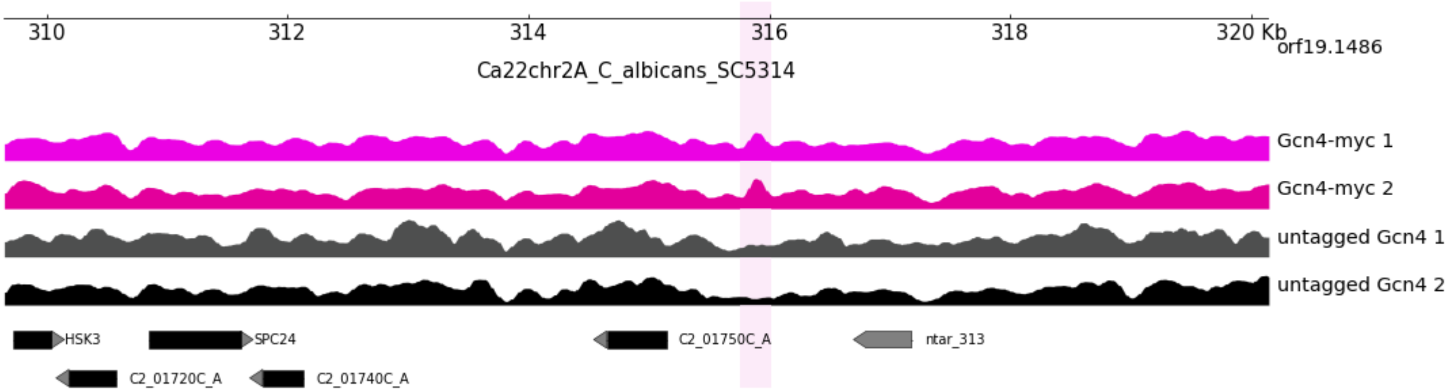


Fold Change: 3.3 SRD1 Ca22chr2A C albicans SC5314:369514-381388

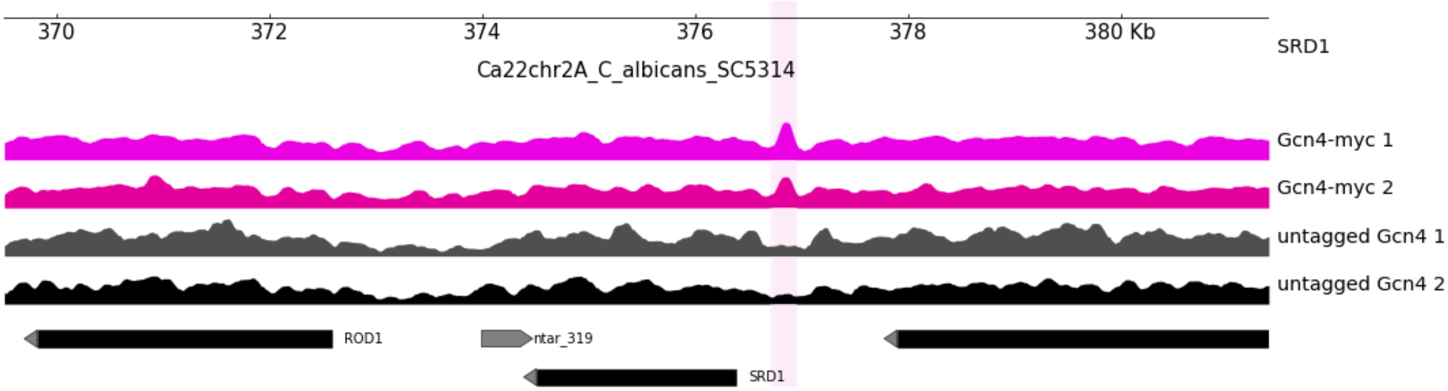


Fold Change: 3.3 orf19.2196 Ca22chr2A C albicans SC5314:1595857-1607218

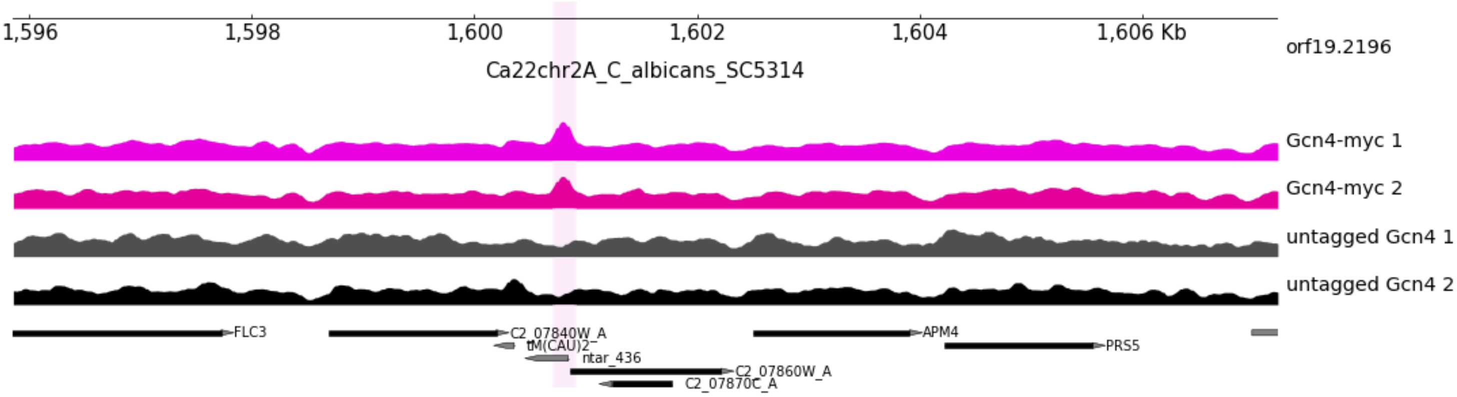


Fold Change: 3.2 MIS11-POL2 Ca22chrRA C albicans SC5314:1502086-1514923

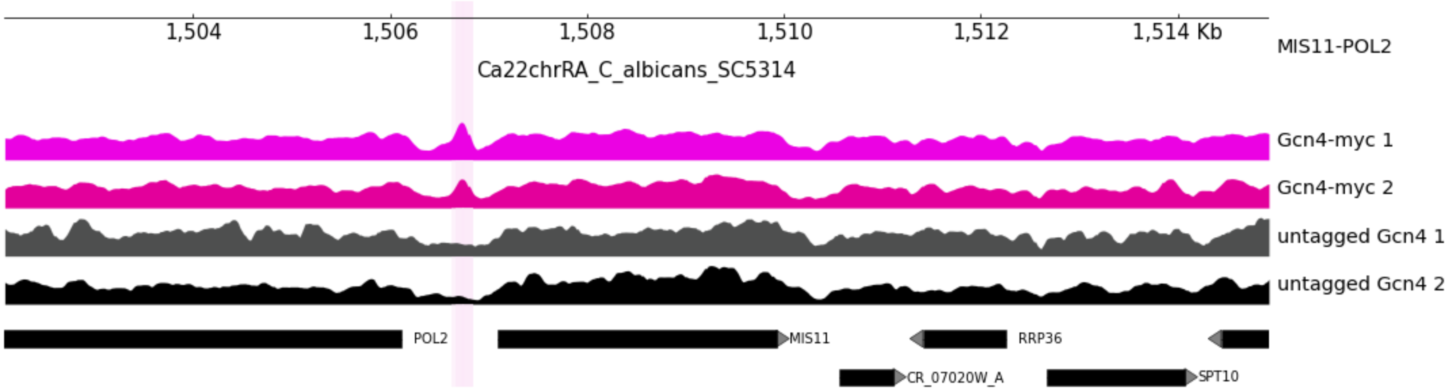

Fold Change: 3.1 HIS5 Ca22chr4A C albicans SC5314:106275-117441

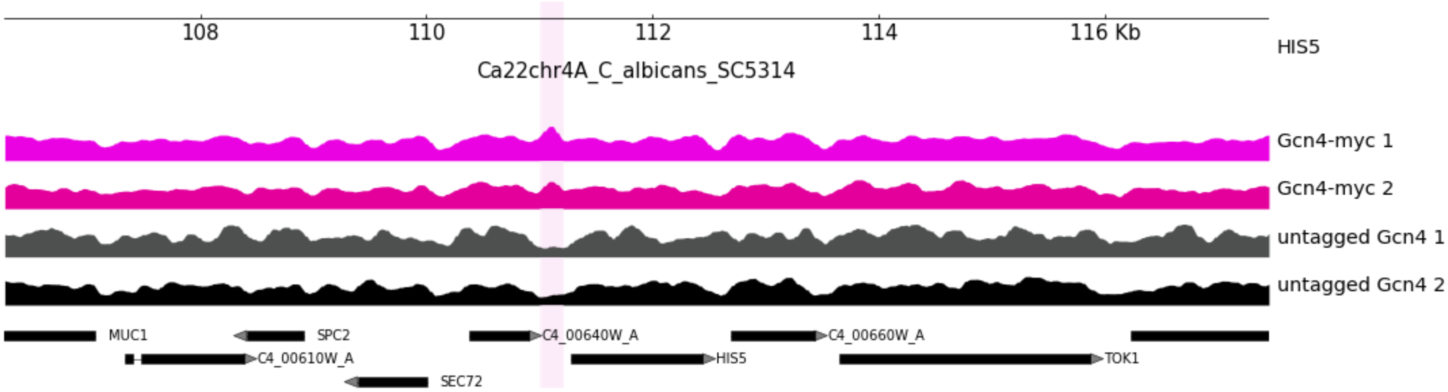


Fold Change: 3.0 orf19.2401 Ca22chrRA C albicans SC5314:717595-728932

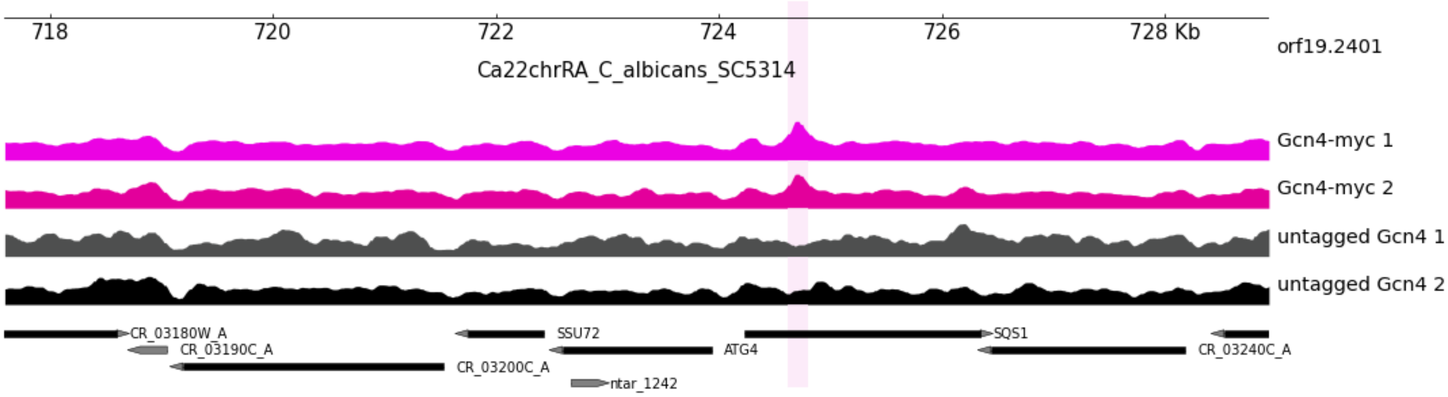


Fold Change: 2.9 ntar 1283 Ca22chrRA C albicans SC5314:1141076-1151638

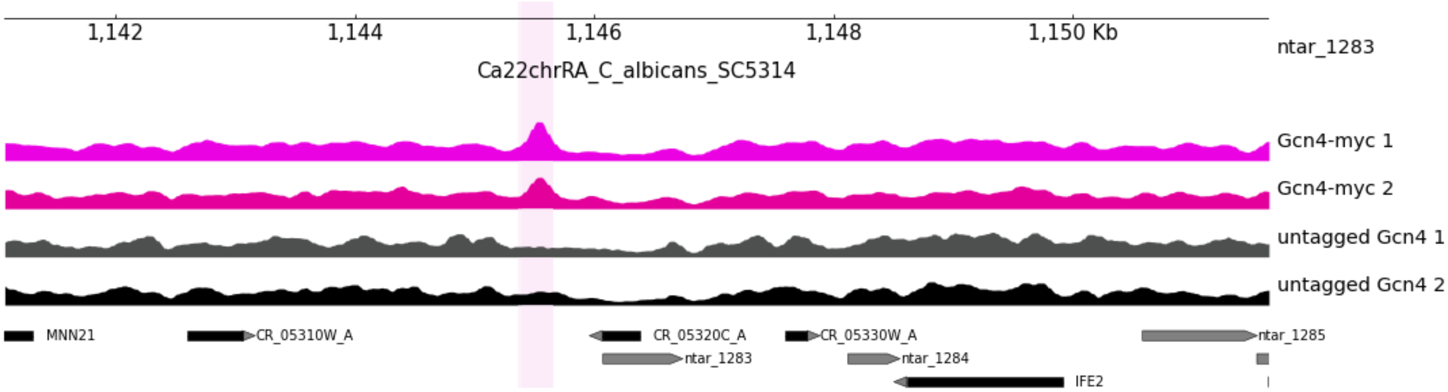


Fold Change: 2.9 orf19.5212-IDP1 Ca22chr2A C albicans SC5314:1201361-1211502

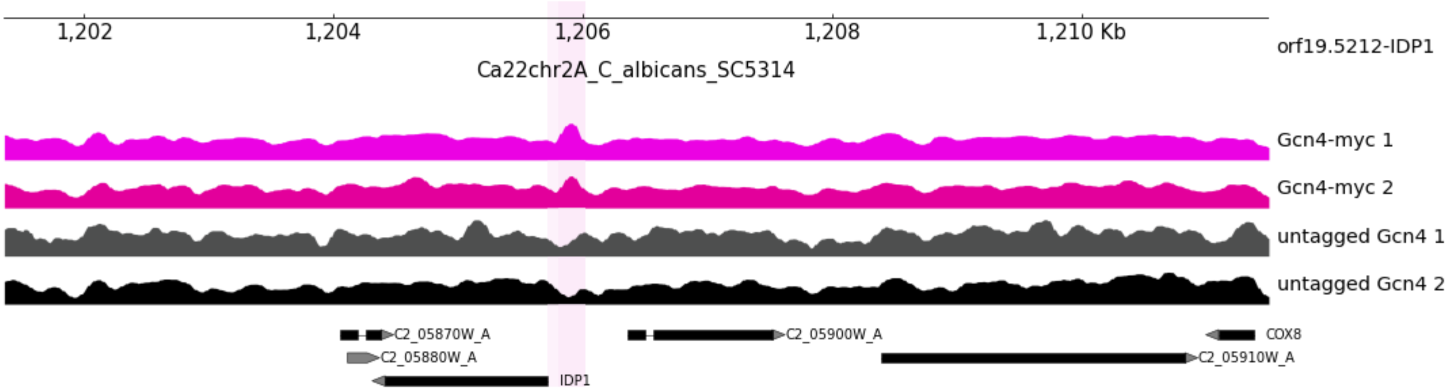

Fold Change: 2.9 orf19.1150-orf19.1150.1 Ca22chr1A C albicans SC5314:2555903-2567318

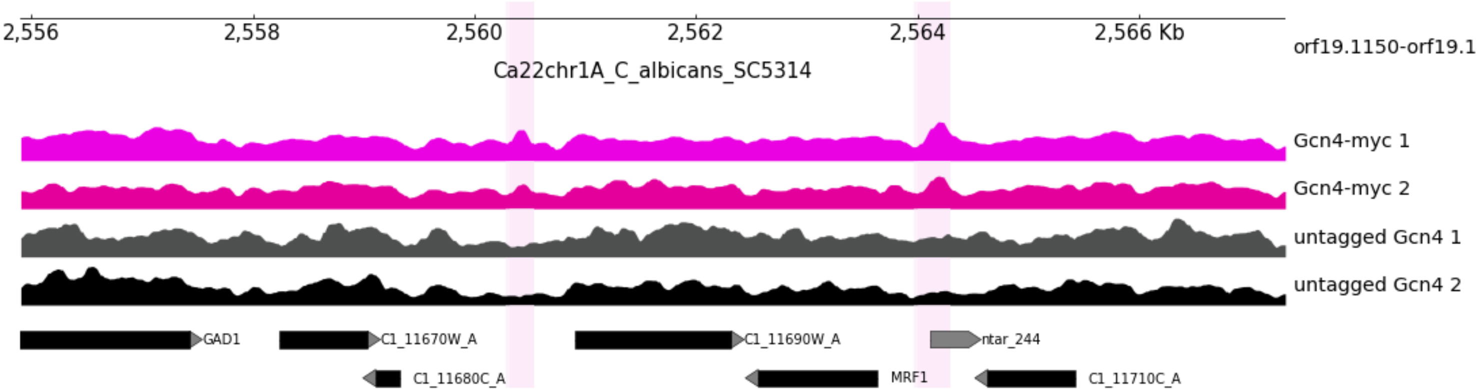


Fold Change: 2.8 orf19.5131 Ca22chr7A C albicans SC5314:698277-710436

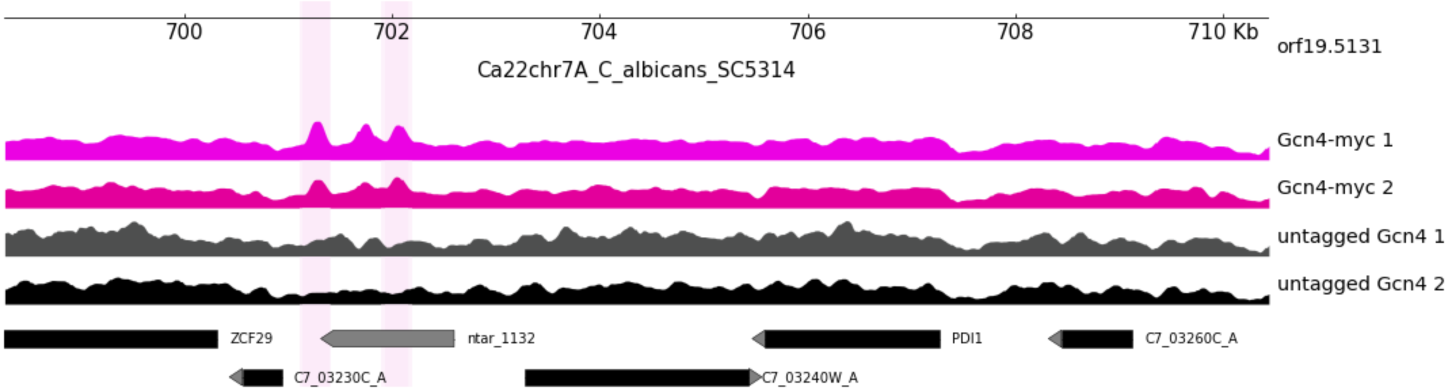


Fold Change: 2.8 HIS3-MDM10 Ca22chr2A C albicans SC5314:1002626-1013291

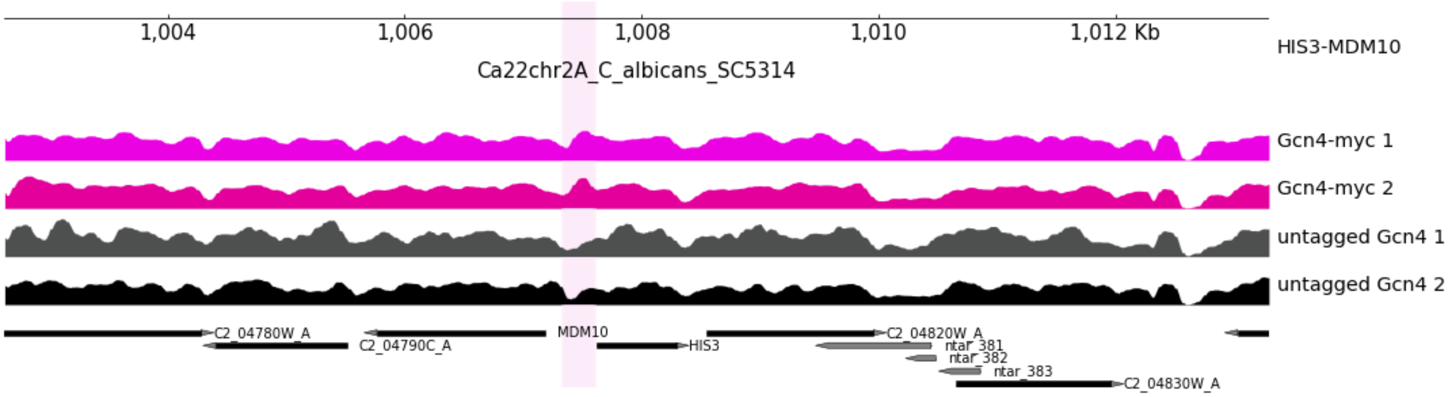


Fold Change: 2.8 orf19.137 Ca22chr6A C albicans SC5314:246632-257870

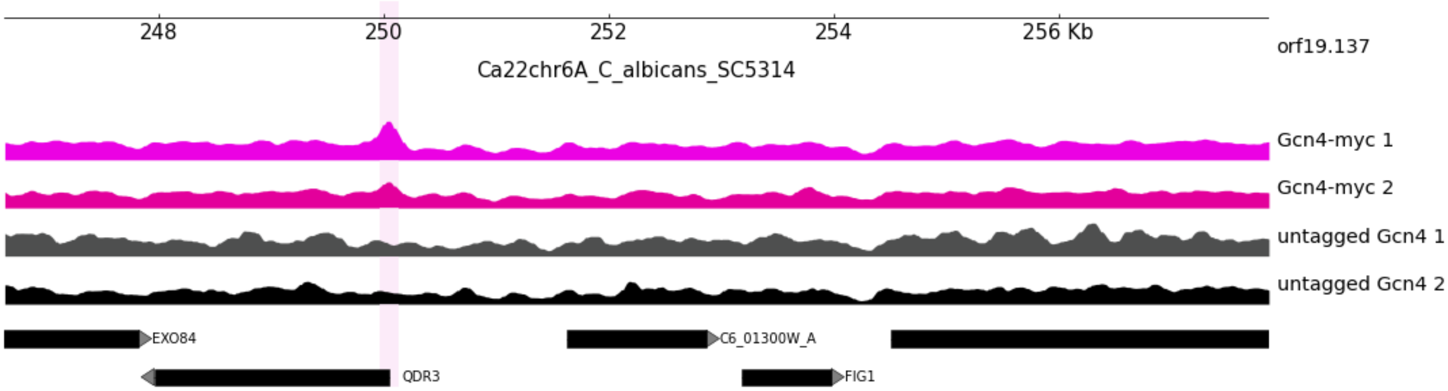

Fold Change: 2.8 ECM15 Ca22chr3A C albicans SC5314:1474210-1484500

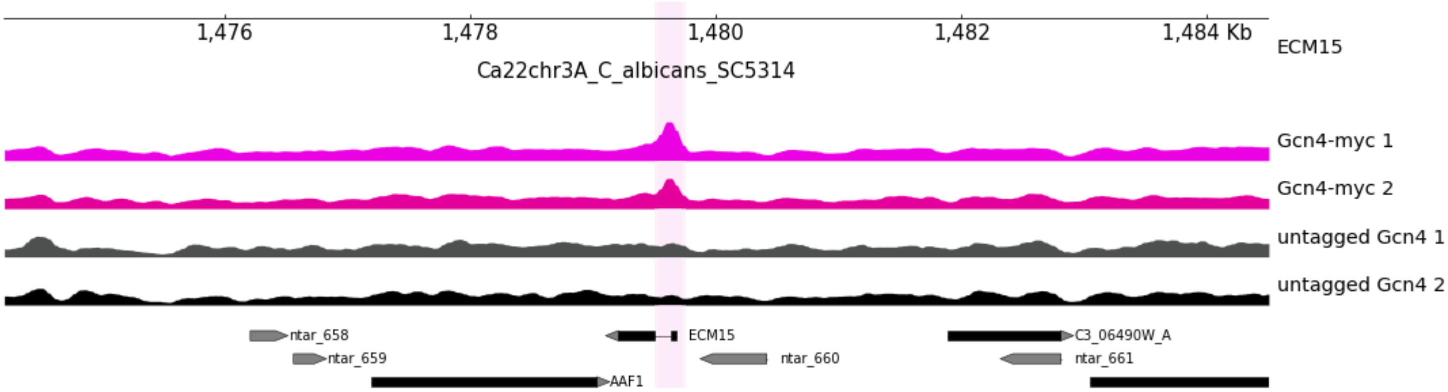


Fold Change: 2.7 HIS4 Ca22chr4A C albicans SC5314:16181-28694

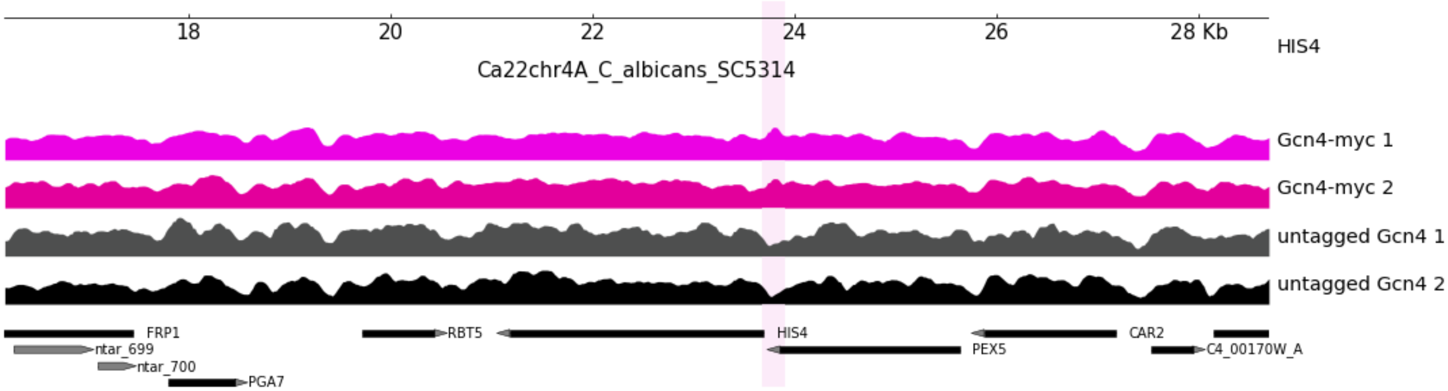


Fold Change: 2.7 DLD1 Ca22chr2A C albicans SC5314:590311-602062

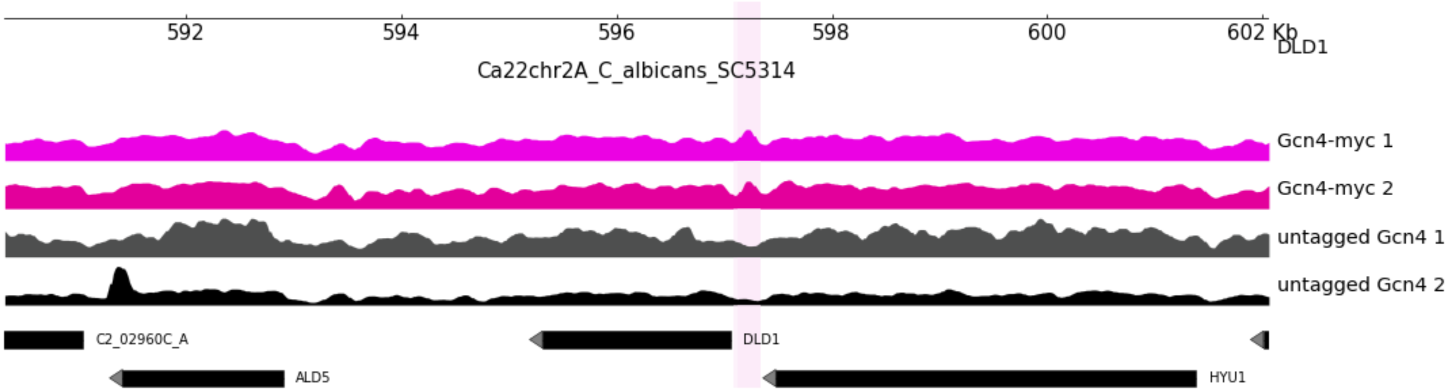


Fold Change: 2.7 ntar 498-CYC1 Ca22chr2A C albicans SC5314:2069655-2079984

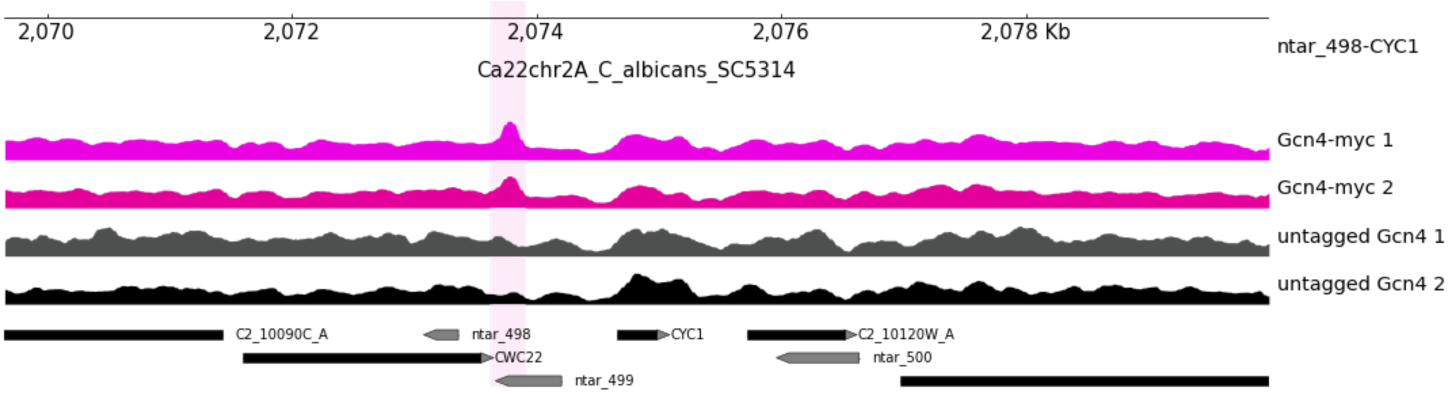

Fold Change: 2.6 PEX4 Ca22chr5A C albicans SC5314:1167085-1177606

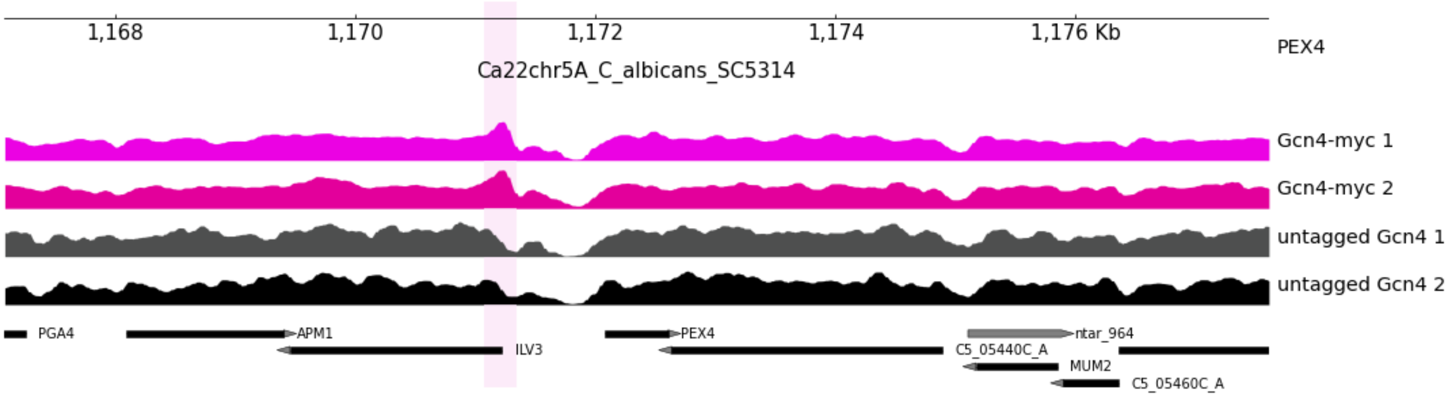



Fold Change: 2.6 ntar 1352 Ca22chrRA C albicans SC5314:1713860-1724106

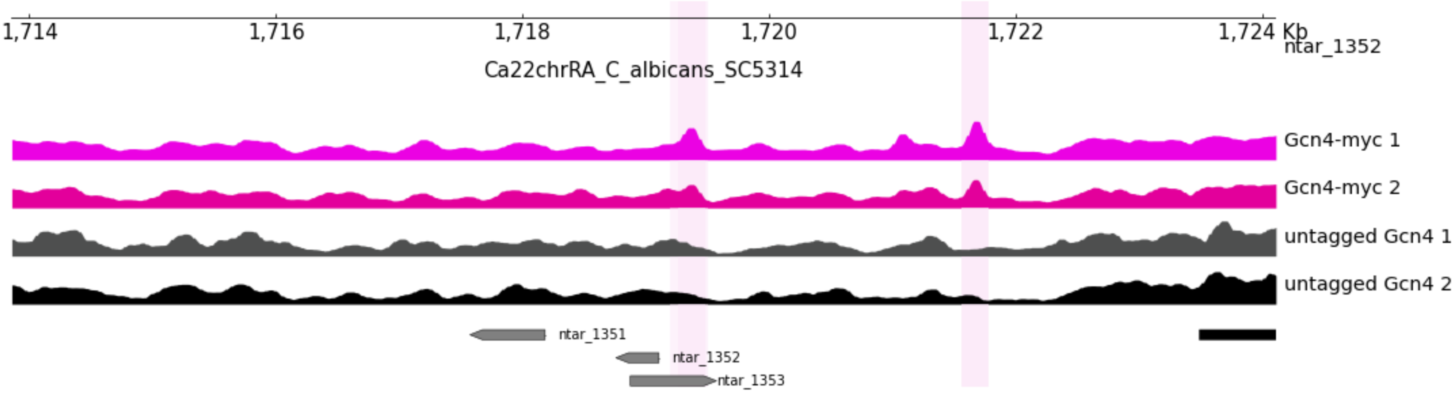



Fold Change: 2.6 orf19.3518 Ca22chrRA C albicans SC5314:1160883-1171740

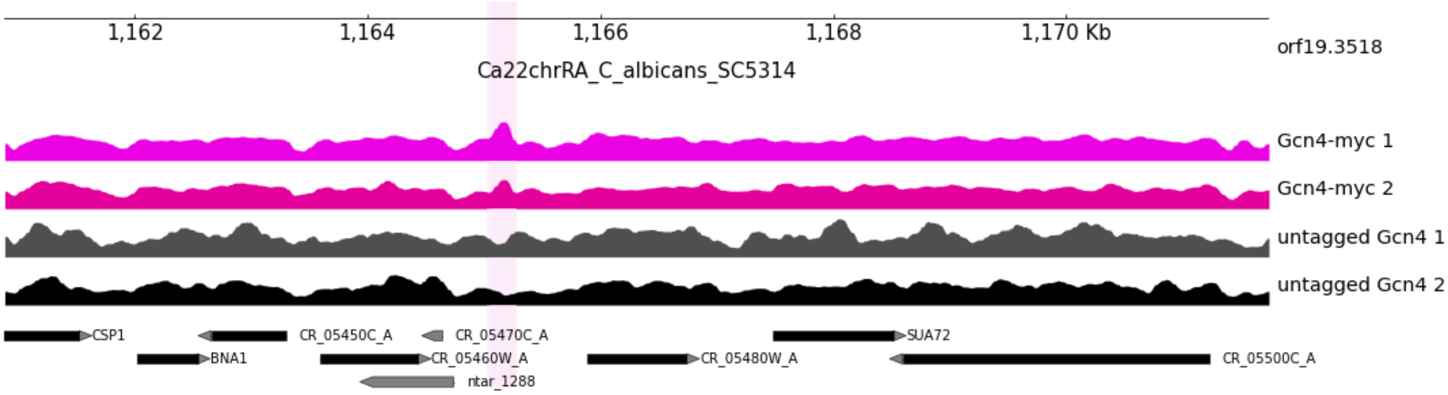



Fold Change: 2.6 SUT1 Ca22chr5A C albicans SC5314:692356-703423

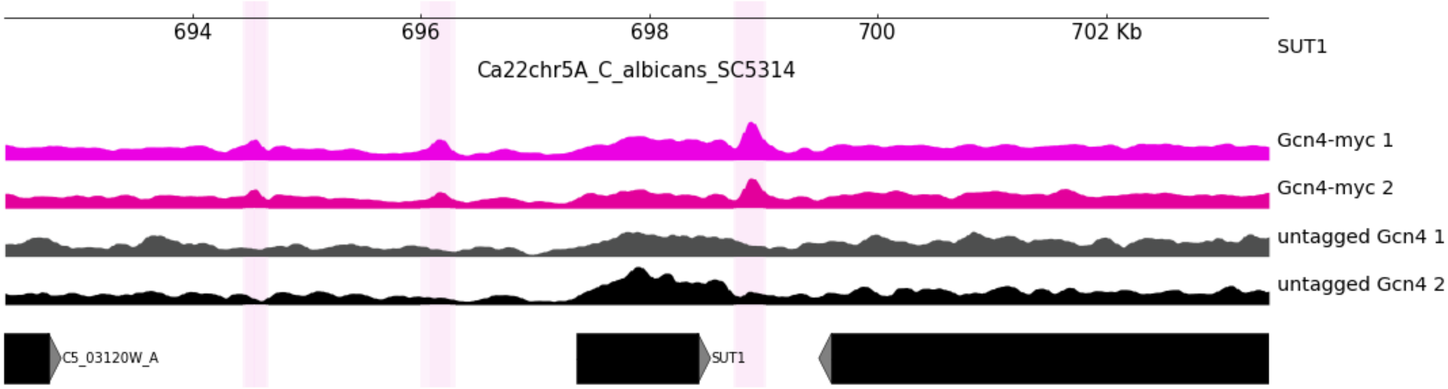

Fold Change: 2.5 orf19.2097-ARO8 Ca22chr2A C albicans SC5314:39274-52525

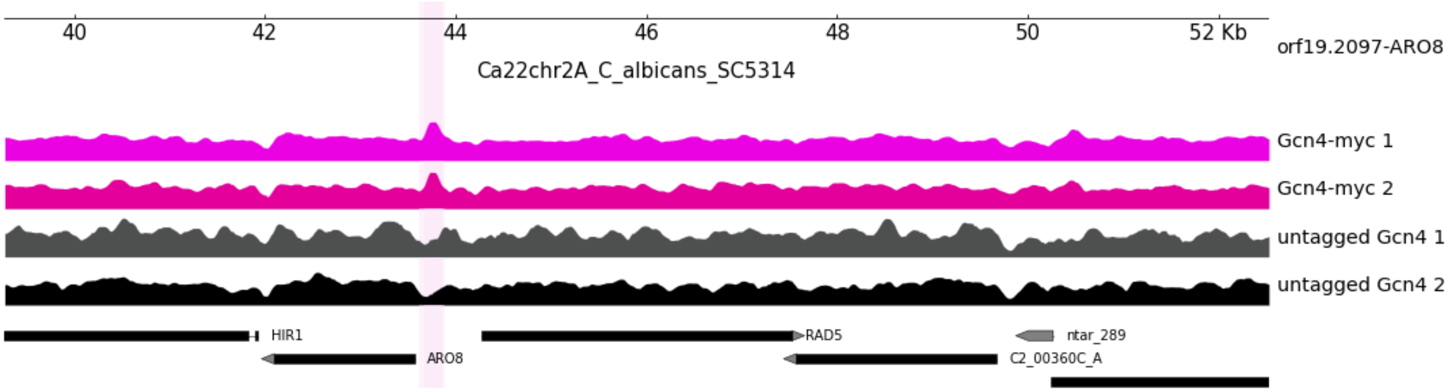



Fold Change: 2.5 orf19.2594-BIO2 Ca22chrRA C albicans SC5314:422487-433383

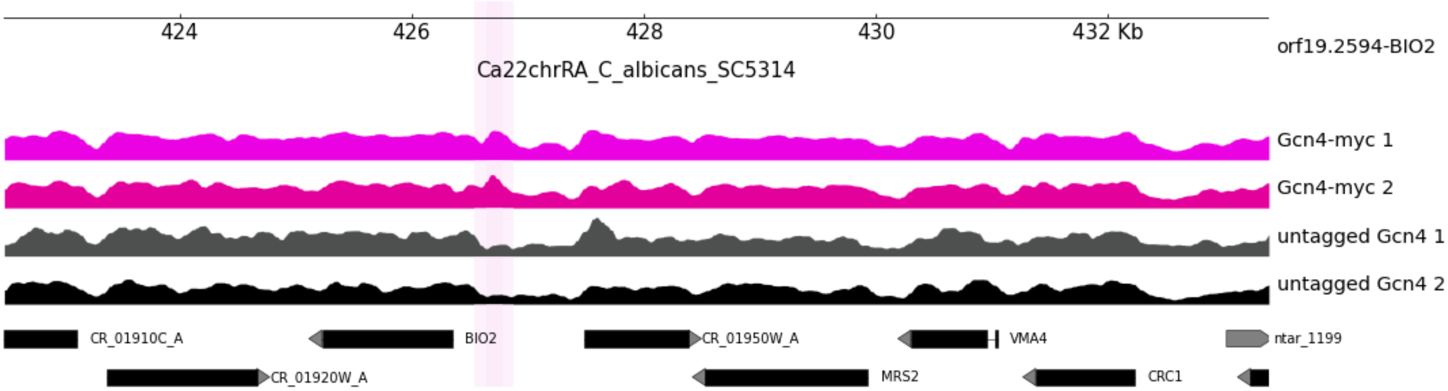



Fold Change: 2.5 MBF1-orf19.3293 Ca22chr1A C albicans SC5314:203285-213737

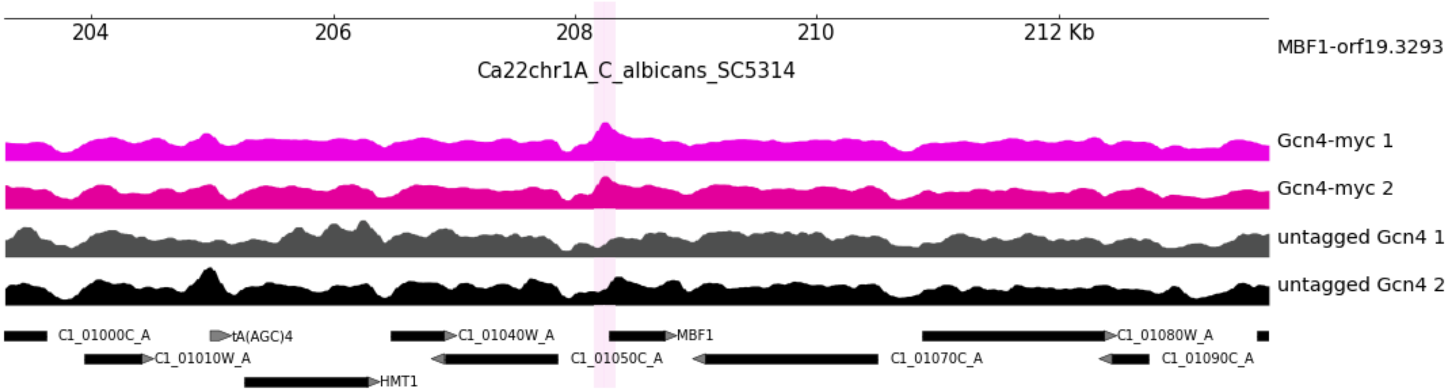



Fold Change: 2.5 orf19.4921.1-ntar 254 Ca22chr1A C albicans SC5314:2806809-2816970

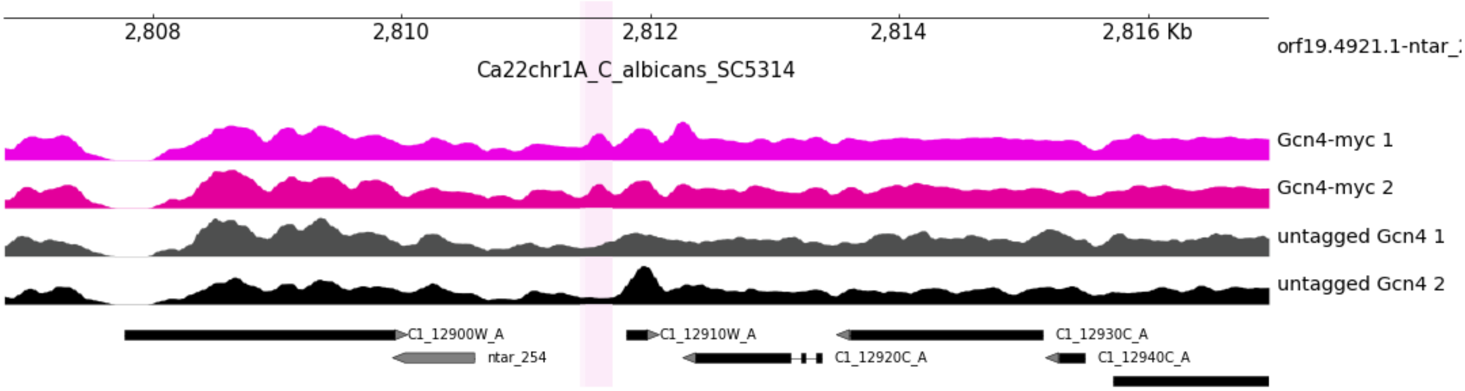

Fold Change: 2.4 LEU42 Ca22chr2A C albicans SC5314:1987136-1998848

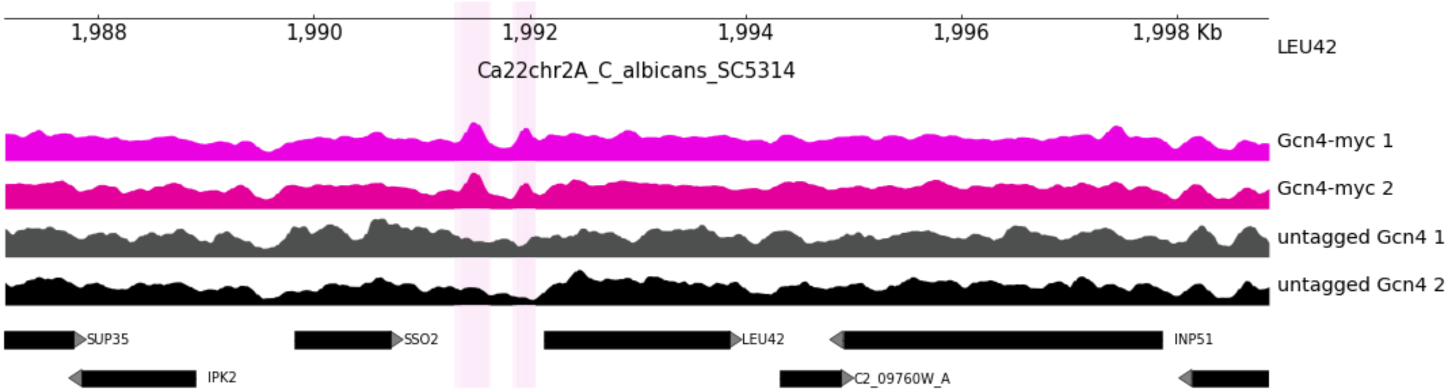


Fold Change: 2.4 ntar 349-CHK1 Ca22chr2A C albicans SC5314:678898-696310

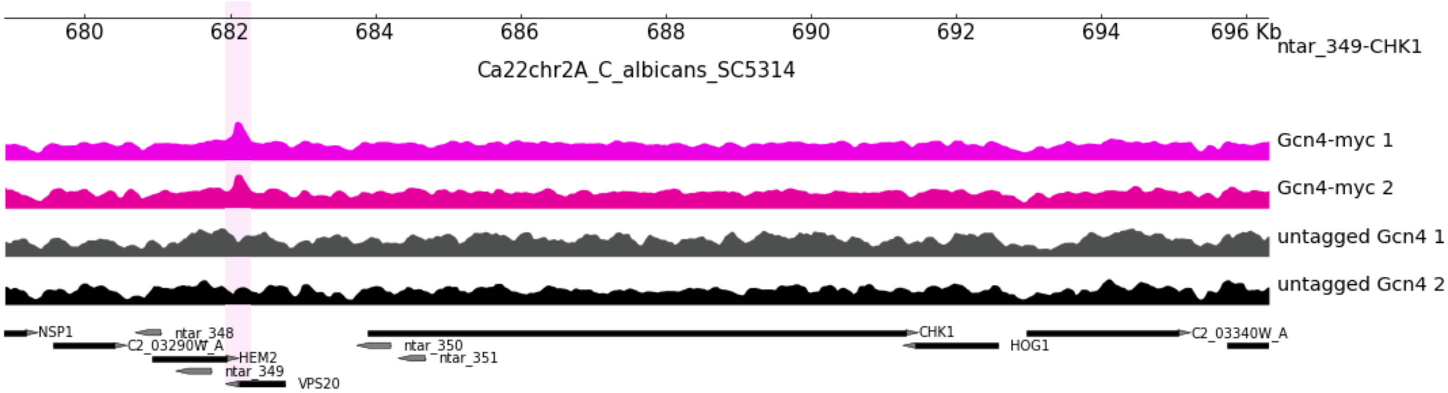


Fold Change: 2.4 orf19.5132 Ca22chr7A C albicans SC5314:695563-705940

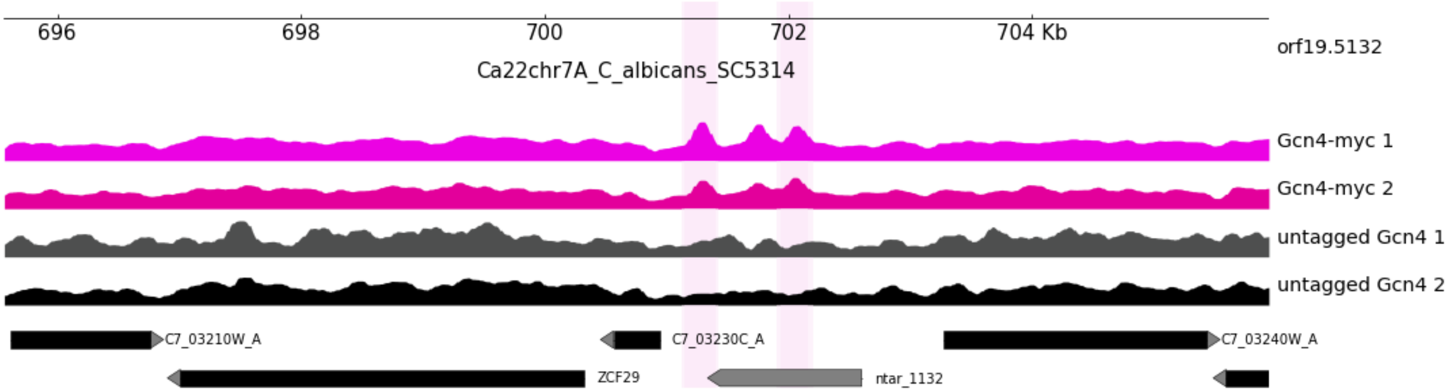


Fold Change: 2.3 NIT2-PDK2 Ca22chrRA C albicans SC5314:1894389-1905285

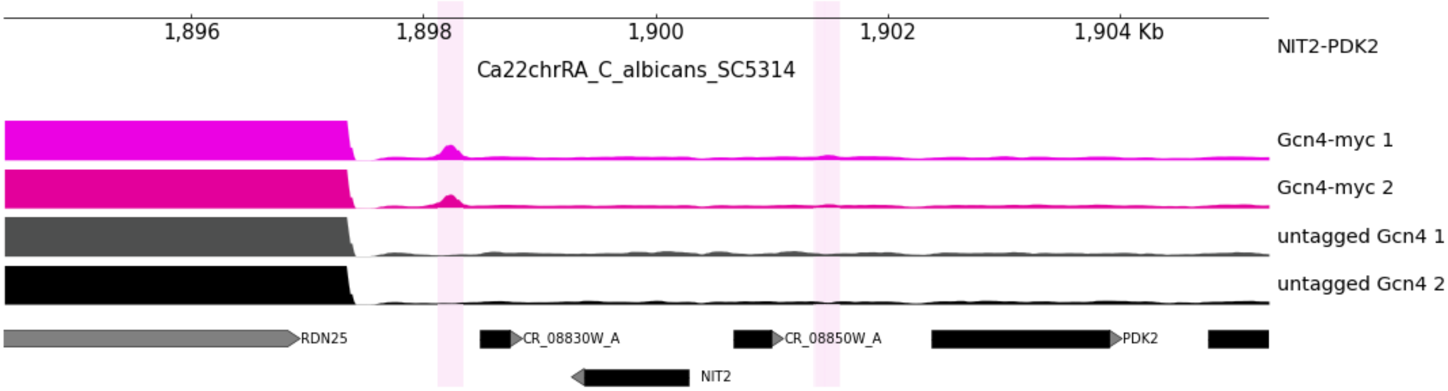

Fold Change: 2.3 orf19.2042 Ca22chr2A C albicans SC5314:133889-145385

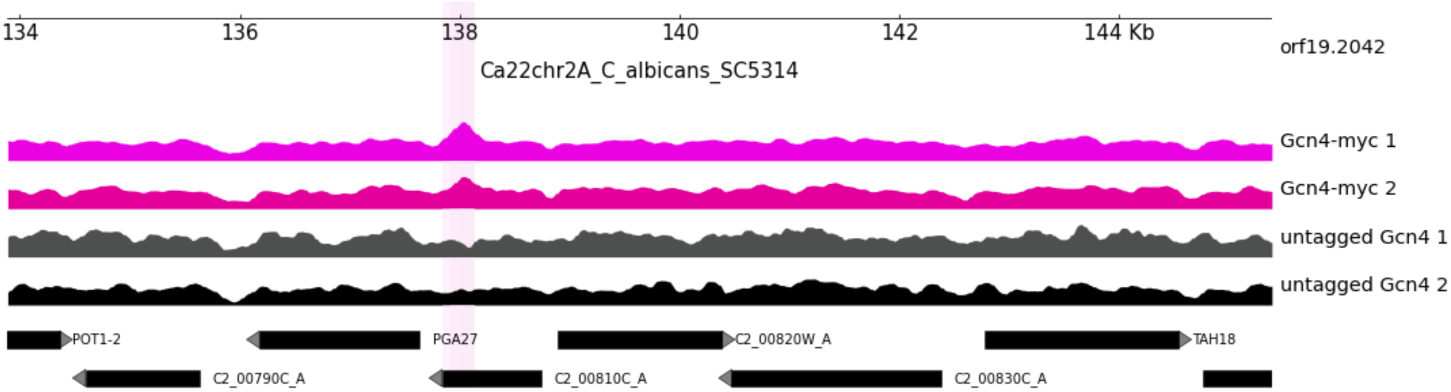


Fold Change: 2.3 DYN1-CDR1 Ca22chr3A C albicans SC5314:1126289-1148771

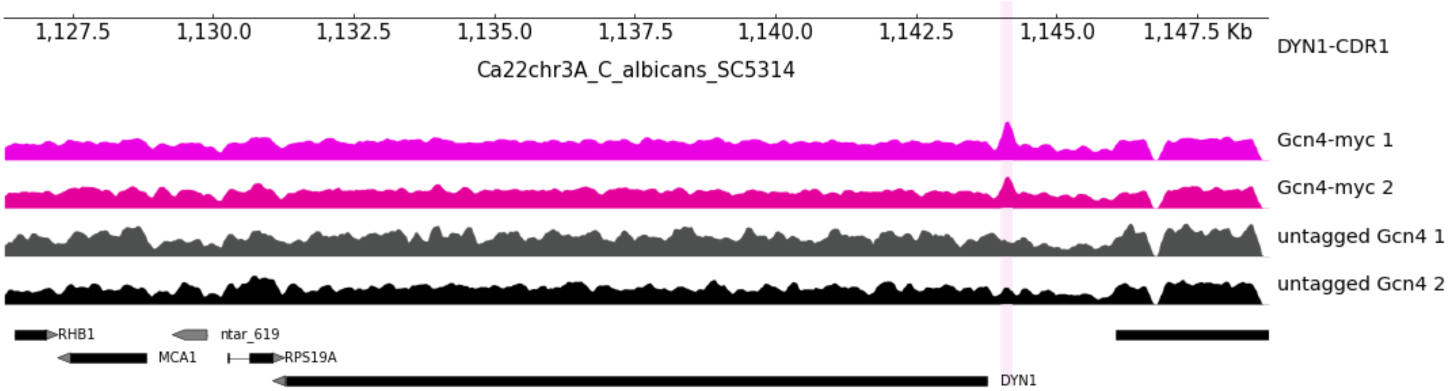


Fold Change: 2.3 ntar 19-ntar 18 Ca22chr1A C albicans SC5314:227524-238320

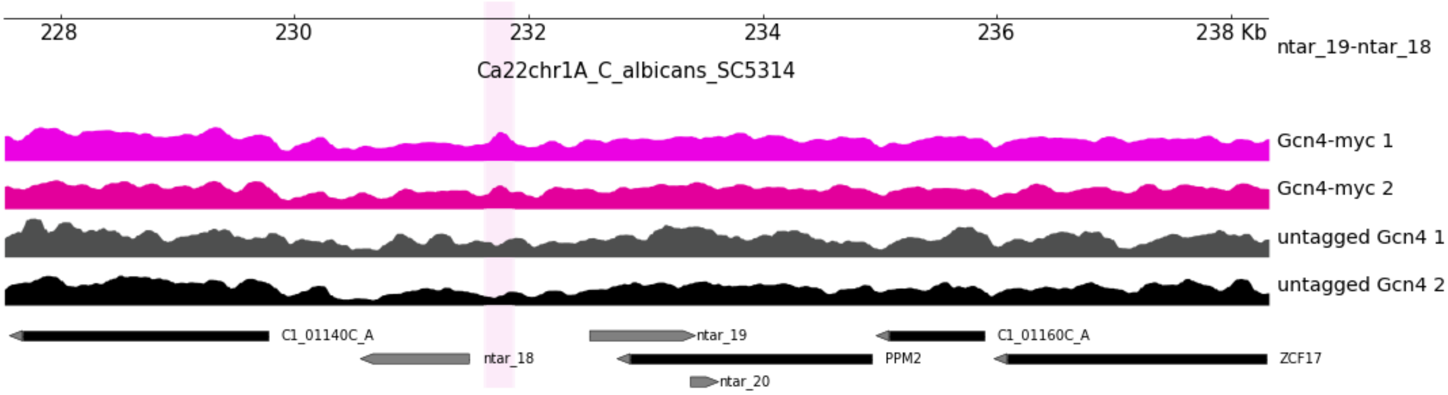


Fold Change: 2.3 ntar 1053 Ca22chr7A C albicans SC5314:20560-30876

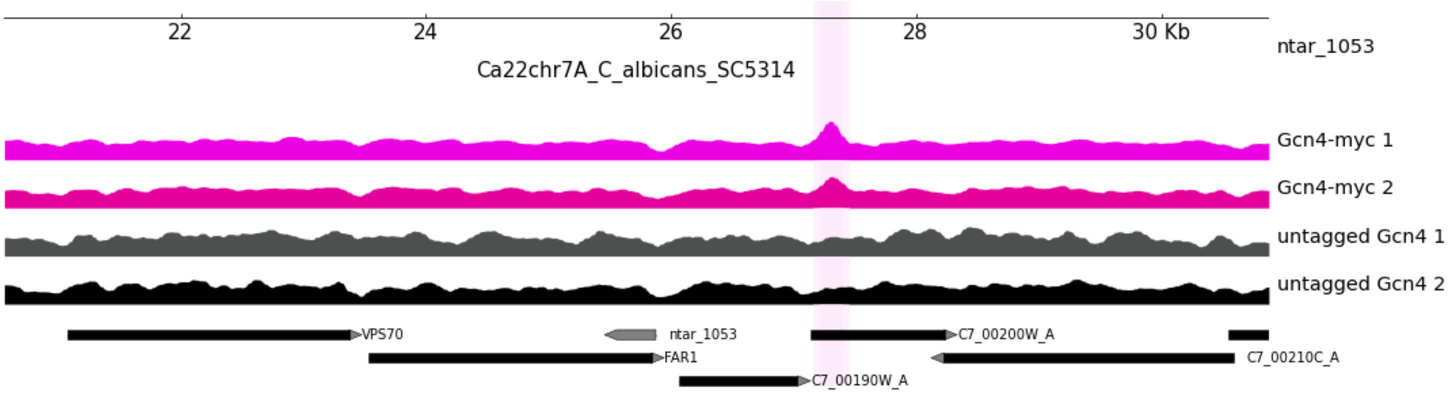

Fold Change: 2.3 CRL1 Ca22chr1A C albicans SC5314:273225-284262

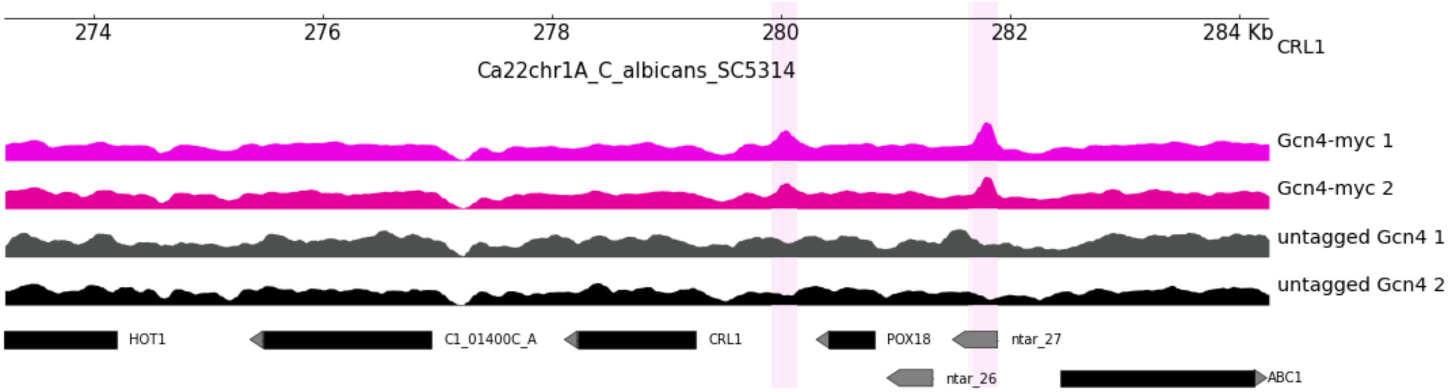


Fold Change: 2.2 SET3 Ca22chr1A C albicans SC5314:3110349-3123555

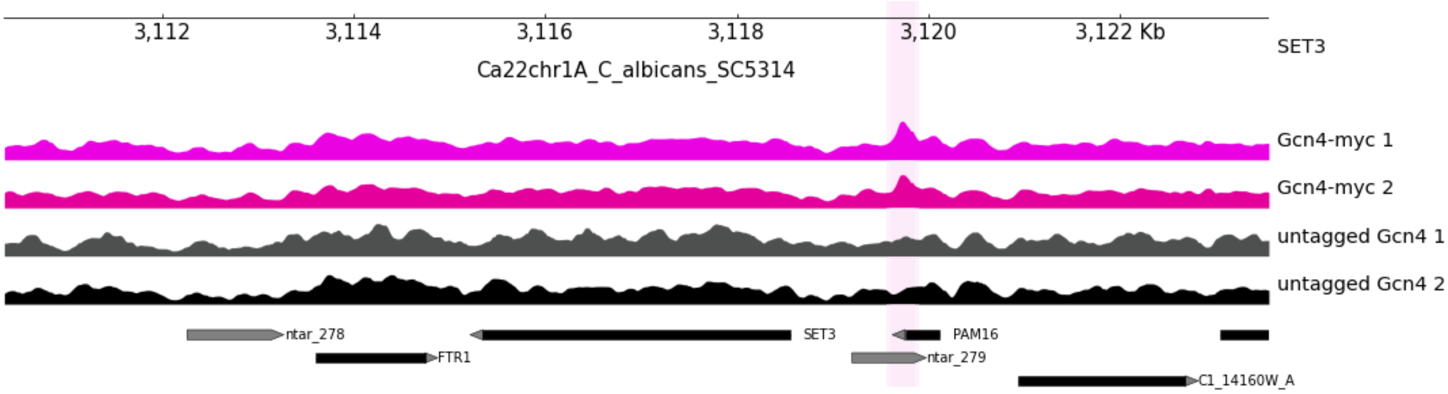


Fold Change: 2.2 orf19.4059-ARO4 Ca22chr1A C albicans SC5314:1065515-1076792

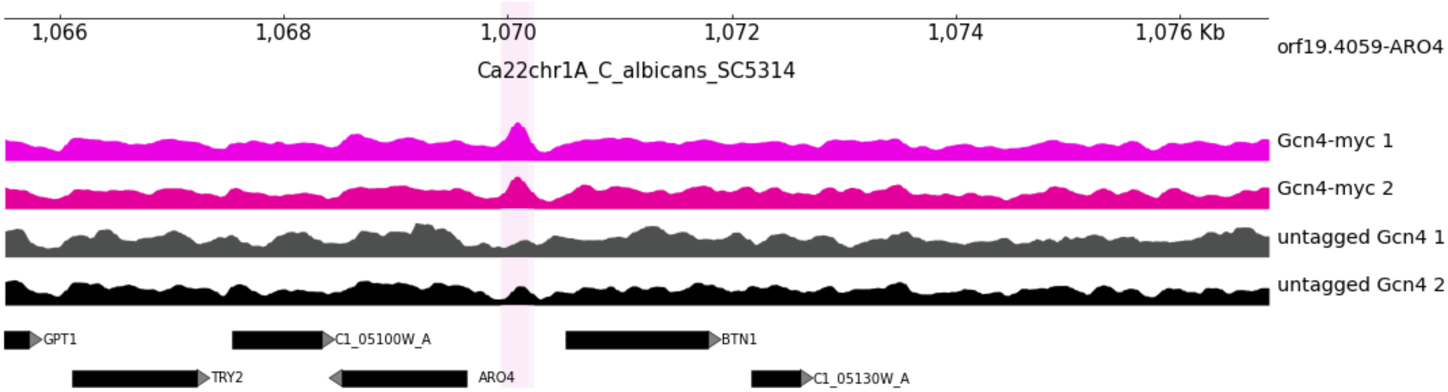


Fold Change: 2.2 orf19.4196 Ca22chr6A C albicans SC5314:106170-116499

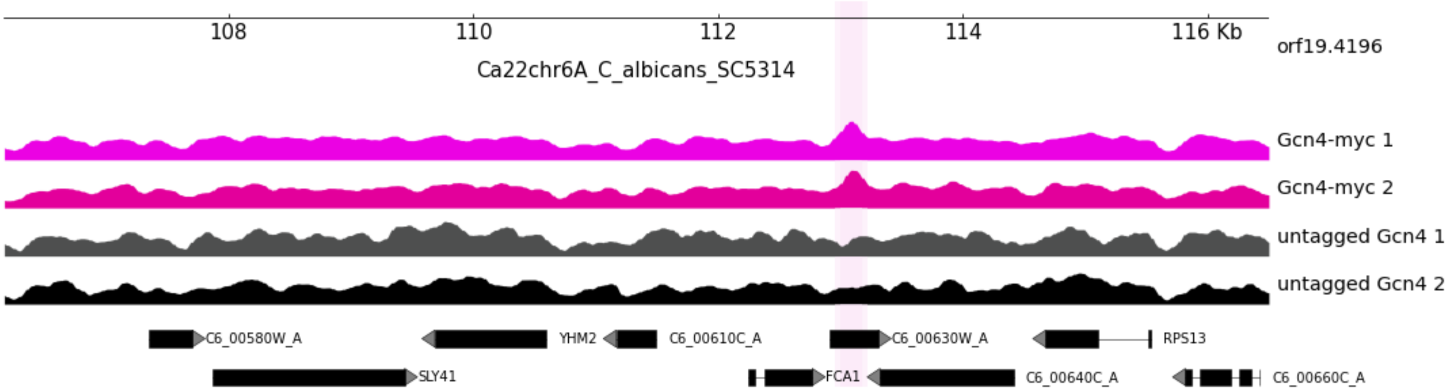

Fold Change: 2.1 SNZ1 Ca22chr1A C albicans SC5314:536725-547600

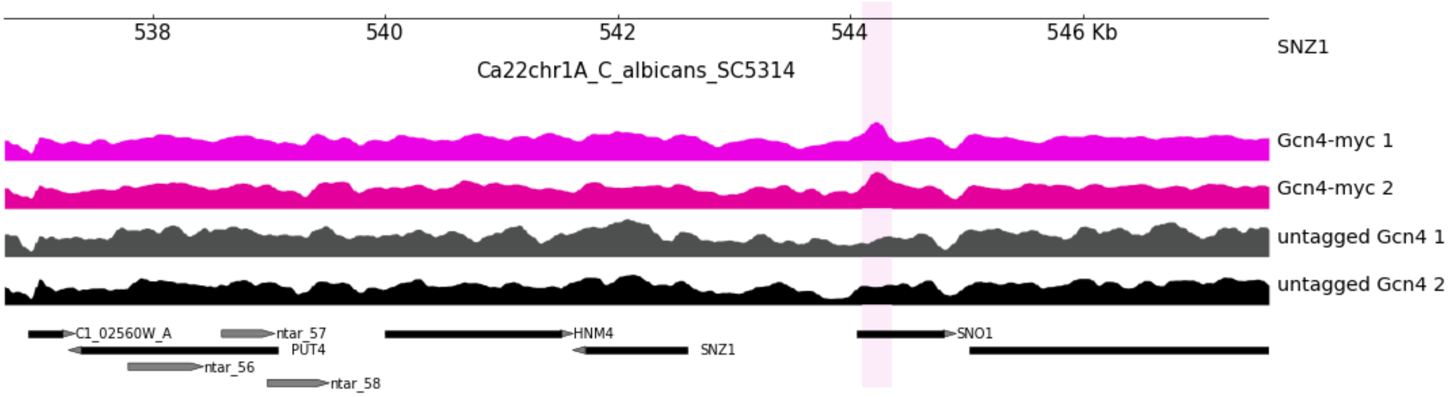


Fold Change: 1.9 PRA1 Ca22chr4A C albicans SC5314:1542130-1553026

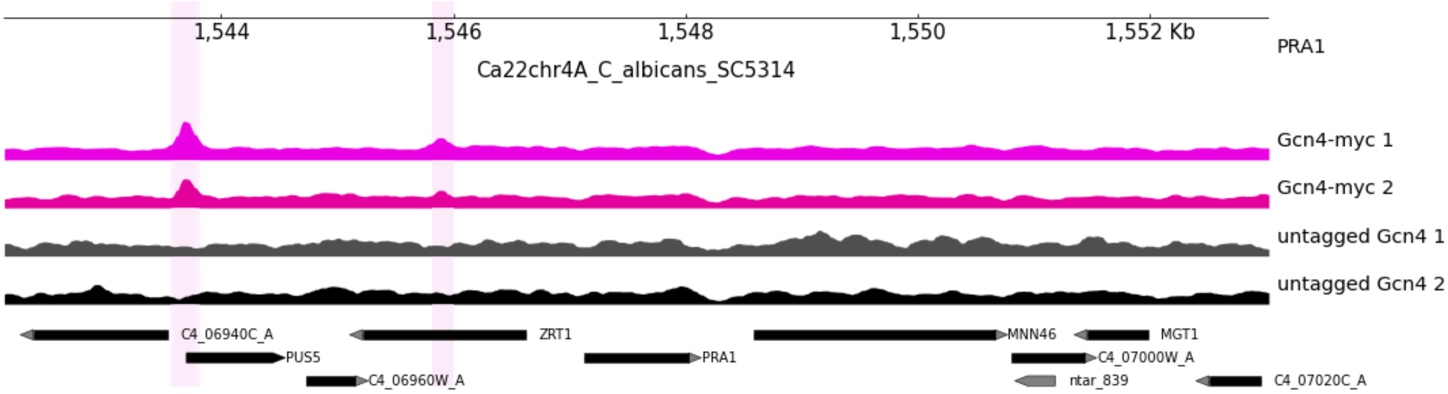


Fold Change: 1.9 ntar 1320 Ca22chrRA C albicans SC5314:1423915-1434126

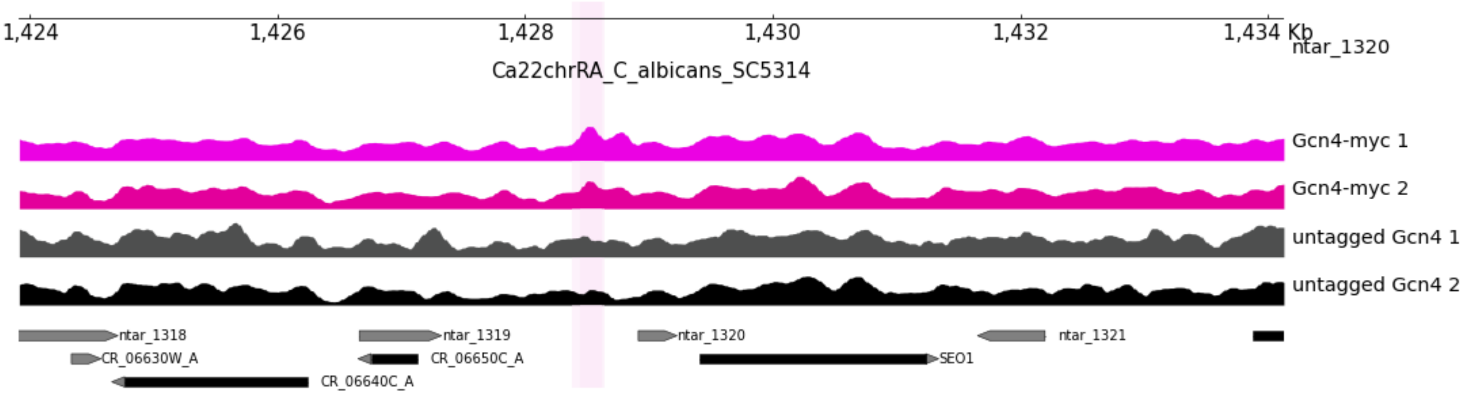


Fold Change: 1.8 GAP1 Ca22chr5A C albicans SC5314:621063-632808

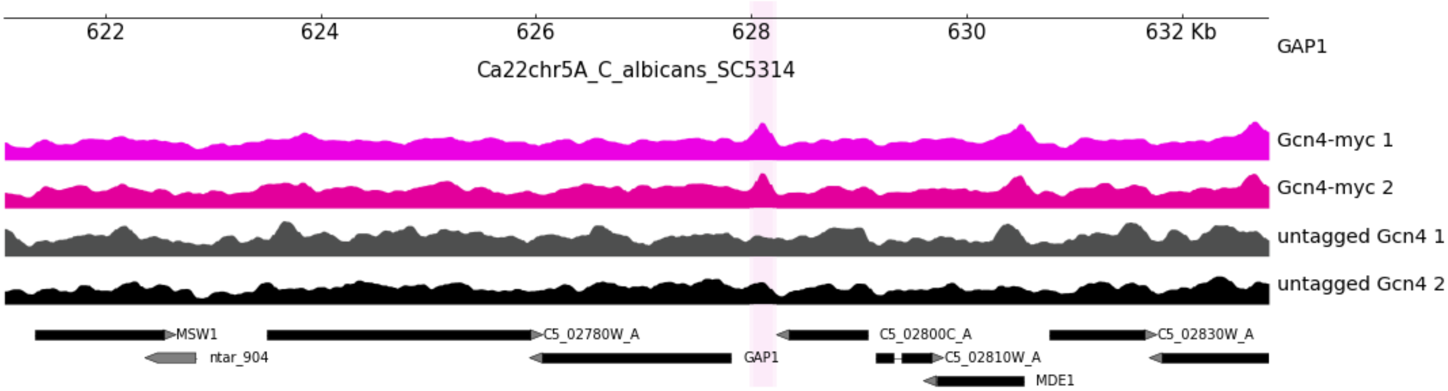

Fold Change: 1.8 ATP7 Ca22chr1A C albicans SC5314:1640623-1651144

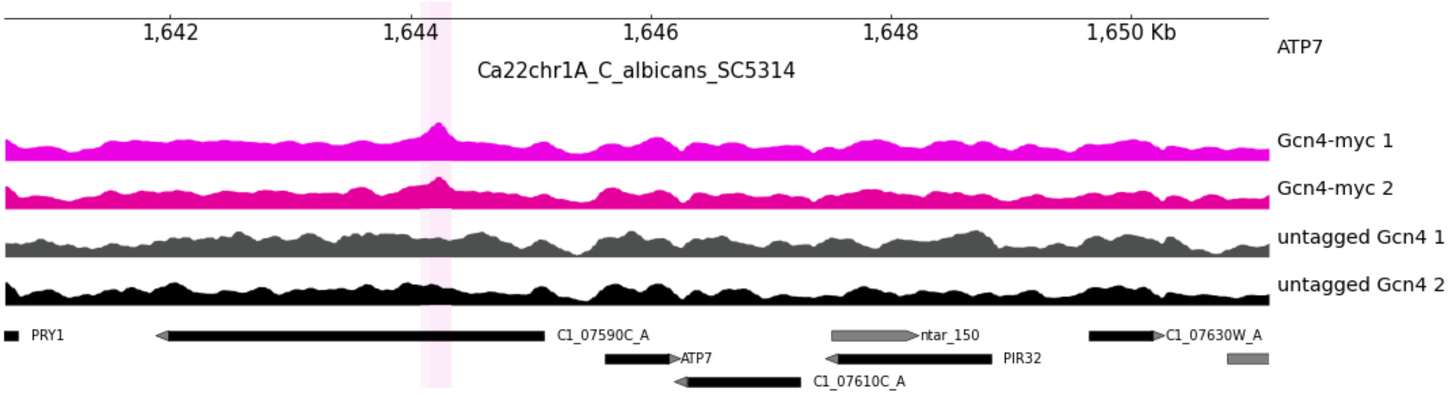


Fold Change: 1.8 ntar 888 Ca22chr5A C albicans SC5314:479149-489639

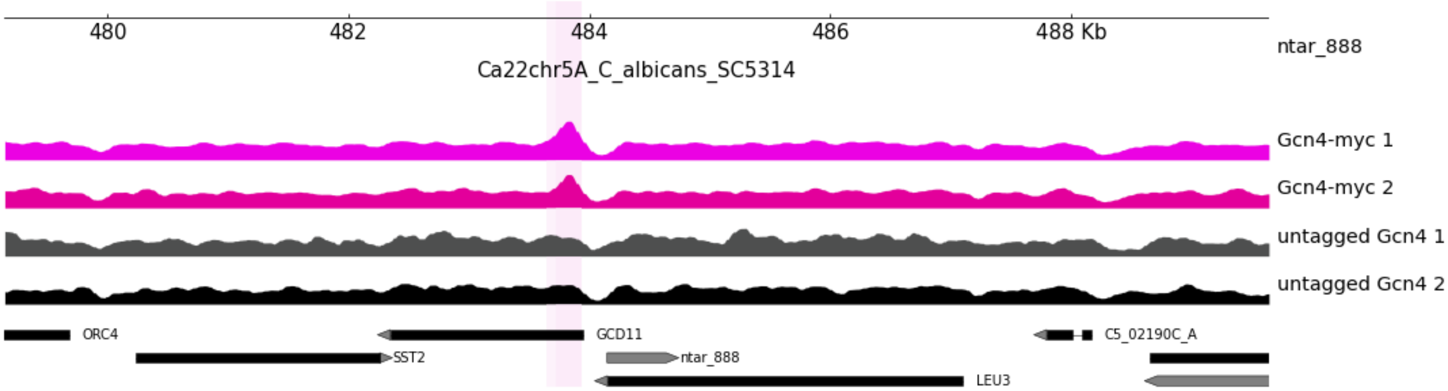


Fold Change: 1.8 MRF1 Ca22chr1A C albicans SC5314:2557562-2568638

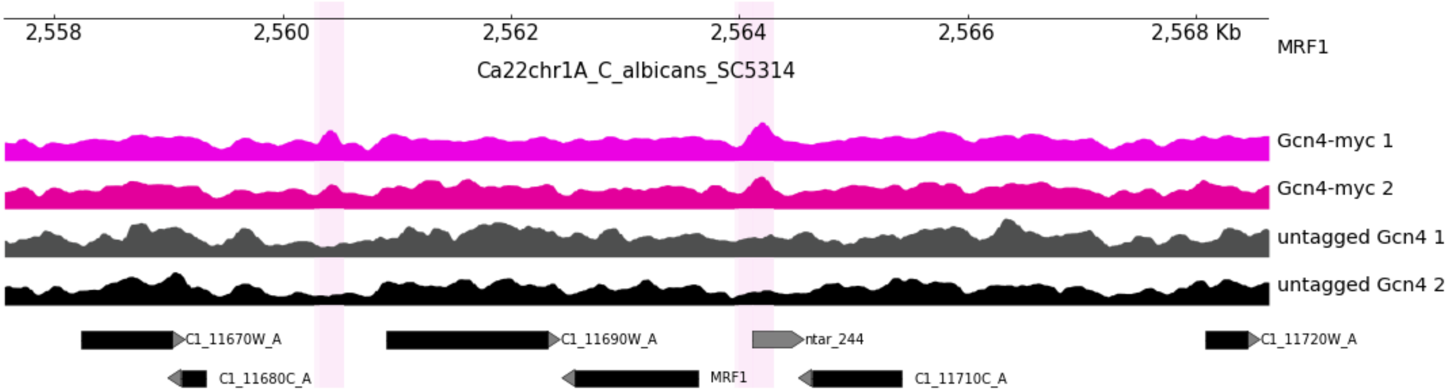


Fold Change: 1.8 OPT1 Ca22chrRA C albicans SC5314:435890-448238

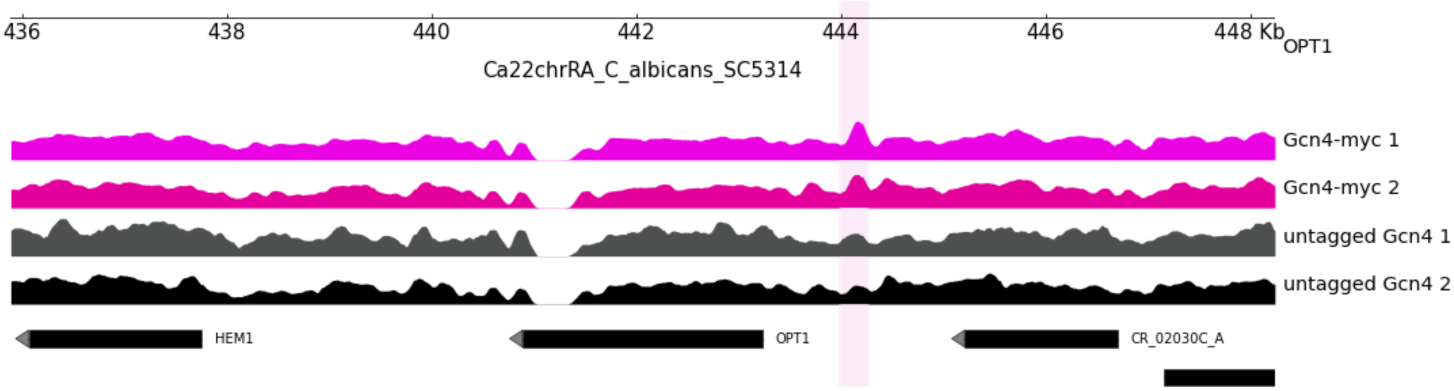

Fold Change: 1.8 UGA6-orf19.5821 Ca22chr2A C albicans SC5314:565077-576708

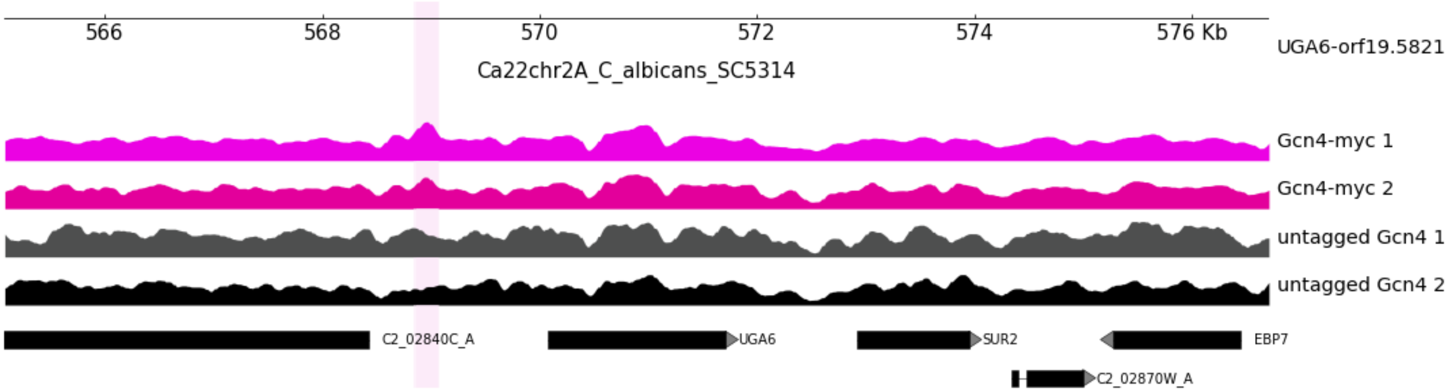


Fold Change: 1.7 orf19.2498 Ca22chr3A C albicans SC5314:186169-197851

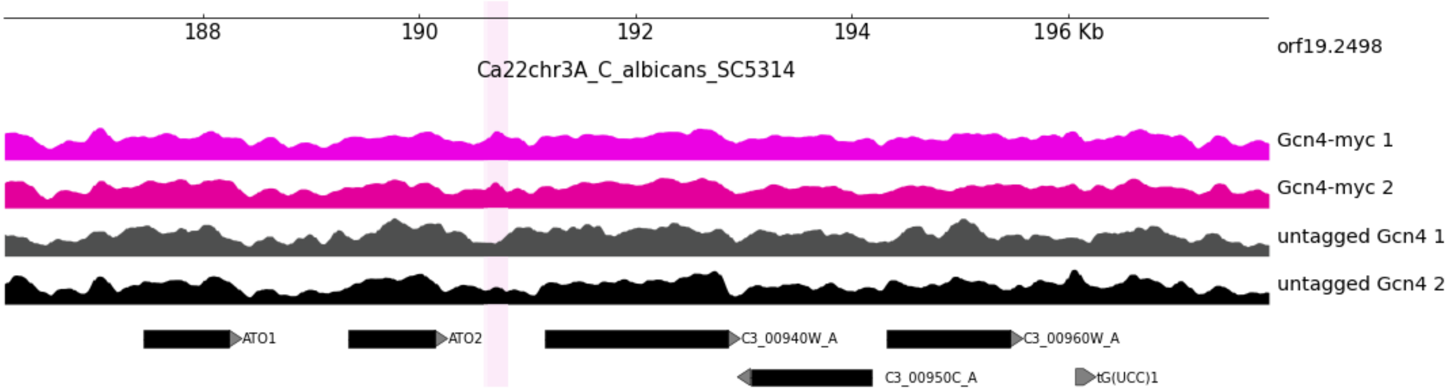


Fold Change: 1.7 orf19.4550 Ca22chr1A C albicans SC5314:356029-367927

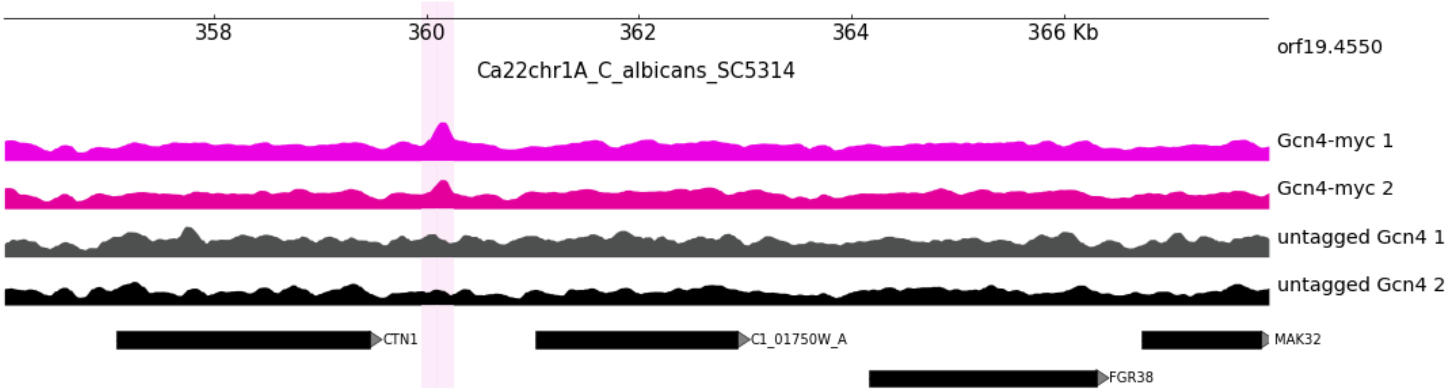


Fold Change: 1.7 RBF1 Ca22chr6A C albicans SC5314:581394-592995

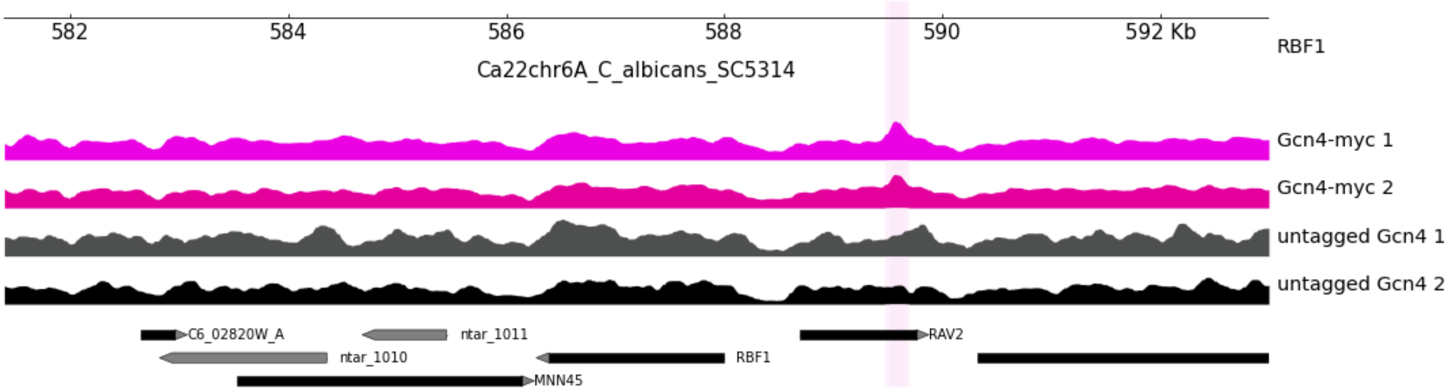

Fold Change: 1.7 THR1 Ca22chr5A C albicans SC5314:141709-152779

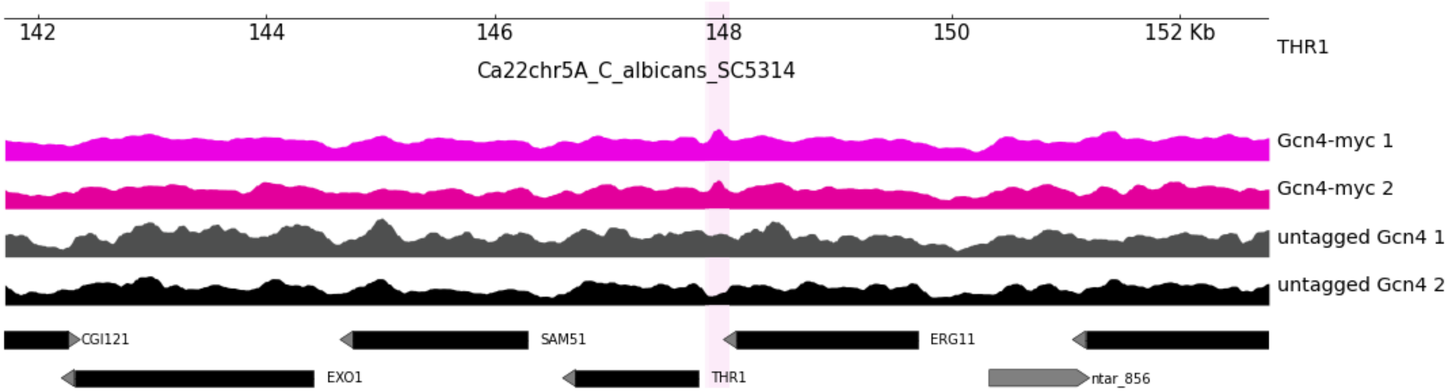


Fold Change: 1.7 orf19.4253 Ca22chr5A C albicans SC5314:533877-546219

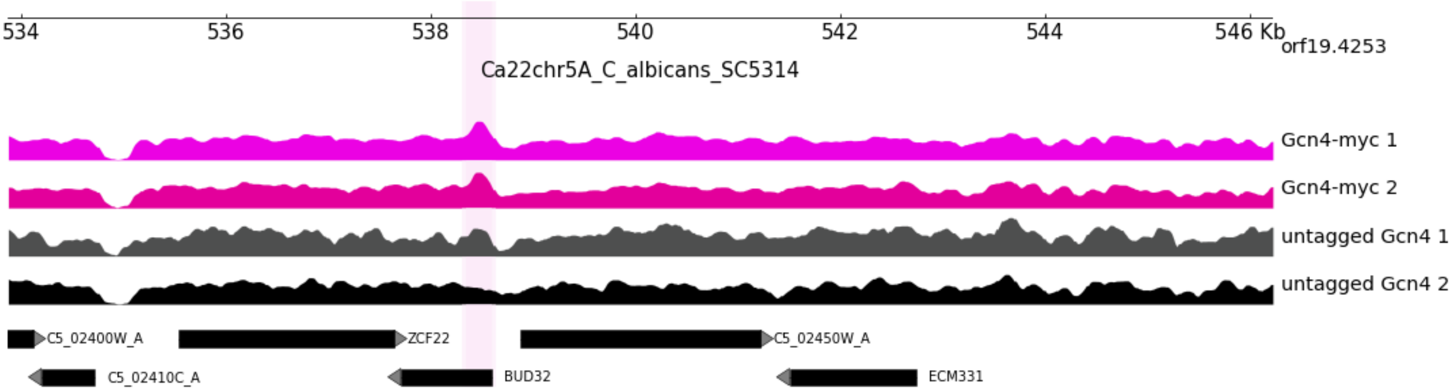


Fold Change: 1.6 orf19.2851 Ca22chrRA C albicans SC5314:673890-684966

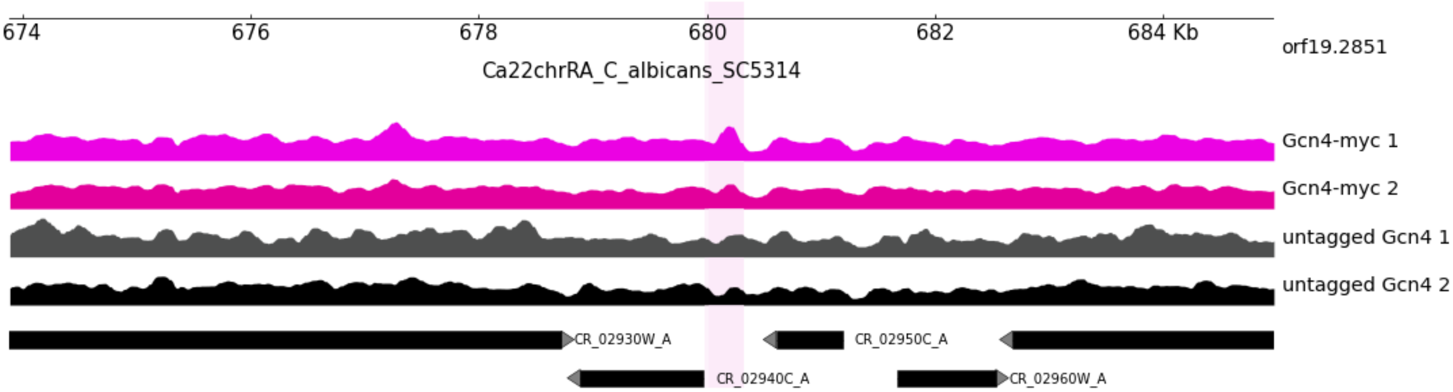


Fold Change: 1.6 COB Ca22chrM C albicans SC5314:18997-29389

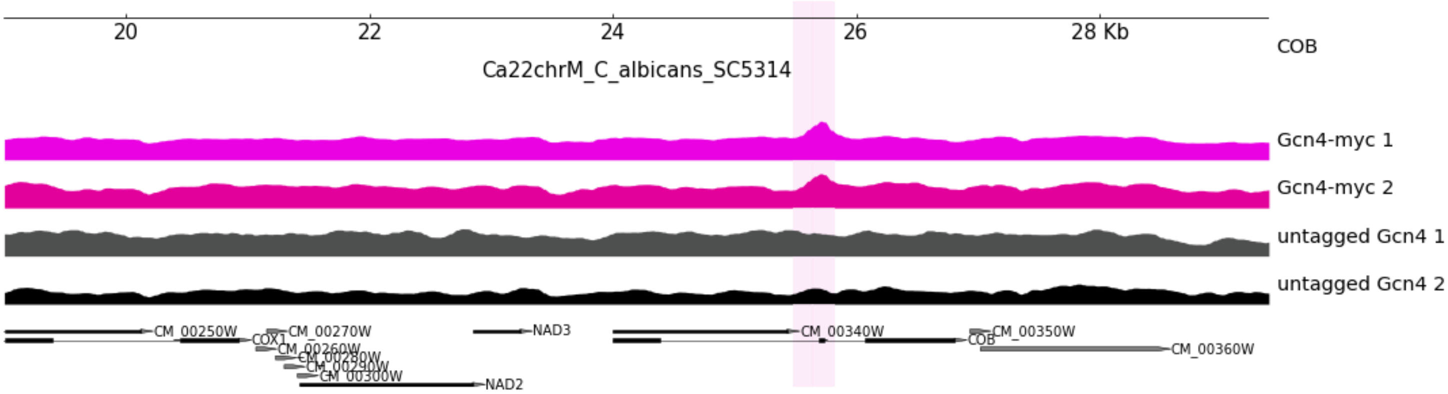

Fold Change: 1.5 orf19.3264.1-ntar 1170 Ca22chrRA C albicans SC5314:201330-211491

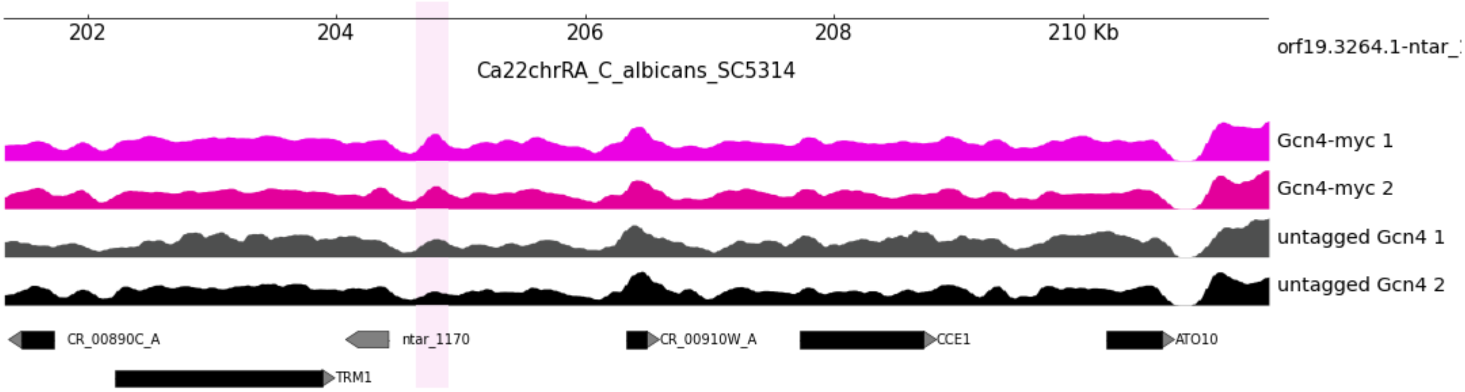


Fold Change: 1.5 orf19.4726 Ca22chr1A C albicans SC5314:1890263-1900835

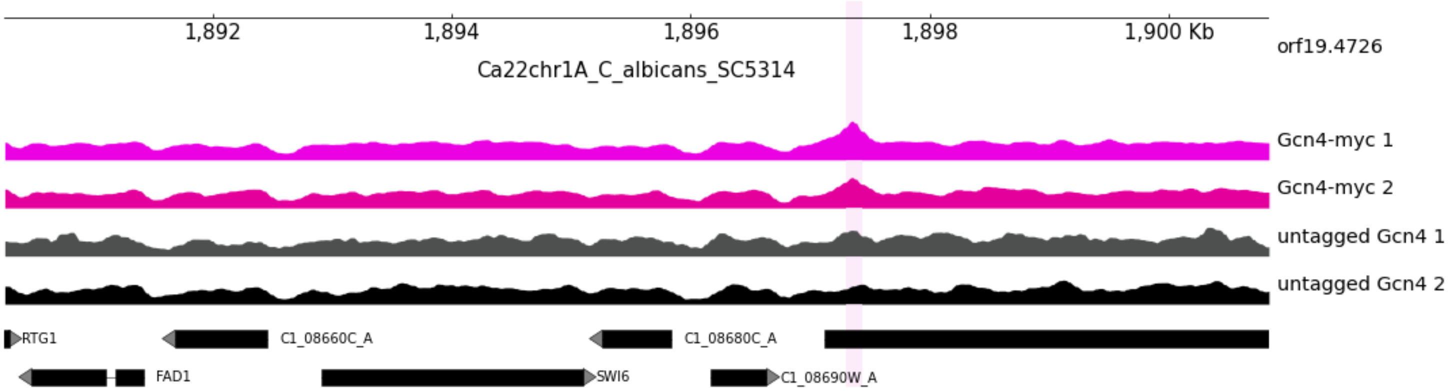


Fold Change: 1.4 FGR41-orf19.4911 Ca22chr1A C albicans SC5314:2296147-2306896

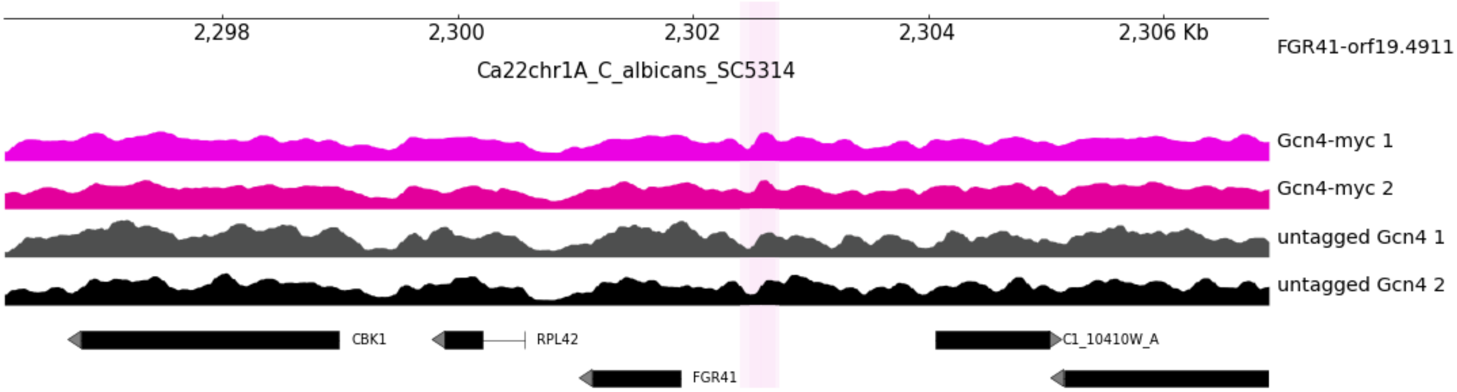


Fold Change: 1.4 ALG6 Ca22chrRA C albicans SC5314:1470521-1482209

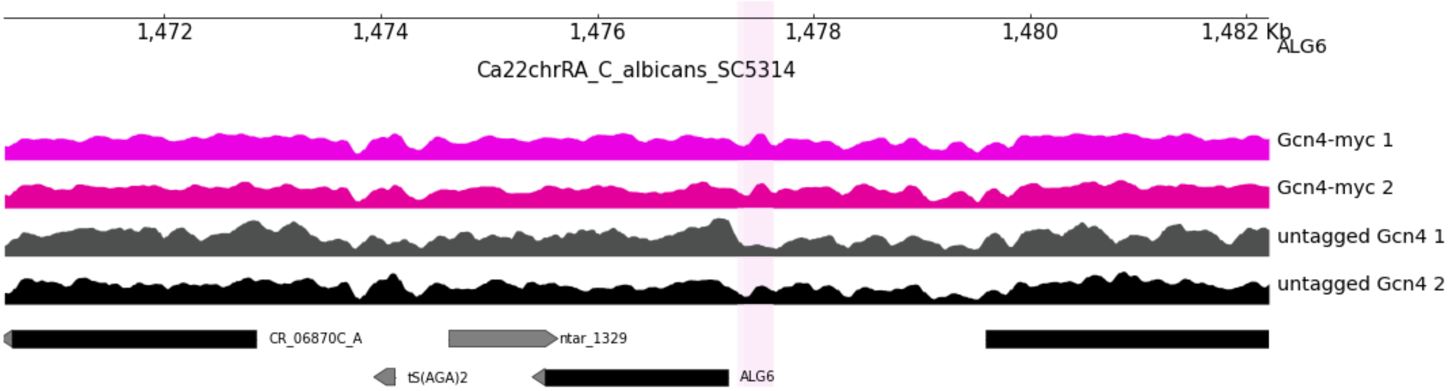

Fold Change: 1.4 CTA2-ntar 7 Ca22chr1A C albicans SC5314:5718-16482

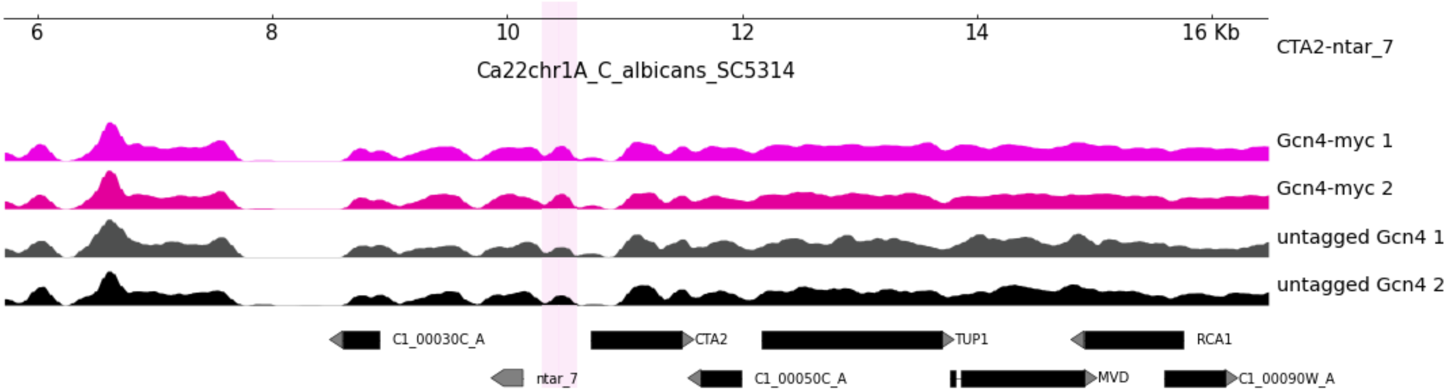


Fold Change: 1.3 ZCF1 Ca22chr3A C albicans SC5314:565179-577692

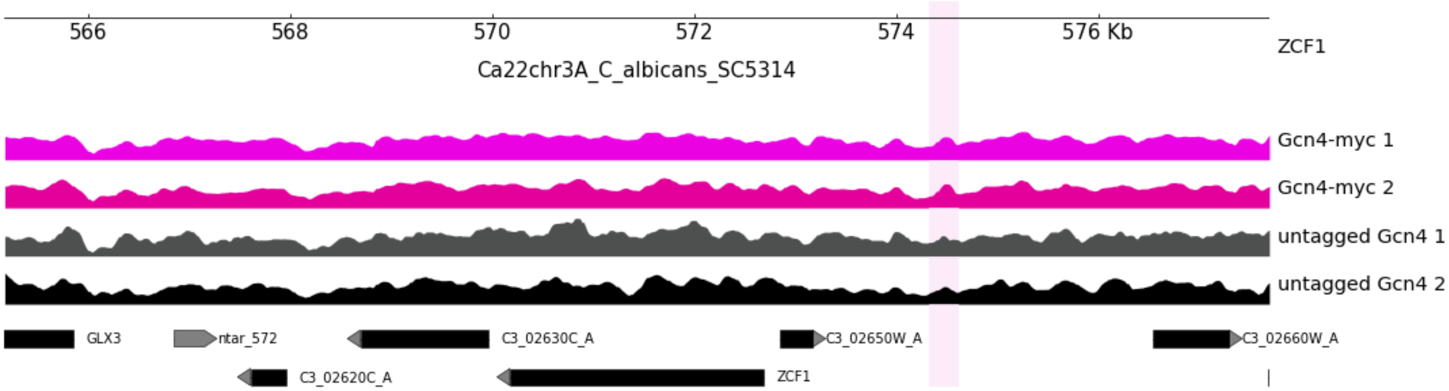


Fold Change: 1.2 orf19.6943 Ca22chr3A C albicans SC5314:782084-792410

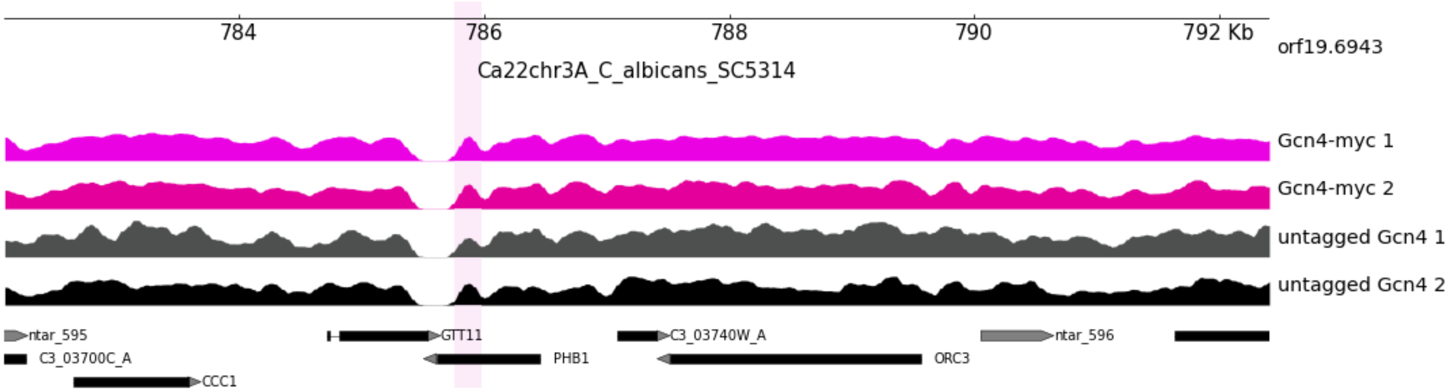


Fold Change: 1.2 orf19.1766-ntar 502 Ca22chr2A C albicans SC5314:2079376-2090578

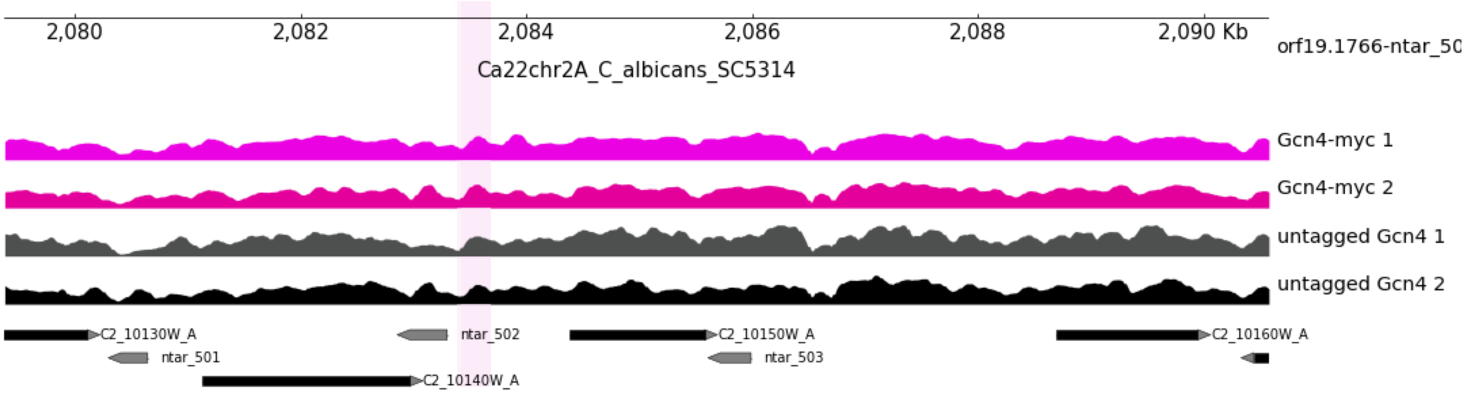

Fold Change: 1.2 ntar 693 Ca22chr3A C albicans SC5314:1788407-1799422

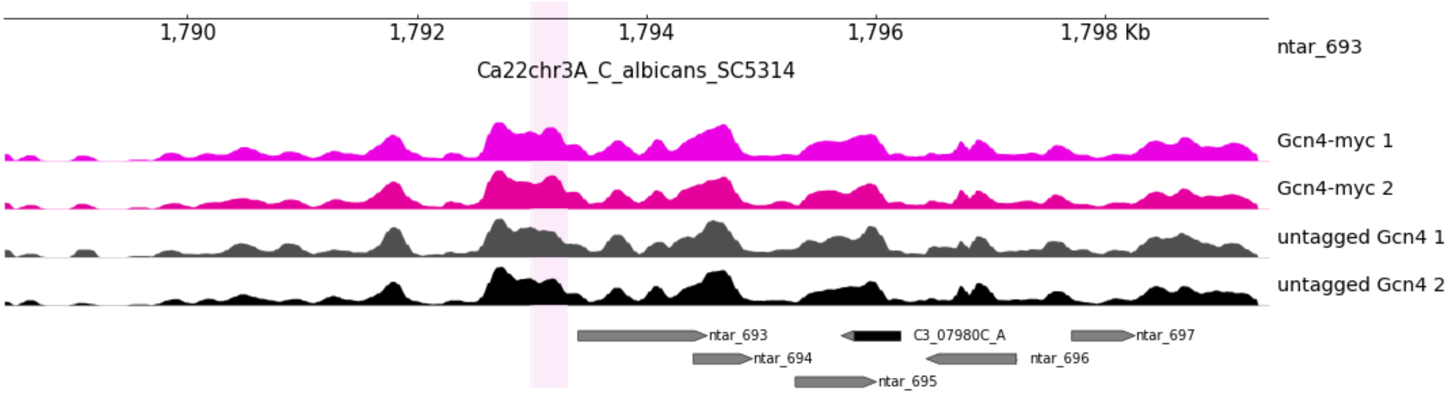


Fold Change: 1.2 ntar 1009-orf19.5541 Ca22chr6A C albicans SC5314:548950-560881

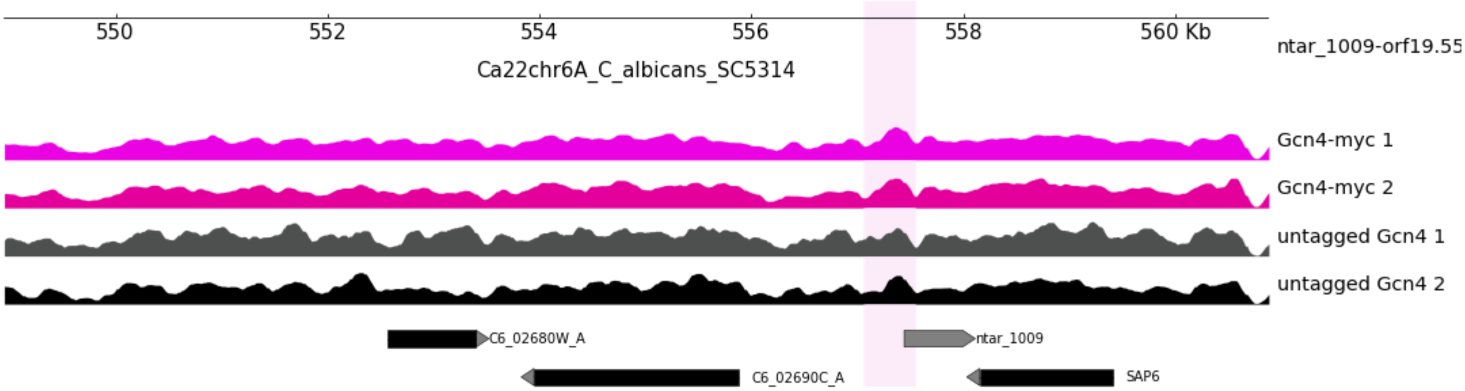


Fold Change: 1.2 orf19.5038-HRQ2 Ca22chr4A C albicans SC5314:806967-821286

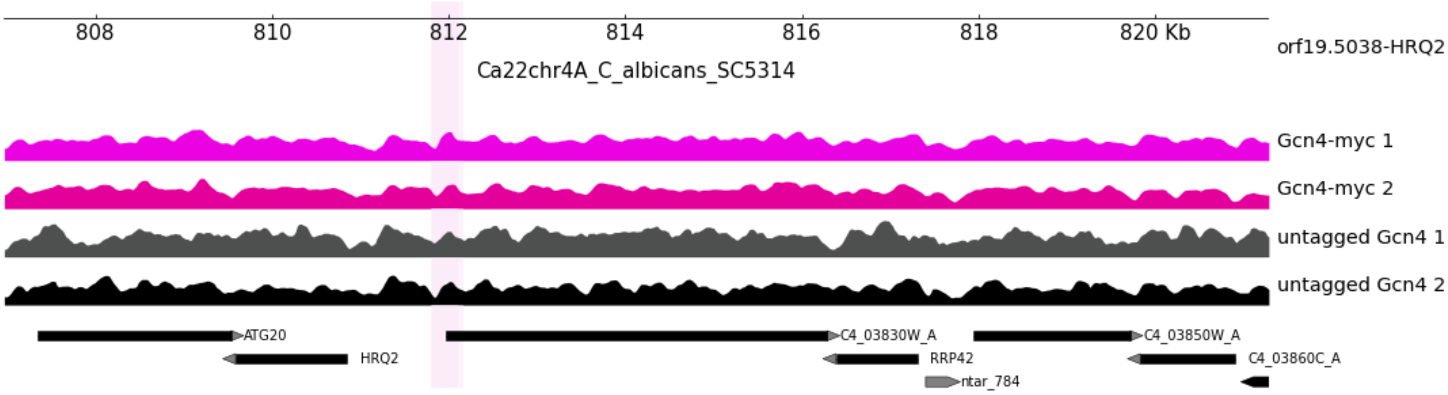


Fold Change: 1.1 orf19.4216 Ca22chr5A C albicans SC5314:468498-478878

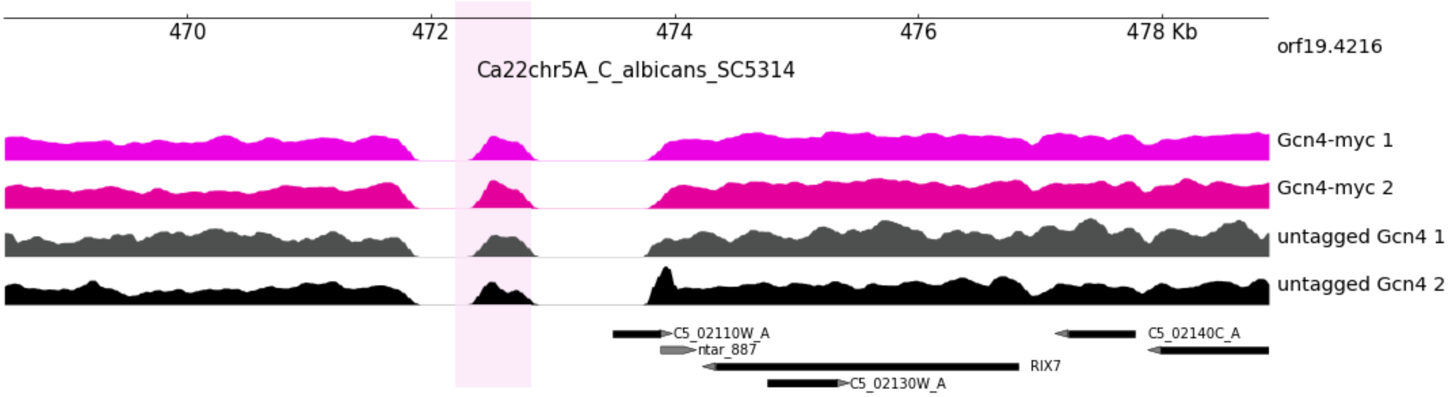

Fold Change: 1.1 orf19.5627 Ca22chr6A C albicans SC5314:707164-718267

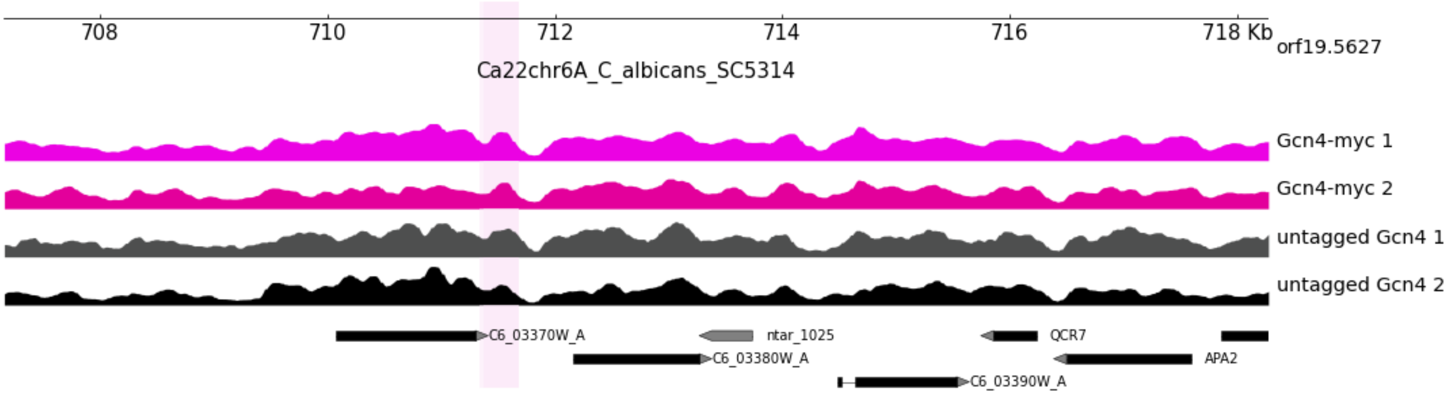


Fold Change: 1.1 orf19.6079-C1 00240C A Ca22chr1A C albicans SC5314:37605-48504

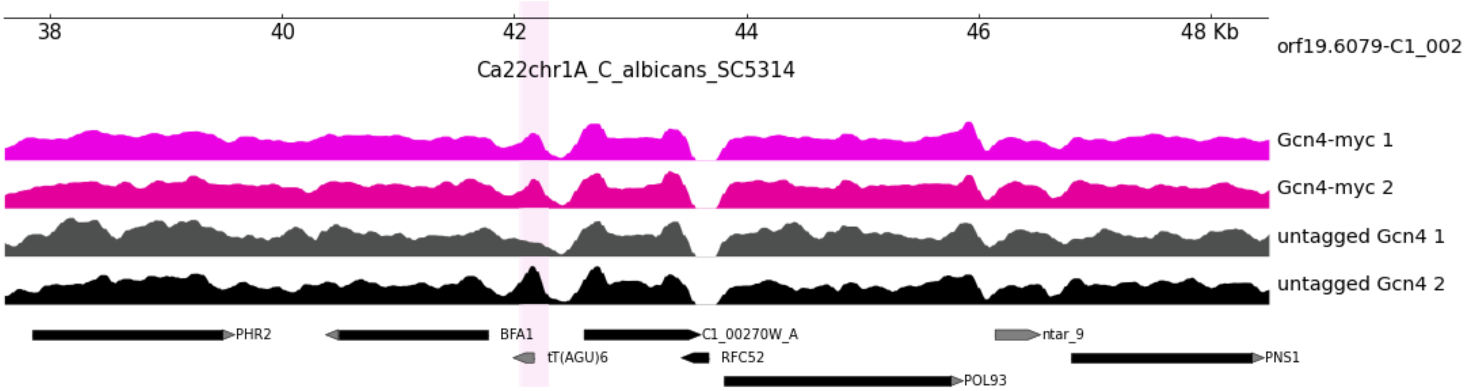


Fold Change: 1.0 ASF1-orf19.612 Ca22chrRA C albicans SC5314:1703819-1714559

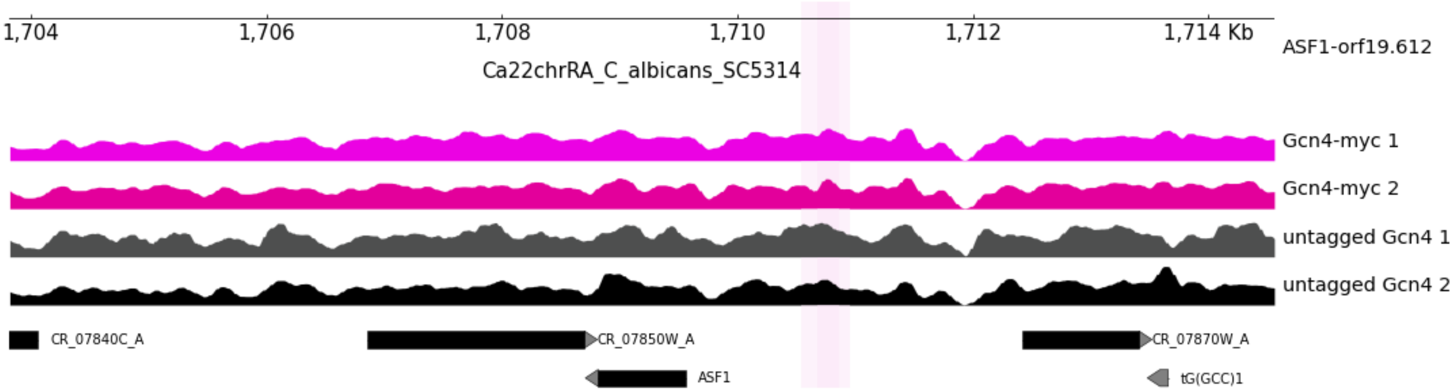


Fold Change: 1.0 orf19.6079-C1 00240C A Ca22chr1A C albicans SC5314:37605-48504

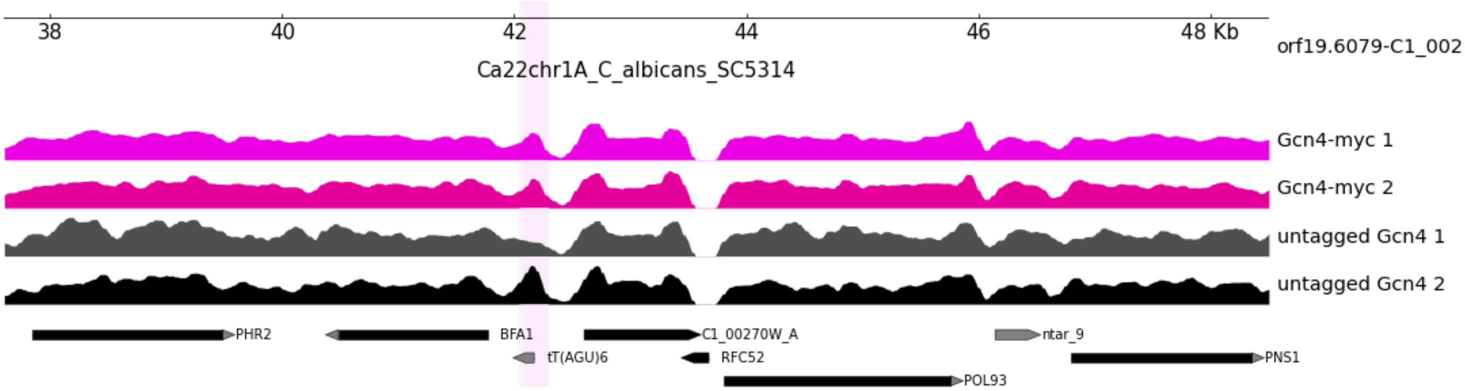

Fold Change: 1.0 ntar 384-C2 04890C A Ca22chr2A C albicans SC5314:1018950-1029021

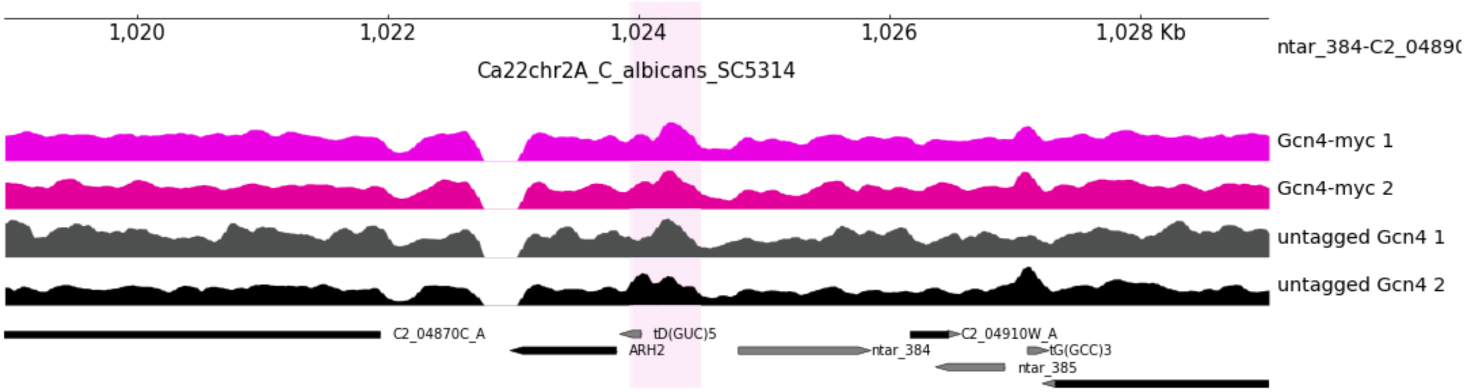


Fold Change: 1.0 orf19.3100 Ca22chr4A C albicans SC5314:1557965-1571078

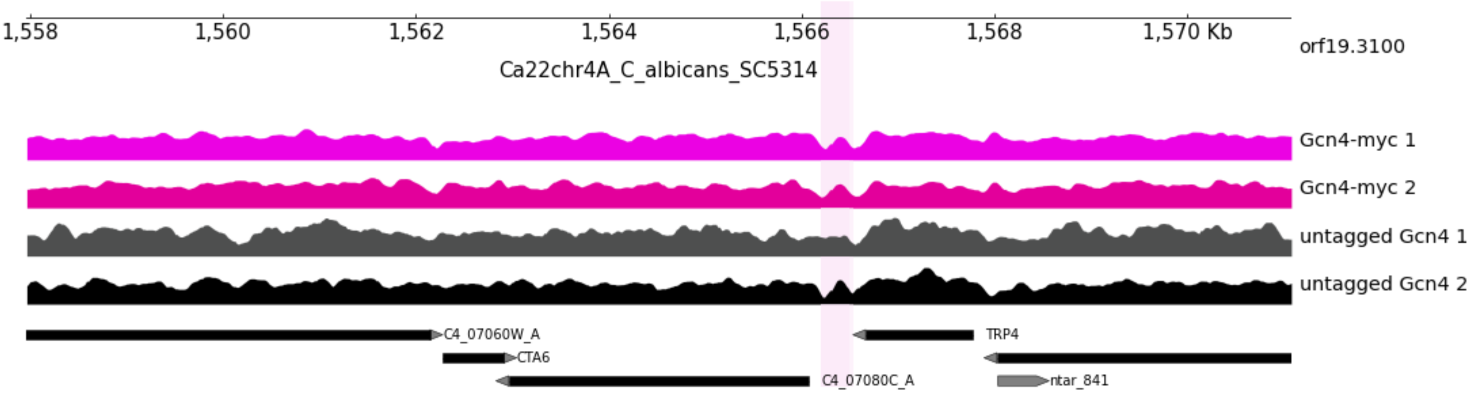


Fold Change: 0.8 FGR6-4 Ca22chr2A C albicans SC5314:2146459-2157994

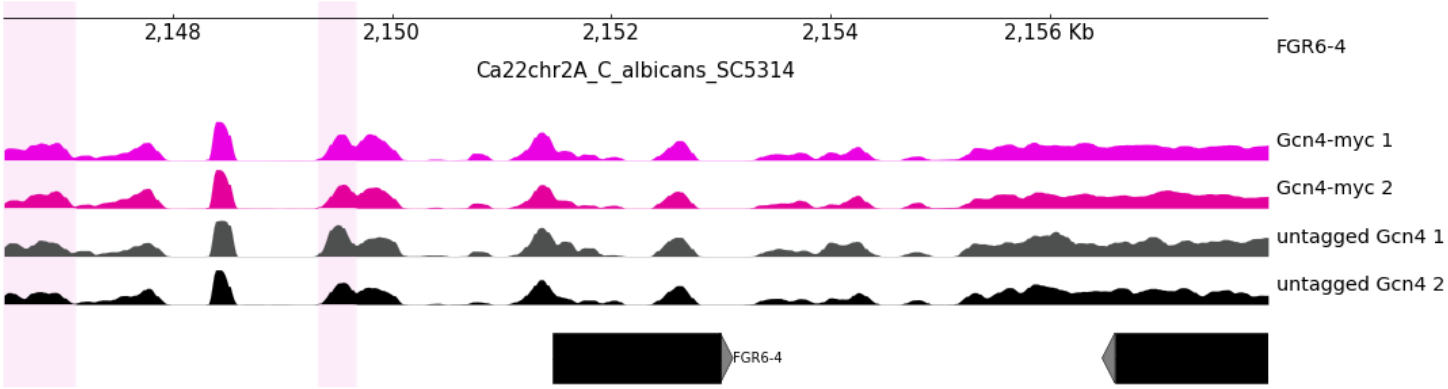
