## Supplementary Materials for "A recently evolved peptide motif in the yeast Gcn4 transcriptional regulator adds a new function while preserving its ancestral role"


Megan E. Garber et al.
*Corresponding author. Alexander D. Johnson: ajohnson@cgl.ucsf.edu


**This PDF file includes:**

Figs. S1 to S18
Table S1
Figs. M1 to M8

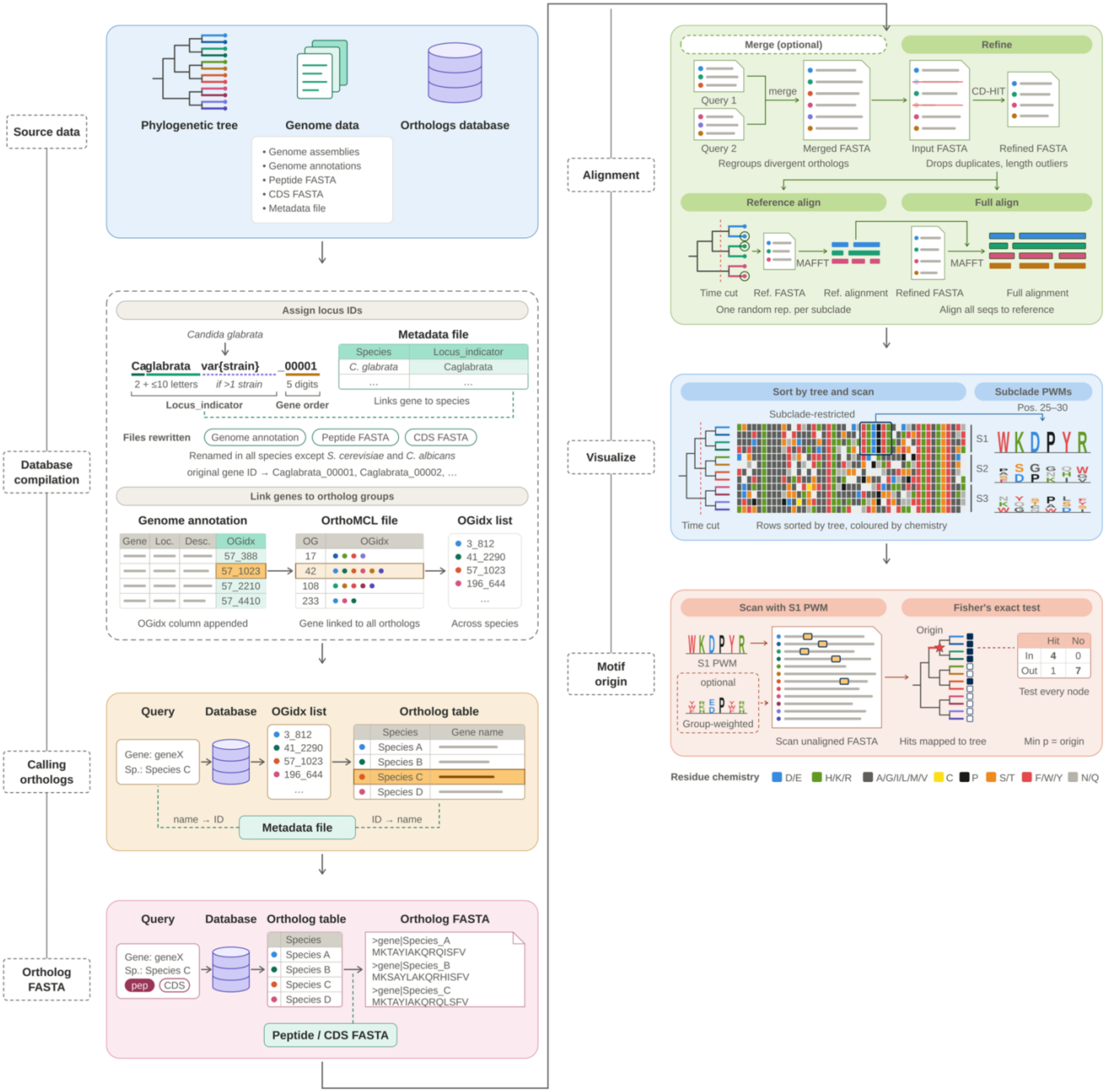



**Fig. S1: *Detailed overview of the analysis pipeline for detecting SLiMs.*** Detailed overview of the method for building a database, retrieving orthologs, aligning proteins, and discovering regions of clade-restricted conservation (see materials and methods for details).

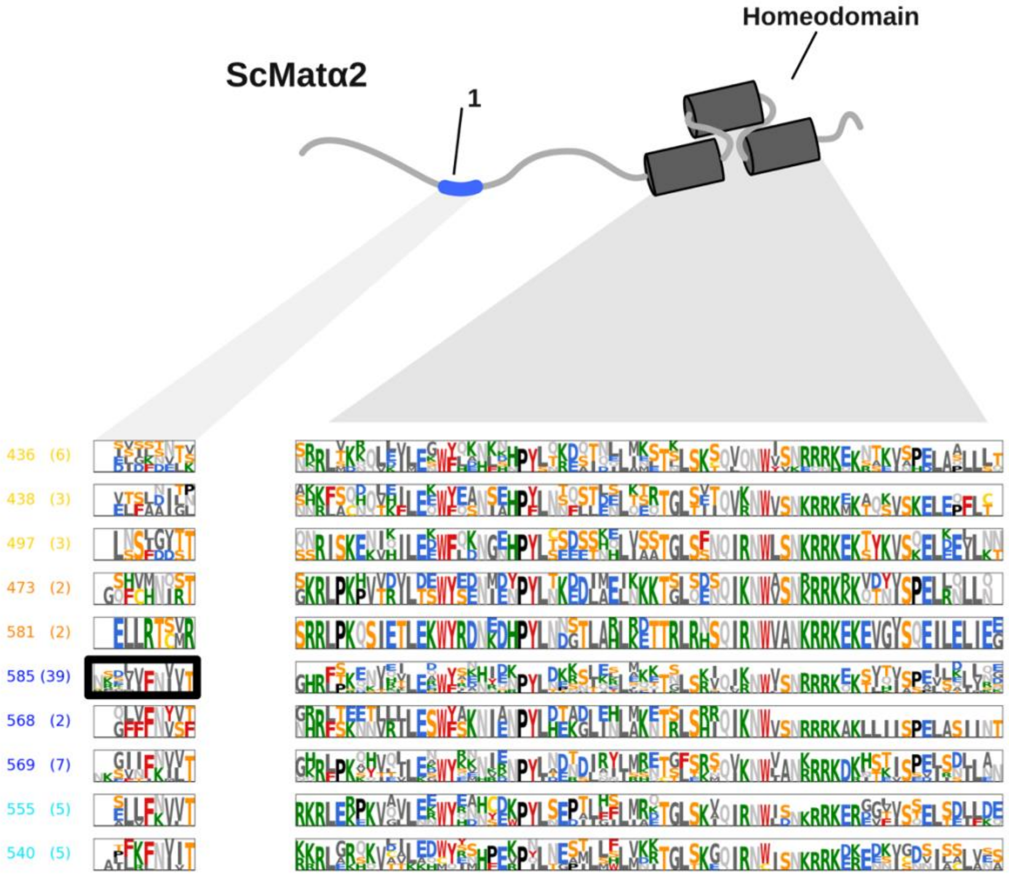


**Fig. S2: *Evolution of MATα2 SLiM summarized with position weight matrices from collapsed nodes of a phylogenetic tree.*** Cartoon depiction of MATα2 in *S. cerevisiae*. 3 grey cylinders indicate the structured homeodomain and the grey squiggly line represents the intrinsically disordered region (IDR). The SLiM that lies at coordinates 110-120 in *S. cerevisiae* is indicated as a bold blue segment (“1”) within the IDR. Below each highlighted region are position weight matrices (PWM) generated from species that shared a common ancestor at least 100 million years ago. The numbers to the left of each PWM indicate the name of the collapsed node from the phylogenetic tree with the number of strains represented in each PWM indicated in parentheses. Motif 1 from node 585 (*Saccharomyces* and *Nakaseomyces*) is highlighted by a box.

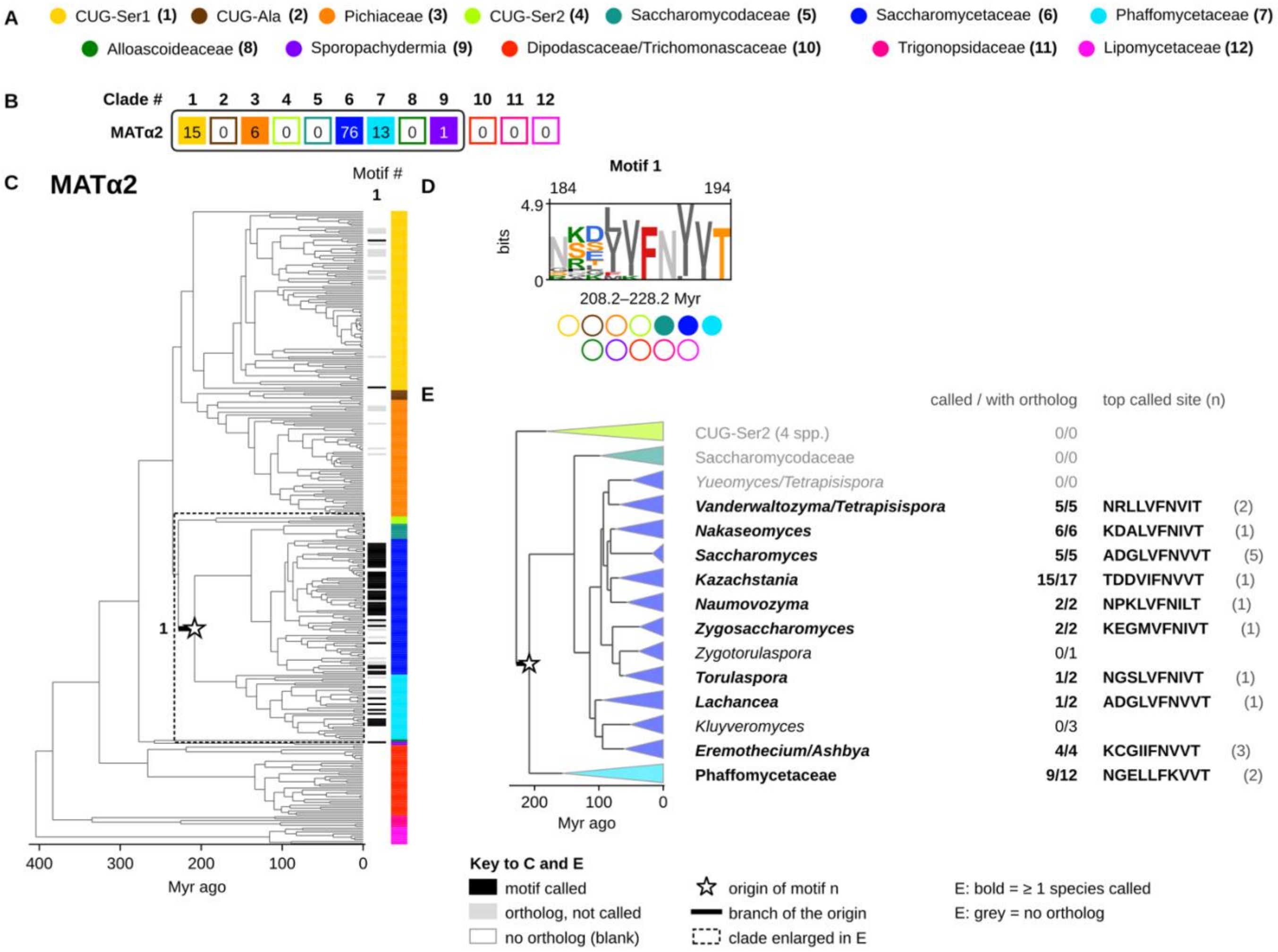



**Fig. S3: *Identifying a previously studied SLiM in MATα2 orthologs.*** **(A)** Key for the 12 major clades. **(B)** Ortholog summary showing how many MATα2 orthologs were tested within each major clade. **(C)** A phylogenetic tree with the presence or absence of motif 1 indicated to the right. The star indicates the calculated origin of the motif. **(D)** The position weight matrix for Motif 1, derived from phylogenetically guided alignment, extracted from node 585 (*Saccharomyces* and *Nakaseomyces*) on the phylogenetic tree. The coordinates of the motif in the alignment are displayed as the positional boundaries of the motif. Below the motif, the origin time interval is displayed in million years (Myr). Each colored circle represents a major clade, the circle representing each major clade is filled if the motif's origin was found to be above or nested within that clade. **(E)** A zoomed subset of the phylogenetic tree focusing on the species that lie within and just outside the origin of motif 1, which is indicated with a star. The species name and sequence of the best site match are indicated for each protein.

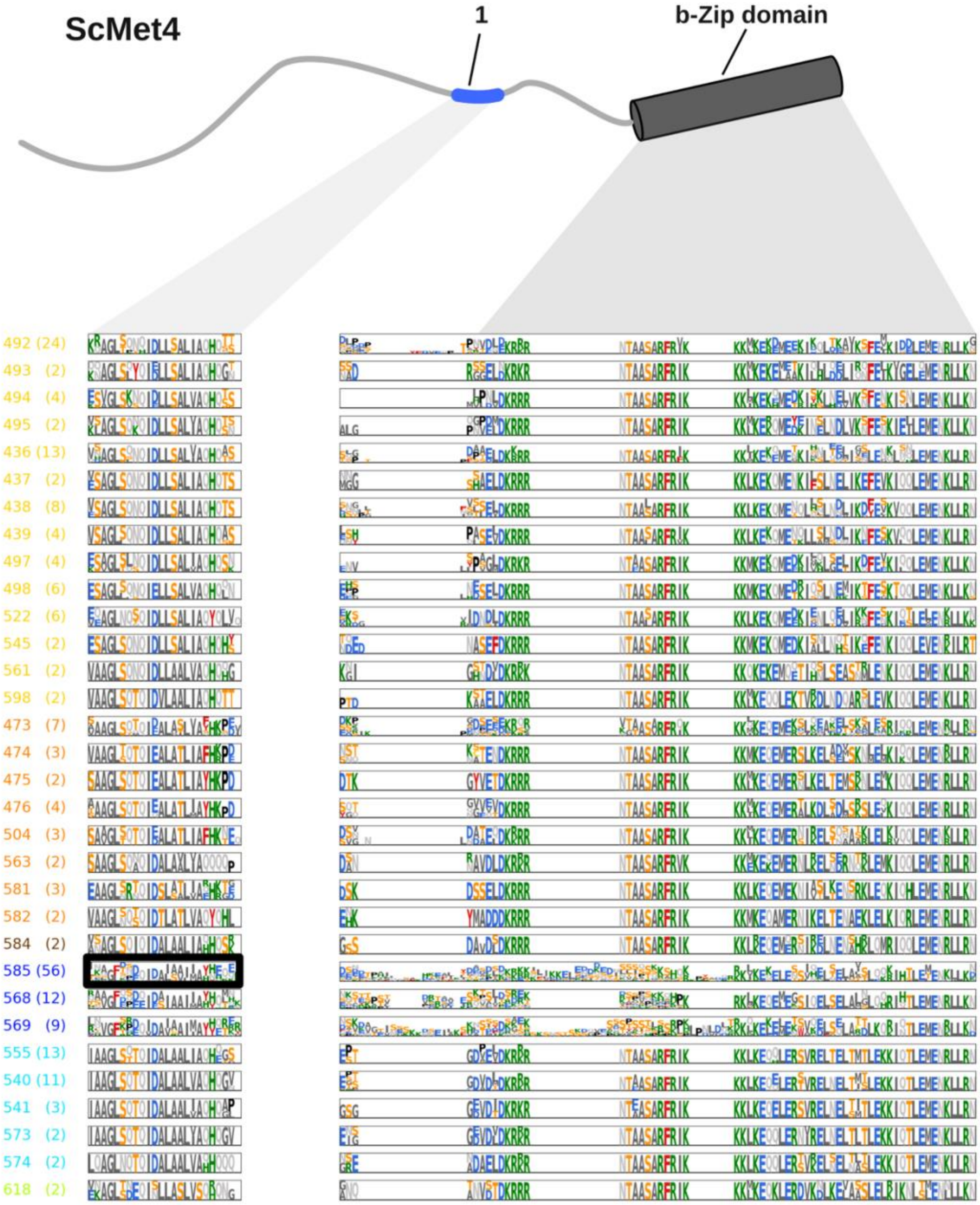


**Fig. S4: *Evolution of Met4 SLiM summarized with position weight matrices from collapsed nodes of a phylogenetic tree.*** Cartoon depiction of Met4 in *S. cerevisiae*. A grey cylinder indicates the structured bZip domain and a grey squiggly line represents the IDR. The SLiM that lies at coordinates 375-403 in *S. cerevisiae* is indicated as a bold blue segment (“1”) within the IDR. Below each highlighted region are PWMs generated from species that shared a common ancestor at least 100 million years ago. The numbers to the left of each PWM indicate the name of the collapsed node from the phylogenetic tree with the number of strains represented in each PWM indicated in parentheses. Motif 1 from node 585 (*Saccharomyces* and *Nakaseomyces*) is highlighted by a box.

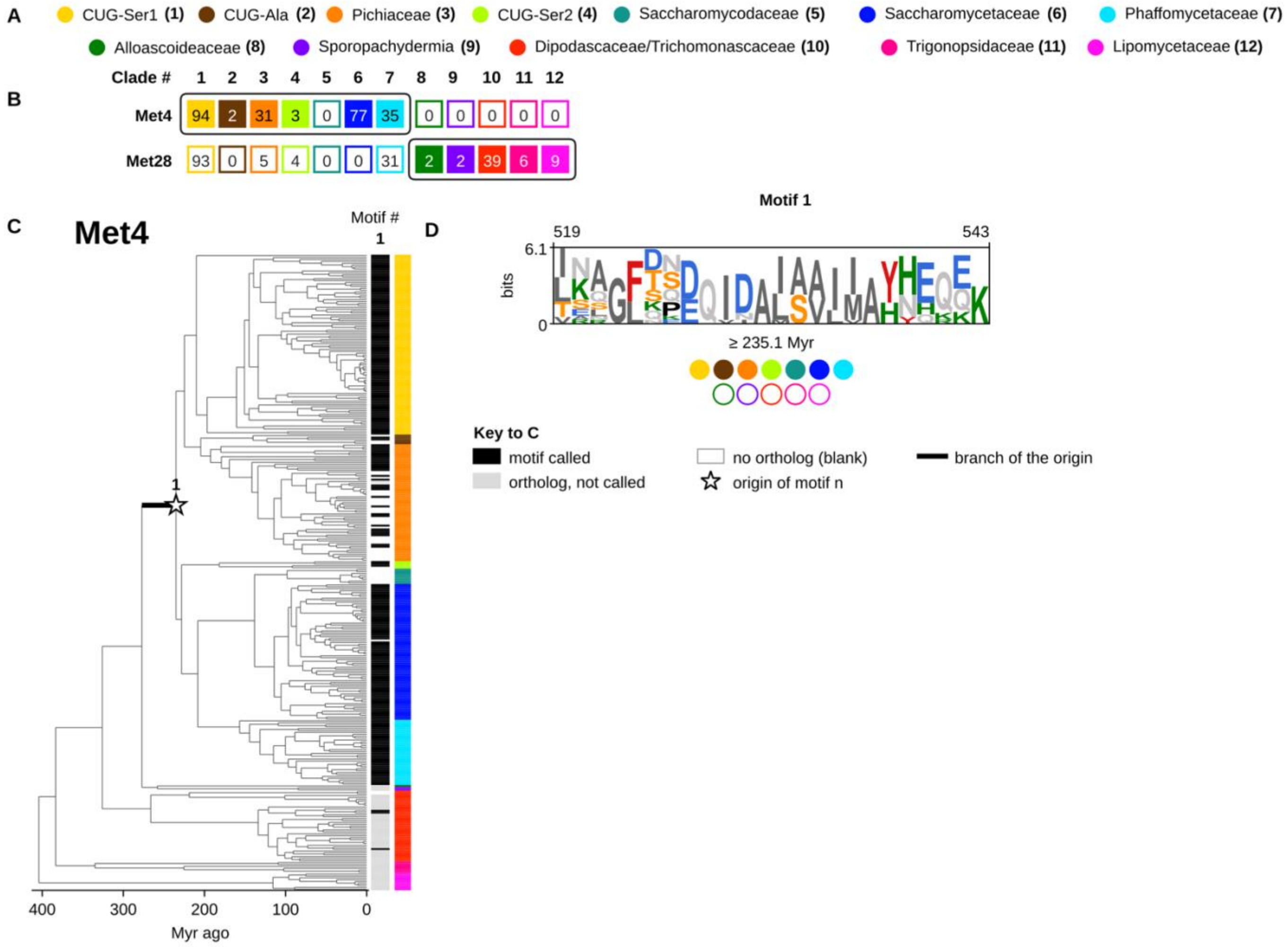



**Fig. S5: *Identifying a previously studied SLiM in Met4 orthologs*. (A)** A key for the 12 major clades. **(B)** Ortholog summary showing how many Met4 and Met28 orthologs were tested within each major clade. Boxes around the major clades for Met4 and Met28 indicate which group of orthologs were included in the motif scan and origin test. We included Met28 orthologs because Met4 diverged from Met28 approximately 250 million years ago and we needed to evaluate whether the motif was present before the split. **(C)** A phylogenetic tree with the presence or absence of motif 1 indicated to the right. The star indicates the calculated origin of the motif. **(D)** The position weight matrix for Motif 1, derived from phylogenetically guided alignment, extracted from node 585 (*Saccharomyces* and *Nakaseomyces*) on the phylogenetic tree. The coordinates of the motif in the alignment are displayed as the positional boundaries of the motif. Below the motif, the origin time interval is displayed in million years (Myr). Each colored circle represents a major clade, the circle representing each major clade is filled in if the motif’s origin was found to be above or nested within that clade.

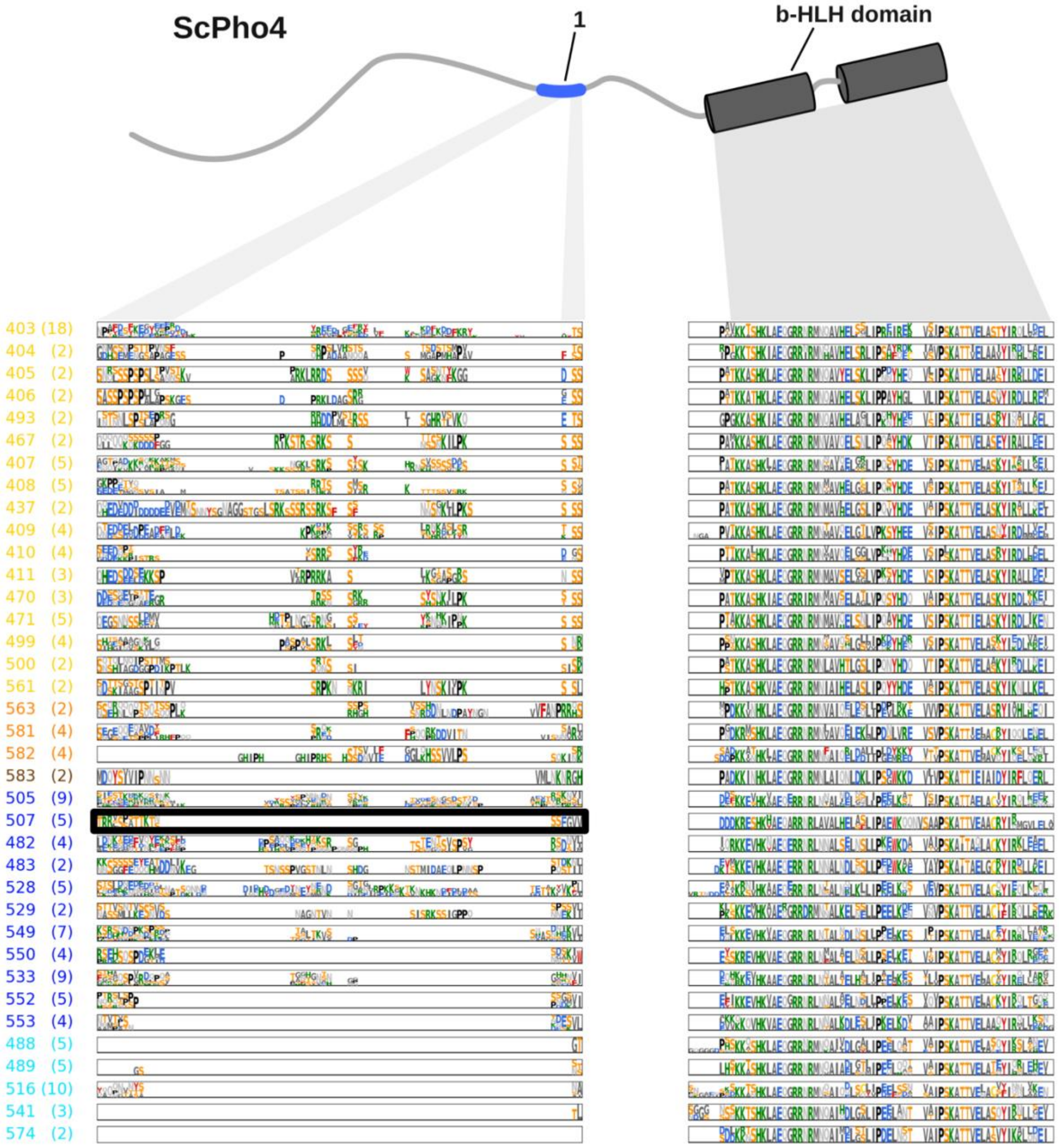


**Fig. S6: *Evolution of Pho4 SLiM summarized with position weight matrices from collapsed nodes of a phylogenetic tree.***Cartoon depiction of Pho4 in *S. cerevisiae*. Two grey cylinders indicates the structured bHLH domain and a grey squiggly line represents the IDR. The SLiM that lies at coordinates 200-218 in *S. cerevisiae* is indicated as a bold blue segment (“1”) within the IDR. Below each highlighted region are PWMs generated from species that shared a common ancestor at least 70 million years ago. The numbers to the left of each PWM indicate the name of the collapsed node from the phylogenetic tree with the number of strains represented in each PWM indicated in parentheses. Motif 1 from node 507 (*Saccharomyces, sensu stricto*) is highlighted by a box.

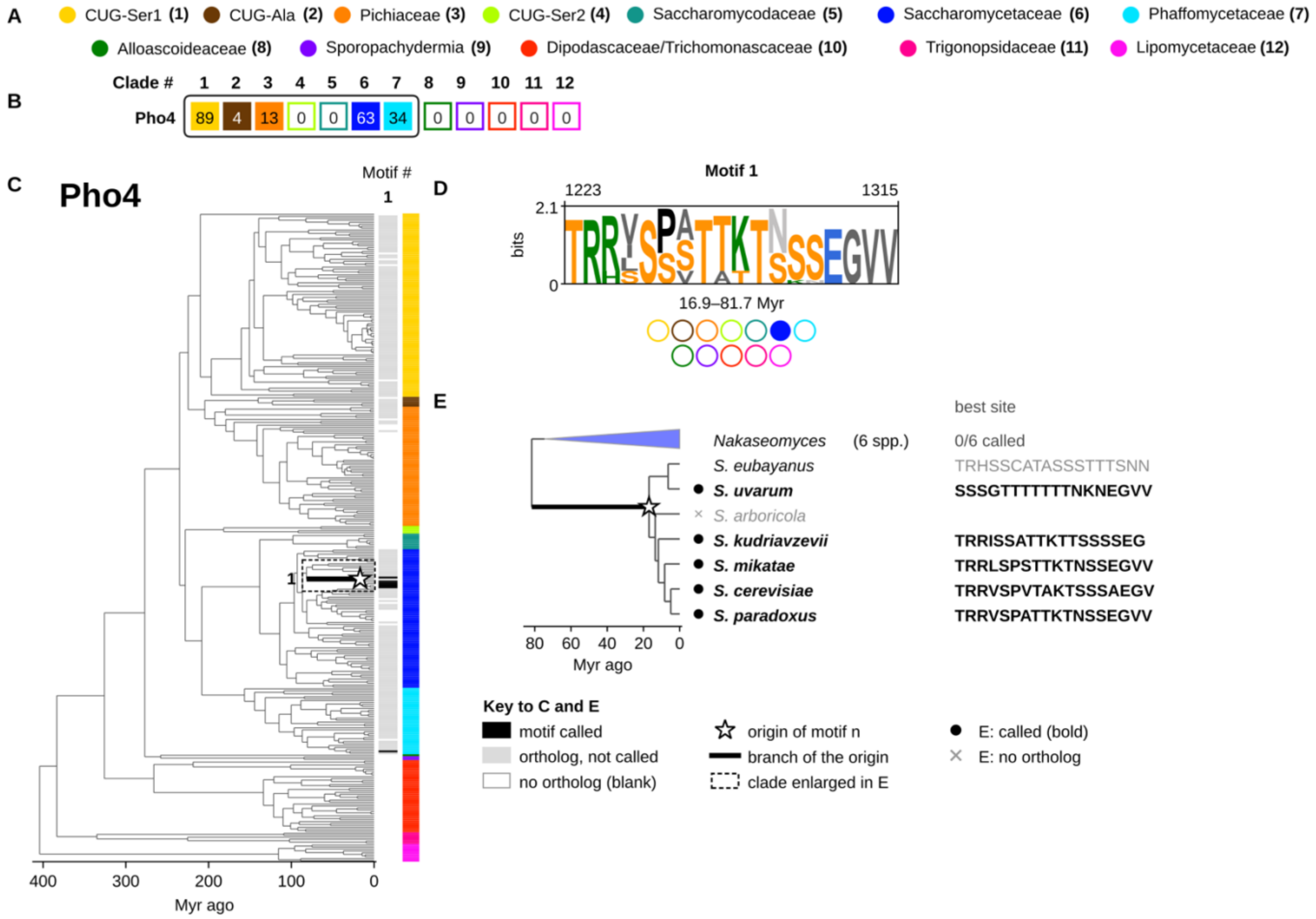


**Fig. S7: *Identifying a previously studied SLiM in Pho4 orthologs*. (A)** A key for the 12 major clades. **(B)** Ortholog summary showing how many Pho4 orthologs were tested within each major clade. **(C)** A phylogenetic tree with the presence or absence of motif 1 indicated to the right. The star indicates the calculated origin of the motif. **(D)** The position weight matrix for Motif 1, derived from phylogenetically guided alignment, extracted from node 507 (*Saccharomyces, sensu stricto*) on the phylogenetic tree. The coordinates of the motif in the alignment are displayed as the positional boundaries of the motif. Below the motif, the origin time interval is displayed in million years (Myr). Each colored circle represents a major clade, the circle representing each major clade is filled in if the motif’s origin was found to be above or nested within that clade. **(E)** A zoomed subset of the phylogenetic tree focusing on the species that lie within and just outside the origin of motif 1, which is indicated with a star. The species name and the sequence of the best site match are indicated for each protein.

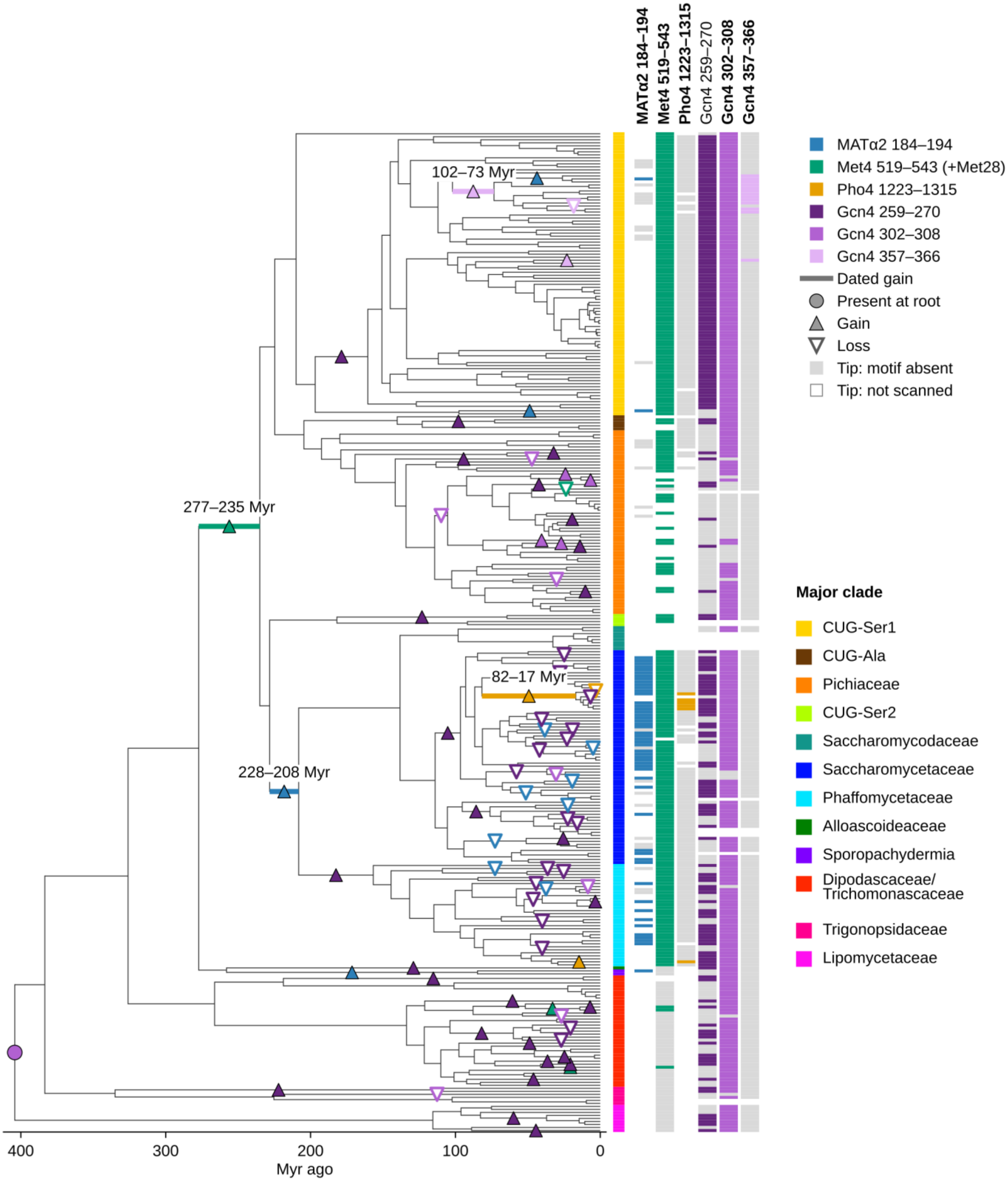


**Fig. S8: *Ancestral reconstruction to determine gains and losses of motifs.*** Gains and losses of MATα2, Met4, Pho4, and Gcn4 motifs as determined by using a maximum-likelihood method with PastML. Gains that are consistent with the origin tests are indicated as a dated gain.

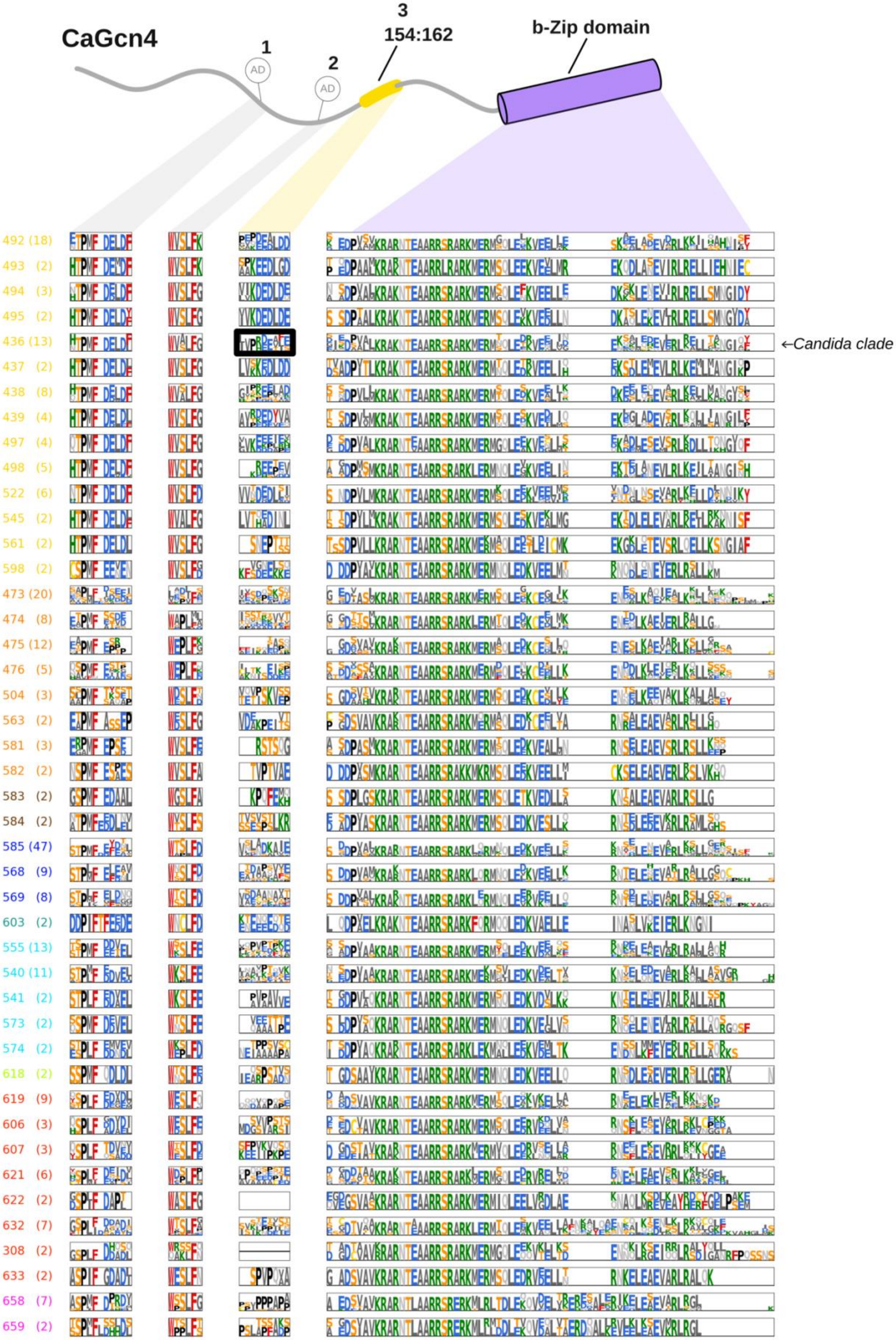


**Fig. S9: *Evolution of the Gcn4 SLiM summarized with position weight matrices from collapsed nodes of a phylogenetic tree.*** Cartoon depiction of Gcn4 in *C. albicans*. A purple cylinder indicates the structured bZip domain and a grey squiggly line represents the IDR. The previously characterized acidic activator domains (AD) are indicated (“1” and “2”). The SLiM that lies at coordinates 154-162 in *C. albicans* is indicated as a bold yellow segment (“3”) within the IDR. Below each highlighted region are PWMs generated from species that shared a common ancestor at least 100 million years ago. The numbers to the left of each PWM indicate the name of the collapsed node from the phylogenetic tree with the number of strains represented in each PWM indicated in parentheses. Motif 3 from node 436 (*Candida* and *Spathasora*) is highlighted by a box.

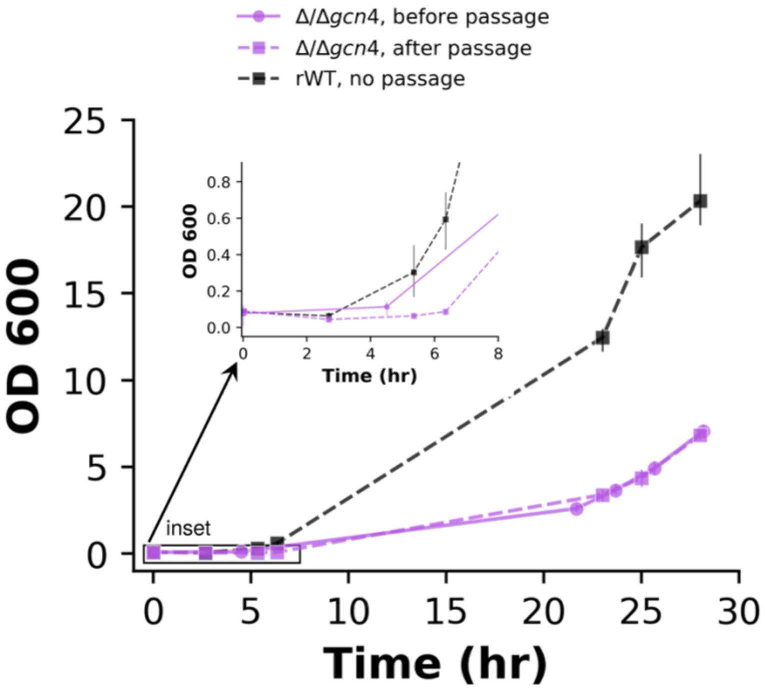


**Fig. S10: Determining the *adaptive growth of a gcn4 knockout in C. albicans.*** Growth curves, as measured by OD600 for a *gcn4* knockout (Δ/Δ *gcn4*) grown in SD without amino acids (purple solid line, circles), the same strain grown in SD without amino acids after it was serially passaged from nutrient deplete media (SD without amino acids) into nutrient replete media (YPD) for 24 hours (purple hashed line, squares), and rWT (Δ/Δ *gcn4* reconstituted by complementation with *C. albicans* Gcn4 from at the endogenous locus) grown in SD without amino acids for comparison (black hashed line, squares). Error bars indicate the standard deviation at each time point (n=3).

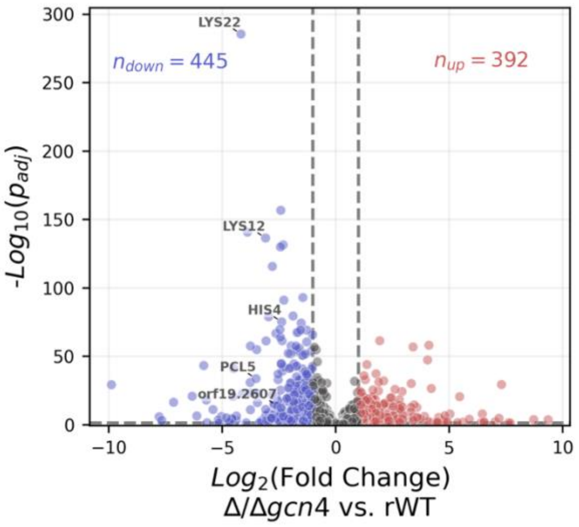


**Fig. S11: *Transcriptional response of a gcn4 knockout in C. albicans.*** Volcano plot for RNAseq with Δ/Δ *gcn4* compared with rWT grown in SD without amino acids. 445 genes are down in Δ/Δ *gcn4* relative to rWT using a $log_2$ fold change cutoff of -1 ($n_{down}$). 392 genes are up in Δ/Δ *gcn4* relative to rWT using a $log_2$ fold change cutoff of 1 ($n_{up}$). Selected genes with known Gcn4 or Gcn4 associated functions (*LYS22*, *LYS12*, *HIS4*, and *PCL5*) and genes discussed in the text (*orf19.2607*) are annotated.

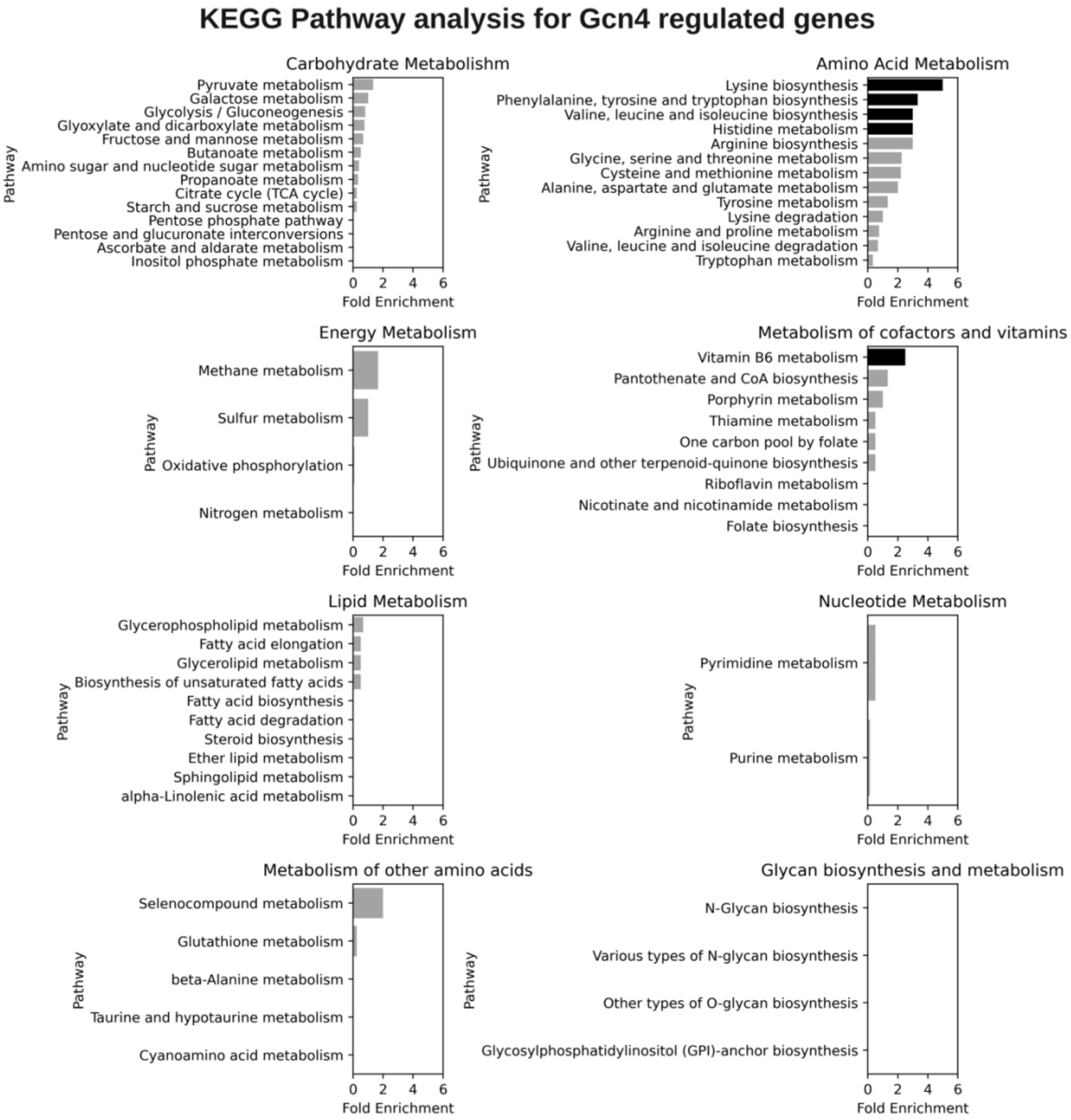


**Fig. S12: *KEGG pathway analysis of the 189 high-confidence Gcn4-regulated genes.*** Each panel represents fold-enrichment (x-axes) for genes in pathways (y-axes) belonging to the KEGG subsystem labeled at the top of the panel. Pathways with significant (Bonferroni correction) fold-enrichment are highlighted in black.

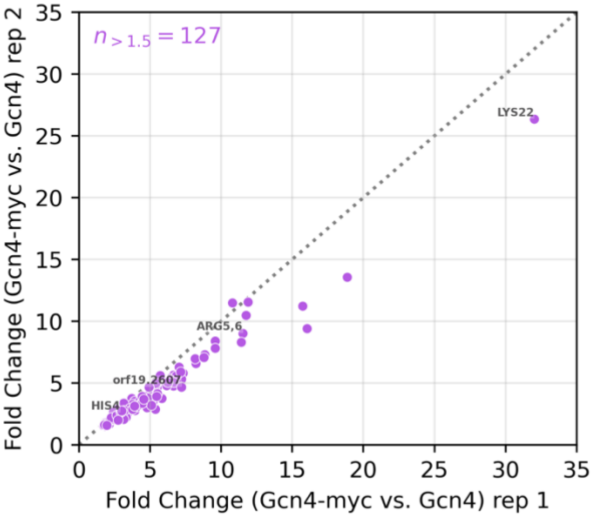


**Fig. S13: *Replicate comparison to determine genes bound by Gcn4 in a ChIP-seq experiment.*** Comparison of fold-change for peaks associated with genes (o) between independently cultured and enriched replicates. Fold-change and associations with genes are defined in Materials and Methods. Only peaks that have a fold-change greater than 1.5 in both replicates (purple; $n_{>1.5}$ = 127 peaks) are displayed. Selected peaks that lie within 1000bp upstream of genes with known Gcn4 or Gcn4 associated functions (*LYS22, HIS4,* and *ARG5,6*) and genes discussed in the text (*orf19.2607*) are annotated.

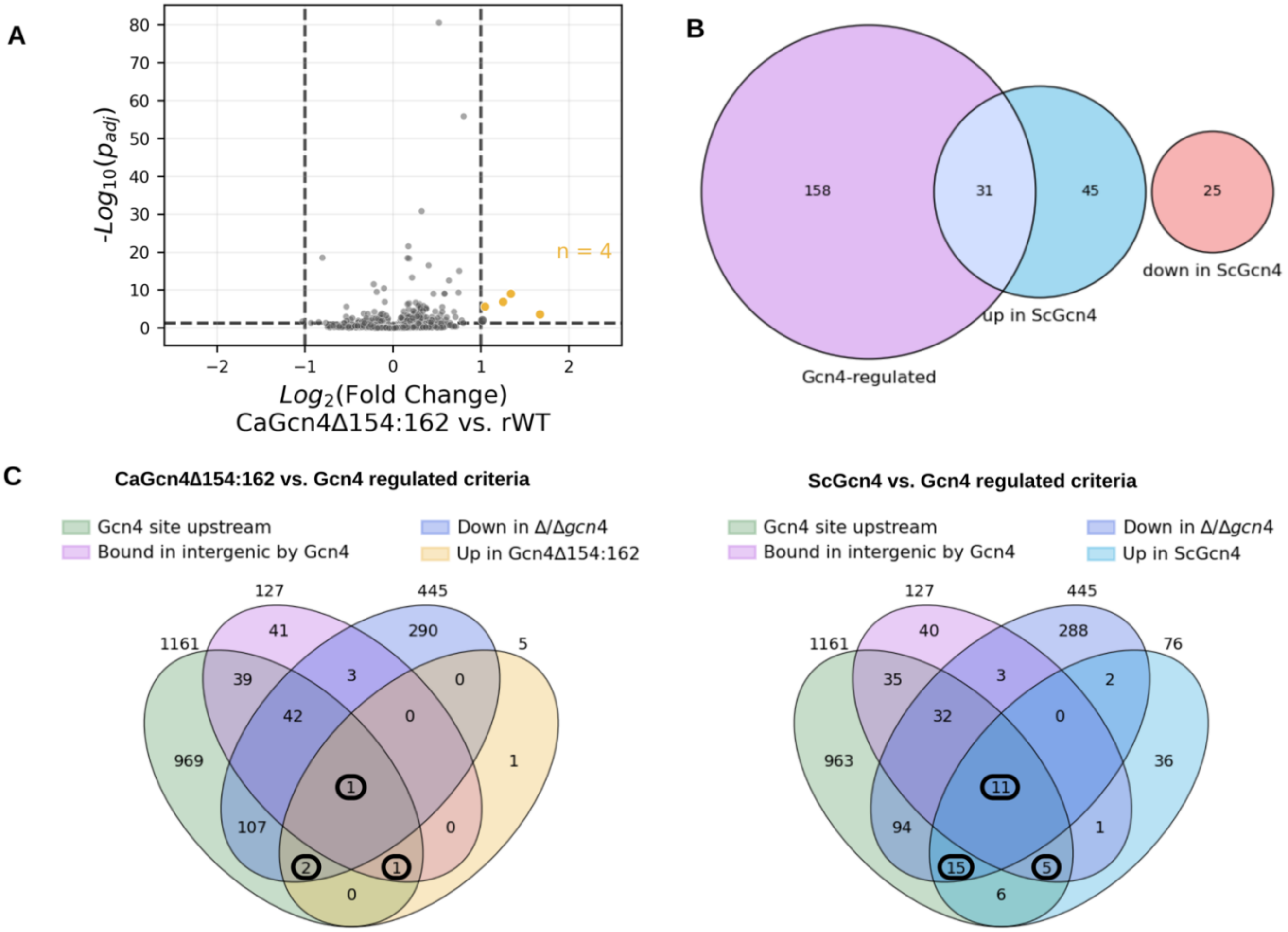


**Fig. S14: *Comparing differentially expressed genes in Gcn4 mutant strains to the 189 high confidence Gcn4-regulated genes.*** **(A)** Extended data from Figure 4A. Volcano plot for RNAseq with CaGcn4Δ154:162 compared with rWT grown in SD without amino acids, showing all data points including those with $Log_{10}(p_{adj})$ values greater than 40. **(B)** Venn diagram of genes determined to be Gcn4-regulated compared to genes with expression that is either up by more than $log_2$ fold change of 1 in ScGcn4 relative to rWT (Figure 4C) (Up in ScGcn4) or down by less than $log_2$ fold change of -1 in ScGcn4 relative to rWT (Figure 4C) (Down in ScGcn4). **(C)** Venn diagrams of genes with a Gcn4 DNA motif within 500bp of the start codon (Gcn4 site upstream), genes that were bound by Gcn4 in the intergenic region (Bound in intergenic by Gcn4), genes with expression down by less than $log_2$ fold change of -1 in *Δ/Δ gcn4* relative to rWT (Down in Δ/Δ gcn4), and genes with expression up by more than $log_2$ fold change of 1 in either CaGcn4Δ154:162 compared with rWT (Figure 4A, Up in CaGcn4Δ154:162, left panel) or ScGcn4 compared with rWT (Figure 4C, Up in ScGcn4, right panel). The black ovals over the Venn diagrams indicate overlap with the high confidence set of 189 Gcn4-regulated genes.

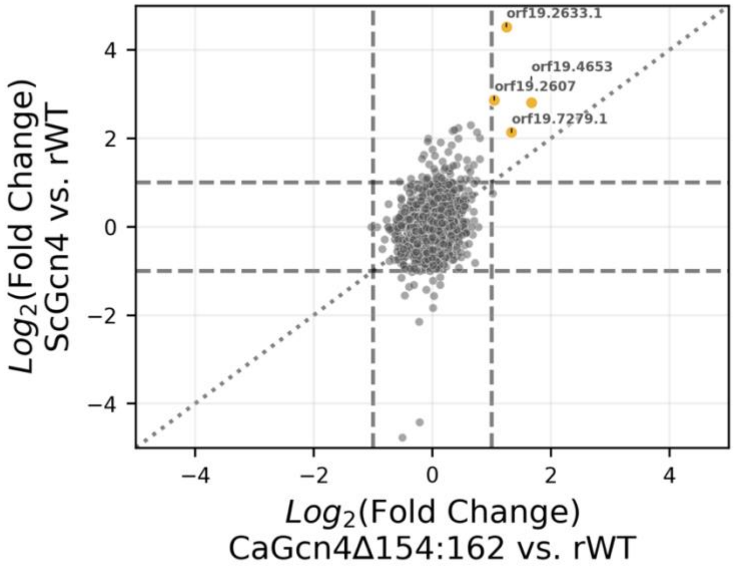


**Fig. S15: *Comparing differential expression between Gcn4 mutant strains.*** Comparison of differential expression of genes ($\log_2$ fold change) from the CaGcn4Δ154:162 vs. rWT (x-axis) and the ScGcn4 vs. rWT (y-axis) datasets. Genes that are up by more than $\log_2$ fold change of 1 in both datasets compared with rWT are highlighted in yellow and annotated.

**A**

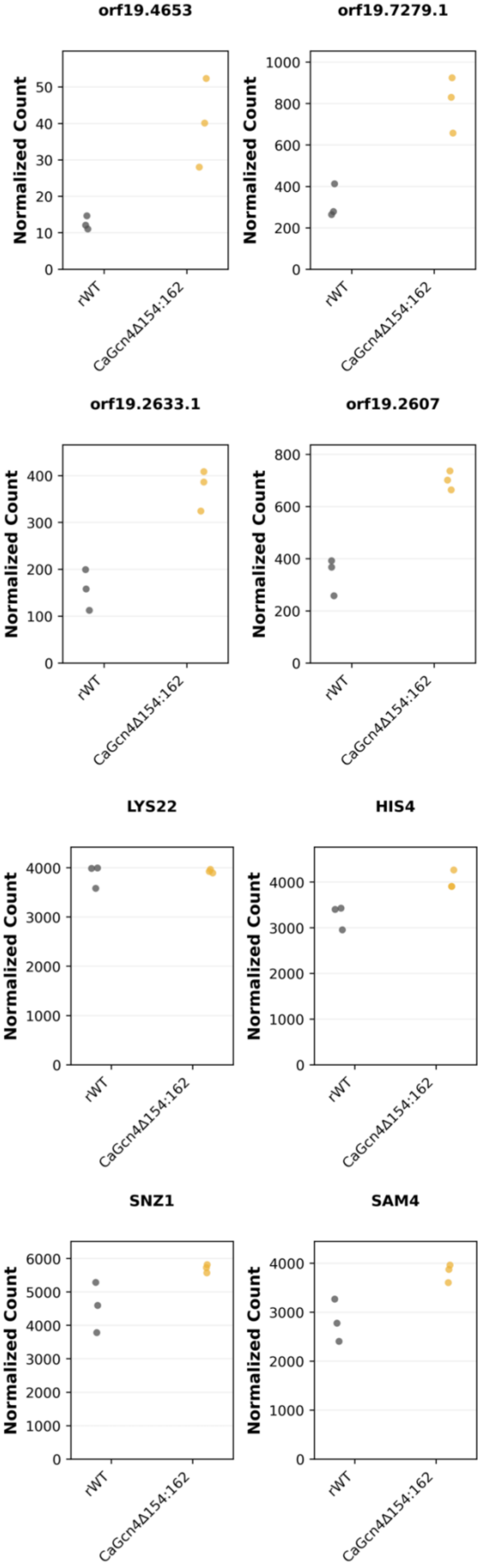

orf19.4653
Normalized Count
50
40
30
20
10
0
rWT
CaGcn4Δ154:162

orf19.7279.1
Normalized Count
1000
800
600
400
200
0
rWT
CaGcn4Δ154:162

orf19.2633.1
Normalized Count
400
300
200
100
0
rWT
CaGcn4Δ154:162

orf19.2607
Normalized Count
800
600
400
200
0
rWT
CaGcn4Δ154:162

LYS22
Normalized Count
4000
3000
2000
1000
0
rWT
CaGcn4Δ154:162

HIS4
Normalized Count
4000
3000
2000
1000
0
rWT
CaGcn4Δ154:162

SNZ1
Normalized Count
6000
5000
4000
3000
2000
1000
0
rWT
CaGcn4Δ154:162

SAM4
Normalized Count
4000
3000
2000
1000
0
rWT
CaGcn4Δ154:162


**B**

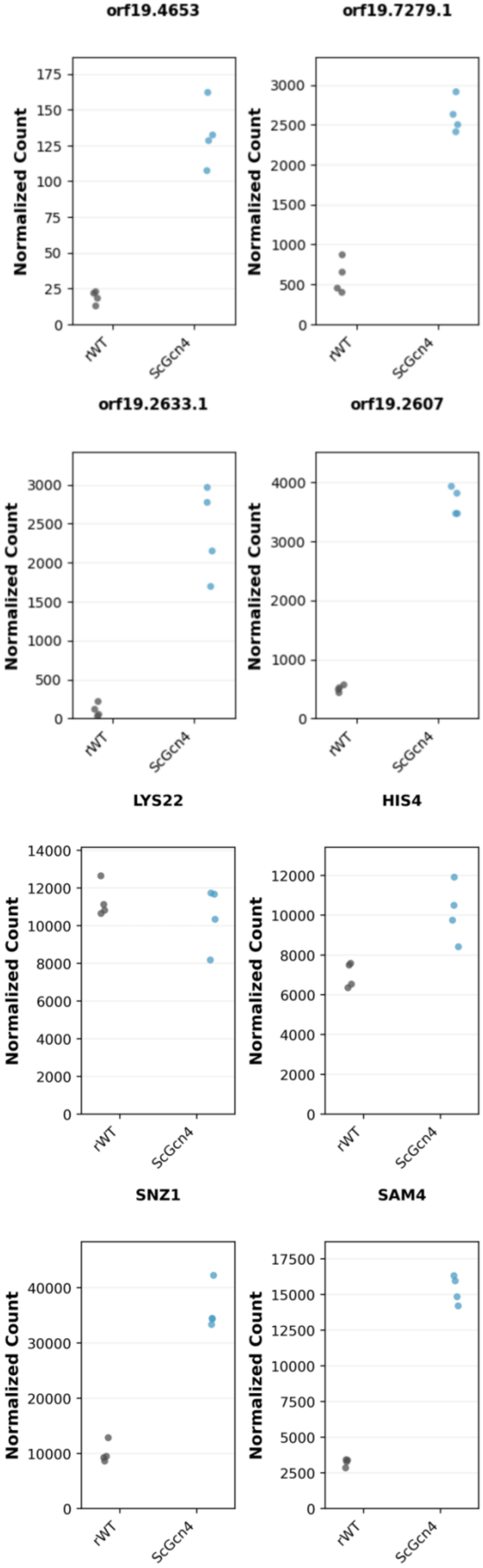

orf19.4653
Normalized Count
175
150
125
100
75
50
25
0
rWT
ScGcn4

orf19.7279.1
Normalized Count
3000
2500
2000
1500
1000
500
0
rWT
ScGcn4

orf19.2633.1
Normalized Count
3000
2500
2000
1500
1000
500
0
rWT
ScGcn4

orf19.2607
Normalized Count
4000
3000
2000
1000
0
rWT
ScGcn4

LYS22
Normalized Count
14000
12000
10000
8000
6000
4000
2000
0
rWT
ScGcn4

HIS4
Normalized Count
12000
10000
8000
6000
4000
2000
0
rWT
ScGcn4

SNZ1
Normalized Count
40000
30000
20000
10000
0
rWT
ScGcn4

SAM4
Normalized Count
17500
15000
12500
10000
7500
5000
2500
0
rWT
ScGcn4

**Fig. S16:** ***Comparing expression of a subset of genes between rWT and Gcn4 mutant strains.*** Normalized counts per replicate per strain for genes up by more than $\log_2$ fold change of 1 relative to rWT in both the (A) CaGcn4Δ154:162 vs. rWT and (B) ScGcn4 vs. rWT datasets. Each point represents an independent replicate in 2 distinct experiments. Example genes are characterized into three groups as follows: (1) have increased expression in both mutants relative to rWT (top two rows; *orf19.2607*, *orf19.2663.1*, *orf19.4653*, and *orf19.7279.1*); (2) do not change their expression relative to rWT in either mutant (third row; *LYS22*, *HIS4*); (3) have increased expression in the ScGcn4 mutant relative to rWT but not in the CaGcn4Δ154:162 peptide-motif mutant relative to rWT (bottom row; *SNZ1*, *SAM4*).

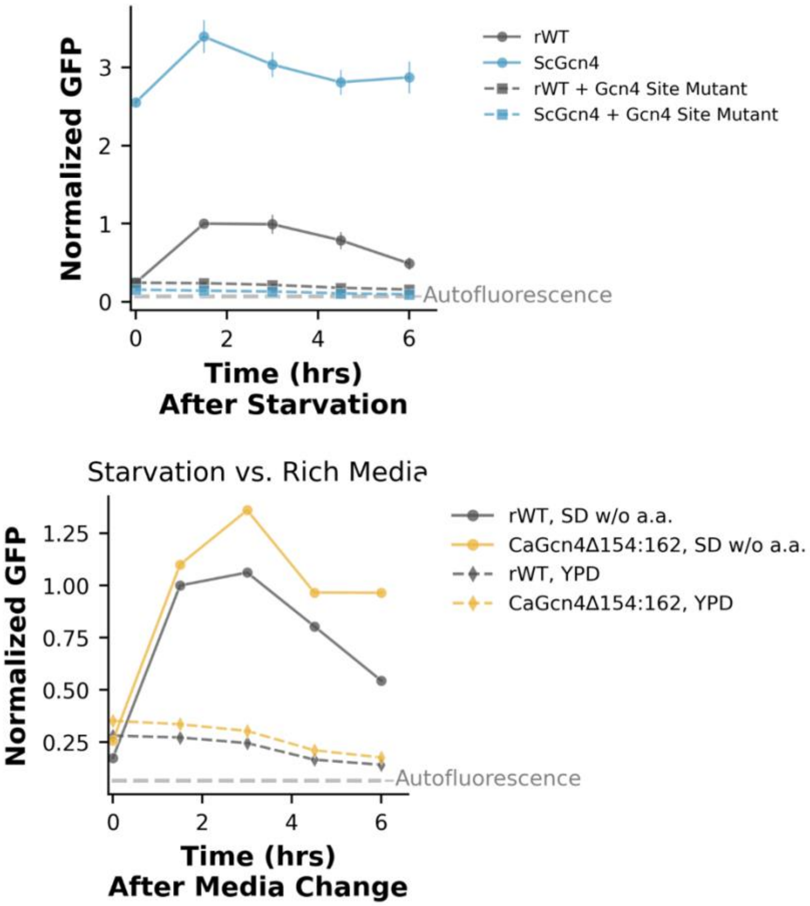


**Fig. S17:** ***GFP expression curves for p2607 reporter strains in control conditions.*** **(top)** GFP expression curves for p2607 reporter strains (rWT (black), ScGcn4 (blue)), grown in SD without amino acids. Markers indicate the WT p2607 reporter (circles) or the p2607 reporter with a randomly mutated Gcn4 site (squares). **(bottom)** GFP expression curves for p2607 reporter strains (rWT (black), CaGcn4Δ154:162 (yellow)), grown in SD without amino acids (circles) or YPD (diamonds). In both panels, GFP levels are reported as normalized GFP, which is the median FITC-A of the doublet population normalized to that of rWT at 1.5 hours. GFP levels are reported every 1.5 hours for 6 hours. Error bars indicate the standard deviation at each time point (n=3). The grey hashed line indicates autofluorescence from strains without the integrated reporter that were grown and measured under the same conditions.

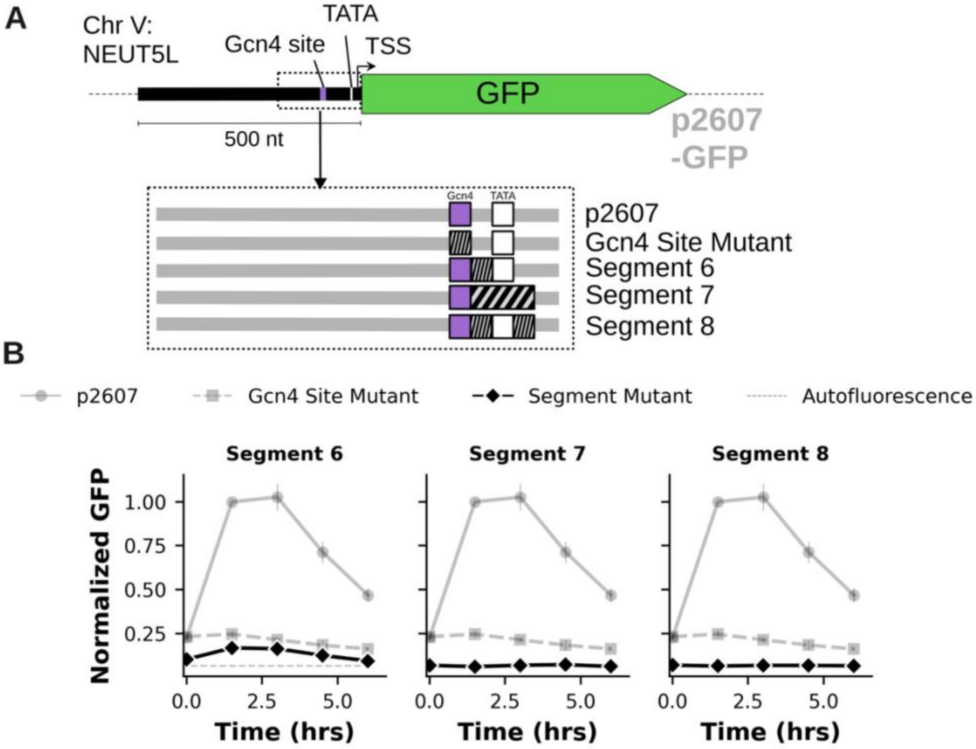


**Fig. S18.** ***Analyzing the expression of a C. albicans gene affected by the Gcn4 SLiM deletion.*** **(A)** The genetic locus (top) of reporter construct (p2607) with 500bp upstream of the gene *orf19.2607* cloned upstream of GFP in the NEUT5L locus of the rWT strain. Chromosome number, Gcn4 site (purple), TATA box (white), and transcription start site (TSS) are indicated. (bottom) Zoomed in portion of the 189 base control region located directly upstream of the TSS with the Gcn4 site (purple box) and TATA box (white box) indicated. The locations of the segment mutants (Gcn4 Site Mutant and segments 6-8) are displayed with the location and interval of random mutations depicted as hashed rectangles. **(B)** GFP expression curves for segment mutants 6-8 (black diamonds) as indicated at the top of each subplot and internal controls from the same experiment (p2607 (grey circles) and Gcn4 site mutant (grey squares)). GFP levels are reported as normalized GFP, which is the median FITC-Area of the doublet population normalized to that of p2607 at 1.5 hours. GFP levels are reported every 1.5 hours for 6 hours. Error bars represent the standard deviation at each time point (n=3). The grey hashed line indicates autofluorescence from strains without the integrated reporter that were grown and measured under the same conditions.

| ***TR*** | ***Query ID, Species*** | ***Merge*** | ***similarity_cutoff*** | ***mS*** | ***aL*** | ***NodeTime*** | ***Motif #*** | ***Positional boundaries in ungapped alignment*** | ***Mapped boundaries in gapped alignment*** |
| --- | --- | --- | --- | --- | --- | --- | --- | --- | --- |
| **MATα2** | YCR039C | N/A | 0.95 | 0.45 | 0.80 | 1.0 | 1 | 146-156 | 184-196 |
| **Met4** | C4_04000W_A | YNL103W | 0.95 | 0.45 | 0.80 | 1.0 | 1 | 365-389 | 519-543 |
| **Pho4** | C4_05680W_A | YFR034C, CaGlabrata_002679 | 0.95 | 0.45 | 0.80 | 0.7 | 1 | 935-1086 | 1223-1315 |
| **Gcn4** | C2_09940W_A | N/A | 0.95 | 0.65 | 0.80 | 1.0 | 1 | 205-216 | 259-270 |
| | | | | | | | 2 | 248-252 | 302-308 |
| | | | | | | | 3 | 283-292 | 354-364 |

**Table S1: *Parameters used to align TRs in this study with custom function.*** Information about how the orthologs were called, (***Query ID***): the locus ID used to call orthologs (***Merge***): other locus IDs used to call orthologs to merged. Values that define which sequences were excluded from the alignment, (***similarity_cutoff***): sequences with percent similarity above (similarity_cutoff*100) relative to the query were excluded; (***mS***): sequences below the minimum length as defined by mS*(query’s length) were excluded; (***aL***): sequences with coverage below aL relative to the query were excluded. (***NodeTime***): time cutoff (in x100 million years) used to select representative species, visualize the time boundaries in the final alignment, and define the time boundaries for the motif’s PWM. Information about each motif (***Motif #***): motif within the protein. Positional boundaries used to define each motif within the alignment (***Positional boundaries in ungapped alignment***): boundaries of motif defined by alignment in visualization where positions dominated by gaps were excluded. (***Mapped boundaries in gapped alignment***): boundaries of motif after mapping back to the original alignment.

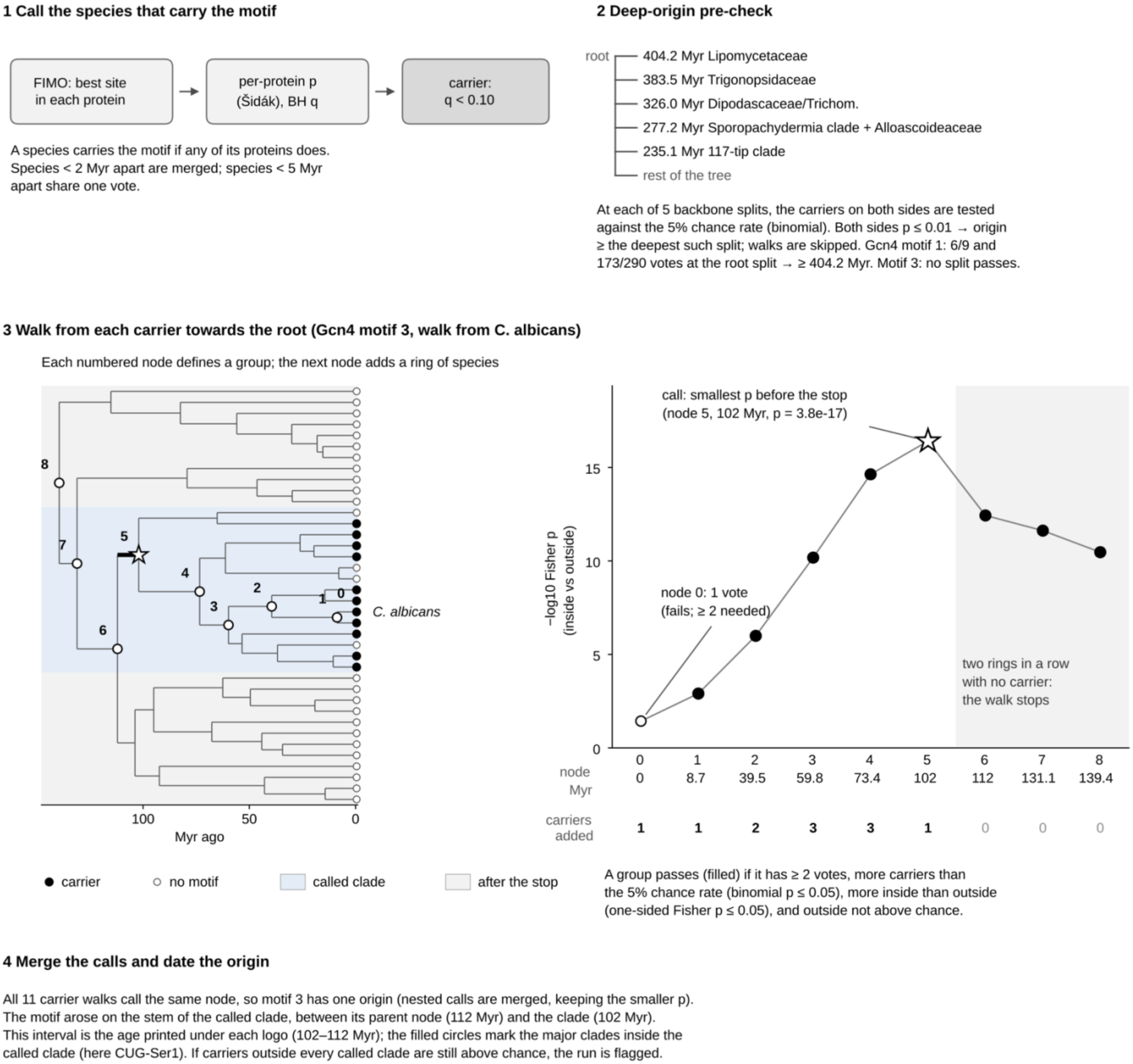


**Fig. M1. *Explanation of motif scan and origin tests.*** A visual explanation of motif scan and origin tests broken down into four steps using the Gcn4 motifs as examples. (1) scanning protein sequences to define which species carry the motif; (2) a deep origin test checks whether the motif is deeply conserved within the lineage. If a motif fails these tests, it is passed to the next step, otherwise the oldest passing deep origin is reported. Example data for step 2 from Gcn4 motif 1; (3) Walk from each carrier towards the root. Each step along the path staring from example species *C. albicans* is shown as a white circle on the phylogenetic tree. As the carrier walks up the tree it inherits the sister species and their respective carrier identities. The group is then subjected to enrichment testing by binomial and Fisher’s exact tests. To the right, the results of Fisher’s exact tests are plotted for each step along the walk. The test stops when there are two steps in a row that do not add any new carriers. The node with the smallest Fisher-p value is reported as the origin. (4) The results from each carrier’s walk toward the root are merged, so that the motif has a single origin. Example data for steps 3 and 4 from Gcn4 motif 3. (Figure generated with Claude Science *Beta*).

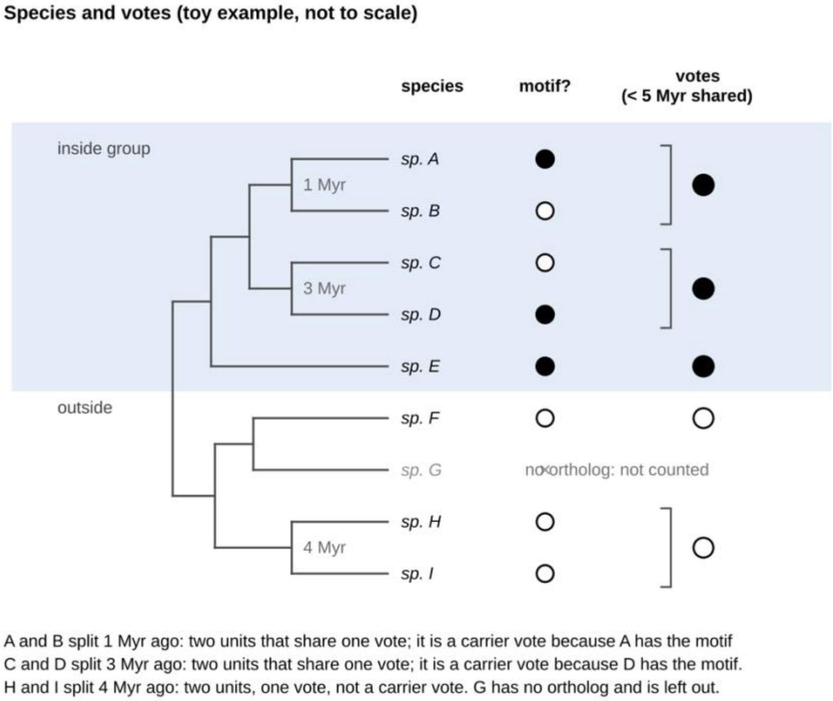


**What gets counted**

| | inside | outside |
|---|---|---|
| species | 5 | 4 |
| species with an ortholog | 5 | 3 |
| **votes**<br>code: votes_in, votes_out | **3** | **2** |
| **carrier votes**<br>code: sites_in, sites_out | **3** | **0** |

The tests use only the two bold rows. Every vote is counted, carrier or not. A vote is a carrier vote if any of its species has the motif.

| **Fisher table** | carrier votes | non-carrier votes |
|---|---|---|
| inside | **3** | **0** |
| outside | **0** | **2** |

**Fig. M2 *Explanation of counting the presence of a motif in origin tests.*** A visual explanation using toy data to show how species with motifs are counted as votes and carriers. In addition, there is an explanation of how these counts are used to determine the inside-outside probability of a motif with a Fisher’s exact test. (Figure generated with Claude Science *Beta*).

**Deep-origin pre-check: is the motif already in both daughters of a deep split?**

Starting at the root, follow the larger daughter 5 times. At each numbered split, test the two daughters separately.

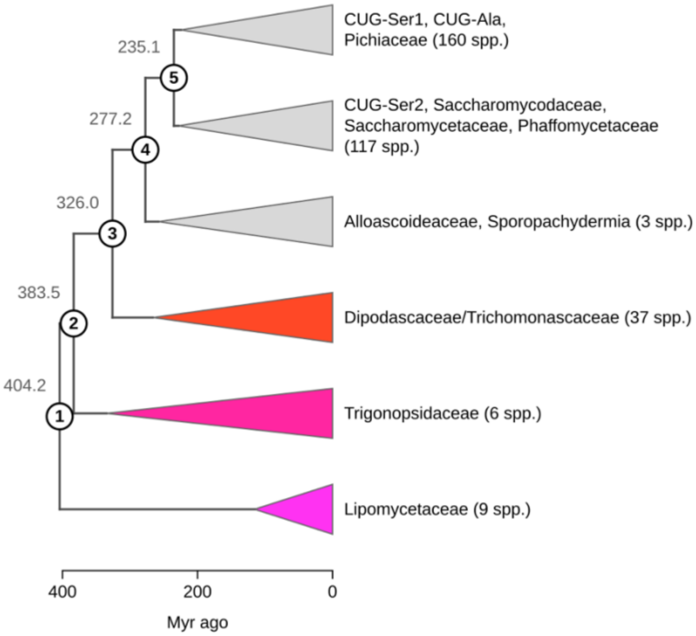



**Gcn4 motif 1 (259–266)**

| split | smaller daughter | p | larger daughter | p | both ≤ 0.01 |
| --- | --- | --- | --- | --- | --- |
| **1 404.2** | **6/9** | **1e-6** | **173/290** | **9e-145** | **yes** |
| 2 383.5 | 1/4 | 0.19 | 172/286 | 8e-145 | no |
| 3 326.0 | 9/35 | 4e-5 | 163/251 | 2e-145 | yes |
| 4 277.2 | 1/3 | 0.14 | 162/248 | 4e-145 | no |
| 5 235.1 | 66/102 | 1e-59 | 96/146 | 4e-87 | yes |

**Deepest passing split: 404.2 Myr**
**→ origin ≥ 404.2 Myr; walks skipped**

**Gcn4 motif 3 (354–363)**

| split | smaller daughter | p | larger daughter | p | both ≤ 0.01 |
| --- | --- | --- | --- | --- | --- |
| 1 404.2 | 0/9 | 1 | 11/290 | 0.86 | no |
| 2 383.5 | 0/4 | 1 | 11/286 | 0.85 | no |
| 3 326.0 | 0/35 | 1 | 11/251 | 0.71 | no |
| 4 277.2 | 0/3 | 1 | 11/248 | 0.70 | no |
| 5 235.1 | 0/102 | 1 | 11/146 | 0.12 | no |

**No split passes → the carrier walks run**

carriers/votes on each side;
p = binomial vs the 5% chance rate

• A split passes if BOTH daughters have more carriers than the 5% chance rate (binomial $p \leq 0.01$ each). The motif was then most likely already present in their common ancestor, so it is at least as old as that split.

• The origin is the DEEPEST passing split, reported as '≥ age' (a lower bound: the tree cannot see further back).
For motif 1, splits 2 and 4 fail only because their smaller daughters have 3–4 votes, too few for one carrier to beat chance.

• Why it is needed: the walks cannot call the root (nothing is left outside to compare with), and a motif found all over the tree keeps the outside above chance, so its walks fail.

**Fig. M3: *Visual explanation of deep origin test with toy data.***
(Figure generated with Claude Science *Beta*).

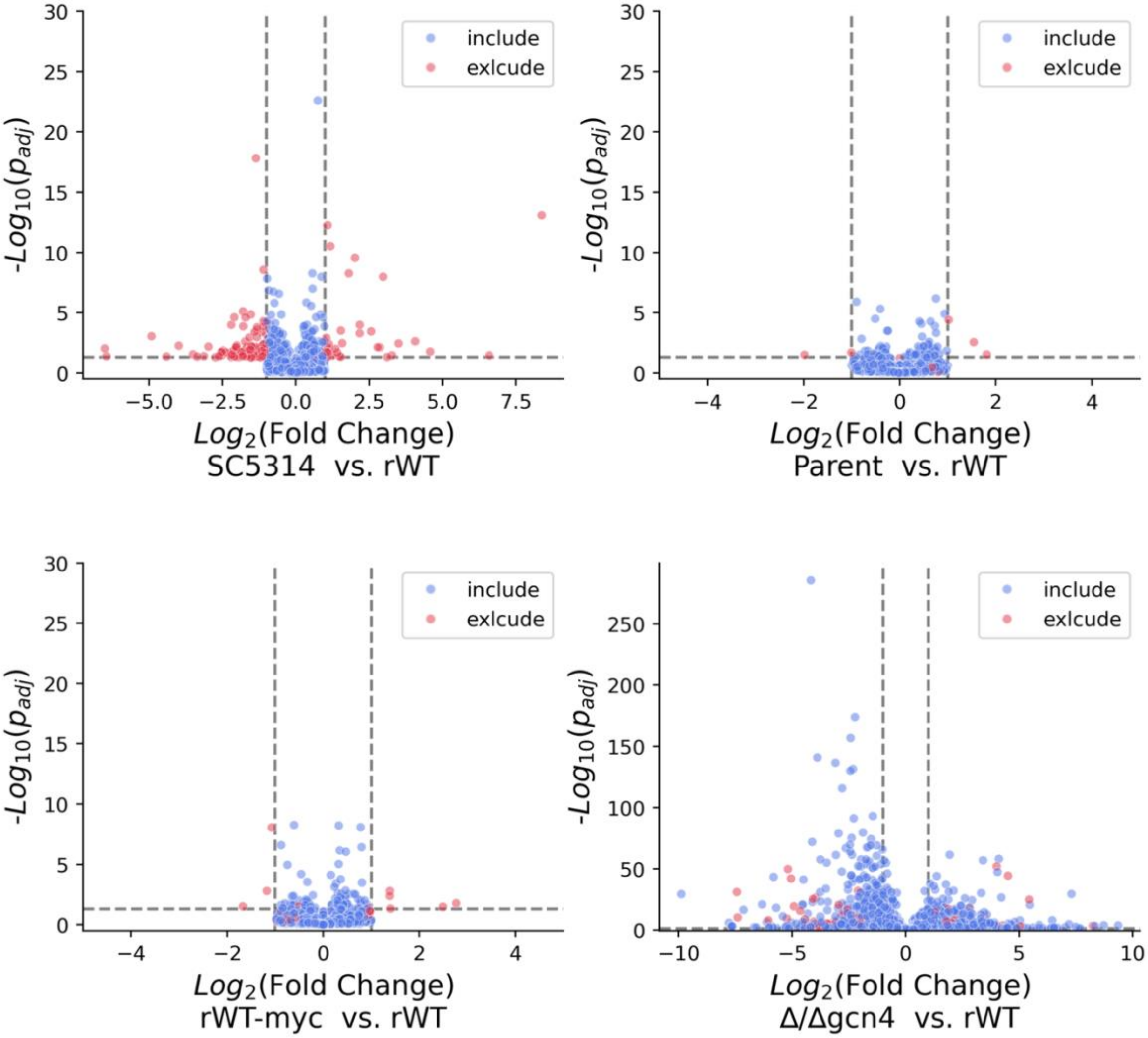


**Fig. M4: *Excluding genes based on differential expression in WT or reconstituted WT strains.*** Volcano plots comparing *C. albicans* SC5314 (top, left), the parent strain (top, right), rWT-myc (strain reconstituted with Gcn4 from *C. albicans* with a myc tag) (bottom, left), and Δ/Δ *gcn4* (bottom, right) to rWT. Genes that were included for (blue) and genes that were excluded from (red) further analysis based on criteria outlined in Material and Methods are indicated. Genes that did not have significant expression changes in any comparison were set to have a $log_2$(Fold-Change) value of 0.

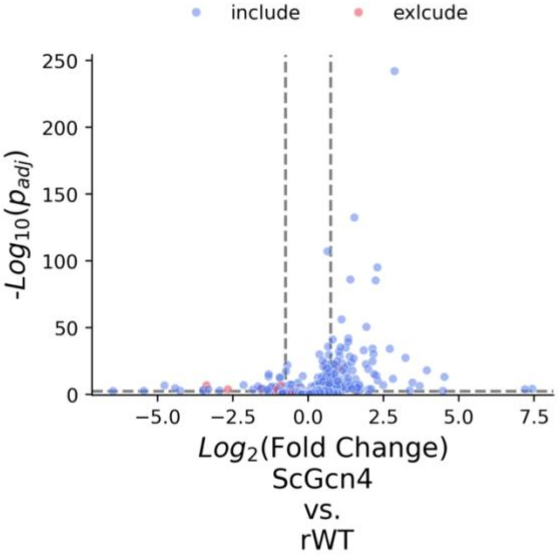


**Fig. M5: *Effect of gene exclusion on a Gcn4 mutant strain (ScGcn4).*** Volcano plots for RNAseq comparing ScGcn4 relative to rWT. Genes that were included for (blue) and genes that were excluded from (red) further analysis based on criteria in (Fig. M4) are indicated. Genes that did not have significant expression changes in any comparison were set to have a $\log_2$(Fold-Change) value of 0.

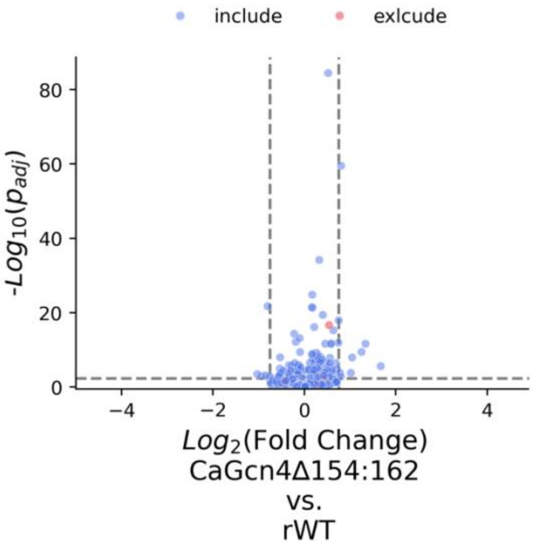


**Fig. M6: *Effect of gene exclusion on a Gcn4 mutant strain (CaGcn4Δ154:162).*** Volcano plots for RNAseq comparing CaGcn4Δ154:162 relative to rWT. Genes that were included for (blue) and genes that were excluded from (red) further analysis based on criteria in (Fig. M4) are indicated. Genes that did not have significant expression changes in any comparison were set to have a $log_2$(Fold-Change) value of 0.

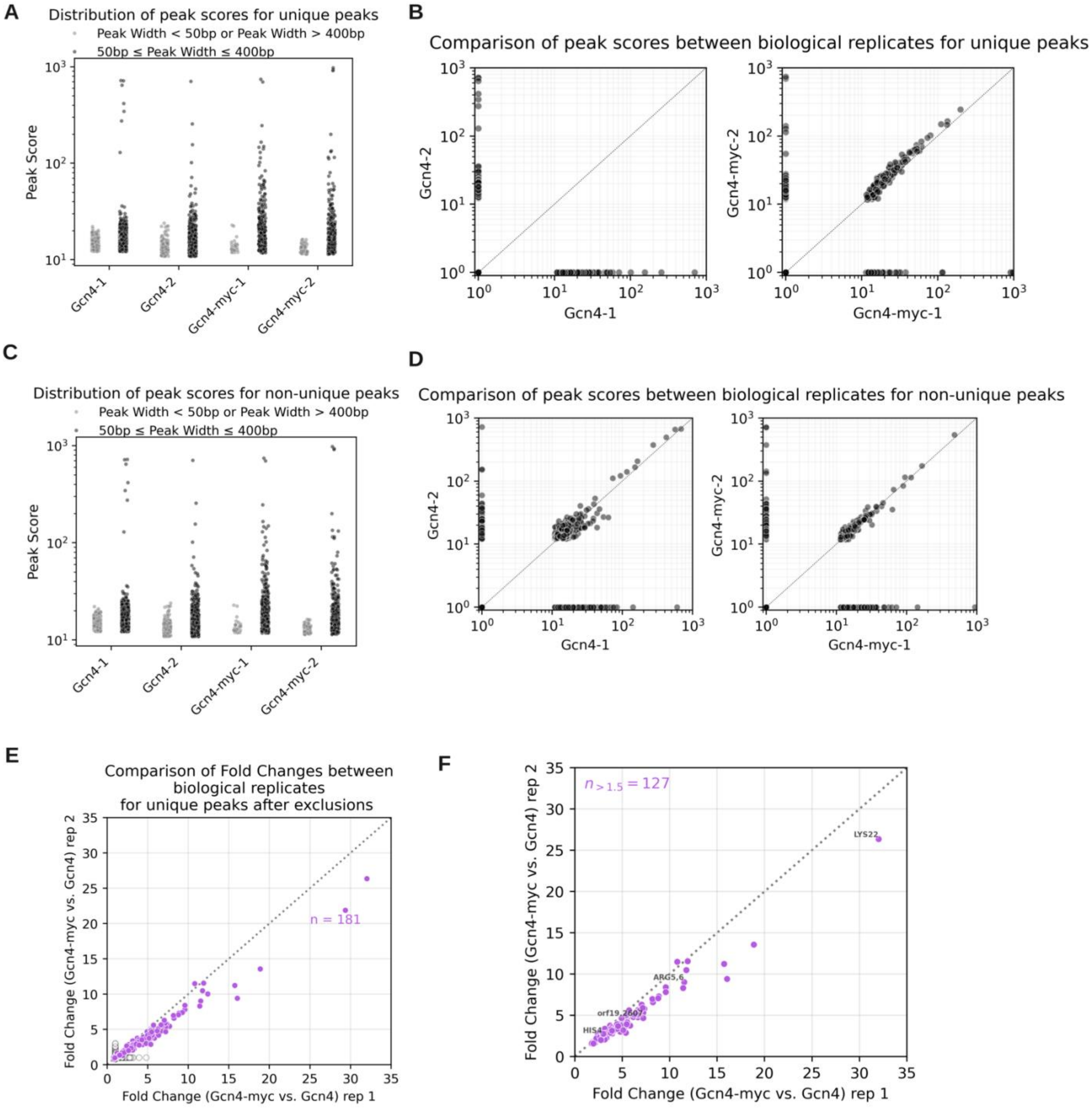


**Fig. M7: *Overview of method used to find genes that were bound by Gcn4 in a ChIP-seq.* (A)** Distribution of peak scores for unique peaks of 2 independently cultured and enriched replicates of untagged Gcn4 (Gcn4-1 and Gcn4-2) and replicates of myc-tagged Gcn4 (Gcn4-myc-1, Gcn4-myc-2) for peaks with widths (calculated as the absolute difference between the left and right baseline coordinates) that are greater than 50bp and less than 400bp (black circles) or either less than 50bp or greater than 400bp (grey circles). Peak score is the estimated pileup value of sequencing reads given by a bedgraph file at the center of a peak. Unique peaks are peaks that are only present in sequencing data from enrichments of either of the tagged samples. **(B)** Comparison of peak scores between independently cultured and enriched untagged (left panel) and tagged (right panel) replicates for unique peaks (circles) as defined in (A). Each dot is a unique peak. **(C)** Distribution of peak scores for non-unique peaks of 2 independently cultured and enriched replicates of untagged Gcn4 (Gcn4-1 and Gcn4-2) and replicates of myc-tagged Gcn4 (Gcn4-myc-1, Gcn4-myc-2) for peaks with widths that are greater than 50bp and less than 400bp (black circles) or either less than 50bp or greater than 400bp (grey circles). Peak score is the estimated pileup value of sequencing reads given by a bedgraph file at the center of a peak. Non-unique peaks are peaks that are present in the sequencing data but do not meet the criteria to be defined as a unique peak. **(D)** Comparison of peak scores between independently cultured and enriched untagged (left panel) and tagged (right panel) replicates for non-unique peaks (circles) as defined in (C). Each dot is a non-unique peak. **(E)** Comparison of fold-changes between independently cultured and enriched replicates for unique peaks (circles) as defined in (A). Fold-change is the ratio of peak scores for tagged to untagged enrichments at the center of a peak. Peaks that have correlated fold-changes (purple; n=181 peaks) and peaks that do not have correlated fold-changes (white) are indicated. **(F)** Comparison of fold-changes between independently cultured and enriched replicates for unique peaks (circles) as defined in (A). Fold-change is defined in (E). Only peaks that have correlated fold-changes and have a fold-change greater than 1.5 (purple; $n_{>1.5}$ = 127 peaks) are displayed. Selected peaks that lie within the intergenic regions of genes with known Gcn4 or Gcn4 associated functions (*LYS22*, *HIS4,* and *ARG5,6*) and genes discussed in the text (*orf19.2607*) are annotated.

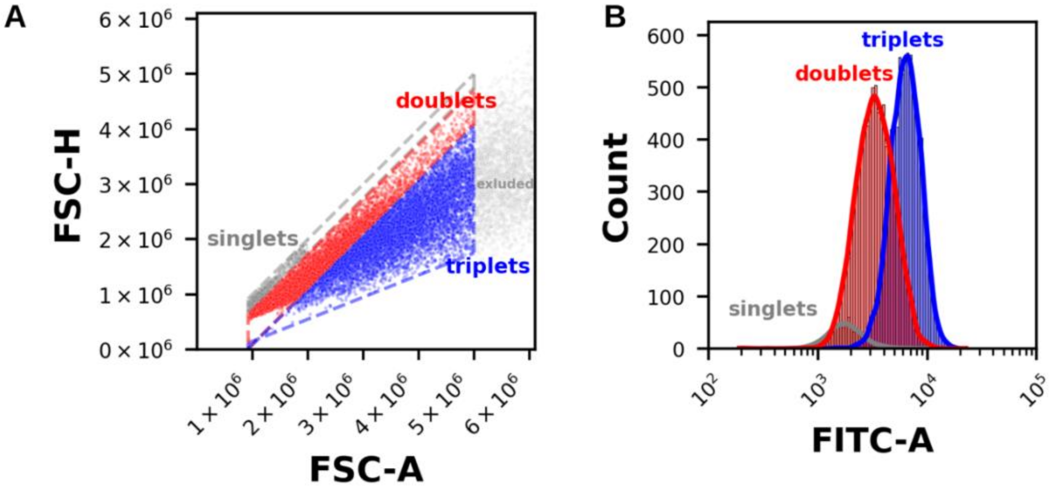


**Fig. M8: *Gating strategy used to analyze flow cytometry data.* (A)** Single cell data points from a random well are gated into singlet (grey), doublet (red), and triplet (blue) populations based on their estimated size as determined by plotting forward scatter area (FSC-A, x-axis) and forward scatter height (FSC-H, y-axis). Cells with FSC-A greater than $5x10^6$ were excluded. **(B)** Distribution of GFP fluorescence intensity (FITC-A) of events from the three populations gated in (A).
